# Finite-record bias in topological summaries of functional connectivity: a tie law, spurious longitudinal change, and group-level corrections

**DOI:** 10.64898/2026.12.10.772661

**Authors:** Andreas Savva, George Spanoudis, Andreas Demetriou

## Abstract

Minimum-spanning-tree (MST) and zero-dimensional persistent-homology (H0) summaries are used to track functional network change over development, usually by summarising each participant’s finite recording and averaging. We show by analysis and simulation that, where edges are tied or nearly tied, this average is biased for the topology of the population network. At exact ties the bias shrinks only as *T*^−1/2^ in record length *T*, the rate of its sampling spread, so when it differs between visits, bias relative to standard error grows with sample size. In simulations with exact ties, coverage of the population change was 0% from 120 to 1,920 frames, and paediatric retained-frame counts produced false change in 64–75% of null studies. After comparing 19 corrections, we locked two group-level simulation–extrapolation (SIMEX) unions; on fresh seeds, at nominal coverage 98.75%, their pooled coverage was 99.0–99.1% and their minimum observed coverage 96.4% across 280 cells. In 339 Human Connectome Project participants, shortening records below 300 frames lowered the H0 summary, as stationary surrogates predicted. In null studies built from these recordings (600 against 150 frames), the per-participant paired analysis declared false change in 7% of studies without global signal regression and 81% with it; group-level intervals did so in up to 57% on raw and at most 4% on jackknife-debiased correlations. In null studies built from 293 children (ABIDE), shortening one visit made the paired analysis declare false change in nearly every study, while SIMEX unions on jackknife-debiased correlations did so in at most 3%. Connectivity drifted within runs, so equalising records by truncation introduced its own bias. For studies that target the mean H0 death of the population-average correlation network, group-level SIMEX unions reduced finite-record bias in the tested designs; they require attention to residual correlation bias, record length and the position of retained frames, and they do not estimate average individual topology.

## 1 Introduction

Topological summaries of functional connectivity are attractive for longitudinal and developmental studies. They avoid an arbitrary threshold, they are stable under small perturbations of their input, and minimum-spanning-tree (MST) summaries in particular are presented as a way to compare networks without density confounds (Stam et al., 2014; Tewarie et al., 2015; Blomsma et al., 2022). MST measures have been used to describe development and ageing (Boersma et al., 2013; Otte et al., 2015), and persistent homology offers a related threshold-free description of brain networks (Chung et al., 2019; Sizemore et al., 2019). The zero-dimensional persistent homology (H0) of a Vietoris–Rips filtration on correlation distances is exactly single-linkage clustering, and its finite deaths are the edge lengths of the MST (Lee et al., 2012). The common pipeline estimates a correlation matrix for each participant and visit from a finite recording, computes the summary, and compares the averaged summaries between visits.

Two targets are possible: the topology of the population network, *f*(*R*), or the average topology of individual networks, E_*i*_*f* (*R*_*i*_). Either may be of scientific interest. With *n* participants and record length *T*, however, the mean of participant summaries converges to 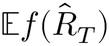, the expected summary of a noisy *T*-frame estimate, and this need not equal either target. For smooth summaries, such as the mean correlation within modules, the difference is negligible or vanishes. For topological summaries it need not, because *f* involves selection: the MST keeps the shortest of several competing edges. That connectivity estimates depend on scan length and motion is well established (Birn et al., 2013; Laumann et al., 2015; Gordon et al., 2017; Noble et al., 2019), and the test–retest reliability of graph metrics improves with scan duration and sample size (Termenon et al., 2016). In resting-state EEG, connectivity estimates and the network topology reconstructed from them, MST parameters included, depend on epoch length, although MST topology in source space was less sensitive to it (Fraschini et al., 2016). What a finite record does to a topological summary of those estimates is less well understood, although finite-sample bias of topological quantities in functional networks is known. Zanin et al. (2018) showed that ignoring link uncertainty systematically overestimates topological structure and that the bias increases for short time series, and Zalesky et al. (2012) showed that correlation itself induces non-random structure. Caputi et al. (2021) found that persistent-homology features discriminated patients from controls less well than the connectivity matrices they were computed from, and Kumar et al. (2023) found persistent-homology features robust to differences in sampling period between acquisitions. Corso et al. (2026) quantified biases arising from aggregation and density choices in reconstructed networks. Stability theorems (Cohen-Steiner et al., 2007) bound how far a persistence diagram can move when its input moves, but they do not imply that a summary of a noisy input is unbiased for the summary of the noiseless one. Confidence sets for persistence diagrams (Fasy et al., 2014) target sampling uncertainty in point clouds rather than participant-level estimation error in correlation networks; we adapt them to group-mean correlation matrices as a comparator.

What has been missing is an account of how this bias scales with record length, participant number, network size and tie structure, of what it does to longitudinal inference, and of whether it can be removed. This paper addresses those three questions. Section 2.4 gives a short analysis showing that the MST weight is a directionally, but not fully, differentiable functional of the edge lengths, so the well-known difficulties of inference on nondifferentiable functionals apply (Hirano & Porter, 2012; Fang & Santos, 2019). It yields a *tie law*. At exact ties, the bias of the per-participant summary decays only as *T*^−1/2^, the same rate as its standard deviation. When this bias differs between the two visits, lengthening records does not reduce bias relative to standard error, and more participants make the miscoverage worse. When an isolated tie is broken by a gap δ, the bias crosses over to the smooth *T*^−1^ rate once *T* exceeds about *σ*^2^/*δ*^2^.

We then test the analysis in four simulation campaigns totalling 504,200 synthetic datasets, run under locked protocols, and in further exploratory experiments (F–N and P–R). The frame counts that motion screening retained in 24 public longitudinal paediatric scans of 12 children (Reynolds et al., 2020) serve throughout as a realistic record-length imbalance. Empirical connectivity enters in four ways: the group connectivity of the Human Connectome Project (HCP) as a population structure; resting-state recordings of 7 and of 339 HCP participants, with stationary surrogates as a control, to show the record-length dependence in real data; null longitudinal studies built from the 339 recordings and from children and adolescents in two public paediatric resources, in which visit labels are randomised so that a declared change is an artefact of the measurement protocol; and a plasmode that takes participants’ own recordings as truths, so that heterogeneity is real and the change is known. We compare 19 candidate corrections drawn from measurement-error, directional-differentiability, random-matrix, Riemannian and spectral-graph methods, then test the most promising rules on fresh seeds in a locked confirmatory run up to 192 nodes. The corrections that performed best operate on the group-average correlation matrix and use simulation–extrapolation (SIMEX; Cook & Stefanski, 1994); we also evaluate confidence sets for persistence diagrams adapted to the same problem. The recommended estimator is released as an open-source Python implementation. Two secondary analyses, of calibration under acquisition perturbations (cf. Yamashita et al., 2019) and of a feature model with Bayesian comparators, are reported in the Supplementary Material.

## 2 Methods

### 2.1 Design, protocols and reproducibility

#### Ethics statement

This study analysed simulated data and six public, de-identified resources, each used under its distribution terms: quality metrics derived from the Calgary Preschool MRI Dataset, a published HCP group-average connectivity matrix, regional time courses of seven HCP participants distributed with an open-source software package, parcellated resting-state time courses of 339 HCP participants distributed for teaching, preprocessed regional time courses of typically developing children from the Autism Brain Imaging Data Exchange (ABIDE), and denoised regional time courses of adolescents from the Penn LEAD study. Informed consent and ethical approval were obtained by the original studies (Reynolds et al., 2020; Van Essen et al., 2013; Di Martino et al., 2014; Sevchik et al., 2025). No new data were collected from human participants.

The study comprises four simulation campaigns and twelve further experiments, summarised with the ADEMP elements of Morris et al. (2019) in Supplementary Table S38. Each campaign had a written protocol that fixed data-generating mechanisms, estimands, methods, performance measures and, for the remedy and confirmatory campaigns, pass/fail criteria before any job ran. These were internal locked protocols, not external registrations. The designs of experiments F–N were fixed before their first replicate ran, except for parts M3, N4, N5 and N6 (Sections 2.11 and 2.12), which were added after earlier parts had been seen; N6 was added in response to an independent pre-submission review. Experiments P–R (Section 2.13) were designed after all earlier results had been seen, and their designs were fixed before any paediatric recording was analysed. None of these experiments is part of the locked campaigns, and all should be read as exploratory. Seeds were derived deterministically from a base seed, campaign code, cell index and replicate index using NumPy `SeedSequence`, and later campaigns imported the simulation code of earlier ones unchanged. Every result archive was checked against its SHA-256 manifest, and every cell reached its planned replicate count; software versions, hardware and integrity checks are given in Supplementary Sections S3 and S8. Results are reported in full, including methods that failed.

### 2.2 Network data-generating model

Each simulated participant contributed two visits of a zero-mean *p*-variate Gaussian autoregressive process, 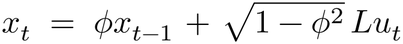 with *ϕ* = 0.4, stationary initialisation and *LL*^⊤^ = *R*_*v*_, the population correlation at visit *v*. Visit innovations were correlated 0.5 within participant; participants were independent. Nodes formed three equal modules. The baseline was *R*_0_ = 0.65*I* + 0.30*B* + 0.05**11**^⊤^, where *B* indicates module co-membership. The follow-up was one of three changes: integration, *R*_1_ = 0.65*I* + 0.35**11**^⊤^; a loop (ring), *R*_1_ = *I* + 0.30*A*_ring_; or a node permutation interleaving the modules, *R*_1_ = *P R*_0_*P*^⊤^, which leaves all label-free summaries unchanged. In the first campaign *p* = 12 and *T* = 240. Later campaigns generalised four factors. Record length *T* took values from 120 to 1,920. Network size *p* took values 12, 48, 96 and 192. Tie-breaking added a fixed symmetric perturbation with entries Uniform(−*ε, ε*), ε ∈ {0, 0.005, 0.01, 0.02, 0.05, 0.08}, to both visits (capped at 0.02 for *p* ≥ 48 so that every matrix stayed positive definite). Participant heterogeneity added a participant-specific symmetric perturbation with off-diagonal SD 0.03, shared across visits and projected to the positive-definite cone. With *ε* = 0 and no heterogeneity the generator reproduces the draws of the first campaign exactly.

The baseline is block-constant, so its distance matrix contains large sets of exactly tied edges. Within each four-node module at *p* = 12 there are six tied edges, of which the MST keeps three. There are 48 tied between-module edges, of which it keeps two. The ring follow-up has 12 tied ring edges, of which it keeps 11. Tie-breaking ε controls how far these ties are from exact.

### 2.3 Estimands and endpoints

Correlations were converted to distances 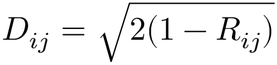. A Vietoris–Rips filtration over F_2_ gave finite H0 deaths, which are the MST edge lengths, and finite H1 intervals. The four endpoints were:

- **H0:** mean finite H0 death, *M*(*D*)/(*p* − 1), where *M*(*D*) is the MST weight (primary endpoint);
- **H1:** total finite H1 lifetime divided by *p* − 1 (computed for *p* = 12 only);
- **segregation:** mean within-module minus mean between-module correlation;
- **mean FC:** mean off-diagonal correlation.

The MST is the same tree for any strictly decreasing transformation of correlation into distance, such as 1 − *r* in place of 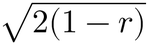; only its weight changes. The sum of the finite H0 deaths also equals the area under the Betti-0 curve up to an additive constant, so the results for the H0 endpoint apply to that summary as well.

The estimand was always the population-functional change Δ_*f*_ = *f*(*R*_1_) − *f*(*R*_0_). Population truths were computed analytically from *R*_0_ and *R*_1_. For the loop contrast at *p* = 12 the H0 truth is −0.000274, a change that is almost zero.

Two questions need to be kept apart. The first is a choice of scientific target. The topology of the population network, *f*(*R*), where *R* is the population-average correlation matrix, is one legitimate target. The population average of individual topologies, E_*i*_*f* (*R*_*i*_), where *R*_*i*_ is participant *i*’s true correlation matrix, is another. The two coincide when participants share one network and differ when they do not. This paper takes *f*(*R*) as its target, but averaging individual summaries is the natural estimator of the second target and is not in itself an error. The second question is finite-record estimation bias. Whichever target is chosen, a summary computed from a *T*-frame estimate 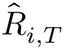 is biased for the summary of *R*_*i*_ at ties (Section 2.4). The mean of per-participant summaries therefore converges to 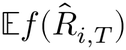, which equals neither target. This paper is about that second problem. The group-level corrections evaluated here target *f*(*R*). For the individual-average target, a valid estimator would need record lengths beyond the crossover of Proposition 1(d) or a correction applied to each participant, and the participant-level corrections we tried failed (Section 3.4).

### 2.4 Analytical framework: a tie law for MST summaries

Let *d* ∈ ℝ^*E*^ be population edge lengths and 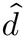 their estimate from one *T*-frame record. Write *M*(*d*) = min_*τ*∈𝒯_ ∑_*e*∈*τ*_ *d*_*e*_ for the MST weight over spanning trees 𝒯, ℓ_*τ*_(*d*) = ∑_*e*∈*τ*_*d*_*e*_ for the weight of tree τ, and 𝒯^∗^(*d*) for the set of minimising trees. Three assumptions are used:

- **(A1)** 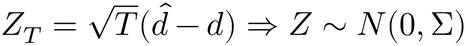, and ‖*Z*_*T*_ ‖^2^ is uniformly integrable (uniform integrability of ‖*Z*_*T*_ ‖ suffices for the bias statements; the second moment is needed only for the standard deviation in (b)). Here Σ depends on *R* and the autocorrelation, and E*Z*_*T*_ = *O*(*T*^−1/2^) absorbs the *O*(*T*^−1^) bias of sample correlations.
- **(A2)** Non-degeneracy: 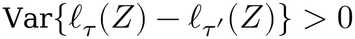 for at least one pair τ, τ′ ∈ 𝒯^∗^(*d*).
- **(A3)** (optional, quantitative) The Wasserstein-1 distance between the law of *Z*_*T*_ and *N*(0, Σ) is *O*(*T*^−1/2^).

#### Proposition 1 (tie law)

a. *M* is concave, piecewise linear and Lipschitz. It is Hadamard directionally differentiable with derivative 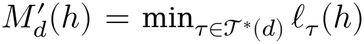, which is positively homogeneous of degree 1. The derivative is linear in *h* if and only if |𝒯^∗^(*d*)| = 1.
b. **Exact ties**. If |𝒯^∗^(*d*)| > 1, then under (A1)–(A2)

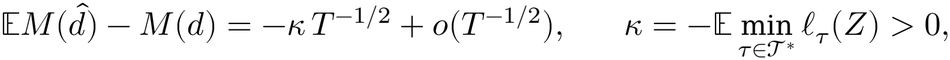

and 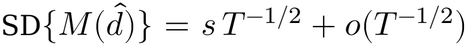. Under (A3) as well, the remainder in the bias is *O*(*T*^−1^). To leading order, the bias-to-SD ratio *κ*/*s* does not depend on *T*.
c. **Paired changes**. Let visit *v* have record length *T*_*v*_ and tie constant *κ*_*v*_, which depends on that visit’s tie structure and noise covariance. The bias of the mean paired change is 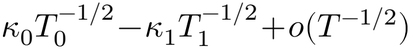. Suppose this leading term is non-zero. This can happen at equal record lengths when *κ*_0_ ≠ *κ*_1_, for example because the tie structures differ, and it happens whenever record lengths differ for a shared exact-tie structure. Then, for fixed record lengths, bias divided by standard error grows as 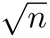, so nominal intervals lose coverage as *n* increases. If in addition *T*_0_ = *T*_1_ = *T*, the ratio does not depend on *T* to leading order, so lengthening both records does not help. If *κ*_0_ = *κ*_1_ and *T*_0_ = *T*_1_, the leading term cancels; equal-record null comparisons are an example.
d. **Near ties**. Suppose the optimal tree *A* is unique and exactly one competitor *B* is close to optimal: ℓ_*B*_(*d*) − ℓ_*A*_(*d*) = *δ* > 0, and every other tree exceeds *M*(*d*) by at least a fixed *c* > *δ*. Let *v*^2^/*T* be the variance of 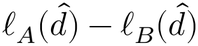. Approximating this difference by a normal variable,

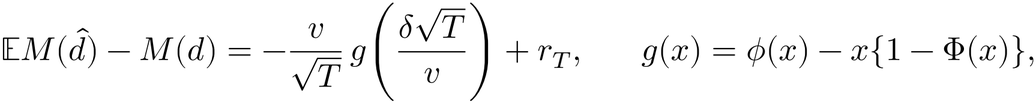

where φ and Φ are the standard normal density and distribution function. The remainder *r*_*T*_ collects the correlation-estimation bias, the error of the normal approximation and the contribution of the other trees; under (A3) it is *O*(*T*^−1^), with a constant that depends on the separation *c* − *δ*. The selection term tends to the two-tree exact-tie term as *δ* → 0 and vanishes faster than any power of *T* once *T* ≫ *v*^2^/*δ*^2^. When several trees compete, with gaps *δ*_*τ*_ and variances 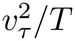, the two-tree formula is no longer the bias: under the same approximation, the selection term lies between 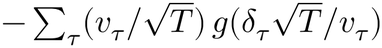 and 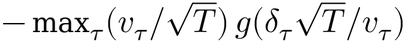 (Supplementary S1).

None of the ingredients is new. Part (a) is standard for the minimum of linear functions, (b) is the directional delta method for a Hadamard directionally differentiable functional (Shapiro, 1990; Fang & Santos, 2019), and the function *g* in (d) is the standard normal loss function, which gives the mean of the smaller of two normal variables (Clark, 1961). What the proposition adds is their consequence for MST summaries: in modular networks ties and near ties are the normal condition, and part (c) turns their visit-specific constants into a bias of longitudinal change. Supplementary Section S1 gives the derivation, the multi-tree bound and a sufficient condition for (A1) in terms of linear processes (Brockwell & Davis, 1991). Nothing in Proposition 1 requires Gaussian data or a particular autocorrelation, and experiment J checks this numerically. Figure 1 illustrates the mechanism. Because E min ≤ min E, selection over tied candidates biases each MST weight downward. The block-constant baseline has far more selection than the ring, so the estimated loop change is biased upward even though the true change is nearly zero.

**Figure 1.**
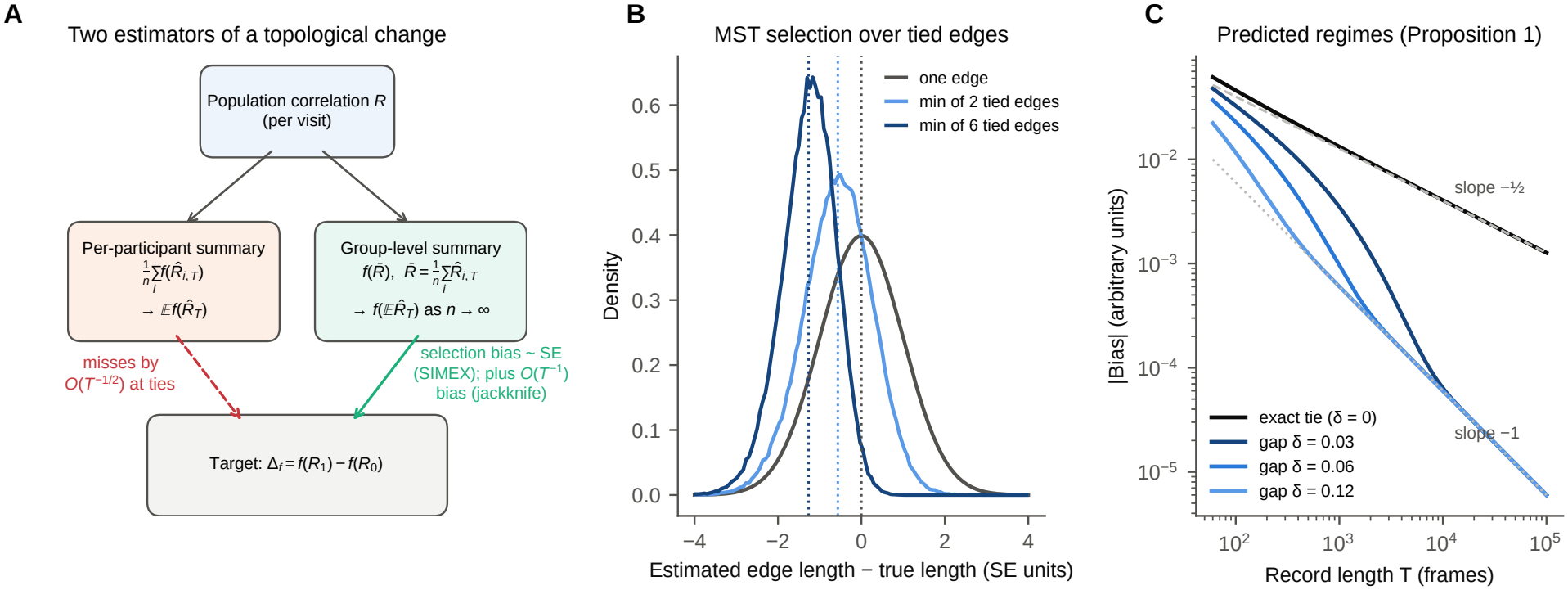
Estimands and mechanism. (A) Averaging participant summaries targets 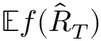, which misses the population change Δ_*f*_ by *O*(*T*^−1/2^) at ties. Summarising the group-mean matrix leaves a tie-selection bias of the same order as its own standard error, which does not grow with *n* and can be reduced by SIMEX, plus a correlation-estimation bias of order *T*^−1^ that SIMEX does not remove (Section 2.4). (B) Selection of the shortest of *k* tied noisy edges shifts the selected length downward (Monte Carlo; dotted lines mark means). (C) Bias predicted by Proposition 1(d) for two candidate trees with gap δ, plus a smooth *O*(*T*^−1^) term. At δ = 0 the bias follows slope −½; any gap produces a crossover to slope −1 once *T* ≫ *v*^2^/*δ*^2^. Units are arbitrary.

#### Group-level estimation and its residual bias

Let 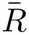 be the participant-mean correlation matrix. For fixed 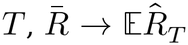 as *n* → ∞, and 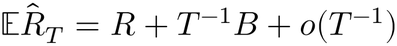 differs from *R*; for independent Gaussian frames, 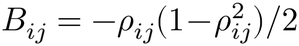. The group-level plug-in error therefore splits into two terms:

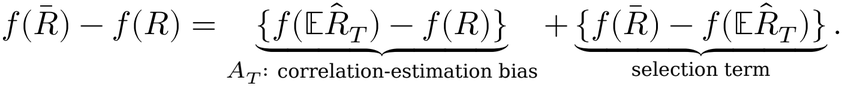

The first term, *A*_*T*_, is deterministic, of order *T*^−1^ because *f* is Lipschitz on correlation matrices whose off-diagonal entries are bounded away from 1, and independent of *n*. The second is the tie-selection bias of Proposition 1 applied to 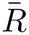. Its scale is the noise scale *σ*_*n*_ of 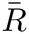: of order (*nT*)^−1/2^ for homogeneous participants, or *n*^−1/2^ when participants differ. Its ratio to the standard error of 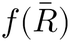 is *O*(1), so unlike per-participant averaging it does not grow with *n*.

SIMEX with participant-bootstrap deviations 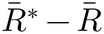 adds noise around 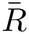, so it can only extrapolate the selection term; it contains no information about *A*_*T*_. With homogeneous participants, *A*_*T*_ divided by the standard error of 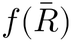 is of order 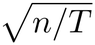. Group-level SIMEX intervals should therefore be expected to hold only while *n*/*T* is small, unless *A*_*T*_ is removed separately. *A*_*T*_ cancels in a null comparison with equal record lengths but not with unequal ones. Because each entry of 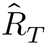 is a smooth function of sample moments, its leading *T*^−1^ bias can be removed before averaging by a split-record jackknife, provided the full record and each half share one bias expansion (Supplementary S1), 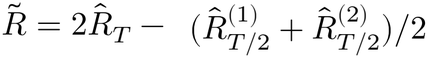. Experiment G (Section 2.9) tests this decomposition directly.

Proposition 1 also motivates the SIMEX extrapolants of Section 2.6. If noise of variance 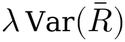 is added, the selection term scales as 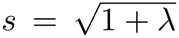 at exact ties, by positive homogeneity, and as *s*^2^ when ties are well separated. In the crossover between these regimes, the local exponent can exceed 2 (Supplementary S1). The interval [1, 2] contains both limiting exponents, but it is not a bound throughout the crossover. Finally, Hirano and Porter (2012) show that no locally asymptotically unbiased estimator exists for such functionals at points of nondifferentiability. Their result concerns estimators, not confidence procedures, so it does not rule out an interval with uniform coverage. It does explain why bias corrections tuned to one local regime may perform unevenly across tie regimes. We therefore judge every method by its worst case across regimes.

### 2.5 Mechanism experiments

#### Experiment A (record length)

Clean input; the three effect types; ε ∈ {0, 0.02, 0.05, 0.08}; *T* ∈ {120, 240, 480, 960, 1,920}; *n* ∈ {40, 120}; 250 replicates per cell. Inference used the per-participant paired *t* interval.

#### Experiment E (network size)

The same design with *p* ∈ {12, 48, 96}, ε ∈ {0, 0.02}, *T* ∈ {240, 960}, *n* = 120.

#### Experiment B (unequal records under the null)

No network change (*R*_1_ = *R*_0_). Visits differed only in how many frames were retained, modelled as random deletion from the acquired run. The seven frame scenarios were:

- equal records, 240/240;
- three fixed ratios, 240/120, 120/240 and 240/60;
- the per-visit counts retained in the 12 Calgary subjects (Section 2.7) at FD ≤ 0.2 mm, at FD ≤ 0.5 mm, and at FD ≤ 0.2 mm restricted to pairs with at least 60 frames at both visits.

The Calgary templates were cycled over participants. The design crossed *n* ∈ {12, 40, 120} with ε ∈ {0, 0.05}, with 500 replicates per cell.

A split-record Richardson extrapolation, 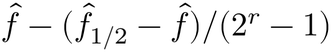 with assumed rate *r* ∈ {½, 1}, was evaluated in experiments A, B and E as a simple per-participant correction.

#### Secondary analyses

The first campaign also examined independent calibration, in which an acquisition-induced shift is estimated on separate calibration participants and subtracted, under six acquisition perturbations, and a bounded calibrated interval with Bayesian comparators in a feature model. Experiment D replayed the calibration design with tolerances scaled to each endpoint. These analyses are secondary to the argument of this paper. Their designs and full results are given in Supplementary Sections S6 and S7, and Supplementary Section S9.6 summarises them.

### 2.6 Corrections: tournament and confirmatory run

#### Tournament

Nineteen methods from eight families were compared on H0 (Supplementary Table S5): the per-participant paired *t* interval (baseline); record-length extrapolation from full, half and quarter records, with an adaptive rate or two-term Richardson weights; a within-record stationary block bootstrap; per-record covariance cleaning by Ledoit–Wolf shrinkage (Ledoit & Wolf, 2004) and Marchenko–Pastur eigenvalue clipping; aggregate-first estimators that summarise the arithmetic, Fisher-*z* or log-Euclidean participant mean with a percentile bootstrap; the numerical-delta bootstrap for directionally differentiable functionals (Hong & Li, 2018; Fang & Santos, 2019) with step multipliers κ ∈ {1, *n*^1/6^, *n*^1/3^}, where κ = 1 is the ordinary bootstrap, and a log-Euclidean variant; SIMEX on the group-mean matrix with two extrapolants (below); tie pooling, which merged statistically indistinguishable edge lengths before the MST; and two matrix-tree-theorem free-energy estimators that remove tie entropy by extrapolation in temperature.

There were four locked criteria, which are benchmark tolerances rather than tests of calibration; nominal per-endpoint coverage is 0.9875:

- **C1:** minimum coverage ≥ 0.95 over *p* = 12 cells with *T* ≥ 240, *n* = 120 and no heterogeneity.
- **C2:** maximum false-direction rate ≤ 2.5% over unequal-frame null cells with *n* = 120.
- **C3:** minimum coverage ≥ 0.90 over large-network cells with *T* = 960.
- **C4:** median interval width ≤ 3 times that of the paired interval.

Criteria C1–C3 are named after the grid blocks on which they are evaluated (blocks T1–T3 of the tournament and C1–C3 of the confirmatory run; Supplementary Table S38). They were identical in the two campaigns.

The thresholds are deliberately below nominal because each criterion is a worst case over many Monte Carlo cells. For a perfectly calibrated interval (true coverage 0.9875), the minimum over the 36 C1 cells with 250 replicates each has mean 0.971 and 5th percentile 0.964. The maximum false-direction rate over the 21 C2 cells with 400 replicates has mean 2.4% and 95th percentile 3.0%, and exceeds 2.5% in 24% of grids (200,000 simulated grids). C1 and C3 therefore reject only clear undercoverage, and C2 is strict: a nominal method fails it about one time in four. Passing the criteria shows success against this benchmark, not calibration in every cell or regime.

#### Group-level SIMEX

For each visit, let 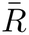 be the participant mean and Δ^∗^ a participant-bootstrap deviation 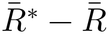. The SIMEX curve is 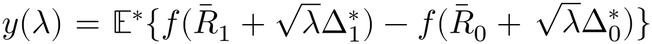 for λ ∈ {0, 0.25, 0.5, 1, 1.5, 2, 3}. It used 100 inner draws with common random numbers across λ. The zero-noise target is *λ* = −1; let 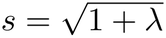. The two tournament extrapolants were:

- **√-noise:** *y* = *a* + *bs*, extrapolated to *s* = 0; motivated by the exact-tie limit of Proposition 1(b).
- **quadratic:** *y* = *a* + *bλ* + *cλ*^2^, evaluated at *λ* = −1; the classical choice, adequate in the smooth regime.

Standard errors came from 200 outer participant-bootstrap resamples that recomputed the whole curve.

#### Confirmatory run

The tournament suggested, post hoc, that unions of complementary intervals might pass all four criteria. Two hypotheses were therefore locked before the confirmatory run:

- **U2:** the union of the √-noise and quadratic SIMEX intervals passes all four criteria.
- **U4:** the union of those two intervals and the κ = 1 and κ = *n*^1/3^ numerical-delta intervals passes all four criteria.

We write U2 and U4 both for these union rules and for the hypotheses about them. The locked protocol, the code and the archive label the hypotheses H1 and H2; we avoid those labels here because H0 and H1 denote the homology endpoints.

The run used fresh seeds (base 20261111), *B* = 4,000 bootstrap draws for numerical-delta and percentile intervals, and a wider grid (Supplementary Table S38), including intermediate near-ties, *p* = 192 and *n* = 40. Five new methods were added as exploratory comparators, each motivated by Proposition 1:

- **Power-law SIMEX:** *y* = *a* + *bs*^*γ*^, with γ profiled over [1, 2]. The limits are the exact-tie and smooth exponents. Because the local exponent can exceed 2 in the crossover (Section 2.4), the constraint is a regularisation choice rather than a bound; experiment H examines its effect. The fitted 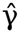 is also a diagnostic of the local tie regime.
- **AIC model average** of the √-noise and quadratic extrapolants.
- **Bracketing SIMEX interval:** centre *c* midway between the √-noise and quadratic extrapolants, with half-width equal to half their disagreement plus *z*_1−*α*/2_ times the bootstrap SE of *c*. The construction borrows its form from bias-aware intervals (Armstrong & Kolesár, 2020), using the extrapolant disagreement as a bias allowance. Unlike those intervals, it rests on no proved bound on the bias: the true bias need not lie between the two extrapolants. Its coverage is therefore an empirical property of the benchmark and is not guaranteed. It was locked as an exploratory comparator, and the locked union rules U2 and U4 remain the primary recommendations.
- **Group-size Richardson extrapolation:** E*f* of the mean of *m* participants was estimated without bias as a U-statistic over 200 random subsets at *m* = *n, n*/2 and *n*/4, then extrapolated to *m* → ∞ with a visit-specific estimated rate. A delete-a-group jackknife with 20 groups gave the SE. A two-term variant used fixed weights.
- **The rational SIMEX extrapolant** (Cook & Stefanski, 1994), as a known comparator.

Non-finite intervals were to be recorded as abstentions and counted as misses; none occurred. For a union rule, the reported point estimate is the interval midpoint.

### 2.7 Public-data quality audit

The Calgary Preschool MRI Dataset provides longitudinal paediatric passive-viewing fMRI (Reynolds et al., 2020). Twelve subjects were selected by a deterministic hash rule among those with repeated `task-rest` acquisitions, with no reference to quality or connectivity. For each subject, the first and last sessions were analysed with MRIQC (Esteban et al., 2017; container version `24.1.0.dev0+gd5b13cb5.d20240826`). Framewise-displacement (FD) retention at 0.2 and 0.5 mm was recomputed from per-volume records, excluding undefined FD values. These retained-frame counts, from 12 participants and 24 scans, are the empirical input to experiments B and C2 and to the unequal-record cells of experiment F; experiments F, G and K also use the HCP group connectivity described in Section 2.8. No connectivity was estimated from the images, and no claim about developmental neural change is made. Per-subject details are given in Supplementary Table S8, and mean framewise displacement against temporal SNR for the 24 scans in Supplementary Figure S5.

### 2.8 Empirical correlation structure (experiment F)

Experiments A–E use block-constant networks, in which ties are exact by construction. Experiment F tests whether the mechanism matters for graded, empirical structure. Its population baseline *R*_0_ was the group-average resting-state connectivity of the Human Connectome Project (Van Essen et al., 2013) in the 100-region Schaefer parcellation (Schaefer et al., 2018), as distributed with BrainSpace (Vos de Wael et al., 2020). We located every potential MST swap and expressed its gap in standard errors of the estimated length difference at *T* = 240; estimated the bias of a single record’s H0 level for *T* = 120–1,920; and ran eight inference cells at *n* = 120 with the generator of Section 2.2: no change with equal 240-frame records, with the Calgary FD ≤ 0.5 mm counts under random or contiguous censoring, or with a 240/120 split, and a segregation or integration increase at *T* = 240 and 960 (120 replicates per cell, with lighter bootstrap settings than the confirmatory run). Full details are in Supplementary Section S9.1.

### 2.9 Participant number, residual bias and exponent identification (experiments G and H)

Experiment G tests the prediction of Section 2.4 that group-level estimates keep a correlation-estimation bias *A*_*T*_, whose importance grows as 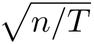, and the jackknife remedy. With no network change, it varied *n* from 40 to 1,000 at fixed record lengths (60/60 or 240/60 frames) for the block structure and the HCP structure, and analysed each replicate with the paired interval and with group-level intervals on raw and on jackknife matrices. It also estimated *A*_*T*_ and its jackknife residual directly by Monte Carlo. Experiment H refitted the power-law SIMEX curve with γ unconstrained over [0.25, 4] in 11 cells, and we tabulated how often the constrained 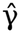 fell on a limit in every confirmatory replicate (Supplementary Section S9.1).

### 2.10 Individual recordings, generator robustness, tree shape and small samples (experiments I–L)

Experiment I cut the resting-state runs of seven HCP participants (94 regions, 1,200 frames; Cakan et al., 2023) into segments of 75–1,200 frames and compared the mean of per-segment H0 summaries with the summary of the mean segment matrix, in the recordings and in 50 stationary phase-randomised surrogates per participant (Prichard & Theiler, 1994). Experiment J varied the generator’s AR(1) coefficient (φ ∈ {0, 0.4, 0.7}) and innovation distribution (Gaussian or *t*_5_) for the loop contrast at *p* = 12. Experiment K measured the recovery of the population MST’s edges and the leaf fraction and diameter (Stam et al., 2014; Tewarie et al., 2015) of single-record and group-mean trees in HCP structure, and tested shape changes in null studies with equal or halved records. Experiment L reran the one confirmatory cell in which U2 exceeded criterion C2 at *n* = 40, with 1,200 fresh replicates and a replay of the locked code (Supplementary Section S9.1).

### 2.11 Real recordings at scale (experiment M)

Experiment M used the resting-state time courses of 339 HCP participants distributed by Neuromatch Academy (van Viegen et al., 2021): four runs per participant, two on each of two days, of 1,200 frames at a repetition time of 0.72 s, averaged within the 360 areas of the HCP multimodal parcellation (Glasser et al., 2016). We removed a linear trend from each parcel series over the run and applied no other processing. M1 repeated the segment analysis of experiment I, with 20 surrogates per run and with and without global signal regression, and added the edges and shape of each segment’s tree. M2 built null longitudinal studies. A fair coin decided which of a participant’s two days counted as visit 0, and each visit contributed a contiguous window at a random position: 600/600, 600/300 or 600/150 frames, or the Calgary FD ≤ 0.5 mm retained-frame counts. Studies drew *n* = 40 or 120 participants without replacement, used a fixed random subset of 100 parcels, and were analysed with the paired interval and with `tieaware` on raw, jackknife and truncated matrices (both windows cut to the length of the shorter from their first frame).

Because the coin makes the visit labels exchangeable, the estimand of these null studies is defined relative to a symmetrised reference, the average of the two days’ networks, relative to which the true change is zero. A declared change is therefore an apparent change induced by the measurement protocol, however much connectivity varies from day to day; the same definition applies to experiments N2, N4, N5 and P. Studies within a cell draw from one fixed pool of participants, so their Wilson intervals describe simulation uncertainty conditional on that pool. M3, added after M1 and M2 had been seen, measured how the summary and mean correlation changed with position in the run, repeated M1 with segment-wise detrending, and equalised records at matched positions, by cutting the longer window at a random position. Supplementary Section S9.2 gives the full designs of experiments M, N and P–R.

### 2.12 Controls, global signal regression and a plasmode test (experiment N)

Experiment N used the recordings and detrending of experiment M. N1 computed four further endpoints for every segment of M1: the mean and SD of the off-diagonal correlations, the mean distance 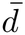 over all edges, and the selection gap 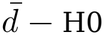, the amount by which the edges the tree selects are shorter than the average edge. The identity 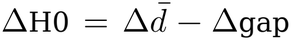 is exact; the gap reflects selection but also genuine spatial structure. N2 extended every M2 cell to 400 studies and applied the paired interval to all five endpoints, with and without global signal regression. N4 repeated the M2 null test with global signal regression, and N5 repeated the matched-position equalisation of M3 with and without it, with 200 studies per cell; both were added after the preceding results had been seen.

N3 is a plasmode in which heterogeneity is real and the change is known. For each participant and day, the correlation matrix of that day’s two runs (2,400 frames, 100 parcels) and its median lag-1 autocorrelation defined the participant’s truth, and each simulated visit was a Gaussian AR(1) record with that truth. A coin chose visit 0, and a change δ ∈ {0, 0.05, 0.15} was planted in visit 1 by blending its truth toward a block matrix. The group estimand was the change in the H0 summary of the pool-mean matrix (+0.0044 and +0.0125 for δ = 0.05 and 0.15) and the paired estimand the mean change in individual summaries (+0.0101 and +0.0282). The cells crossed δ with 600/600, 600/150 and 240/120 frames and *n* ∈ {40, 120, 240}, with 200 replicates each, and drew participants without replacement from the pool of 339. Experiment N6, added after an independent pre-submission review and fixed before it ran, repeated N3 with participants drawn with replacement, so that the sampling design matches the participant bootstrap of the group-level intervals.

### 2.13 Paediatric recordings and persistence-diagram confidence sets (experiments P–R)

Experiments P–R were designed after all earlier results had been seen and are exploratory; their designs were fixed, and their code passed a self-test on synthetic data, before any paediatric recording was analysed. Experiment P used two public resources. From ABIDE (Di Martino et al., 2014), as preprocessed by the Preprocessed Connectomes Project with the C-PAC pipeline (Craddock et al., 2013), we took the 293 typically developing children younger than 18 years whose runs passed screening rules fixed in advance, without and with global signal regression, in a 100-region subset of CC200 (Craddock et al., 2012) and in AAL (Tzourio-Mazoyer et al., 2002). Each run was split into halves, and a coin assigned the halves to visits. Visit 0 kept its whole half; visit 1 kept its whole half, a contiguous window of half or a quarter of it, or the frames retained by a transplanted Calgary FD ≤ 0.5 mm censoring mask, which censors scattered frames independently of the child’s own data. From Penn LEAD (Sevchik et al., 2025), we took the XCP-D derivatives (Mehta et al., 2024) of 24 adolescents with two resting runs, censored each run with the adolescent’s own framewise displacement at 0.2 or 0.5 mm, and chose visit 0 by a coin or as the more censored run (motion order). Every study was analysed with the paired interval, `tieaware` and the two comparators below, on raw, jackknife and equalised matrices, the longer visit being cut to the shorter visit’s number of frames.

#### Persistence-diagram confidence sets

Fasy et al. (2014) built confidence sets for persistence diagrams by bootstrapping the sup-norm distance between an estimated function and its bootstrap replicates; by the stability theorem (Cohen-Steiner et al., 2007), a band for the input is then a band for the diagram. We adapted this construction to the group-mean correlation matrix: the *sup-norm band* is 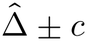, where *c* is the 0.9875 participant-bootstrap quantile of the summed sup-norm distances between the bootstrap and observed distance matrices at the two visits. Each sorted MST edge weight is 1-Lipschitz in this norm, so on the event that the input band covers, the band contains the change in the H0 summary of the expected mean matrix, at ties as elsewhere. The second comparator bootstraps the largest difference between sorted deaths, an upper bound on the bottleneck distance (Chazal et al., 2018; *bottleneck bootstrap*), and carries no guarantee at ties. Neither removes *A*_*T*_. Both are implemented in `tieaware` (module `pdband`). Experiment Q applied them to every study of M2, N4, N5 and N3 (10,200 studies) and experiment R to all 83,600 datasets of the confirmatory run, regenerated from the original code and seeds (Supplementary Section S9.2).

### 2.14 Performance measures

The measures were bias, RMSE, coverage of Δ_*f*_, mean and median interval width, directional rejection, false directional conclusions and abstention. Directional rejection means the interval excludes zero. A false directional conclusion means exclusion of zero when Δ_*f*_ = 0, or exclusion of zero on the wrong side when Δ_*f*_ ≠ 0. Network intervals used marginal error 0.0125 per endpoint (a Bonferroni share of 0.05 over four endpoints), so their nominal coverage is 0.9875 throughout; Section 3.4 reports a recomputation at 0.05 for the intervals that allow it. Monte Carlo uncertainty is reported as Monte Carlo standard errors (MCSEs) and 95% Wilson intervals. In the experiments that draw studies from a fixed pool of recordings (M, N and P), the Wilson intervals describe simulation uncertainty conditional on that pool. For 250 replicates, a coverage estimate of 0.95 has an MCSE of 0.014, and a rate of 2.5% over 400 replicates has a Wilson interval of 1.4–4.5%.

### 2.15 Software

The recommended estimator is provided as `tieaware` (version 1.3.0, MIT licence), a Python implementation whose only dependency is NumPy; it installs with `pip install ./tieaware` from the archive. Its main function, `group_h0_change(R0, R1)`, takes paired participant correlation matrices and returns the locked SIMEX union intervals (U2 and U4, under the result keys `union_simex` and `union4`; the primary recommendation), the bracketing interval, the single-extrapolant and numerical-delta intervals, and diagnostics: the fitted exponent 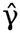 with flags for fits on a limit of its constraint and for flat SIMEX curves, and the share of entries changed by clipping correlations to [−1+10^−6^, 1−10^−6^] (Supplementary Section S2). A helper, `debiased_corr`, returns the split-record jackknife correlation matrix of Section 2.4 for use before averaging, and a second module, `pdband`, provides the persistence-diagram comparators of Section 2.13 (`pd_change_intervals`). Version 1.3.0 adds input validation and these diagnostics; the estimator itself is unchanged from version 1.1.0, and a unit test confirms that, given the same random draws, it reproduces the locked confirmatory implementation to within 10^−12^. With the default settings (*B* = 4,000; 200 × 100 SIMEX draws), one analysis of *n* = 120 participants and *p* = 100 regions takes about 45 s on one CPU core.

## 3 Results

### 3.1 The tie law: at exact ties, longer recordings did not restore coverage

At exact ties, the bias of the per-participant H0 change fell with record length at a log–log slope of −0.48 for the loop contrast and −0.49 for integration (Figure 2A–B; Table 1). That is the *T*^−1/2^ rate of Proposition 1(b). The per-participant SD fell at the same rate, so the ratio of bias to SD stayed constant: 1.57–1.61 for the loop contrast and 0.84–0.86 for integration across a 16-fold range of *T* (Figure 2C). Coverage of the population change was therefore 0% in every loop and integration cell with ε = 0 at *n* = 120, from 120 to 1,920 frames (Figure 2D). At *n* = 40 it was 0% in nine of ten cells and 1.2% in the tenth. Because the true loop change is almost zero (−0.000274), the loop intervals did not merely miss: they declared a positive change in 100% of replicates.

**Table 1.**
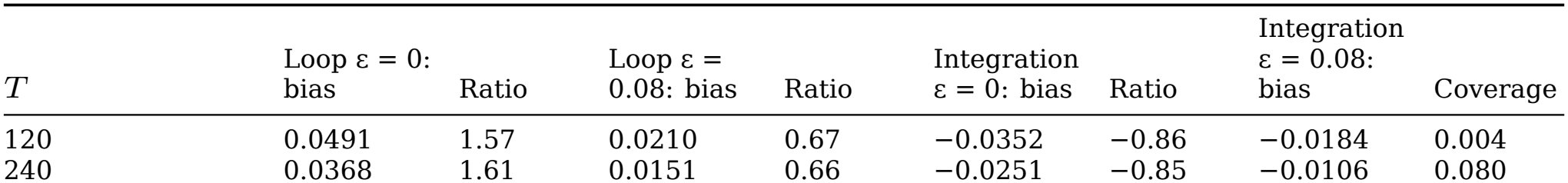
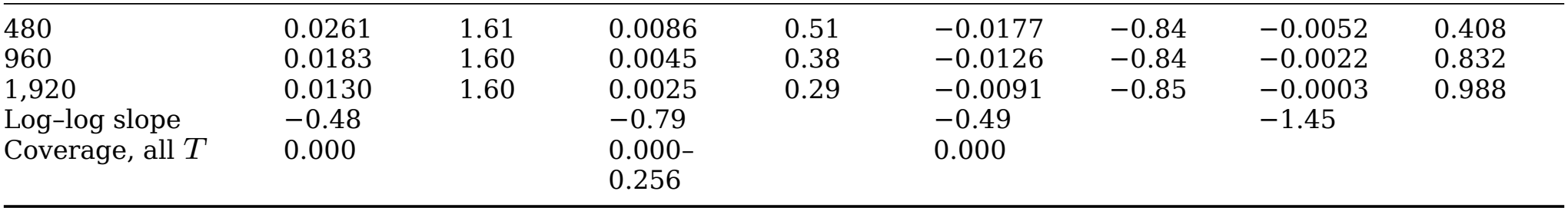
The tie law for the H0 change (experiment A, paired per-participant intervals, *n* = 120, 250 replicates per cell). Bias is the mean estimate minus Δ_*H*0_. MCSEs of bias are ≤ 0.00026 in every cell. Ratio is bias divided by the per-participant SD of the estimated change. Coverage is of Δ_*H*0_ at nominal 0.9875. True changes: loop −0.000274 (ε = 0) and 0.0458 (ε = 0.08); integration −0.0433 (ε = 0) and −0.0689 (ε = 0.08).

| *T* | Loop ε = 0: bias | Ratio | Loop ε = 0.08: bias | Ratio | Integration ε = 0: bias | Ratio | Integration ε = 0.08: bias | Coverage |
|---|---|---|---|---|---|---|---|---|
| 120 | 0.0491 | 1.57 | 0.0210 | 0.67 | −0.0352 | −0.86 | −0.0184 | 0.004 |
| 240 | 0.0368 | 1.61 | 0.0151 | 0.66 | −0.0251 | −0.85 | −0.0106 | 0.080 |
| 480 | 0.0261 | 1.61 | 0.0086 | 0.51 | −0.0177 | −0.84 | −0.0052 | 0.408 |
| 960 | 0.0183 | 1.60 | 0.0045 | 0.38 | −0.0126 | −0.84 | −0.0022 | 0.832 |
| 1,920 | 0.0130 | 1.60 | 0.0025 | 0.29 | −0.0091 | −0.85 | −0.0003 | 0.988 |
| Log–log slope | −0.48 |  | −0.79 |  | −0.49 |  | −1.45 |  |
| Coverage, all *T* | 0.000 |  | 0.000–0.256 |  | 0.000 |  |  |  |

**Figure 2.**
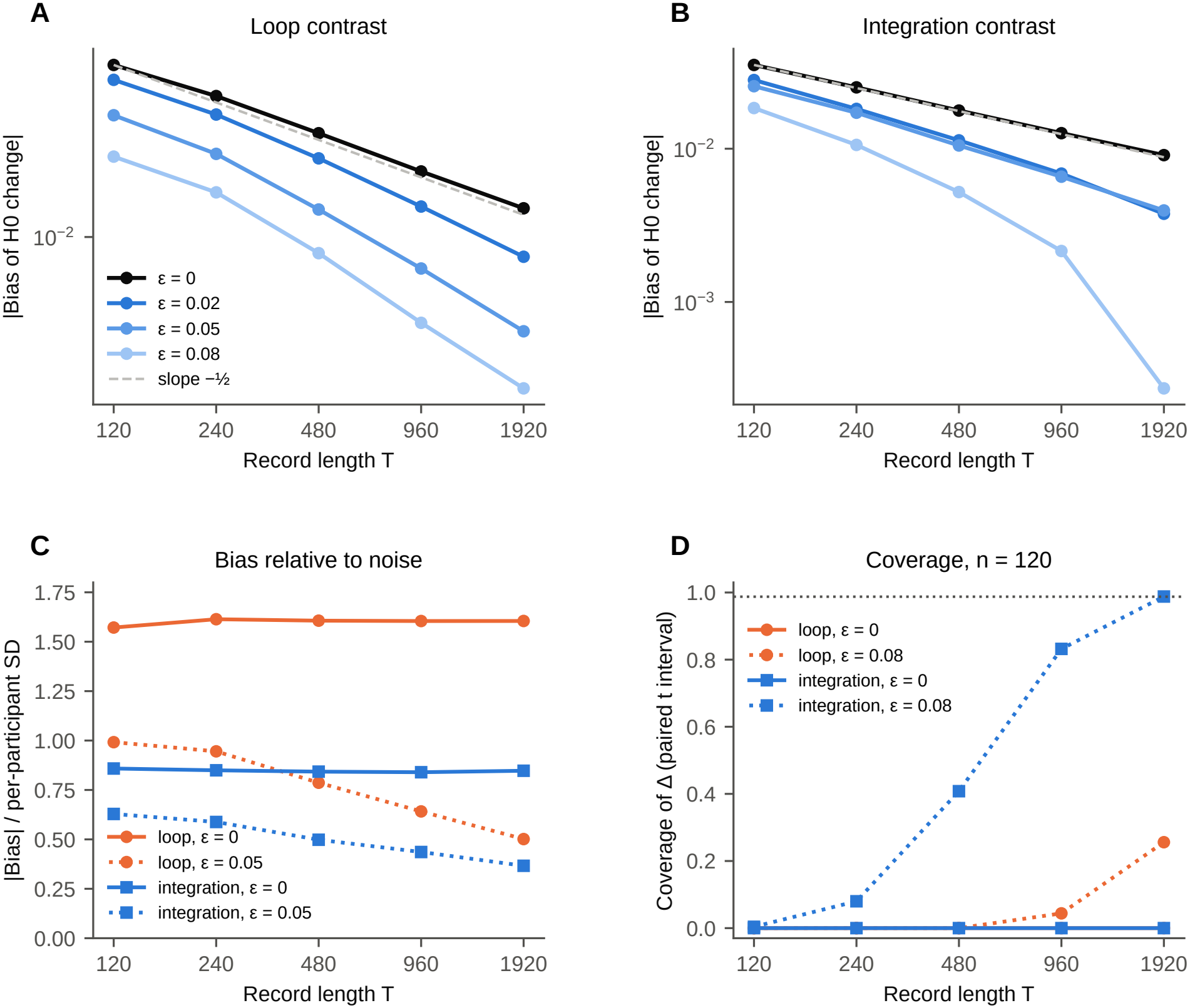
The tie law (experiment A; *n* = 120; 250 replicates per point). (A, B) Absolute bias of the per-participant H0 change against record length for four tie-breaking levels. The dashed line has slope −½. (C) Bias divided by the per-participant SD. It is flat in *T* at exact ties and declines once ties are broken. (D) Coverage of the population change by paired *t* intervals. The dotted line marks nominal 0.9875. MCSEs of bias are smaller than the markers.

Breaking ties moved the decay towards the smooth rate. For the loop contrast the slopes were −0.60, −0.73 and −0.79 at ε = 0.02, 0.05 and 0.08. For integration at ε = 0.08 the bias crossed zero near *T* = 1,920 (slope −1.45), and coverage rose from 0.4% at *T* = 120 to 98.8% at *T* = 1,920. This is the crossover predicted by Proposition 1(d). Record length helps only once it is large relative to the squared inverse of the gap between competing edges.

The smooth endpoints behaved as expected. Coverage was 96.8–100% for segregation and mean FC in every experiment-A cell. The permutation contrast, a built-in negative control whose topological truth is zero, gave |bias| ≤ 0.00054 and 96.4–100% coverage. H1 did not follow one law. Its bias was non-monotone in *T* (largest at 240 frames), with shallow slopes (−0.12 to −0.34 for the loop contrast), and loop coverage varied between 18% and 84% (Supplementary Table S1).

### 3.2 The bias grows with network size

Larger networks contain more near-tied candidate edges. At ε = 0 the loop H0 bias was 5.1 per-participant SDs at *p* = 48 and 6.8 at *p* = 96, for both *T* = 240 and *T* = 960 (Figure 3A; Supplementary Table S2). The ratio stayed invariant in *T*, as at *p* = 12. At *p* = 96 the bias was 2.4 times the true loop change at *T* = 240 (0.093 against 0.038). For integration the estimated change was about five times its true value of −0.0050 (bias −0.021), so the direction was right but the magnitude grossly inflated (Figure 3B). Tie-breaking at ε = 0.02 reduced the loop ratio only modestly (to 5.8 at *p* = 96, *T* = 240), because larger networks contain more near-ties at any fixed ε. Coverage of the H0 change was 0% in every experiment-E cell, while segregation and mean FC covered at 96.8–100%.

**Figure 3.**
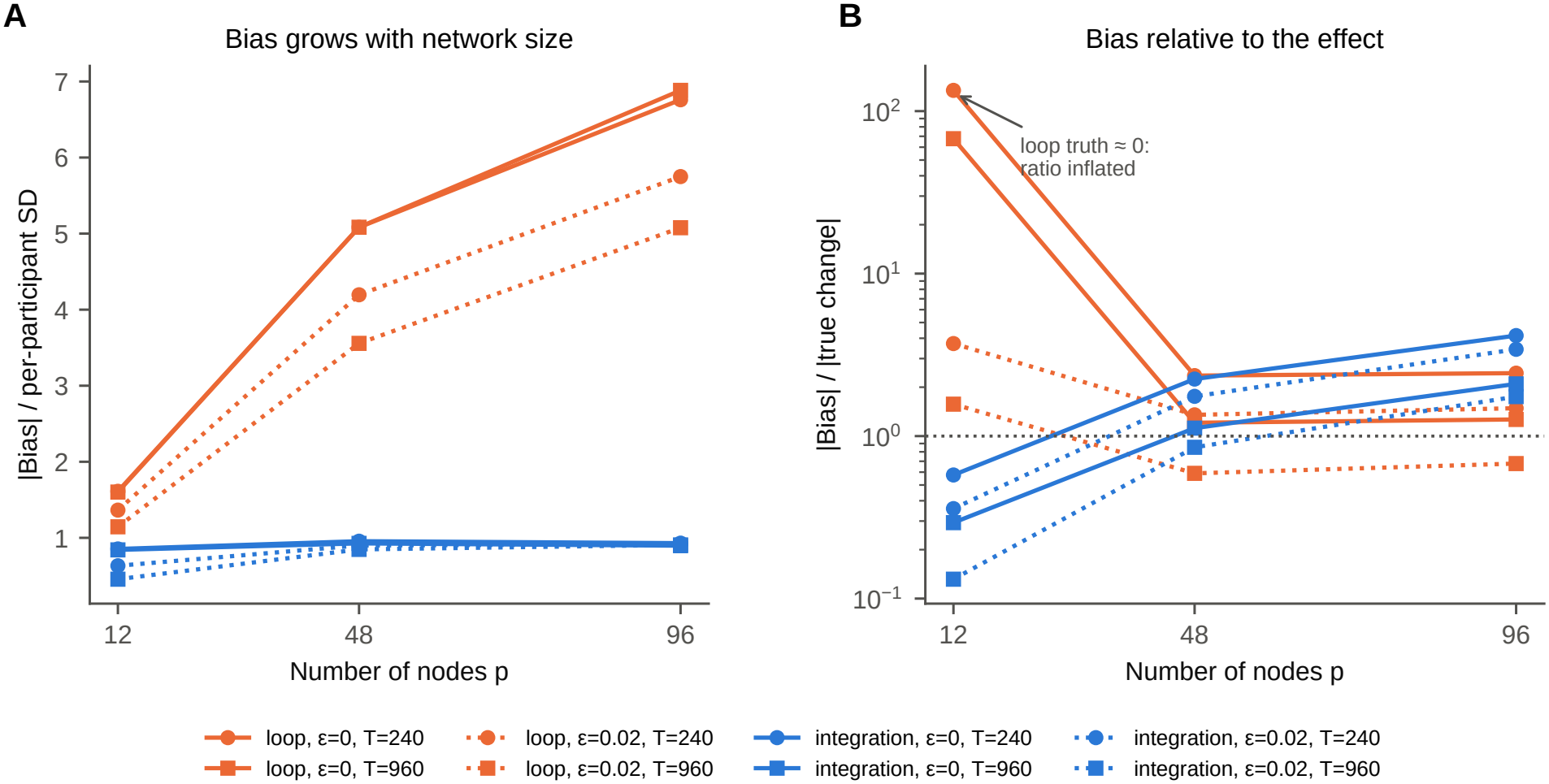
Network size (experiment E; *n* = 120; 250 replicates per point). (A) Bias of the H0 change divided by the per-participant SD. (B) Bias divided by the absolute true change (log scale). At *p* = 12 the loop truth is nearly zero, so the ratio is very large.

### 3.3 Unequal retained frames manufacture longitudinal change

With no network change and equal 240-frame records, false directional conclusions occurred at the nominal rate (1.2% at *n* = 40 and 120; Supplementary Table S3). Unequal records produced false change whose sign followed the record-length imbalance: the bias was −0.0150 for 240/120 frames and +0.0151 for 120/240. For the 240/120 ratio, the false-direction rate was 18.2%, 75.0% and 100% at *n* = 12, 40 and 120, rising with *n* as Proposition 1(c) predicts.

The Calgary retention counts reproduced the problem at realistic imbalance. Twelve subjects differed between visits by up to 151 retained frames at FD ≤ 0.2 mm (Figure 4A). Using these counts, the paired per-participant analysis declared a developmental change in H0 in 63.6% (FD ≤ 0.5 mm) and 75.0% (FD ≤ 0.2 mm, pairs with ≥ 60 frames) of null studies at *n* = 120. The unrestricted FD ≤ 0.2 mm scenario gave a lower rate (14.4%). This is not because it is safer: its 7- and 16-frame visits inflate the standard error. H1 showed the same pattern more weakly (up to 93% for 240/120 at *n* = 120). Segregation and mean FC remained at 0–2.4% throughout, so the failure is specific to the topological summaries.

**Figure 4.**
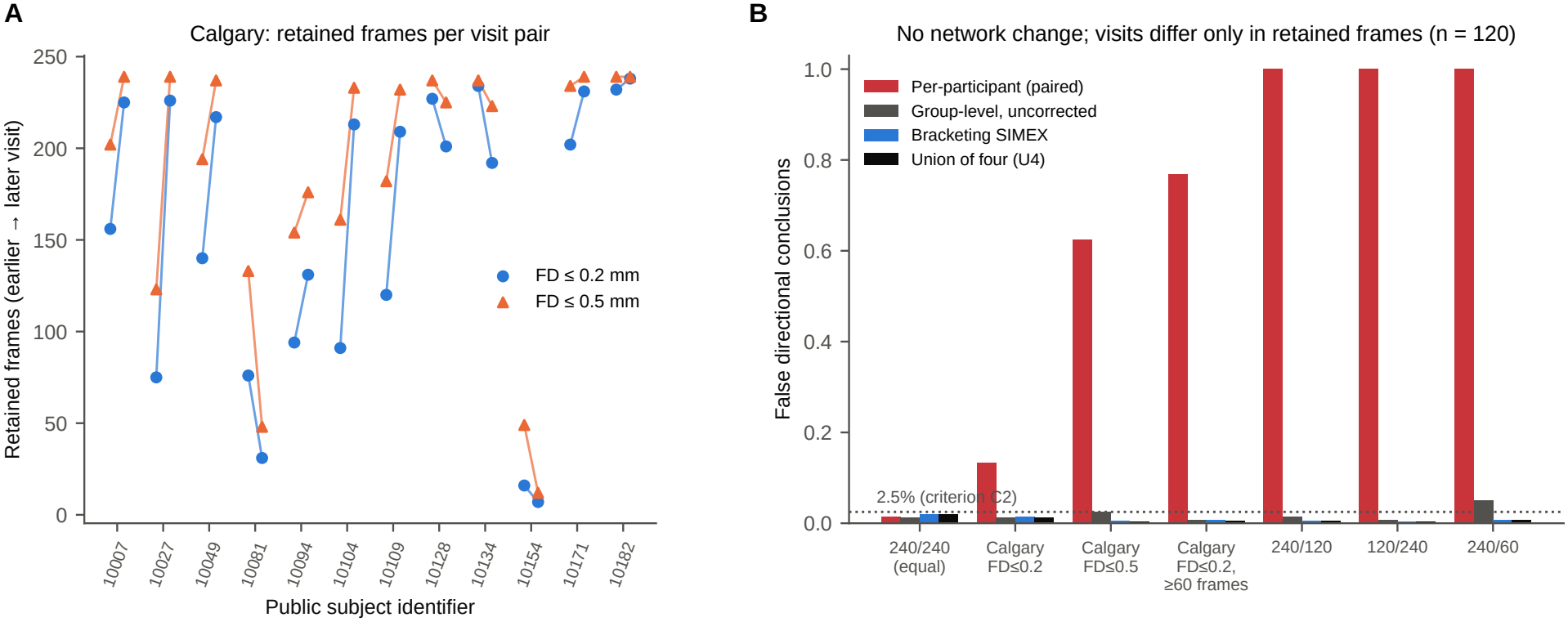
Unequal retained frames manufacture topological change. (A) Frames retained at each visit for the 12 public Calgary subjects at two FD thresholds. (B) False directional conclusions for the H0 change when no network change exists, by retained-frame scenario (*n* = 120, ε = 0, 400 replicates per bar, confirmatory run). Results are shown for per-participant paired intervals, the uncorrected group-level interval, the bracketing SIMEX interval and the four-way union. The dotted line marks the 2.5% criterion.

In the confirmatory run (fresh seeds, 400 replicates per cell), the group-level corrected intervals removed the effect (Figure 4B). Across all seven frame scenarios and three tie levels at *n* = 120, the maximum false-direction rate was 2.0% for the bracketing SIMEX interval and 2.5% for the four-way union, compared with 1.0–2.0% under equal records for the same methods. The locked criterion was defined at *n* = 120. At *n* = 40, a secondary result that the protocol required us to report, the worst cell was higher: 4.0% for the SIMEX union U2 and for the bracketing interval (16 of 400 replicates; Wilson interval 2.5–6.4%) and 2.75% for the four-way union U4. All three maxima occurred with the Calgary FD ≤ 0.5 mm counts at ε = 0.05 (Supplementary Tables S3b and S7). Experiment L examined this cell further (Supplementary Table S14). A replay of the locked code reproduced the original 400 replicates exactly, the next 800 replicates of the same seed sequence gave 1.5% for U2, and 1,200 fresh replicates gave 1.4%, so the 4.0% is most plausibly a chance excursion. The follow-up did show the small residual that Section 2.4 predicts for unequal records: with raw matrices the U2 estimate was biased upward by 0.17 SDs at *n* = 40 and 0.32 SDs at *n* = 120, and jackknife-debiased or frame-equalised matrices reduced this to at most 0.06 SDs (Supplementary Section S9.5). Participant-level split-record extrapolation (assumed rate ½) reduced but did not remove the effect. At exact ties it gave 7–10% false directions for the 240/120 and 120/240 ratios, but 87–90% for 240/60 and for the unrestricted Calgary FD ≤ 0.2 mm scenario, which contains very short visits (Supplementary Table S3c and Figure S3).

### 3.4 Correcting the bias: tournament and confirmatory test

No method passed all four criteria in the tournament (Supplementary Table S5 and Figure S1), and the failures fell into the two regimes predicted by Section 2.4. Methods whose implicit model is an exact tie (√-noise SIMEX, the κ = *n*^1/3^ numerical delta, tie pooling and the fine-temperature matrix-tree estimator) reached 0.96–1.00 coverage at ε = 0 even at *p* = 96 but failed when ties were near rather than exact, the last two collapsing to 0.00–0.54. Methods that assume smoothness (quadratic SIMEX and the ordinary bootstrap, κ = 1) reached 0.97–0.99 once ties were broken but fell to 0.32 and 0.09 at 96-node exact ties. Per-record corrections did not reach the population target: Ledoit–Wolf shrinkage, Marchenko–Pastur clipping and the within-record bootstrap correction all had 0% coverage, and at *p* = 96 shrinkage and clipping increased the bias (0.190 and 0.172, against 0.093 for the paired estimate; Figure S2). Aggregating first fixed most of the bias but not the interval. At *p* = 96 (loop, ε = 0, *T* = 240) the uncorrected group-level bias was 0.0087, which √-noise SIMEX reduced to −0.00003, yet the uncorrected percentile interval covered at 0% at *p* ≥ 48, consistent with a bias/SE ratio that is *O*(1) rather than vanishing. Averaging Fisher-*z* values gave the same minimum coverage as the arithmetic mean (0.615) and more false change under unequal records (24.7% against 7.3%), and the log-Euclidean mean was worse on both counts (0.445 and 100%).

In the confirmatory run on fresh seeds, both locked hypotheses passed all four benchmark criteria (Table 2; Figure 5). The SIMEX union (U2) and the four-way union (U4) each reached minimum coverage of 0.972 (C1) and 0.985 (C3), with median width 1.15– 1.16 times the naive paired width. Both sat exactly at the C2 limit, with a worst-cell false-direction rate of 2.5% (Wilson interval 1.4–4.5%). Under equal records the same methods showed 1.0–2.0% false directions. Pooled over the 280 coverage cells (66,800 datasets), coverage was 0.990 for U2 and 0.991 for U4, against nominal 0.9875; the minimum observed coverage in any single cell was 0.964 for both, at *n* = 40 with participant heterogeneity. Minima over many cells are noisy, so that cell alone does not show undercoverage, but pooled coverage does not establish coverage in every regime either. A perfectly calibrated interval would exceed a worst-cell rate of 2.5% in 24% of such grids (Section 2.6), so this result is consistent with nominal behaviour at *n* = 120. It does not show that no residual unequal-record bias exists. At *n* = 40 the worst unequal-record cell reached 4.0% for U2, which experiment L attributes to chance (Section 3.3), and experiment G shows a residual bias emerging as *n* grows at fixed record length (Section 3.8).

**Table 2.** Confirmatory run: locked criteria and secondary results for H0 (fresh seeds; 83,600 datasets). C1 is minimum coverage (*p* = 12, *T* ≥ 240, *n* = 120, no heterogeneity; required ≥ 0.95). C2 is maximum false-direction rate under unequal frames (*n* = 120; ≤ 0.025). C3 is minimum coverage at *T* = 960 for *p* ∈ {48, 96, 192} (≥ 0.90). C4 is median width relative to the paired interval (≤ 3). Secondary columns give minimum coverage under heterogeneity, at *n* = 40, at *T* = 120, and over all large-network cells. Cells that combine *n* = 40 with heterogeneity fall in neither secondary column; over all 280 coverage cells the minimum was 0.964 for U2, U4 and the bracketing interval. An asterisk marks exploratory methods introduced in this run; bold marks the two locked union rules.

| Method | C1 | C2 | C3 | C4 | Het. | *n*=40 | *T*=120 | All C3 | Pass |
|---|---|---|---|---|---|---|---|---|---|
| Per-participant paired *t* | 0.000 | 1.000 | 0.000 | 1.00 | 0.000 | 0.000 | 0.000 | 0.000 | No |
| Group-level percentile | 0.584 | 0.050 | 0.000 | 1.04 | 0.404 | 0.560 | 0.576 | 0.000 | No |
| Numerical delta, κ = 1 | 0.928 | 0.033 | 0.040 | 1.04 | 0.936 | 0.932 | 0.928 | 0.030 | No |
| Numerical delta, κ = *n*<sup>1/6</sup> | 0.960 | 0.045 | 0.495 | 1.02 | 0.956 | 0.952 | 0.948 | 0.495 | No |
| Numerical delta, κ = *n*<sup>1/3</sup> | 0.948 | 0.058 | 0.670 | 1.01 | 0.940 | 0.956 | 0.956 | 0.670 | No |
| Union of numerical deltas | 0.968 | 0.030 | 0.925 | 1.09 | 0.968 | 0.968 | 0.964 | 0.905 | No |
| SIMEX, quadratic | 0.948 | 0.025 | 0.085 | 1.09 | 0.952 | 0.960 | 0.940 | 0.060 | No |
| SIMEX, √-noise | 0.972 | 0.038 | 0.660 | 1.11 | 0.960 | 0.960 | 0.960 | 0.600 | No |
| SIMEX, rational | 0.900 | 0.058 | 0.170 | 3.70 | 0.916 | 0.912 | 0.900 | 0.140 | No |
| SIMEX, AIC average* | 0.972 | 0.028 | 0.755 | 1.11 | 0.968 | 0.968 | 0.956 | 0.755 | No |
| SIMEX, power exponent* | 0.972 | 0.030 | 0.960 | 1.13 | 0.968 | 0.964 | 0.956 | 0.955 | No |
| SIMEX, bracketing interval* | 0.972 | 0.020 | 0.985 | 1.15 | 0.968 | 0.976 | 0.972 | 0.975 | Yes |
| **Union of SIMEX (U2)** | **0.972** | **0.025** | **0.985** | **1.15** | **0.968** | **0.972** | **0.976** | **0.975** | **Yes** |
| **Union of four (U4)** | **0.972** | **0.025** | **0.985** | **1.16** | **0.972** | **0.976** | **0.976** | **0.975** | **Yes** |
| Group-size Richardson, adaptive* | 0.996 | 0.000 | 1.000 | 4.58 | 0.996 | 0.996 | 1.000 | 0.995 | No |
| Group-size Richardson, two-term* | 1.000 | 0.000 | 1.000 | 3.82 | 1.000 | 1.000 | 1.000 | 1.000 | No |

**Figure 5.**
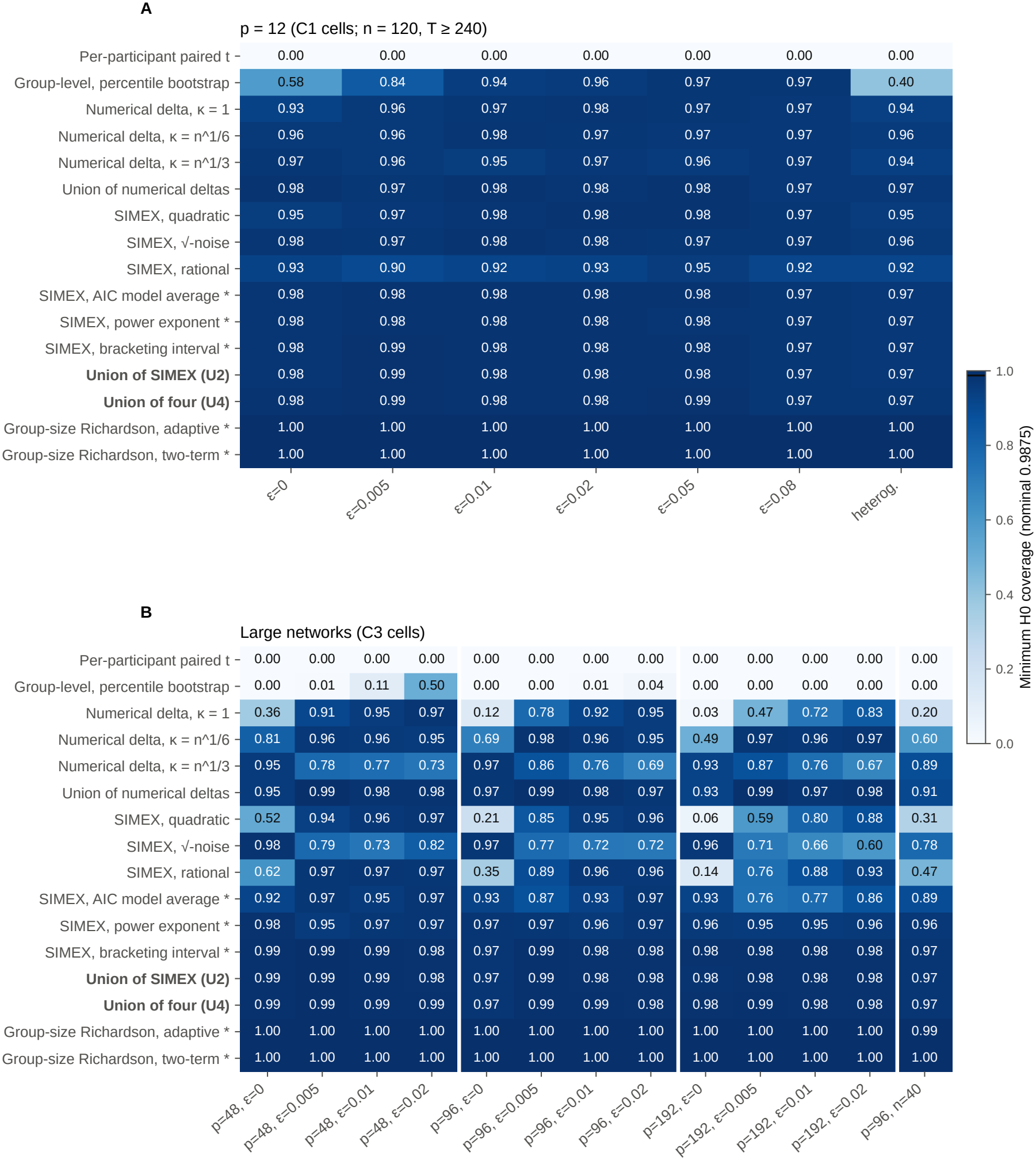
Confirmatory run: minimum H0 coverage by method and condition. Each cell shows the worst coverage across the cells in that condition (*n* = 120 and *T* ≥ 240 unless stated; 250 replicates per cell at *p* = 12, 200 at larger *p*). (A) *p* = 12 by tie-breaking level, and with participant heterogeneity. (B) Large networks; white separators divide *p* = 48, 96 and 192, and *p* = 96 with *n* = 40. An asterisk marks exploratory methods introduced in the confirmatory run; U2 and U4 (bold) are the locked confirmatory union rules.

Among the exploratory methods, the bracketing SIMEX interval also passed all four criteria (C1 0.972, C2 2.0%, C3 0.985, C4 1.15), with worst coverage 0.968 under participant heterogeneity, 0.976 at *n* = 40, 0.972 at *T* = 120 and 0.975 over all large-network cells. The power-law SIMEX extrapolant missed only C2 (3.0%), with C3 coverage 0.96. The AIC model average failed C2 (2.8%) and C3 (0.755), and the rational extrapolant failed C3 (0.17, and 3.7 times the paired width). The two group-size Richardson estimators were valid everywhere (coverage ≥ 0.995) but 3.8 and 4.6 times wider than the paired interval, so they failed C4. The single-extrapolant SIMEX and numerical-delta intervals each failed in the regime their extrapolant does not model (Figure 5). The uncorrected group-level interval covered at only 0.58 at *p* = 12 exact ties and at 0 at large *p*. No interval was non-finite or abstained.

#### Sensitivity to the interval level

Every interval was run at the per-endpoint level 0.0125. Recomputed exactly at α = 0.05 for the intervals that allow it, U2 covered at 0.964 pooled over the 280 coverage cells, against nominal 0.95. Its lowest cell, 0.876 (219 of 250 replicates), was the permutation contrast at *n* = 40 with participant heterogeneity, and it is the only one of the 280 cells whose shortfall remains significant after a Bonferroni correction over cells; at the confirmatory level no cell’s shortfall does, for U2 or for U4. The evidence for the 0.0125 level is therefore stronger, and for U4 it is confined to that level (Supplementary Section S9.7 and Table S36).

### 3.5 Mechanism, large networks and power

The power-law extrapolant estimates the exponent with which the group-level bias scales with the noise scale. Proposition 1 predicts γ = 1 at exact ties and γ = 2 in the smooth limit, with larger local exponents possible in between. For the loop contrast at ε = 0, the mean fitted exponent was 1.067, 1.045 and 1.042 at *p* = 48, 96 and 192 (Supplementary Figure S9A). It rose monotonically with tie-breaking, to 1.55, 1.42 and 1.31 at ε = 0.02, and stayed closer to 1 in larger networks, where more edges lie within the noise scale of a tie. The integration contrast, whose MST is less degenerate, gave intermediate mean values (1.15–1.30; Supplementary Figure S9B), although at large *p* about half of its fits sat on the lower limit (Section 3.9). The AIC model average agreed independently: its weight on the √-noise model was 0.75–0.91 at ε = 0 and 0.08–0.11 at ε = 0.02 (Supplementary Figure S9C). This pattern is what Proposition 1 predicts if the group-level bias arises from nondifferentiability at MST ties. It is consistent with that mechanism rather than proof of it, and at *p* = 12 the exponent was poorly identified (Section 3.9).

In large networks each single extrapolant failed in the regime it does not model (Figure 6A–C). Quadratic SIMEX covered at 0.52, 0.21 and 0.06 at exact ties for *p* = 48, 96 and 192. √-noise SIMEX covered at 0.60–0.83 once ties were broken. The bracketing interval and the four-way union stayed at ≥ 0.975 in every cell.

**Figure 6.**
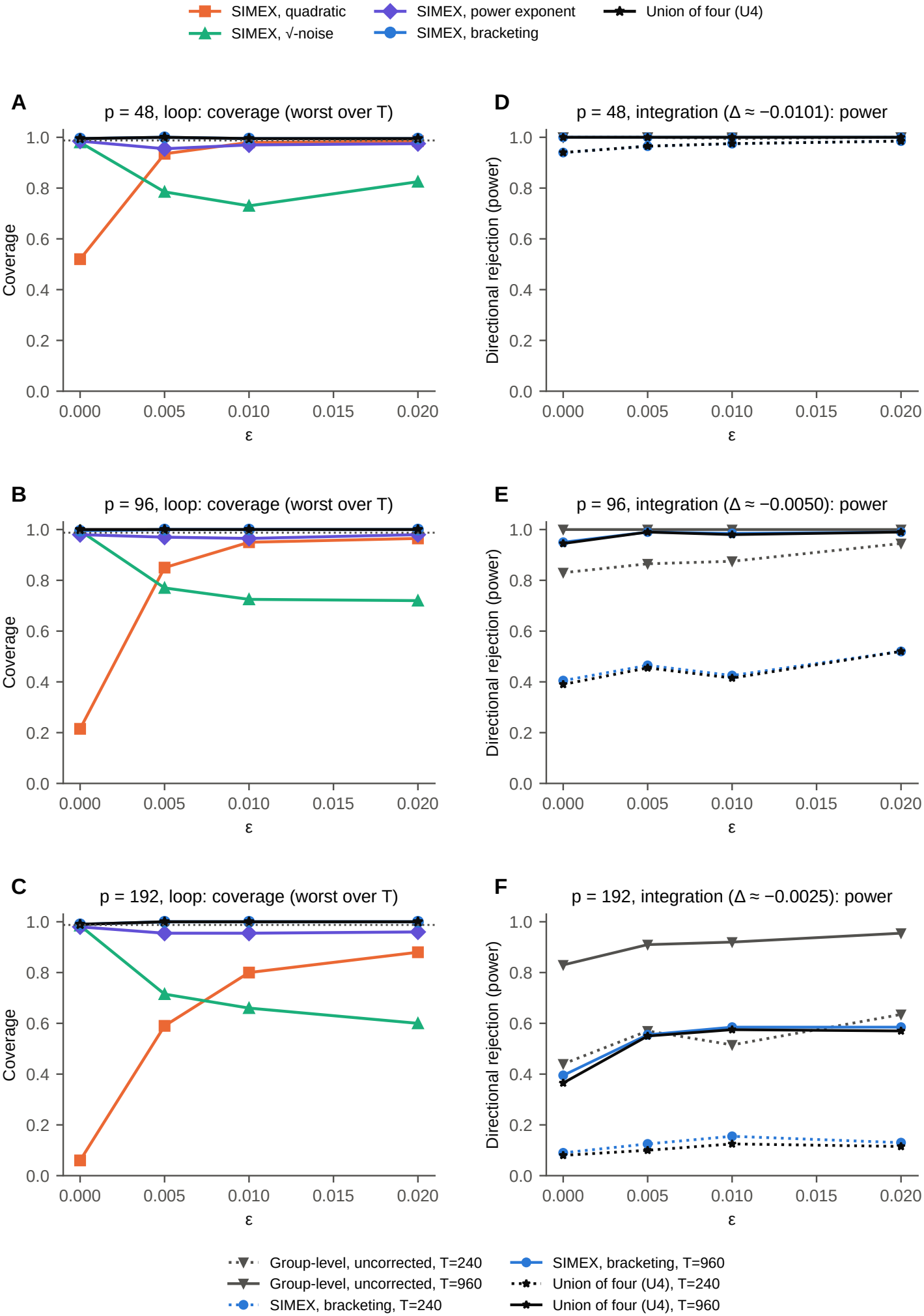
Large networks. (A–C) Coverage of the loop H0 change (worst over *T*) for single extrapolants, the bracketing interval and the four-way union at *p* = 48, 96 and 192. The dotted line marks nominal 0.9875. (D–F) Power for the integration contrast, whose true change shrinks with *p*, at *T* = 240 (dotted) and 960 (solid). The uncorrected group-level interval has higher power but low coverage at exact ties (Figure 5).

The price of high coverage was power for small effects in large networks (Figure 6D–F). The true integration changes were −0.0101, −0.0050 and −0.0025 at *p* = 48, 96 and 192. The bracketing interval’s power at *T* = 240 and 960 was 0.94–1.00 for *p* = 48, 0.41–0.99 for *p* = 96 and 0.09–0.59 for *p* = 192, rising with *T* in each case. The per-participant paired interval showed apparent power of 1.0 in every cell, but this is an artefact of bias: its coverage was 0. Median RMSE over large-network cells was 0.0014 for the bracketing interval’s centre, against 0.0253 for the paired estimate. At *p* = 12 the corresponding values were 0.0027 and 0.0160. The smooth control endpoints covered at ≥ 0.95 for every group-level and paired method in both C1 and C3. For H1 at *p* = 12, the group-level interval had median coverage 0.992 (minimum 0.84), against median 0.688 (minimum 0.00) for paired intervals.

### 3.6 Empirical correlation structure

The empirical group connectivity contains many near-ties (Figure 7A). Of the 4,851 non-tree edges, 233 could swap into the MST with a gap smaller than one standard error of the estimated length difference at *T* = 240, and the smallest gap was 0.02 standard errors. By the two-tree crossover of Proposition 1(d), *T* ≈ *v*^2^/*δ*^2^ applied to each gap separately, resolving the 20 smallest gaps would need a median of about 34,000 frames, roughly 19 hours at a 2-s repetition time. These near-ties change the tree itself (experiment K; Supplementary Figure S10C–D; Supplementary Table S15). The MST of a single 240-frame record contained on average 71% of the edges of the population MST, and still only 91% at 3,840 frames, against 97% for the MST of the mean of 120 participant matrices. Shape metrics moved less, but halving one visit’s frames made a paired *t* test declare a change in leaf fraction in 19.7% of 300 null studies, against 2.7% with equal records.

**Figure 7.**
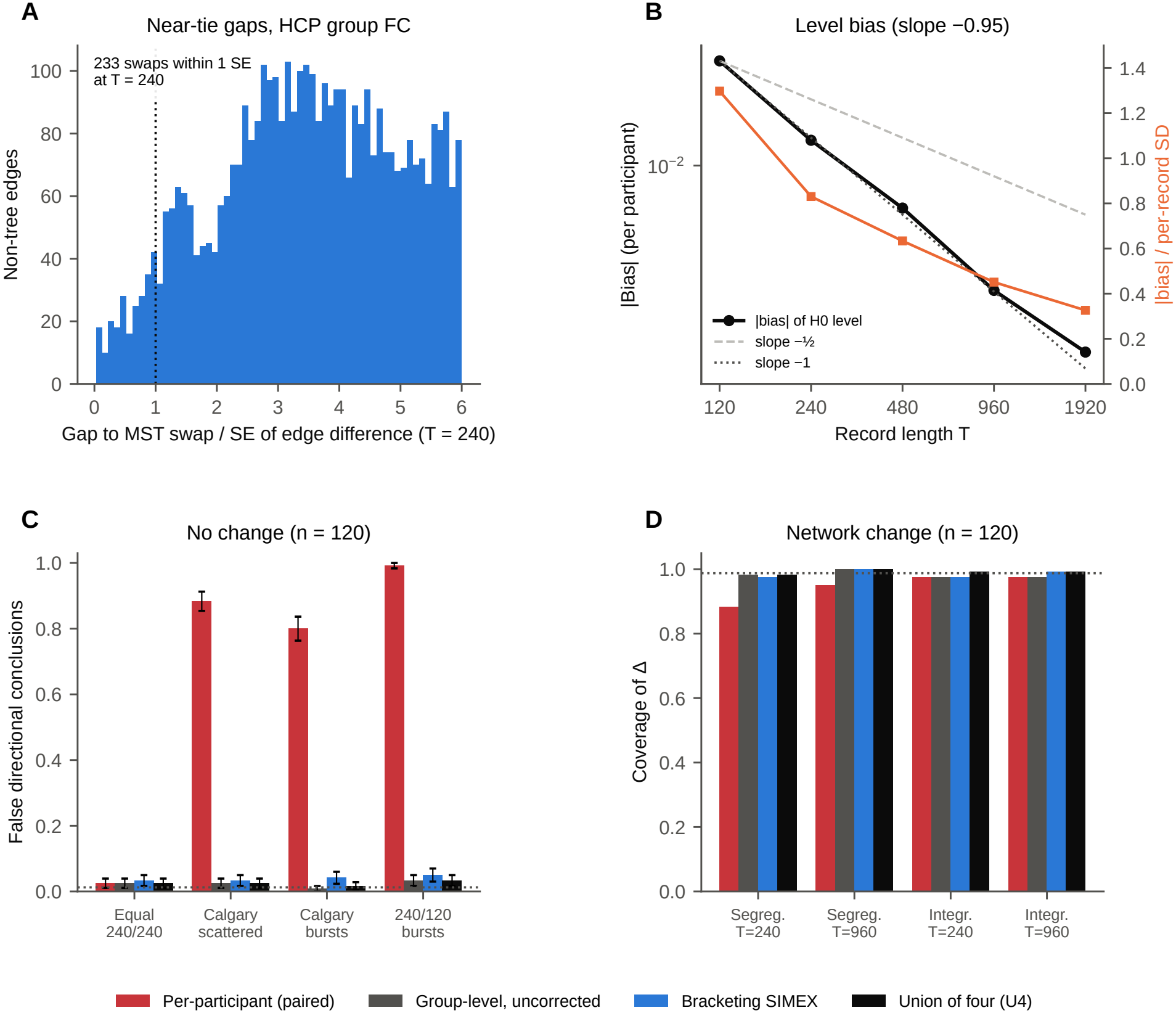
Empirical correlation structure (experiment F; HCP group connectivity, Schaefer 100 regions). (A) Gaps between non-tree edges and the MST edges they could replace, in units of the standard error of the estimated length difference at *T* = 240. (B) Bias of a single participant’s H0 level against record length (black, left axis) and bias per record SD (orange, right axis); reference slopes −½ and −1. (C) False directional conclusions with no network change (*n* = 120, 120 replicates per bar, binomial SE bars; dotted line marks nominal 1.25%). (D) Coverage under segregation and integration changes at *T* = 240 and 960. The dotted line marks nominal 0.9875.

A single participant’s H0 level was biased by −0.0126 at *T* = 240, or 0.83 per-record SDs (Figure 7B). Over 120–1,920 frames the bias decayed with slope −0.95, so graded empirical structure sits in the crossover regime rather than at exact ties, and bias/SD fell only from 1.30 to 0.33. Unequal records turned this level bias into false change: with the Calgary FD ≤ 0.5 mm counts, the per-participant analysis declared change in 88.3% of null replicates when frames were removed at random and in 80.0% when they were removed in contiguous bursts, and a 240/120 split gave 99.2%. The group-level intervals held false change at 0.8–5.0% across these cells (Figure 7C; Supplementary Table S9a), a large improvement but, with 120 replicates and lighter bootstrap settings, not evidence of nominal calibration; the equal-record cell showed a similar excess (2.5–3.3%) for every method. For the two changes studied, the per-participant bias largely cancelled between visits of equal length, and the group-level methods covered at 97.5–100% at almost no cost in width (Figure 7D; Supplementary Tables S9b and S9c).

### 3.7 Record-length dependence in individual recordings

In the seven HCP recordings of experiment I, the per-segment H0 summary fell at every halving of the record from 600 to 75 frames in every participant (Supplementary Figure S10A; Supplementary Table S16). Halving a record from 300 to 150 frames lowered it by 0.012 on average (range 0.005–0.020; paired *t*_6_ = −6.2, *p* < 0.001). The gap between the mean of per-segment summaries and the summary of the mean segment matrix, which uses the same frames and isolates the effect of summarising before averaging, scaled with a log–log slope of −1.16 (Supplementary Figure S10B), close to the −0.95 of simulated records with HCP structure, and stationary phase-randomised surrogates reproduced 74–90% of it. With seven participants this illustrates that the effect exists in real recordings; experiment M measures it in 339 (Section 3.11). Full results are in Supplementary Section S9.5.

### 3.8 Participant number at fixed record length

Experiment G confirmed both parts of the decomposition in Section 2.4 (Supplementary Figure S11; Supplementary Table S12). With equal 60-frame records and no change, every method declared change in 0–1.5% of replicates, as the cancellation of *A*_*T*_ predicts. With 240/60 frames, the per-participant analysis declared change in 100% of replicates, with a bias that grew with 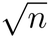 (Proposition 1c). The raw group-level estimates removed most of this bias, but not all: for U2 on raw matrices, bias divided by the SD of the estimate rose to 1.20 at *n* = 1,000 in the block structure and 2.28 at *n* = 400 in the HCP structure, and false change rose to 4.5% and 41.2%, as the correlation-estimation bias *A*_*T*_ predicts. With jackknife-debiased participant matrices, U2 declared change in 0–2.0% of replicates in every cell, against nominal 1.25%, and its intervals were 8–9% wider. The jackknife therefore addressed the leading term of *A*_*T*_, and the SIMEX unions the selection term; both were needed (Supplementary Section S9.5).

### 3.9 Exponent identification and the [1, 2] constraint

In the confirmatory run the constrained exponent often sat on a limit: pooled over all fits it was at 1 in 48.2% and at 2 in 18.9% (Supplementary Table S11b). Experiment H showed that at *p* = 48 the exponent was well identified (unconstrained median 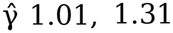, and 1.51 at ε = 0, 0.01 and 0.02), whereas at *p* = 12 it was not, and there the [1, 2] constraint acted as regularisation and reduced the RMSE of the estimate (Supplementary Table S11a and Figure S7). Because exponents above 2 are possible in the crossover, 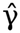 at the upper limit is not evidence of the smooth regime, and boundary or flat-curve fits should be flagged rather than read as a regime classification (Supplementary Section S9.5).

### 3.10 Robustness to autocorrelation and non-Gaussian innovations

The tie law did not depend on the generator’s autocorrelation or on Gaussian innovations (experiment J; Supplementary Table S13). At exact ties the ratio of the paired bias to the per-participant SD stayed between 1.52 and 1.61 for φ from 0 to 0.7, and the paired interval covered at 0% in all 12 cells. The SIMEX union U2 covered at 0.976–1.000, U4 at 0.984–1.000 and the bracketing interval at 0.976–1.000, against nominal 0.9875. These checks cover one contrast in a 12-node network (Supplementary Section S9.5).

### 3.11 Real recordings at scale

#### Record length (M1)

In 339 participants, shortening a record below 300 frames lowered the per-segment H0 summary (Figure 8A; Supplementary Tables S17 and S18). Halving a record from 300 to 150 frames lowered it by 0.006 on average, in 84% of participants (*t*_338_ = −14.9), and halving it from 150 to 75 frames lowered it by 0.018, in 97% (*t*_338_ = −40.9). Stationary surrogates gave −0.009 and −0.020 for these two halvings, so finite-record sampling alone produces an effect of this size. Longer records did not behave as finite-record sampling predicts: from 1,200 to 600 frames the summary fell by 0.008 where surrogates showed no change, and from 600 to 300 frames it rose by 0.003. The summary of the mean segment matrix rose as segments shortened, and the gap between the two estimators scaled with a log–log slope of −0.85 (surrogates −1.05; Figure 8B). The tree itself was poorly determined: the MST of a full run contained 35% of the edges of the same participant’s MST on the other day, and the MST of a 150-frame segment 24%, a figure that combines sampling error with real day-to-day differences.

**Figure 8.**
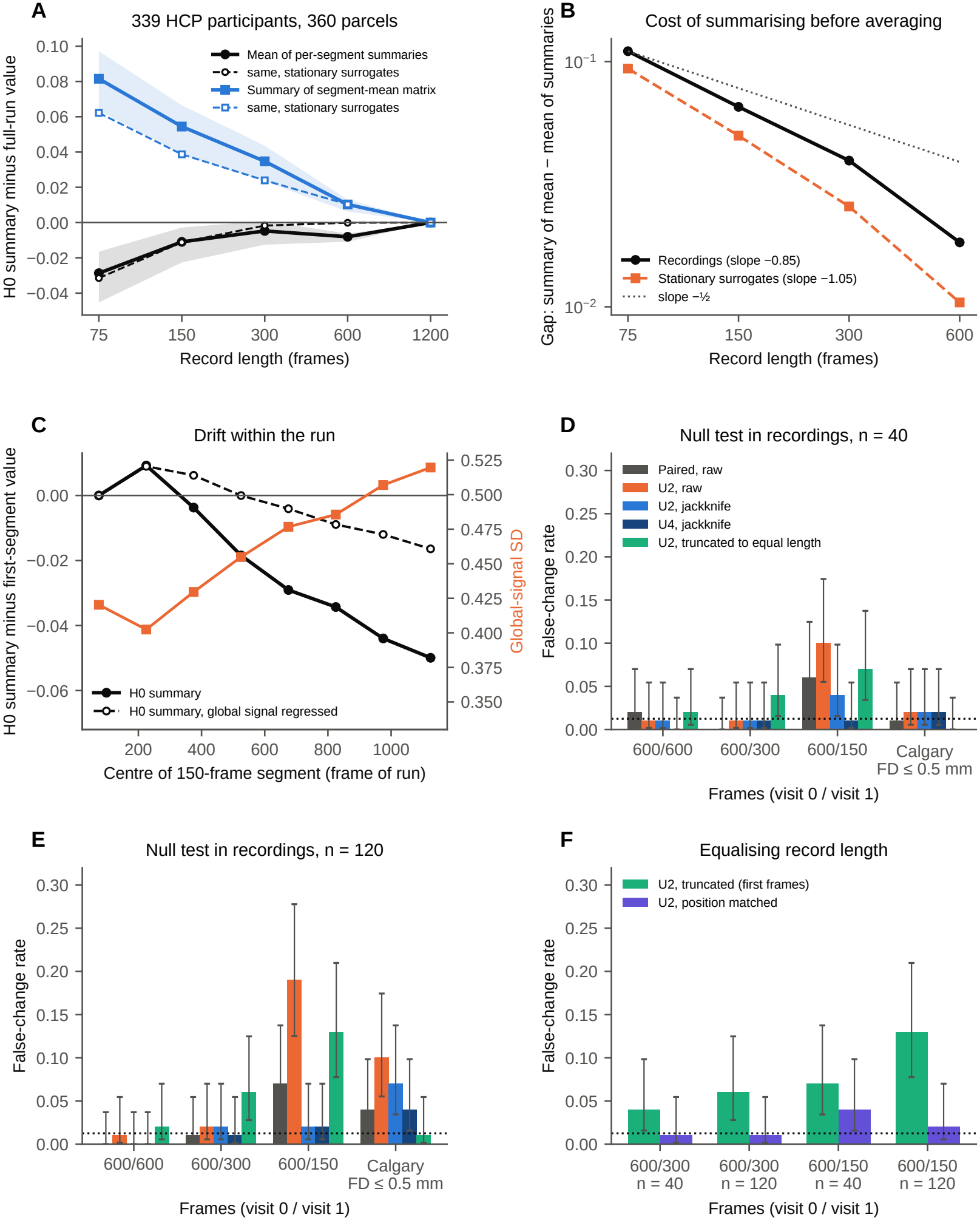
Real recordings at scale (experiment M; 339 HCP participants). (A) H0 summary by record length, relative to each participant’s full-run value (360 parcels; mean over four runs). Solid lines are means over participants and bands are interquartile ranges, for the mean of per-segment summaries (black) and the summary of the mean segment matrix (blue). Dashed lines are means over 20 stationary phase-randomised surrogates per run. (B) Gap between the two estimators against record length (log–log scale) for recordings and surrogates. (C) Drift within the run: mean H0 summary of the eight consecutive 150-frame segments, relative to the first, without and with global signal regression (left axis), and SD of the global signal in the same segments (orange, right axis). (D, E) Null studies built from the recordings of two scanning days in random order, so that the true change relative to the symmetrised two-day reference is zero (100 parcels; 100 studies per bar): rate of declared change by retained frames at the two visits, for *n* = 40 and 120. Bars show the per-participant paired interval on raw matrices, the SIMEX union U2 on raw matrices, U2 and U4 on jackknife matrices, and U2 after both windows were truncated to equal length. (F) U2 after equalising record length by truncation to the first frames, as in D and E, or at matched positions in the run. Error bars are 95% Wilson intervals, which describe simulation uncertainty conditional on the pool of participants; dotted lines mark nominal 1.25%. most 2.0% of 200 studies in the four cells, U4 in 1.0% and the paired analysis in at most 2.0%. Without it, U2 declared a change in at most 3.0% (Wilson 95% interval 1.4–6.4% in the worst cell), so matching positions reduced false change from up to 13% to a few per cent without bringing every cell to the nominal rate (Table 3; Supplementary Table S29).

#### Null test (M2)

Table 3 collects the false-change rates of all null tests in the HCP recordings. With equal 600-frame windows, the paired interval, the SIMEX unions and the bracketing interval each declared a change in at most 2 of 100 studies (Figure 8D–E; Supplementary Table S19). Shortening one visit produced two biases of opposite sign. With 600/150 frames, the per-participant change had mean −0.012, as the tie law predicts, and the paired interval declared a change in 6 and 7 of 100 studies at *n* = 40 and 120. The group-level estimate from raw matrices was +0.018, and U2 on raw matrices declared a change in 10 and 19 of 100 studies, all increases. The paired analysis failed far less often than in simulation (4 of 100 studies with the Calgary counts at *n* = 120, against 80–88% in experiment F) because the SD of the paired difference, about 0.12, was some ten times the bias; experiment N shows that this protection depends on preprocessing. Jackknife matrices removed most of the group-level bias: at 600/150 frames the U2 estimate fell to +0.004, and U2 declared a change in 4 and 2 of 100 studies. Paired analysis of jackknife matrices was the worst of all (16 and 62 of 100), because the jackknife adds noise to each participant’s matrix and so enlarges the tie bias of its summary. With the Calgary counts, which include visits of 12 and 48 frames for a 100-node network, the jackknife was not sufficient (U2: 2 and 7 of 100).

**Table 3.** False change in null studies built from the recordings of 339 HCP participants (*n* = 120, 100 parcels; percentage of studies, nominal 1.25%). Visit 0 had 600 frames and visit 1 had 300 or 150, or the two visits followed the Calgary retained-frame counts. Columns headed GSR are for series after global signal regression. Raw, jackknife and truncated: 100 studies per cell without global signal regression (experiment M2) and 200 with it (experiment N4). Raw: sample correlation matrices. Jackknife: split-record jackknife matrices. Truncated: both windows cut to the length of the shorter from their first frame. Matched positions: the longer window cut to the length of the shorter at a random position, 200 studies per cell (experiment N5; not run for the Calgary counts). With equal 600-frame windows every analysis declared a change in at most 2% of studies. Results at *n* = 40 are in Supplementary Tables S19, S27 and S29.

| Interval | Matrices | 600/300 | 600/150 | Calgary | GSR 600/300 | GSR 600/150 | GSR Calgary |
|---|---|---|---|---|---|---|---|
| Paired | Raw | 1 | 7 | 4 | 10 | 81 | 36.5 |
| Paired | Jackknife | 3 | 62 | 13 | 16.5 | 97.5 | 46 |
| U2 | Raw | 2 | 19 | 10 | 12 | 57 | 14 |
| U4 | Raw | 2 | 16 | 7 | 11.5 | 55 | 10.5 |
| U2 | Jackknife | 2 | 2 | 7 | 2 | 2.5 | 5 |
| U4 | Jackknife | 1 | 2 | 4 | 2 | 2.5 | 4.5 |
| U2 | Truncated | 6 | 13 | 1 | 1.5 | 5 | 0.5 |
| U4 | Truncated | 4 | 7 | 0 | 1 | 3 | 0.5 |
| U2 | Matched positions | 1 | 3 | – | 1.5 | 1 | – |
| U4 | Matched positions | 0.5 | 0.5 | – | 1 | 1 | – |

#### Drift within the run (M3)

Truncating both windows to equal length failed where it should have been safest: with 600/150 frames, U2 on truncated windows declared a change in 7 and 13 of 100 studies, all decreases. The two visits then have the same number of frames but different positions in the run, and the summary drifted during the run (Figure 8C; Supplementary Table S20). With all 360 parcels, the H0 summary of a 150-frame segment fell from 0.813 in the first segment of a run to 0.763 in the last, a slope of −0.0057 per 100 frames (*t*_338_ = −17.5), negative in 82% of participants. Over the same segments the mean correlation rose from 0.231 to 0.287 and the SD of the global signal from 0.420 to 0.520. Global signal regression reduced the slope to −0.0021 and did not remove it. Declining wakefulness during the scan is one candidate (Tagliazucchi & Laufs, 2014; Wong et al., 2013), but we had no measure of arousal or head motion. Removing a linear trend from every segment, and not only from the run, also removed the anomalies of long records in M1 (Supplementary Table S21), whereas shortening a record below 300 frames lowered the summary under either detrending. Matching positions largely removed the failure of equalisation (Figure 8F; Supplementary Table S22): with the longer window cut at a random position, the mean centres of the two windows differed by 6 frames or fewer, and U2 declared a change in at most 4 of 100 studies. No analysis was at the nominal rate in every cell of M2; U4 on jackknife matrices came closest (Supplementary Section S9.3).

### 3.12 Controls, global signal regression and a plasmode test

#### The record-length effect is consistent with selection (N1)

Shorter records lowered mean correlation as well as the H0 summary, by 0.0037 from 300 to 150 frames and by 0.0112 from 150 to 75 (Supplementary Table S23). A uniform fall in every correlation would lengthen every edge and raise the summary, yet the summary fell. The selection gap widened at both halvings, by 0.0072 and 0.0235, in 85% and 100% of participants, and stationary surrogates reproduced the widening (0.0092 and 0.0241). Regression across participants gave H0 changes at constant mean correlation of −0.0077 and −0.0251, larger than the unadjusted changes (Supplementary Table S24a). Global signal regression removed the change in mean correlation, and the H0 summary then fell by more: by 0.0097 and 0.0283, in 88% and 100% of participants (Figure 9A–B). The decomposition into mean distance and selection gap is exact, but the gap also reflects genuine spatial structure, and the regressions adjust for only one moment of the edge distribution. These results are therefore consistency checks: they agree with a record-length effect that acts through selection and is partly masked in raw data by a simultaneous fall in mean connectivity, but they do not establish an exclusive causal decomposition. Without global signal regression, the within-run drift of the summary was closely associated with drift in mean correlation (correlation of per-participant slopes −0.92), with no drift in the selection gap (+0.0001 per 100 frames; Supplementary Table S24b). With a linear trend removed from every segment, the net change from full runs to 75-frame segments in raw data was −0.0020 (*t*_338_ = −1.4), because a fall in mean correlation and a widening selection gap cancelled; the selection component was present under every treatment (Supplementary Section S9.3).

**Figure 9.**
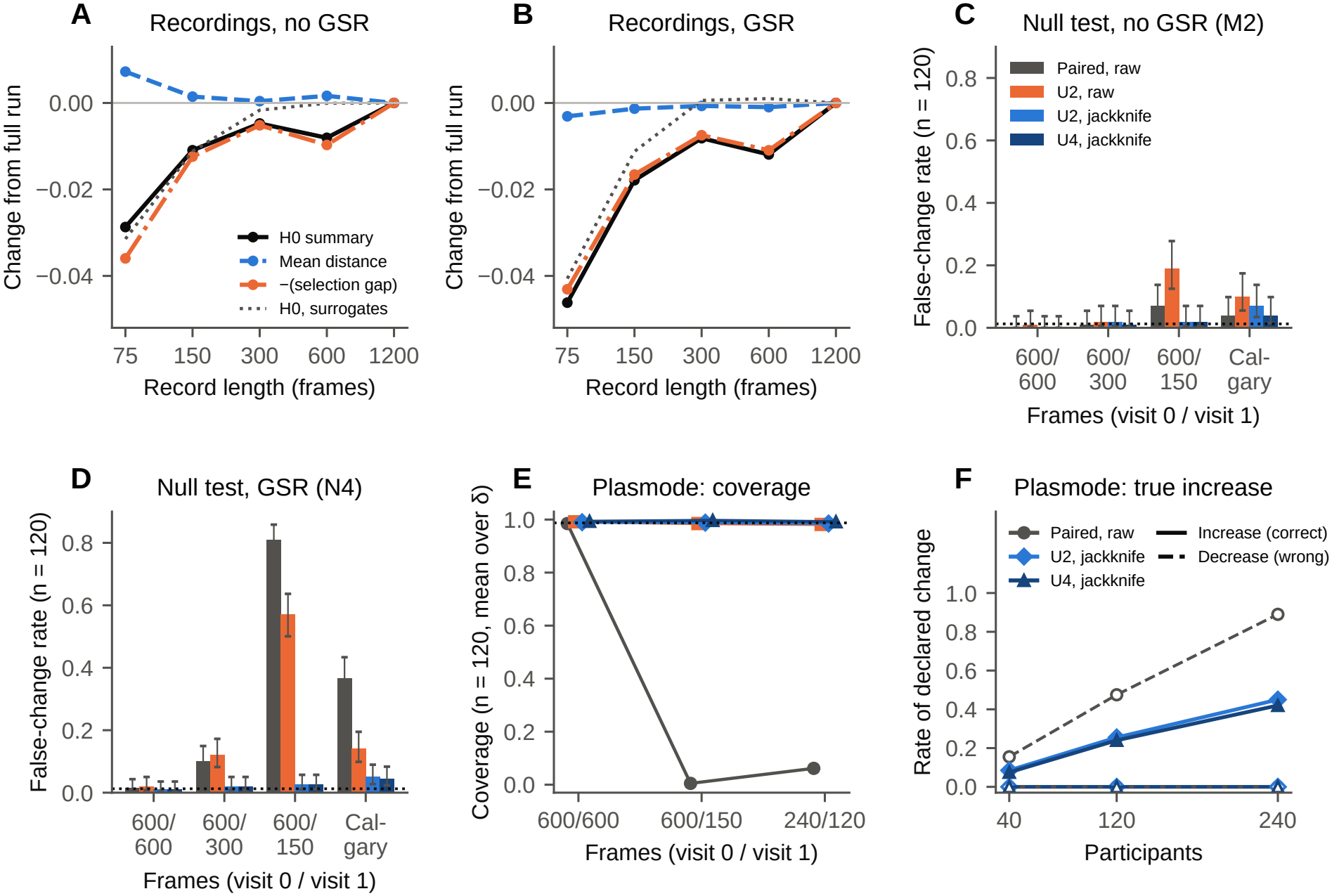
Controls, global signal regression and a plasmode test (experiment N). (A, B) Change from the full 1,200-frame run in the per-segment H0 summary (black), the mean distance over all edges (blue) and the selection gap with its sign reversed (orange), without and with global signal regression (GSR; 339 participants, 360 parcels, whole-run detrending). The H0 change is the sum of the other two. The dotted line is the H0 summary in phase-randomised surrogates. (C, D) Rate of declared change in the null studies of M2 at *n* = 120, without GSR (M2; 100 studies per bar) and with GSR (N4; 200 studies per bar), for the paired interval and for U2 and U4 on raw or jackknife matrices. Error bars are 95% Wilson intervals, conditional on the pool of participants; the dotted line marks nominal 1.25%. (E) Plasmode built from the participants’ own day-specific correlation matrices: coverage at *n* = 120, averaged over the three sizes of planted change. (F) Plasmode, true increase (δ = 0.15) with 600/150 frames: rate at which each method declared an increase (solid) or a decrease (dashed, open markers) against the number of participants. The paired interval’s increase rate is 0 throughout.

#### With global signal regression the paired analysis failed in recordings as in simulation (N2, N4)

Without global signal regression, the paired H0 analysis at 600/150 frames declared a change in 33 of 400 null studies at *n* = 120, with a bias of 0.09 per-participant SDs. With global signal regression the per-participant SD of the change roughly halved (0.066) and the bias roughly doubled (−0.022), to 0.33 SD, and the paired analysis declared a change in 334 of 400 studies at 100 parcels, all decreases (Supplementary Table S26). Group-level intervals on raw matrices then failed too, in the opposite direction: at 600/150 frames U2 declared a change in 20% and 57% of 200 studies at *n* = 40 and 120, all increases (Figure 9C–D; Table 3; Supplementary Table S27). On jackknife matrices, U2 and U4 declared a change in at most 2.5% of studies in every cell with 600-frame windows, but again not with the Calgary counts (U2: 4.5% and 5.0%).

#### Matched positions removed most of the truncation bias (N5)

With global signal regression and the longer window cut at a random position, U2 declared a change in at

#### With real heterogeneity, group-level intervals kept their coverage (N3, N6)

In the plasmode the per-participant SD of the paired change was 0.080–0.093, against about 0.02 in the simulation campaigns (Supplementary Table S28). With equal records the paired interval covered its own target, the mean change in individual topology, at 0.975–0.995, because the planted change altered individual tie structure little and the per-visit biases cancelled (Proposition 1c). With unequal records its bias was 0.33–0.45 per-participant SDs; under the null its coverage was 0.425 at *n* = 40 and 0 at *n* = 240 (600/150 frames), and when the true change was an increase it declared a decrease in 0.155, 0.475 and 0.890 of studies at *n* = 40, 120 and 240 (Figure 9F). The group-level intervals covered the group estimand at 0.960 or more in every cell for U2 on raw matrices (pooled 0.982), 0.965 or more for U2 on jackknife matrices (0.986) and 0.980 or more for U4 on jackknife matrices (0.992), against nominal 0.9875 (Figure 9E), and declared a change in the wrong direction in at most 1.5% of studies with a planted change. Power was modest: for the larger change, U2 on jackknife matrices declared the increase in 0.085–0.570 of studies, depending on *n* and record lengths, and for the smaller change no group-level interval exceeded 0.160. Because N3 draws participants without replacement from a fixed pool, whereas the bootstrap treats them as independent draws, we repeated it with participants drawn with replacement (experiment N6; 7,200 replicates; Supplementary Table S37). This changed little: pooled coverage was 0.979 for U2 on raw matrices, 0.987 for U2 on jackknife matrices and 0.992 for U4 on jackknife matrices, and no coverage differed between the designs by more than 2.3 Monte Carlo SEs (Supplementary Section S9.3). The paired analysis failed as before.

### 3.13 Paediatric recordings and persistence-diagram confidence sets

#### In children, unequal records produced both biases (P, ABIDE)

With equal halves, every analysis declared a change in at most 3% of studies in all eight cells (Supplementary Table S30). Shortening visit 1 to half or a quarter of its half made the paired analysis declare a change in 197–200 of 200 studies in each of the 16 cells, all decreases, on raw and jackknife matrices alike (Table 4; Figure 10A–B); its bias was −1.24 per-participant SDs at half the frames and −2.67 at a quarter. Group-level intervals on raw matrices failed in the opposite direction, as in HCP: U2 declared a change in 6–193 of 200 studies across the same cells, every one an increase. On jackknife matrices U2 declared a change in at most 3.0% of studies in any of the 32 cells (0.9% pooled), U4 in at most 2.0% and the bracketing interval in at most 2.5%. Equalised windows also worked, for the group-level intervals and here for the paired analysis, because a window cut at a random position from the same half has the same expected position as the shorter window.

**Table 4.** False change in null studies built from 293 ABIDE children (*n* = 120, CC200 100-region subset; percentage of 200 studies, nominal 1.25%). Visit 0 kept its whole half of the run; visit 1 kept half or a quarter of its half as a contiguous window, or the frames retained by transplanted Calgary FD ≤ 0.5 mm masks. Columns headed GSR are for the PCP series with global signal regression. Raw: sample correlation matrices. Jackknife: split-record jackknife matrices. Equalised: the longer visit cut to the shorter visit’s number of frames, as a contiguous window at a random position for windows and as a random subset of its retained frames for masks. Sup-norm band and bottleneck bootstrap: the persistence-diagram comparators, highest rate over the three sets of matrices. With equal halves every analysis declared a change in at most 3% of studies. Results for *n* = 40 and for the AAL atlas are in Supplementary Table S30.

| Interval | Matrices | Half | Quarter | Calgary masks | GSR half | GSR quarter | GSR Calgary masks |
|---|---|---|---|---|---|---|---|
| Paired | Raw | 100 | 100 | 9 | 100 | 100 | 8 |
| Paired | Jackknife | 100 | 100 | 7 | 100 | 100 | 15 |
| Paired | Equalised | 0.5 | 2.5 | 9 | 0.5 | 1 | 18 |
| U2 | Raw | 8 | 65.5 | 1.5 | 19 | 95 | 1 |
| U4 | Raw | 6.5 | 64 | 0 | 18 | 93.5 | 1 |
| U2 | Jackknife | 1 | 0.5 | 0.5 | 1.5 | 0.5 | 2.5 |
| U4 | Jackknife | 0 | 0.5 | 0 | 0.5 | 0.5 | 1.5 |
| U2 | Equalised | 2 | 4 | 1.5 | 4 | 1 | 2.5 |
| U4 | Equalised | 0 | 0 | 0.5 | 3.5 | 1 | 1.5 |
| Sup-norm band | Any | 0 | 0 | 0 | 0 | 0 | 0 |
| Bottleneck bootstrap | Any | 0 | 0 | 0 | 0 | 0 | 0 |

**Figure 10.**
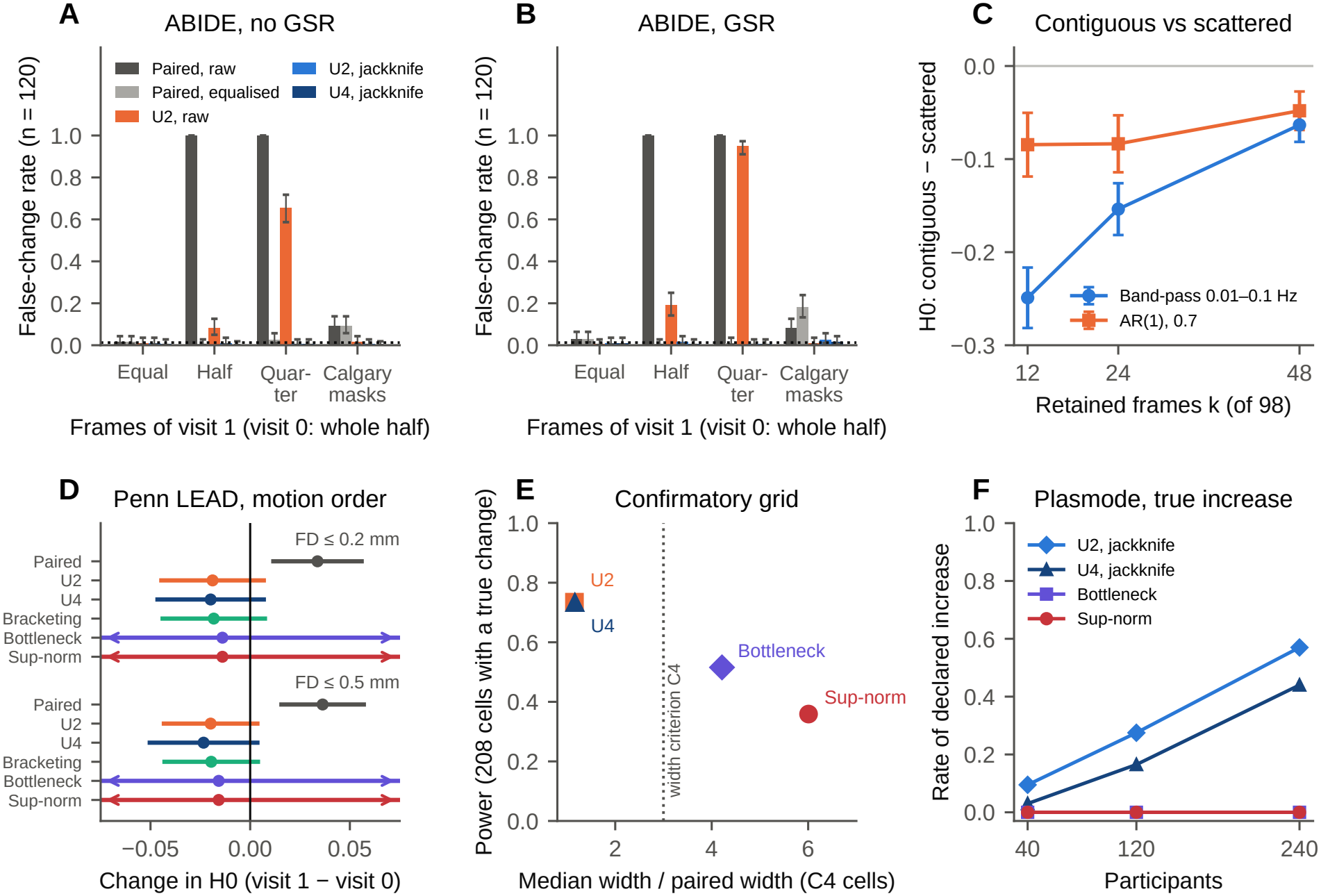
Paediatric null tests, a mechanism check and persistence-diagram confidence sets (experiments P–R). (A, B) Rate of declared change in null studies built from 293 ABIDE children (*n* = 120, CC200 100-region subset; 200 studies per bar), without and with global signal regression (GSR). Visit 0 kept its whole half of the run; visit 1 kept its whole half (Equal), half or a quarter of it, or the frames retained by transplanted Calgary FD ≤ 0.5 mm masks. Paired, equalised: the per-participant paired interval after the longer visit was cut to the shorter visit’s number of frames (raw matrices for Equal). Error bars, 95% Wilson intervals; dotted line, the nominal rate 0.0125. (C) H0 summary of *k* contiguous frames minus that of *k* frames scattered over the same 98-frame window (100 regions with exact ties; mean ± SD over 500 windows), for band-pass filtered and AR(1) series. (D) Intervals of the single motion-ordered Penn LEAD study (24 adolescents, raw matrices; visit 0 the run with fewer retained frames) at two FD thresholds; arrows mark intervals that extend beyond the axis. (E) Power against width in the confirmatory run: proportion of datasets in the 208 cells with a true change whose interval excluded zero, against the median interval width relative to the paired interval in the cells of criterion C4 (dotted line, the criterion). (F) Plasmode of experiment N3 with a true increase (δ = 0.15, 600/600 frames): rate of declared increase for U2 and U4 on jackknife matrices and for the two comparators on raw matrices, whose lines coincide at zero.

#### Equal frame counts were not equal information

With transplanted Calgary masks, the paired analysis declared a change in up to 11% of studies on raw matrices and 22.5% after the retained-frame counts had been equalised by subsampling, while U2 declared a change in at most 3.5%. In about a sixth of the children, visit 1’s frames were confined to the first 24 or 78 frames of its half, because two Calgary scans had stopped early. A mechanism check confirmed that position and spread matter (Figure 10C; Supplementary Table S35): with 100 regions and a 98-frame window, *k* contiguous frames gave a lower H0 summary than *k* scattered frames in 98–100% of windows, because autocorrelated frames close in time carry overlapping information.

#### Adolescents censored with their own motion (P, Penn LEAD)

When a coin chose visit 0, every analysis declared a change in at most 3.5% of 200 studies (Supplementary Table S31). When visit 0 was the more censored run, the paired analysis declared an increase at both thresholds (0.84 and 0.97 per-participant SDs), on jackknife matrices too and after equalisation by subsampling, whereas U2, U4 and the bracketing interval included zero in every study (Figure 10D). The sign of the paired change is what the tie law predicts for the shorter visit, but with 24 adolescents we cannot separate it from residual motion artefact.

#### Persistence-diagram confidence sets were conservative in the tested designs (P– R)

Neither comparator declared a false change in any of the 6,900 paediatric studies or the 4,800 HCP null studies (Supplementary Tables S30–S32), and in the confirmatory grid both covered the truth in all 280 coverage cells, at exact ties included (Supplementary Table S34). The cost was width. In the cells of criterion C4 their median width was 6.0 (sup-norm band) and 4.2 (bottleneck bootstrap) times that of the paired interval, against 1.15 for U2. In the 208 confirmatory cells with a true change they excluded zero in 36% and 52% of datasets, against 73% for U2 and U4 (Figure 10E), and in the plasmode they never detected the planted change (Figure 10F; Supplementary Table S33). Both bound the summary through its worst-case movement, the largest change in any edge or any death. Their containment argument holds only when the input band covers, and these results describe our adaptations in the tested designs, not persistence-diagram confidence sets in general (Supplementary Section S9.4).

## 4 Discussion

### 4.1 Principal findings

The central finding is a tie law for MST and H0 summaries of noisy correlation networks. At exact ties, the per-participant summary has a bias that decays only as *T*^−1/2^, the same rate as its sampling spread; at an isolated near tie it crosses over to the faster smooth rate only once *T* exceeds about *v*^2^/*δ*^2^. Three consequences followed in simulation. When the bias differs between visits, longer acquisitions do not restore coverage of the population change at exact ties, and adding participants makes inference worse (coverage 0% from 120 to 1,920 frames at *n* = 120). The bias grows with network size, and modular organisation, the kind of architecture developmental studies seek to track, is where many edges are nearly tied. And any imbalance in retained record length between visits becomes apparent topological change: with frame counts from motion screening of real paediatric scans, 64–75% of null studies at *n* = 120 reported a change in H0. In HCP group connectivity, which contains hundreds of near-tied MST swaps at typical scan lengths, the bias decayed at close to the smooth rate, but unequal retained frames still produced 80–99% false change (experiment F). The exact-tie law is the worst case; the hazard it identifies, record-length imbalance, is present in realistic structure.

The recordings bear this out and add two qualifications. In 339 HCP participants, shortening a record below 300 frames lowered the H0 summary by about the amount stationary surrogates predict, with a widening of the selection gap in nearly all participants. The tree itself was poorly determined: in HCP group structure a simulated 240-frame record recovered 71% of the population MST’s edges, against 97% for the mean of 120 such records, and in recordings a full 1,200-frame run recovered 35% of the edges of the same participant’s other-day tree. Null studies built from these recordings and from 293 children confirmed the direction of both biases when one visit was shorter: the per-participant analysis declared a fall in the summary at the shorter visit, and group-level intervals on raw matrices a rise. The first qualification is that how often the paired analysis failed depended on preprocessing. Without global signal regression, day-to-day variation in mean connectivity was about ten times the per-participant bias and false change was rare at ordinary sample sizes; with it, false change occurred in most studies, as in simulation, and in children it occurred in nearly every study. The second qualification is that mean connectivity drifted within the run, so two records of equal length from different parts of a scan differed systematically, and equalising record length by truncation exchanged one bias for another.

What performed well was estimation at the group level. Summarising the group-average correlation matrix replaces the per-participant noise scale with that of the mean, so the tie-selection bias becomes *O*(1) relative to the standard error instead of growing with *n*, and corrections that respect the kink can reduce it. The locked SIMEX unions U2 and U4, which bracket the exact-tie and smooth regimes, passed all four benchmark criteria on fresh seeds, with pooled coverage 0.990–0.991 and minimum observed coverage 0.964 at nominal 0.9875, up to 192 nodes and at a width cost of 15–16%. Recomputed at nominal 0.95, U2 had pooled coverage 0.964, with clear undercoverage (0.876) in one small-sample cell with participant heterogeneity. That is high observed coverage across the tested grid, not a guarantee: Hirano and Porter (2012) show that no locally asymptotically unbiased estimator exists at the kink, and our intervals carry no proof of uniform validity. The group-level estimate also keeps a correlation-estimation bias *A*_*T*_ that SIMEX does not see. It cancels under equal record lengths and grows relative to the standard error as 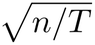 when lengths differ; experiment G confirmed this growth, and removing the leading term of the bias in each record by split-record jackknife before averaging kept false change at 0–2.0% for U2 in simulation, at or below 4% in the null studies built from adults’ recordings with a fourfold length difference, and at or below 3% in those built from children’s recordings; it did not suffice with the Calgary retained-frame counts in adults. In a plasmode with the participants’ own heterogeneity, the group-level intervals kept their coverage whether participants were drawn from the pool with or without replacement, but their power for the changes we planted was modest. Persistence-diagram confidence sets adapted to the same problem never declared false change in the tested designs but were four to six times as wide as the paired interval and had less power.

The fitted exponent of the power-law extrapolant behaved as the tie law predicts in large networks (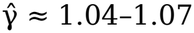 at exact ties, rising with tie-breaking), which is consistent with the proposed mechanism. At *p* = 12 it was weakly identified, often sitting on a limit of its constraint (Section 3.9), so it is a diagnostic only where the SIMEX curve is well determined.

### 4.2 Relation to existing methods

That finite records bias the topology of functional networks is documented. Zanin et al. (2018) showed that ignoring link uncertainty overestimates topological structure, more so for short time series, and proposed a resampling-based correction; Zalesky et al. (2012) showed that correlation induces non-random topology; and Corso et al. (2026) quantified density- and aggregation-related biases. The contribution here is narrower and more specific: the scaling law of the bias of MST and H0 summaries at ties and near ties, with its consequences for longitudinal inference (bias/SD invariant in *T*, bias/SE growing with *n*, and record-length imbalance as a source of apparent change), and a locked evaluation of corrections for one estimand, the mean H0 death of the population-average network.

Zanin et al.’s correction averages a topological metric over networks resampled from the posterior of the link weights. For the MST this is the summary’s expectation under *additional* noise, the direction of the SIMEX curve at λ > 0, so it moves the estimate away from *f*(*R*). Its bias-corrected counterpart, the within-record bootstrap correction 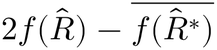, was in the tournament. It is valid when the bias of 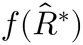 about 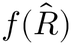 mimics that of 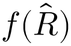 about 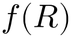, which at a point of nondifferentiability it need not: at an exact tie of *R* the local gap parameter 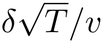 of Proposition 1(d) is zero, but 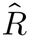 almost surely breaks the tie by a gap of order *T*^−1/2^, so the bootstrap evaluates the bias in a near-tie regime where *g* is smaller than *g*(0). This is an instance of the bootstrap inconsistency that Fang and Santos (2019) establish for directionally differentiable functionals. Empirically, the correction removed about a fifth of the bias at *p* = 96 (0.075 against 0.093) and had 0% coverage. Group-level SIMEX works on the group mean, whose noise scale is smaller by a factor of about 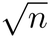, and extrapolates across a range of added noise rather than reading the bias off one resampling scale. It is not immune to the nonregularity, which is why each single extrapolant failed in the regime it does not model and the unions bracket both.

Stability theorems for persistence diagrams (Cohen-Steiner et al., 2007) are not contradicted: they bound the change in a diagram given a change in its input, whereas the bias here concerns the expectation of a nonlinear summary of a random input. Confidence sets built on them (Fasy et al., 2014; Chazal et al., 2018) control the worst-case movement of every edge or death, which made our adaptations conservative and wide. Resampling a participant’s own frames would not help either, because such a bootstrap is centred on that participant’s biased summary. A recent preprint proposes averaging network topologies through a spanning-tree basis (Dakurah, 2025); its target differs from ours, and a direct comparison is a natural next step.

The corrections draw on SIMEX for measurement error (Cook & Stefanski, 1994; Carroll et al., 2006), inference for directionally differentiable functionals and its numerical-delta implementation (Fang & Santos, 2019; Hong & Li, 2018), bias-aware intervals (Armstrong & Kolesár, 2020), from which the bracketing interval borrows its form but not its guarantee, and the split-panel jackknife (Dhaene & Jochmans, 2015). After a targeted search we found no prior application of SIMEX to MST or persistent-homology summaries of connectivity, of a fitted SIMEX exponent read as a diagnostic of local differentiability, or of matrix-level jackknife debiasing combined with SIMEX for topological summaries; each has close relatives in the cited work, so the novelty lies in the combination and its application. Motion and scan length are known to affect connectivity estimates and their reliability (Satterthwaite et al., 2012; Power et al., 2012, 2014; Birn et al., 2013; Laumann et al., 2015; Termenon et al., 2016; Gordon et al., 2017; Noble et al., 2019). For topological summaries, record length is in addition a confounder of longitudinal change even when every retained frame is clean, and equalising scan duration at acquisition does not remove it once frames are censored. Harmonisation of the ComBat type (Fortin et al., 2018; Beer et al., 2020) adjusts batch effects and cannot remove this bias, which depends on each record’s length and tie structure (Supplementary Section S7).

### 4.3 Practical recommendations

These recommendations are limited to the estimand evaluated here, the mean H0 death (equivalently the MST weight) of the population-average correlation network, and to the procedures and interval levels tested. We did not validate corrections for the leaf fraction, diameter or edge set of the MST, or for H1.

1. **State the target, then check the estimator**. The topology of the population network and the average of individual topologies are different targets, and either may be appropriate; group-level estimation answers the first and does not estimate the second. At finite record length, the mean of participant summaries is biased for both when edges are tied or nearly tied. For the individual-average target we found no participant-level correction that removed the bias reliably. The paired analysis was valid for that target when records were equal and the change left individual tie structure nearly unchanged (Section 3.12), but the second condition cannot be checked from the data.
2. **For the population-network target, estimate at the group level and correct for the kink**. Summarise the participant-mean correlation matrix for each visit and use the locked SIMEX unions (U2 or U4). U2 was evaluated at per-endpoint levels 0.0125 and 0.05 and U4 at 0.0125 only; the 0.0125 level is the better supported, because at 0.05 U2 undercovered in one cell with 40 heterogeneous participants (Section 3.4). The bracketing interval performed similarly but rests on no proved bias bound. When record lengths differ, or *n* is not small relative to *T*, compute participant matrices with the split-record jackknife before averaging. Use jackknife matrices for group-level estimates only, never for per-participant summaries, and check them against a null under the study’s own frame counts: with the Calgary retained-frame counts, which include visits of 12 and 48 frames, they did not bring the HCP null studies to the nominal rate (Section 3.11), although they did so for children’s records of a few dozen frames (Section 3.13). There is no single threshold, such as fewer frames than regions, at which the methods fail; the MST does not require an invertible correlation matrix. Report the fitted SIMEX exponent and flag fits that sit on a limit of its constraint or come from a flat SIMEX curve; the exponent is not a reliable regime classifier on its own.
3. **Match retained records in length and in position**. Bring visits to a common number of retained frames, drawn from the same part of the scan at each visit. Do not equalise by keeping the first frames of the longer record: in recordings the summary drifted during the run, and truncation produced false change of its own (up to 13% of null studies), which matching positions reduced to at most 3%, with or without global signal regression. When frames are censored, matching their number is not enough, because contiguous and scattered frames carry different amounts of information. Report, for each visit, the number of retained frames and where they lie in the scan. The size of these effects depended on global signal regression and detrending (Murphy & Fox, 2017), so a null check under the study’s own preprocessing is advisable.
4. **Do not rely on harmonisation or on nominal coverage of a perturbed pipeline**. A calibration reference corrects acquisition shifts only if its covariance matches the target, it cannot remove a finite-record bias, and nominal coverage can arise by cancellation (Supplementary Section S7).

### 4.4 Limitations

The evidence for the tie law and for the coverage of the corrections is from simulation, with empirical data entering through retained-frame counts and censoring masks of 12 Calgary participants, HCP group connectivity, and recordings of 7 and 339 HCP adults, 293 ABIDE children and 24 Penn LEAD adolescents. Proposition 1(d) describes an isolated near tie; with several competing trees only bounds are available, and the crossover lengths we report apply one gap at a time. The network model is a stationary AR(1) process on block-structured correlations; experiment J varied its autocorrelation and innovations only at *p* = 12 and for one contrast, and real fMRI has structured noise, clustered censoring and study-specific node definitions. Coverage and power with real heterogeneity were measured only in a plasmode built from stationary Gaussian AR(1) records and one kind of planted change, with estimands defined on the pool of 339 participants, and the null studies built from recordings measure false change relative to a symmetrised reference, not coverage. The HCP participants are healthy young adults with long, high-quality runs; the ABIDE visits are halves of one run and their censoring masks came from other children; the Penn LEAD arm has 24 adolescents and one study per threshold under motion order. The cause of the within-run drift was not established, as no measure of arousal or head motion was available. Position matching was tested in four cells and not with motion censoring, and equalisation that also matches the temporal spread of censored frames was not tested. The preprocessing of the HCP release is undocumented, and apart from global signal regression and detrending we did not examine preprocessing choices such as filtering or partial correlation, which change the near-tie gaps. Parts M3, N4, N5 and N6 and experiments P–R were designed after earlier results had been seen.

The confirmatory hypotheses were suggested by the tournament and then tested once on fresh seeds and a wider grid. The bracketing interval was an exploratory comparator, so its passing merits independent replication. The pass criteria are benchmark tolerances set below nominal for worst cases over many cells (Section 2.6): passing them shows success against that benchmark, not calibration in every regime, and pooled coverage does not establish coverage in each regime. The C2 results for U2 and U4 sit exactly at the criterion at *n* = 120, and at *n* = 40 the worst unequal-record cell exceeded it (4.0% for U2), which experiment L attributes to chance: 2,000 further replicates of the cell gave 1.45% for U2. No analysis of the recordings was at the nominal rate in every cell. None of the intervals has a proof of coverage. The analysis of Section 2.4 shows that group-level SIMEX cannot be asymptotically valid as *n* → ∞ at fixed *T* without removing *A*_*T*_, and the jackknife removes only its leading term under a shared bias expansion; experiment G tested it at two structures. H1 did not obey a single law, the corrections were evaluated for H0 only, and power for very small changes in large networks was low (Section 3.5). Proposition 1 is asymptotic in *T* for fixed *p*; we have not analysed regimes in which *p* grows with *T*. The persistence-diagram comparators were our adaptations of published constructions; others, such as subsampling or kernel-based distance functions, were not tested. Further limitations of the secondary analyses are listed in Supplementary Sections S6 and S7.

### 4.4 Conclusions

For MST and H0 summaries of functional connectivity, the mean of per-participant summaries is biased for the topology of the population network whenever edges are tied or nearly tied. At exact ties the bias decays as slowly as the sampling error and grows with network size, and unequal retained frames turn it into spurious longitudinal change. Recordings of adults and children showed the record-length dependence and both directions of false change, with a frequency that depended on preprocessing. For studies that target the mean H0 death of the population-average correlation network, group-level SIMEX unions achieved high observed coverage across the tested grid and in a plasmode with real heterogeneity, at a modest cost in width and with limited power for small changes; with unequal record lengths they needed jackknife-debiased participant matrices, and records matched in length and in position within the scan. These procedures do not estimate average individual topology, and we have not validated corrections for other topological endpoints.

## Data and Code Availability

The code, locked protocols, per-cell summaries, replicate records of experiments F–R and analysis scripts are provided to the editors and reviewers as an archive with this submission. The replicate-level records of the four simulation campaigns (about 300 MB) exceed the upload limit for supplementary files and are not in that archive; the complete archive, including them, is deposited on Zenodo with a reserved DOI and with access restricted until publication, and editors and reviewers can open it through a share link supplied with the submission. Every per-cell summary computed from those records, which is the input to every reported number, is in the submission archive, together with the scripts that recompute the summaries from the records, and the SHA-256 hash of every record file is listed there. The Zenodo record will be made public when the article is accepted. The archive contains the `tieaware` implementation and its tests; a citation file (`CITATION.cff`); all simulation code, SLURM job scripts and unit tests; the per-cell summaries, aggregate reports and SHA-256 manifests of all four campaigns; the scripts, job files, replicate records and summaries of experiments F–N and P–R; the numeric audit script, which ties each checked value to the place where the text reports it; and the scripts that generate every figure and table from these files. The scripts locate data through environment variables documented in the archive’s README, with defaults relative to the archive, so they run without modification after extraction.

The Calgary Preschool MRI Dataset is publicly available (Reynolds et al., 2020); the data used here were obtained through its CONP distribution at repository commit `43e0ca384be51b33d77f99ac4a09dda032dc3eef`. Only MRIQC quality metrics derived from it are redistributed. The HCP group connectivity matrix is distributed with the BrainSpace toolbox (Vos de Wael et al., 2020) and was loaded with `brainspace.datasets.load_group_fc(‘schaefer’, scale=100)`. The seven HCP resting-state time courses of experiment I are distributed with neurolib 0.6.2 (Cakan et al., 2023), in `neurolib/data/datasets/hcp`; they are not redistributed here, and the archive contains only the derived summaries. The time courses of 339 HCP participants used in experiments M and N are distributed by Neuromatch Academy (file `hcp_rest.tgz`, https://osf.io/bqp7m); they are not redistributed here, and the archive contains the scripts that download and check them and the derived summaries. HCP data are subject to the HCP Open Access Data Use Terms. The ABIDE data preprocessed by the Preprocessed Connectomes Project (Craddock et al., 2013) are publicly available (https://preprocessed-connectomes-project.org/abide/), as are the Penn LEAD XCP-D derivatives on OpenNeuro (Sevchik et al., 2025). Neither is redistributed here; the archive contains the scripts that download and screen them, the SHA-256 checksum of every downloaded file, and the derived records.

## Author Contributions

**Andreas Savva:** Conceptualization, Methodology, Software, Validation, Formal analysis, Investigation, Data curation, Visualization, Writing – original draft, Writing – review & editing, Project administration. **George Spanoudis:** Conceptualization, Supervision, Writing – review & editing. **Andreas Demetriou:** Conceptualization, Supervision, Writing – review & editing.

## Declaration of the use of AI

The authors used Claude (Anthropic) to review the analysis code and to edit the language and grammar of the manuscript. It was not used for any other purpose. The authors reviewed all changes it suggested and take full responsibility for the content of the article.

### Acknowledgements

Computational resources were provided by the High Performance Computing facility of the University of Cyprus (UCY HPC). Data were provided in part by the Human Connectome Project, WU-Minn Consortium (Principal Investigators: David Van Essen and Kamil Ugurbil; 1U54MH091657), funded by the 16 NIH Institutes and Centers that support the NIH Blueprint for Neuroscience Research, and by the McDonnell Center for Systems Neuroscience at Washington University; they were obtained as distributed with the BrainSpace toolbox, the neurolib package and the Neuromatch Academy course materials.

## Supplementary Material

Supplementary Sections S1–S9, Supplementary Tables S1–S38 and Supplementary Figures S1–S11 accompany this article.

## Supplementary Material

### S1 Derivation of Proposition 1

**Notation**. Let *E* be the set of the *p*(*p* − 1)/2 edges and *T* the finite set of spanning trees of the complete graph on *p* nodes. For a tree τ write ℓ_*τ*_(*d*) = ∑_*e*∈*τ*_ *d*_*e*_, which is linear in the edge-length vector *d*. The MST weight is *M*(*d*) = min_*τ*∈*T*_ ℓ_*τ*_(*d*), and *T*^∗^(*d*) is the set of minimisers. The mean finite H0 death is *M*(*D*)/(*p* − 1), because finite H0 deaths of a Vietoris–Rips filtration are the MST edge lengths (Kruskal’s algorithm merges components exactly at those lengths).

#### (a) Directional differentiability

As a minimum of finitely many linear functions, *M* is concave and piecewise linear. It is Lipschitz: |*M*(*d*) −*M*(*d*^′^)| ≤ (*p* − 1)‖*d* −*d*^′^‖_∞_. Let 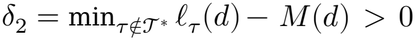 be the gap to the best non-optimal tree. For *h* with (*p* − 1)‖*h*‖_∞_*t* < *δ*_2_/2, every non-optimal tree stays non-optimal along *d* + *th*. Therefore

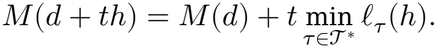

So 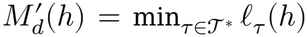. Because *M* is Lipschitz, this Gâteaux directional derivative is also a Hadamard directional derivative (Shapiro, 1990; see Fang & Santos, 2019). *M*^′^_*d*_ is linear if and only if all ℓ_*τ*_, τ ∈ *T*^∗^, coincide as functionals, which holds if and only if |*T*^∗^| = 1. It is always positively homogeneous of degree 1.

#### (b) Exact ties

Write 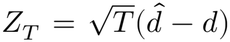. Assumptions (A1)–(A3) are stated in Section 2.4 of the main text. (A1) holds for sample correlations of a stationary Gaussian AR process with |*ρ*| < 1: the delta method gives *Z*_*T*_ ⇒ *N*(0, Σ) after composition with the map 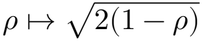, which is smooth on *ρ* < 1 and so at every population correlation in this paper, although its derivative is unbounded as *ρ* → 1, and moments of *Z*_*T*_ of every order are bounded uniformly in *T*, which gives uniform integrability of ‖*Z*_*T*_ ‖^2^. The bias statements below use only the uniform integrability of ‖*Z*_*T*_ ‖; the second moment is needed for the standard deviation. The bias of sample correlations is *O*(*T*^−1^), so E*Z*_*T*_ = *O*(*T*^−1/2^).

Let 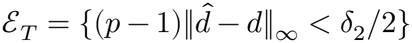. On ℰ_*T*_, part (a) gives exactly 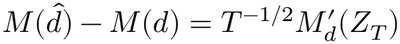. On the complement, both sides are bounded by 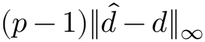 in absolute value, and 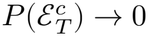. Uniform integrability then makes the contribution of 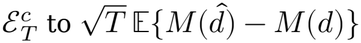 vanish. Hence

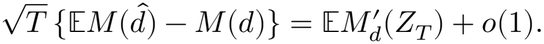

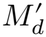 is Lipschitz, and ‖*Z*_*T*_ ‖ is uniformly integrable, so weak convergence gives 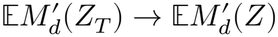. The bias is therefore 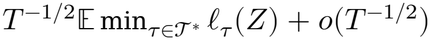. Without a rate for the weak convergence the remainder cannot be sharpened.

##### Remainder under (A3)

Define the rescaled error

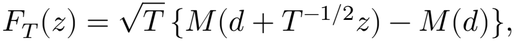

so that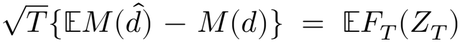 exactly. By the Lipschitz property in (a), | *F*_*T*_ (*z*) − *F*_*T*_ (*z*^′^)| ≤ (*p* − 1)‖*z* − *z*^′^‖_∞_ for every *T*, and |*F*_*T*_ (*z*)| ≤ (*p* − 1)‖*z*‖_∞_. By the argument of (a), 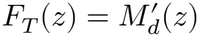 whenever 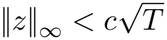, with 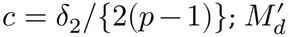 satisfies the same two bounds.

Then

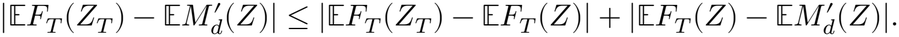

By Kantorovich–Rubinstein duality the first term is at most (*p*−1) *W*_1_(ℒ (*Z*_*T*_), *N*(0, Σ)) = *O*(*T*^−1/2^) under (A3), with *W*_1_ taken with respect to ‖·‖_∞_ (all norms are equivalent in finite dimension). The second term is at most 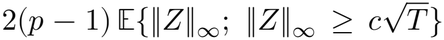, which is exponentially small in *T* for Gaussian *Z*. Hence, under (A1)–(A3),

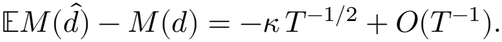

If every spanning tree is optimal there is no non-optimal tree, 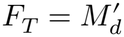 identically, and the second term is zero. No condition on the tails of *Z*_*T*_ is needed beyond (A3); the Gaussian tail enters only through the limit *Z*.

Each ℓ_*τ*_(*Z*) has mean zero, so E min_*τ*_ ℓ_*τ*_(*Z*) ≤ min_*τ*_ Eℓ_*τ*_(*Z*) = 0. Equality holds only if all ℓ_*τ*_(*Z*), τ ∈ *T*^∗^, are almost surely equal. Non-degeneracy (A2) excludes this: if 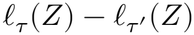 has positive variance, then 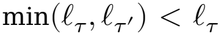 with positive probability. Hence κ > 0. (A2) holds whenever two optimal trees differ in at least one edge and Σ is non-degenerate on their symmetric difference, as it is for every design in this paper. In the same way, using the uniform integrability of 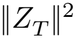 in (A1), 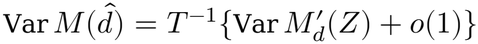, so 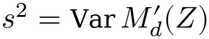, and the ratio κ/s does not depend on *T* to leading order.

#### (c) Paired changes

Let 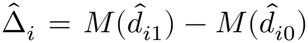 be independent over participants, with record lengths *T*_0_ and *T*_1_. By (b) applied to each visit, the mean has bias 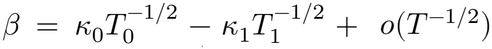, where *T* = min(*T*_0_, *T*_1_). Its standard error is *σ*_Δ_*n*^−1/2^, with 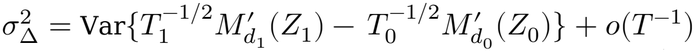, which allows for correlated visits. Let 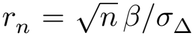. The asymptotic coverage of a nominal (1 − *α*) *t* interval is Φ(*z*_1−*α*/2_ − *r*_*n*_) − Φ(−*z*_1−*α*/2_ − *r*_*n*_), which tends to 0 as *n* → ∞ whenever the leading term of β is non-zero. This happens when *κ*_0_ ≠ *κ*_1_ at equal record lengths, which can but need not follow from a difference in tie structure, and whenever *T*_0_ ≠ *T*_1_ and the visits share an exact-tie structure, since then κ > 0. With *T*_0_ = *T*_1_, *β*/*σ*_Δ_ does not depend on *T* to leading order. Lengthening both records then leaves the miscoverage unchanged, unless it also moves the design out of the exact-tie regime (part d). If *κ*_0_ = *κ*_1_ and *T*_0_ = *T*_1_, the leading term cancels, and the bias is governed by the remainder. In experiment A the empirical ratios bias/SD for the loop contrast (1.57–1.61) correspond to 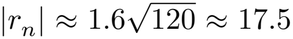 at *n* = 120, which explains the observed 0% coverage.

#### (d) Near ties

Let the optimal tree *A* be unique, let exactly one competitor *B* satisfy ℓ_*B*_(*d*) = ℓ_*A*_(*d*) + *δ* with δ > 0, and let every other tree satisfy ℓ_*τ*_(*d*) ≥ ℓ_*A*_(*d*) + *c* for a fixed *c* > *δ*. Write 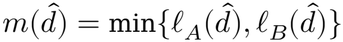. Using min(*a, b*) = *a* − (*a* − *b*)_+_,

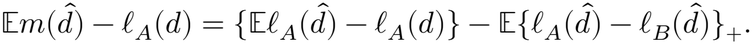

The first term is *O*(*T*^−1^), because ℓ_*A*_ is linear and 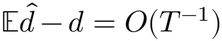. For the second, write 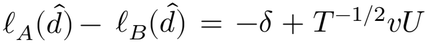, where 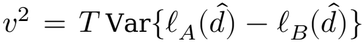 and *U* has mean *O*(*T*^−1/2^) and unit variance. If *U* is replaced by a standard normal variable and 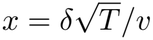, then 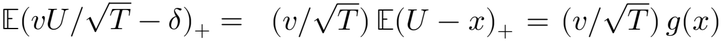, with *g*(*x*) = *ϕ*(*x*) − *x*{1 − Φ(*x*)}. Because *u* ↦ (*u* − *x*)_+_ is 1-Lipschitz for every *x*, the error of this replacement is at most 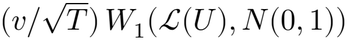, which is *O*(*T*^−1^) under (A3), uniformly in δ. Then *g*(0) = (2*π*)^−1/2^ recovers the exact-tie case, and *g*(*x*) ~ *ϕ*(*x*)/*x*^2^ as *x* → ∞, so this term vanishes faster than any power of *T* once *T* ≫ *v*^2^/*δ*^2^.

It remains to compare *M* with *m*. Both 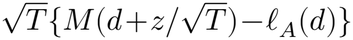 and 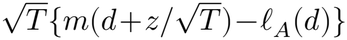 are (*p* − 1)-Lipschitz in *z*, and they coincide when 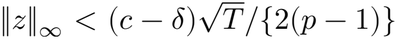. The argument of the remainder in (b) therefore gives 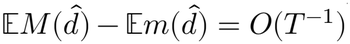 under (A3), with a constant that depends on *c* − *δ*. The formula is thus a two-candidate result. It does not describe the bias when several trees are near-optimal.

##### Several competitors

Suppose *A* is the unique optimal tree and trees *τ* ∈ *C* compete with gaps *δ*_*τ*_ and difference variances 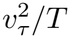, all other trees being separated as above. Since min_*τ*_ ℓ_*τ*_ = ℓ_*A*_ − max_*τ*_ (ℓ_*A*_ − ℓ_*τ*_)_+_ and max_*τ*_ *a*_*τ*_ ≤ ∑_*τ*_ *a*_*τ*_ for non-negative *a*_*τ*_,

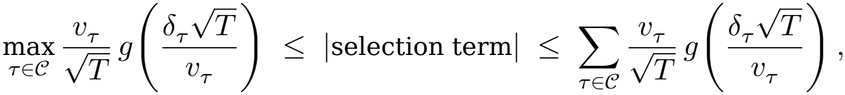

each term evaluated under the same normal approximation. As an illustration, take three nodes with edge lengths (1, 1, 1.002) and independent Gaussian edge errors of SD 0.01, so that the optimal tree has two competitors, each with gap 0.002. The two-tree formula gives −0.00470 for either competitor alone and the upper bound −0.00940 for both; a Monte Carlo evaluation (10 million draws) gave a selection term of −0.00718 (Monte Carlo SE 0.0000035). The single-pair formula can therefore understate the bias substantially when ties are not isolated, as in the modular structures of this paper; the crossover lengths in Figure 1C and Section 3.6 of the main text are two-candidate approximations, applied to one gap at a time.

#### Group-level estimation: decomposition and residual bias

For fixed *T*, the strong law gives 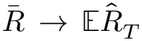 as *n* → ∞. For independent Gaussian frames the sample correlation has 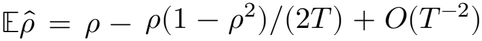 (Olkin & Pratt, 1958), and autocorrelation inflates the coefficient. So 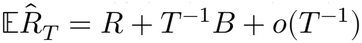 with *B* ≠ 0 whenever any |*ρ*_*ij*_| ∈ (0, 1). Write

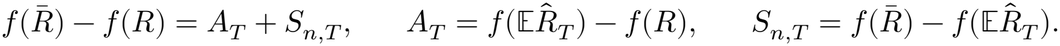

The edge-length map 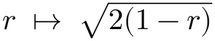 is Lipschitz on {*r* ≤ 1 − *η*} for every η > 0, and *M* is Lipschitz, so *f* is Lipschitz near *R* when every off-diagonal population correlation is below 1. Then |*A*_*T*_ | ≤ *L*‖*B*‖ *T*^−1^ + *o*(*T*^−1^). *A*_*T*_ is deterministic and does not depend on *n. S*_*n,T*_ is the error of *f* evaluated at an average whose fluctuation about its own mean has scale *σ*_*n*_. By the argument of (b) with *T*^−1/2^ replaced by *σ*_*n*_, its mean is 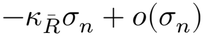 at exact ties of 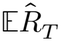, and smaller near ties. The standard error of 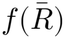 is 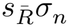. Hence

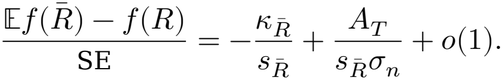

The first term is *O*(1); it is what SIMEX targets. In the second, *σ*_*n*_ ≍ (*nT*)^−1/2^ for homogeneous participants, so the term is of order 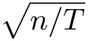. With participant heterogeneity of fixed size, *σ*_*n*_ ≍ *n*^−1/2^ and the term is of order 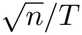. For a change between visits the relevant quantity is 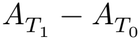 (with *R*_0_ and *R*_1_ in place of *R*). This is exactly zero under a null with equal record lengths, but non-zero when record lengths differ.

SIMEX evaluates 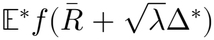. Its noise is centred at 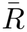, so it reproduces how *S* grows with noise but carries no information about *A*_*T*_. Extrapolating to λ = −1 returns, at best, 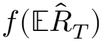. Group-level SIMEX intervals therefore cannot be asymptotically valid as *n* → ∞ at fixed *T* unless *A*_*T*_ is removed, and a correction that removes only its leading term restores validity only while 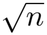 times the remaining bias is small relative to the standard error. They can perform well when 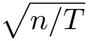 is small or *A*_*T*_ cancels between visits. The two-node example makes this concrete. With ρ = 0.7 and independent Gaussian frames, the exact expectation (Olkin & Pratt, 1958) is 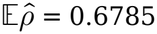 at *T* = 10 and 0.6953 at *T* = 40. For the single-edge MST, 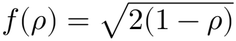, so the group-level null contrast between visits of 40 and 10 frames converges to 0.7806 − 0.8019 = −0.0213, however large *n* is.

#### Jackknife reduction of *A*_*T*_

Each entry of 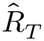 is a smooth function of sample moments. The jackknife rests on one further assumption:

- **(A4)** For record length *m* ∈ {*T, T* /2}, and for each half of the record, 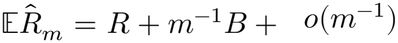 with the same matrix *B*.

Then 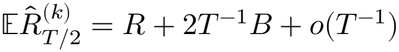, and

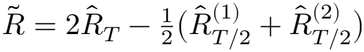

has 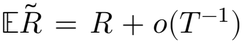, so the leading term of *A*_*T*_ is removed. When the autocorrelations decay geometrically, as for AR processes, the remainders are *O*(*m*^−2^) and 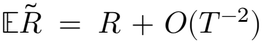. (A4) holds for a stationary process with absolutely summable autocovariances: *B* is then a sum of lag-covariance contributions, so autocorrelation changes *B* but not the *m*^−1^ scaling, and the two halves need not be independent. The halving matches the reduction in effective temporal information only when each half is long relative to the correlation time of the series; for short, strongly autocorrelated halves the higher-order terms are not small. (A4) fails when the halves differ in distribution, for example through drift, a change of state or motion concentrated in one half. For censored records, the implementation forms the halves from the retained frames in temporal order, and halves with different gaps or different motion need not share *B*. In these cases the jackknife removes only part of the leading term. When *T* is odd, the implementation computes 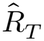 from all *T* frames and the two halves from the first 2⌊*T* /2⌋ frames, which changes the bias by *O*(*T*^−2^). 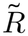 need not be positive semi-definite, and its noise is larger than that of 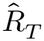 (variance inflation of about 1.5–2 in our designs). Averaging over participants absorbs this inflation into *σ*_*n*_.

#### Consequences for SIMEX extrapolants

Adding bootstrap noise of variance 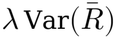 scales the noise by 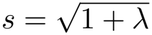.

- At exact ties of 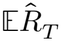, positive homogeneity of 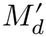 makes the selection term −*κsσ*_*n*_ + *o*(*sσ*_*n*_), which is linear in *s*. This motivates the √-noise extrapolant.
- With a gap *δ* ≫ *sσ*_*n*_, the selection term is negligible, and the smooth curvature of the distance transform gives a term proportional to 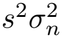, which is linear in λ. Quadratic-in-λ extrapolation is then adequate.
- In the crossover the selection term is *sσ*_*n*_*g*(*δ*/(*sσ*_*n*_)), whose local log–log slope in *s* is 1+*x*{1− Φ(*x*)}/*g*(*x*) with *x* = *δ*/(*sσ*_*n*_). This exceeds 2 once *x* exceeds about 0.6, and it grows without bound as *x* → ∞.

No fixed exponent is therefore exact across all regimes, and constraining the power-law exponent to [1, 2] is a regularisation choice, not a bound. Experiment H quantifies its effect (Table S11; Figure S7). Hirano and Porter (2012) show that no locally asymptotically unbiased estimator of such a functional exists at a point of nondifferentiability. Their result concerns estimators. It does not imply that every confidence procedure must fail, and we do not claim that it does. It explains why bias corrections built for one local regime should be expected to perform unevenly across regimes, and why the union and bracketing rules were evaluated by their worst case over regimes.

#### Outline of the argument and conditions for (A1)

For (b), the rescaled error 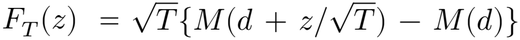 is Lipschitz with constant *p* − 1 for every *T* and equals 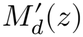 whenever 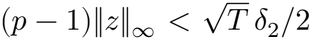, where *δ*_2_ is the gap to the best non-optimal tree. Under (A1), 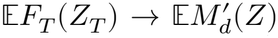, which gives the *o*(*T*^−1/2^) remainder. Under (A3), |E*F*_*T*_(*Z*_*T*_) − E*F*_*T*_ (*Z*)| ≤ (*p* − 1)*W*_1_ = *O*(*T*^−1/2^), and *F*_*T*_ differs from 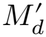 only where ‖*Z*‖_∞_ is of order 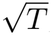, which has exponentially small Gaussian probability; this gives the *O*(*T*^−1^) remainder. (A2) makes E min_*τ*_ ℓ_*τ*_ (*Z*) strictly negative. Part (d) uses min(*a, b*) = *a* − (*a* − *b*)_+_. A sufficient condition for (A1) is that the multivariate series is a stationary linear process with absolutely summable coefficient matrices, driven by independent and identically distributed innovations with finite moments of order 4 + *η* for some *η* > 0. Finite fourth moments give the central limit theorem for sample cross-correlations (Brockwell & Davis, 1991, Chapters 7 and 11), and the additional moment gives the uniform integrability of ‖*Z*_*T*_ ‖^2^. The Gaussian AR(1) generator used here satisfies this condition, and so do the *t*_5_ innovations of experiment J, which have finite moments of every order below 5. The map 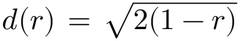 used here is smooth on correlations below 1 but not at *r* = 1, so (A1) for the edge lengths follows from the central limit theorem for correlations by the delta method when every off-diagonal population correlation is below 1, as it is in every design here. The same holds for any other transformation of correlation into edge length that is differentiable at the population correlations; otherwise (A1) has to be checked for the edge lengths directly.

Other references are as in the main text.

## S2 Implementation details

### Generators

The AR(1) generator, endpoint definitions and persistent-homology code are the archived implementations, imported unchanged. H1 uses the archived exact F_2_ reduction on the complete two-skeleton; edges enter before triangles at equal filtration values. Tie-breaking matrices are fixed per (*p, ε*) from a seeded generator and are identical across cells. Heterogeneous participant matrices are projected to the positive-definite cone with an eigenvalue floor of 0.05 and renormalised to unit diagonal; the number of projected matrices is recorded per replicate.

### Group-level estimators

For each visit, 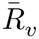 is the mean of participant correlation matrices. Participant-bootstrap deviations 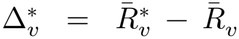 resample participants jointly across visits, preserving the pairing.

- **Percentile bootstrap:** percentile interval of 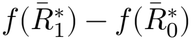, with *B* = 4,000 in the confirmatory run.
- **Numerical delta** (Hong & Li, 2018): 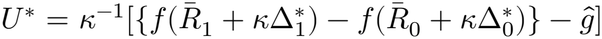, where 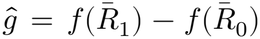. The interval is 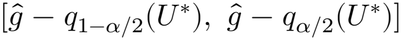 and the point estimate is 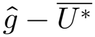. Distances are clipped to the valid range before the MST. For linear endpoints the method reduces exactly to the bootstrap.
- **SIMEX:** λ ∈ {0, 0.25, 0.5, 1, 1.5, 2, 3}, with 100 inner draws per λ shared across λ (common random numbers). Extrapolant fits:
  - √-noise and quadratic: ordinary least squares;
  - power: profile least squares over γ ∈ {1.00, 1.01, …, 2.00};
  - rational *a* + *b*/(*c* + *λ*): profile over *c* on a 300-point geometric grid in [1.02, 200];
  - AIC average: weights from Gaussian AIC with 2 and 3 parameters.
  The SE of every extrapolant, and of the bracketing centre, comes from 200 outer participant-bootstrap resamples that recompute the full SIMEX curve. Intervals are normal with *z*_0.99375_.
- **Group-size Richardson:** E*f* of the mean of *m* participants is estimated by averaging *f* over 200 random subsets of size *m* (a U-statistic, unbiased for that expectation) at *m* = *n, n*/2 and *n*/4. A visit-specific rate is estimated as *r* = log_2_(|*d*_2_|/|*d*_1_|) from successive differences, clipped to [0.25, 2]; if the differences change sign, no correction is made. The estimate is extrapolated to *m* → ∞. The two-term variant uses fixed weights cancelling *m*^−1/2^ and *m*^−1^ terms. A delete-a-group jackknife with 20 groups gives the SE, with *t*_19_ critical values.

### Clipping and the computed functional

Every implementation clips correlations to [−1 + 10^−6^, 1 − 10^−6^] before computing distances 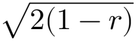, so the summary actually computed is the H0 functional extended by clipping. Raw sample correlations lie in [−1, 1] and are changed only when |*r*| > 1 − 10^−6^. Jackknife matrices, and group means perturbed by SIMEX noise, can leave [−1, 1]; the MST is then computed on clipped dissimilarities, which remain well defined but are no longer the Euclidean distances of a correlation matrix. We measured how often this happens with the generator of the simulation campaigns (`results/clipping/clip_frequency.py`; 20 studies of 40 participants per row, block and HCP structures). No entry of a raw participant matrix, of a group mean, or of a raw group mean perturbed at the largest SIMEX noise level (λ = 3) was clipped at any record length from 12 to 240 frames. In single jackknife matrices, 1.7% (block) and 2.6% (HCP) of off-diagonal entries were clipped at 12 frames, 0.04% and 0.14% at 24 frames, at most 0.0005% at 48 frames, and none from 60 frames on; in jackknife group means perturbed at λ = 3, about 0.0005% at 12 frames (HCP) and none otherwise. Clipping therefore matters only for per-participant summaries of jackknife matrices from very short records, an analysis we do not recommend, and not for the group-level estimators. The clipping frequency in the real-recording arms was not recorded; `tieaware` 1.3.0 reports it (`clipped_fraction`).

### Input checks in tieaware 1.3.0

`group_h0_change` and `pd_change_intervals` reject non-finite, non-square, asymmetric or non-unit-diagonal inputs, mismatched visits and fewer than two participants. `debiased_corr` rejects records with fewer than 4 frames, non-finite values, or a series that is constant over the record or over either half; for odd *T* the full-record matrix uses all *T* frames and the halves the first 2⌊*T* /2⌋. None of these checks changes a result for valid input, and the equivalence test against the locked implementation still passes. The SIMEX diagnostics now flag fits on a limit of the exponent constraint and nearly flat SIMEX curves (Section 3.9 of the main text).

#### Tournament-only methods

- **Record-length extrapolation:** full, half and quarter records; rate estimated per participant or pooled; Richardson correction; jackknife over participants.
- **Within-record bootstrap:** stationary block bootstrap within each record, giving 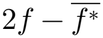.
- **Ledoit–Wolf shrinkage:** analytic intensity per record.
- **Marchenko–Pastur clipping:** eigenvalues below the upper MP edge replaced by their mean.
- **Tie pooling:** edge lengths whose difference is below two pooled SEs are merged before the MST.
- **Matrix-tree free energy:** 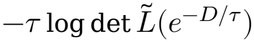, where 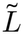 is a reduced Laplacian. It equals the MST weight minus τ times the log number of near-optimal trees. Richardson extrapolation in τ removes the tie entropy; τ is proportional to the edge SD, with a floor for numerical conditioning, and the computation uses bottleneck scaling.

### Feature model

The model is as in the archived benchmark. Experiment C added interior γ = (0.1, −0.075), γ drawn from Uniform[−0.2, 0.2]^2^ in each replicate, and the signal-aligned bounded interval.

## S3 Computation, provenance and deviations

All campaigns ran on the University of Cyprus HPC facility under SLURM, with Python 3.12.15, NumPy 2.3.5 and SciPy 1.17.0. CPU workers used NumPy, and GPU workers (NVIDIA V100) used PyTorch 2.14.1 (CUDA 12.6) in float64, with device-resident kernels that matched NumPy to within 10^−8^ (tournament) and 10^−14^ (confirmatory unit test); separate child seed streams were used for bootstrap draws. Experiments F–L ran on two CPU cores, and experiments M, N and P–R on the University of Cyprus HPC facility.

### Mechanism experiments (A–E)

One compute node repeatedly put job launches into a held state (“user environment retrieval failed”). The remaining 101 cells were completed by eight worker jobs excluding that node. This changed scheduling only; seeds and code were unchanged, and integrity checks passed.

### Tournament

Cells T1 and T2 ran on CPU workers and T3 on V100 GPUs. A second node with the same fault was excluded.

### Confirmatory run

The run used a self-healing work-stealing scheduler: atomic claim files, heartbeats, reclaim with resume, and automatic release of held jobs after excluding the failing nodes. Requests were right-sized: CPU workers used 1 core and 1.2 GB, and GPU workers 1 core, 8 GB and 1 GPU. It completed in 7.69 h with no reclaimed, healed or failed cells.

### Experiment F

Ran on a two-core cloud workstation (Python 3.13, NumPy 2) with two workers, using the `tieaware` implementation. The run took about 95 minutes, and all 960 replicates completed. The design was fixed before the first replicate.

### Experiments G and H

Ran on the same workstation as experiment F, with the code in the submission archive (`results/participant_number_G/` and `results/exponent_H/`). Each design was fixed before its first replicate, and every planned replicate completed (1,920 for G and 1,500 for H). Experiment G resumed after one restart of the workstation: the worker skips replicates already written, and seeds depend only on cell and replicate index, so the restart did not change any result. Near the end, a second process ran the remaining queue of one worker in reverse order; 145 replicates were computed by both processes and were identical in every field, and duplicates were dropped before analysis. The boundary-hit frequencies (Table S11b) were computed from the confirmatory replicate records without rerunning any method.

### Path handling

All scripts locate data through `dcipaths.py` at the archive root. Every location can be overridden with an environment variable, and the defaults are relative to the archive.

### Packaging

The confirmatory manifest lists a source snapshot that was excluded from the returned results archive to save space. The code is identical to the released `dci_confirm_v1` package included with this submission.

### Experiments I–L

These four experiments were run after the locked campaigns, on two CPU cores, with designs written into the header of each script before the first replicate ran (`expI.py`, `expJL.py` and `expK.py`, each in the result folder of its experiment). Two departures from those designs are recorded in the scripts and in the main text. The null cells of experiment K were extended from 100 to 300 studies after the first 100 gave an equal-record diameter rate of 0.11; Table S15b gives both. The replay part of experiment L (`replay_C2_cell32.py`) was added after its first part was complete.

### Experiment M

Experiment M ran on the University of Cyprus HPC facility after experiments I–L, on the Neuromatch Academy release of HCP resting-state time courses. Its code is in the `code` folder of `results/real_recordings_M`. The designs of M1 and M2 are written in the headers of `expM1_levels.py` and `expM2_null.py`, and the code was tested on synthetic data in the same file layout before any recording was read. One choice was made after a timing trial and before the run: the null test M2 uses a fixed, seeded subset of 100 of the 360 parcels, because a replicate with all 360 took more than 30 minutes. The archive contains the summaries produced by `aggregate.py`, in the `summary` folder beside the code; the time courses themselves are not redistributed. Part M3 (`expM3_position.py`, `expM3_matched.py`) was written after the results of M1 and M2 had been seen, and is exploratory; its third part regenerates the M2 draws from their seeds, and reproduces the M2 paired estimates of the truncated windows exactly. The replicate-level records of all three parts are in the `runs` folder. For this experiment the bootstrap in `tieaware` was changed to process its draws in chunks, which bounds memory for large networks; the random draws and every result are unchanged, and the equivalence test against the locked confirmatory implementation still passes.

### Experiment N

Experiment N ran on the University of Cyprus HPC facility after experiment M, on the same recordings. Its code is in `results/followup_N/code`, and the designs of N1–N3 are written in the headers of `expN1_controls.py`, `expN2_null_controls.py` and `expN3_plasmode.py`. Before it was run on the 339 recordings, the code passed a self-test on synthetic data in the layout of the release (`tests/test_N.py`), which includes an exact replay of the M2 windows, and N1 was run on the seven recordings of experiment I, where it reproduced every record-length change reported for that experiment exactly. Part N4 was added after the results of N2 had been seen; it runs the M2 code (`legacy/expM2_null.py`) unchanged with global signal regression. Part N5 was added after N4, during the final review of the manuscript; it runs the matched-position code of M3 (`legacy/expN5_matched.py`) with a switch for global signal regression, and passed a self-test on synthetic data (`tests/test_N5.py`) before it was run. The replicate-level records are in `results/followup_N/runs` (N4 in `N4_M2_p100_gsr`), and `aggregate_N.py`, `aggregate_N4.py` and `aggregate_N5.py` recompute every summary in `results/followup_N/summary` from them; the replay checks of N2 and N4 against M2 and N2, and of N5 against M3, are part of that aggregation and give identical estimates. The truths of the plasmode N3 (the participants’ day-specific correlation matrices) are derived from HCP data and are not redistributed; `expN3_plasmode.py --truths` rebuilds them from the release, and `truths.json` records the estimands they imply.

### Experiments P–R

Experiments P–R ran on the University of Cyprus HPC facility after experiment N, under SLURM job arrays of one CPU core each (160 tasks for P, 40 for Q and 60 for R). Their code is in `results/followup_P/code`, with the designs in the headers of `expP_paediatric.py`, `expQ_hcp_pd.py` and `expR_confirm_pd.py` and the screening rules in `fetch_P.py`. The design note was written, and the code passed a self-test (`tests/test_P.py`), before any paediatric recording was analysed. The self-test runs the screening on mock downloads, checks the frame plans and that every atlas and global-signal setting receives the same children and frames, and checks that Q and R regenerate the original data exactly. The first setup attempt stopped during download, when a partly written cache file could not be read. It was corrected by writing each file atomically and downloading again any file that could not be read; no connectivity had been computed and no job had been submitted. Screening, fixed in advance, proceeded as follows. ABIDE: typically developing controls (DX_GROUP = 2) younger than 18 with preprocessed files (367); all four files present, with equal frame counts of at least 146 and finite values (307; the 60 exclusions were all short runs: 31 from UCLA_1, 14 from OHSU, 13 from UCLA_2 and 2 from KKI); regions with positive variance in both strategies for at least 95% of these children (all 200 CC200 and all 116 AAL regions); and children with no constant kept region (293). Penn LEAD: resting runs with both a time series and a confounds file (83 runs of 26 participants); the earliest session with two resting runs, using its two lowest-numbered runs (24 participants); and parcels finite and non-constant in every selected run (all 156). All 24 adolescents retained at least 40 frames in both runs at both thresholds. The SHA-256 checksum of every downloaded file (417) is in `results/followup_P/provenance/download_manifest.tsv`. The comparators’ bootstrap seeds extend the original analysis seeds of each study by a new child key, so the data and the paired analyses of Q and R are those of the original experiments; every replay check is in `results/followup_P/summary/report_PQR.txt`. All 6,900 P studies, 10,200 Q studies and 83,600 R datasets completed, and none of the 260 task logs (archived in `provenance/cluster_job_logs_PQR.tar.gz`) contains an error. The mechanism check of Section 3.13 (`mechanism_contiguous_vs_scattered.py`) was added after the results of P had been seen; it ran on one CPU core in under a minute.

### Campaign names

The code, protocols and result folders use working names for two campaigns: the calibration benchmark is the *archived benchmark*, and the mechanism experiments A–E are the *revision* campaign.

### Labels

The locked confirmatory protocol, the code and the result files call the two union hypotheses H1 (`union_simex`) and H2 (`union4`), and the bracketing interval `simex_honest` (confirmatory code) or `bias_aware` (experiment F records). The manuscript and this supplement call the union rules U2 and U4, so that H0 and H1 refer only to the homology endpoints.

### Deviations from the locked protocols

None affected seeds, code, designs, methods or criteria. No method or criterion was changed after results were seen. The union rules of the tournament were explicitly post hoc and were confirmed only on fresh seeds.

## S4 Supplementary tables

### A. Bounded interval: coverage is bought with informativeness

### B. Shared bias outside the bound: false directional conclusions

## S4 Supplementary tables

**Table S1a.** Experiment A, H0 (mean finite death): per-participant paired intervals (250 replicates per row).

| Effect | ε | n | T | Truth | Bias | MCSE | Bias/SD | Coverage | False direction |
|---|---|---|---|---|---|---|---|---|---|
| integration | 0 | 40 | 120 | −0.0433 | −0.0350 | 0.00038 | −0.87 | 0.000 | 0.000 |
| integration | 0 | 40 | 240 | −0.0433 | −0.0249 | 0.00029 | −0.84 | 0.000 | 0.000 |
| integration | 0 | 40 | 480 | −0.0433 | −0.0177 | 0.00021 | −0.84 | 0.012 | 0.000 |
| integration | 0 | 40 | 960 | −0.0433 | −0.0128 | 0.00015 | −0.85 | 0.000 | 0.000 |
| integration | 0 | 40 | 1920 | −0.0433 | −0.0091 | 0.00011 | −0.85 | 0.000 | 0.000 |
| integration | 0 | 120 | 120 | −0.0433 | −0.0352 | 0.00024 | −0.86 | 0.000 | 0.000 |
| integration | 0 | 120 | 240 | −0.0433 | −0.0251 | 0.00018 | −0.85 | 0.000 | 0.000 |
| integration | 0 | 120 | 480 | −0.0433 | −0.0177 | 0.00012 | −0.84 | 0.000 | 0.000 |
| integration | 0 | 120 | 960 | −0.0433 | −0.0126 | 0.00009 | −0.84 | 0.000 | 0.000 |
| integration | 0 | 120 | 1920 | −0.0433 | −0.0091 | 0.00006 | −0.85 | 0.000 | 0.000 |
| integration | 0.02 | 40 | 120 | −0.0520 | −0.0278 | 0.00041 | −0.69 | 0.048 | 0.000 |
| integration | 0.02 | 40 | 240 | −0.0520 | −0.0183 | 0.00029 | −0.62 | 0.080 | 0.000 |
| integration | 0.02 | 40 | 480 | −0.0520 | −0.0113 | 0.00021 | −0.54 | 0.204 | 0.000 |
| integration | 0.02 | 40 | 960 | −0.0520 | −0.0067 | 0.00015 | −0.45 | 0.464 | 0.000 |
| integration | 0.02 | 40 | 1920 | −0.0520 | −0.0038 | 0.00011 | −0.35 | 0.632 | 0.000 |
| integration | 0.02 | 120 | 120 | −0.0520 | −0.0281 | 0.00026 | −0.68 | 0.000 | 0.000 |
| integration | 0.02 | 120 | 240 | −0.0520 | −0.0182 | 0.00016 | −0.62 | 0.000 | 0.000 |
| integration | 0.02 | 120 | 480 | −0.0520 | −0.0113 | 0.00011 | −0.54 | 0.000 | 0.000 |
| integration | 0.02 | 120 | 960 | −0.0520 | −0.0069 | 0.00009 | −0.46 | 0.008 | 0.000 |
| integration | 0.02 | 120 | 1920 | −0.0520 | −0.0038 | 0.00006 | −0.35 | 0.100 | 0.000 |
| integration | 0.05 | 40 | 120 | −0.0571 | −0.0252 | 0.00041 | −0.62 | 0.116 | 0.000 |
| integration | 0.05 | 40 | 240 | −0.0571 | −0.0164 | 0.00032 | −0.56 | 0.212 | 0.000 |
| integration | 0.05 | 40 | 480 | −0.0571 | −0.0102 | 0.00021 | −0.49 | 0.340 | 0.000 |
| integration | 0.05 | 40 | 960 | −0.0571 | −0.0065 | 0.00016 | −0.43 | 0.468 | 0.000 |
| integration | 0.05 | 40 | 1920 | −0.0571 | −0.0039 | 0.00011 | −0.36 | 0.628 | 0.000 |
| integration | 0.05 | 120 | 120 | −0.0571 | −0.0256 | 0.00025 | −0.63 | 0.000 | 0.000 |
| integration | 0.05 | 120 | 240 | −0.0571 | −0.0172 | 0.00017 | −0.59 | 0.000 | 0.000 |
| integration | 0.05 | 120 | 480 | −0.0571 | −0.0105 | 0.00013 | −0.50 | 0.000 | 0.000 |
| integration | 0.05 | 120 | 960 | −0.0571 | −0.0066 | 0.00009 | −0.44 | 0.020 | 0.000 |
| integration | 0.05 | 120 | 1920 | −0.0571 | −0.0040 | 0.00006 | −0.37 | 0.072 | 0.000 |
| integration | 0.08 | 40 | 120 | −0.0689 | −0.0192 | 0.00042 | −0.48 | 0.340 | 0.000 |
| integration | 0.08 | 40 | 240 | −0.0689 | −0.0109 | 0.00029 | −0.37 | 0.616 | 0.000 |
| integration | 0.08 | 40 | 480 | −0.0689 | −0.0054 | 0.00022 | −0.25 | 0.848 | 0.000 |
| integration | 0.08 | 40 | 960 | −0.0689 | −0.0020 | 0.00015 | −0.13 | 0.956 | 0.000 |
| integration | 0.08 | 40 | 1920 | −0.0689 | −0.0004 | 0.00011 | −0.04 | 0.976 | 0.000 |
| integration | 0.08 | 120 | 120 | −0.0689 | −0.0184 | 0.00025 | −0.45 | 0.004 | 0.000 |
| integration | 0.08 | 120 | 240 | −0.0689 | −0.0106 | 0.00016 | −0.36 | 0.080 | 0.000 |
| integration | 0.08 | 120 | 480 | −0.0689 | −0.0052 | 0.00012 | −0.25 | 0.408 | 0.000 |
| integration | 0.08 | 120 | 960 | −0.0689 | −0.0022 | 0.00009 | −0.14 | 0.832 | 0.000 |
| integration | 0.08 | 120 | 1920 | −0.0689 | −0.0003 | 0.00006 | −0.03 | 0.988 | 0.000 |
| loop | 0 | 40 | 120 | −0.0003 | 0.0491 | 0.00033 | 1.57 | 0.000 | 1.000 |
| loop | 0 | 40 | 240 | −0.0003 | 0.0367 | 0.00023 | 1.64 | 0.000 | 1.000 |
| loop | 0 | 40 | 480 | −0.0003 | 0.0263 | 0.00016 | 1.63 | 0.000 | 1.000 |
| loop | 0 | 40 | 960 | −0.0003 | 0.0183 | 0.00011 | 1.59 | 0.000 | 1.000 |
| loop | 0 | 40 | 1920 | −0.0003 | 0.0129 | 0.00008 | 1.59 | 0.000 | 1.000 |
| loop | 0 | 120 | 120 | −0.0003 | 0.0491 | 0.00018 | 1.57 | 0.000 | 1.000 |
| loop | 0 | 120 | 240 | −0.0003 | 0.0368 | 0.00013 | 1.61 | 0.000 | 1.000 |
| loop | 0 | 120 | 480 | −0.0003 | 0.0261 | 0.00009 | 1.61 | 0.000 | 1.000 |
| loop | 0 | 120 | 960 | −0.0003 | 0.0183 | 0.00007 | 1.60 | 0.000 | 1.000 |
| loop | 0 | 120 | 1920 | −0.0003 | 0.0130 | 0.00005 | 1.60 | 0.000 | 1.000 |
| loop | 0.02 | 40 | 120 | 0.0084 | 0.0423 | 0.00031 | 1.35 | 0.000 | 0.000 |
| loop | 0.02 | 40 | 240 | 0.0084 | 0.0310 | 0.00023 | 1.37 | 0.000 | 0.000 |
| loop | 0.02 | 40 | 480 | 0.0084 | 0.0204 | 0.00016 | 1.26 | 0.000 | 0.000 |
| loop | 0.02 | 40 | 960 | 0.0084 | 0.0131 | 0.00012 | 1.13 | 0.000 | 0.000 |
| loop | 0.02 | 40 | 1920 | 0.0084 | 0.0085 | 0.00008 | 1.03 | 0.000 | 0.000 |
| loop | 0.02 | 120 | 120 | 0.0084 | 0.0428 | 0.00018 | 1.37 | 0.000 | 0.000 |
| loop | 0.02 | 120 | 240 | 0.0084 | 0.0311 | 0.00013 | 1.36 | 0.000 | 0.000 |
| loop | 0.02 | 120 | 480 | 0.0084 | 0.0207 | 0.00010 | 1.27 | 0.000 | 0.000 |
| loop | 0.02 | 120 | 960 | 0.0084 | 0.0133 | 0.00006 | 1.14 | 0.000 | 0.000 |
| loop | 0.02 | 120 | 1920 | 0.0084 | 0.0083 | 0.00005 | 1.01 | 0.000 | 0.000 |
| loop | 0.05 | 40 | 120 | 0.0229 | 0.0315 | 0.00033 | 1.01 | 0.000 | 0.000 |
| loop | 0.05 | 40 | 240 | 0.0229 | 0.0212 | 0.00022 | 0.94 | 0.000 | 0.000 |
| loop | 0.05 | 40 | 480 | 0.0229 | 0.0130 | 0.00017 | 0.80 | 0.024 | 0.000 |
| loop | 0.05 | 40 | 960 | 0.0229 | 0.0075 | 0.00013 | 0.65 | 0.100 | 0.000 |
| loop | 0.05 | 40 | 1920 | 0.0229 | 0.0042 | 0.00008 | 0.51 | 0.264 | 0.000 |
| loop | 0.05 | 120 | 120 | 0.0229 | 0.0308 | 0.00017 | 0.99 | 0.000 | 0.000 |
| loop | 0.05 | 120 | 240 | 0.0229 | 0.0216 | 0.00013 | 0.95 | 0.000 | 0.000 |
| loop | 0.05 | 120 | 480 | 0.0229 | 0.0129 | 0.00009 | 0.79 | 0.000 | 0.000 |
| loop | 0.05 | 120 | 960 | 0.0229 | 0.0075 | 0.00007 | 0.64 | 0.000 | 0.000 |
| loop | 0.05 | 120 | 1920 | 0.0229 | 0.0042 | 0.00005 | 0.50 | 0.000 | 0.000 |
| loop | 0.08 | 40 | 120 | 0.0458 | 0.0208 | 0.00030 | 0.67 | 0.052 | 0.000 |
| loop | 0.08 | 40 | 240 | 0.0458 | 0.0152 | 0.00021 | 0.67 | 0.052 | 0.000 |
| loop | 0.08 | 40 | 480 | 0.0458 | 0.0088 | 0.00017 | 0.53 | 0.220 | 0.000 |
| loop | 0.08 | 40 | 960 | 0.0458 | 0.0048 | 0.00012 | 0.40 | 0.516 | 0.000 |
| loop | 0.08 | 40 | 1920 | 0.0458 | 0.0023 | 0.00008 | 0.27 | 0.800 | 0.000 |
| loop | 0.08 | 120 | 120 | 0.0458 | 0.0210 | 0.00017 | 0.67 | 0.000 | 0.000 |
| loop | 0.08 | 120 | 240 | 0.0458 | 0.0151 | 0.00014 | 0.66 | 0.000 | 0.000 |
| loop | 0.08 | 120 | 480 | 0.0458 | 0.0086 | 0.00009 | 0.51 | 0.000 | 0.000 |
| loop | 0.08 | 120 | 960 | 0.0458 | 0.0045 | 0.00007 | 0.38 | 0.044 | 0.000 |
| loop | 0.08 | 120 | 1920 | 0.0458 | 0.0025 | 0.00005 | 0.29 | 0.256 | 0.000 |

**Table S1b.** Experiment A, H1 (total lifetime / (p − 1)): per-participant paired intervals (250 replicates per row).

| Effect | ε | n | T | Truth | Bias | MCSE | Bias/SD | Coverage | False direction |
|---|---|---|---|---|---|---|---|---|---|
| integration | 0 | 40 | 120 | 0.0000 | −0.0006 | 0.00007 | −0.08 | 0.972 | 0.028 |
| integration | 0 | 40 | 240 | 0.0000 | 0.0003 | 0.00005 | 0.05 | 0.988 | 0.012 |
| integration | 0 | 40 | 480 | 0.0000 | 0.0004 | 0.00004 | 0.10 | 0.956 | 0.044 |
| integration | 0 | 40 | 960 | 0.0000 | 0.0005 | 0.00003 | 0.17 | 0.904 | 0.096 |
| integration | 0 | 40 | 1920 | 0.0000 | 0.0003 | 0.00002 | 0.18 | 0.908 | 0.092 |
| integration | 0 | 120 | 120 | 0.0000 | −0.0005 | 0.00004 | −0.06 | 0.964 | 0.036 |
| integration | 0 | 120 | 240 | 0.0000 | 0.0003 | 0.00003 | 0.05 | 0.976 | 0.024 |
| integration | 0 | 120 | 480 | 0.0000 | 0.0004 | 0.00002 | 0.12 | 0.888 | 0.112 |
| integration | 0 | 120 | 960 | 0.0000 | 0.0004 | 0.00002 | 0.16 | 0.776 | 0.224 |
| integration | 0 | 120 | 1920 | 0.0000 | 0.0004 | 0.00001 | 0.18 | 0.704 | 0.296 |
| integration | 0.02 | 40 | 120 | 0.0033 | −0.0037 | 0.00007 | −0.52 | 0.260 | 0.024 |
| integration | 0.02 | 40 | 240 | 0.0033 | −0.0030 | 0.00005 | −0.56 | 0.176 | 0.004 |
| integration | 0.02 | 40 | 480 | 0.0033 | −0.0028 | 0.00004 | −0.71 | 0.052 | 0.000 |
| integration | 0.02 | 40 | 960 | 0.0033 | −0.0026 | 0.00003 | −0.86 | 0.016 | 0.000 |
| integration | 0.02 | 40 | 1920 | 0.0033 | −0.0024 | 0.00002 | −1.04 | 0.000 | 0.000 |
| integration | 0.02 | 120 | 120 | 0.0033 | −0.0038 | 0.00004 | −0.52 | 0.000 | 0.028 |
| integration | 0.02 | 120 | 240 | 0.0033 | −0.0029 | 0.00003 | −0.55 | 0.000 | 0.000 |
| integration | 0.02 | 120 | 480 | 0.0033 | −0.0027 | 0.00002 | −0.69 | 0.000 | 0.000 |
| integration | 0.02 | 120 | 960 | 0.0033 | −0.0026 | 0.00002 | −0.85 | 0.000 | 0.000 |
| integration | 0.02 | 120 | 1920 | 0.0033 | −0.0024 | 0.00001 | −0.99 | 0.000 | 0.000 |
| integration | 0.05 | 40 | 120 | 0.0064 | −0.0071 | 0.00008 | −0.91 | 0.000 | 0.028 |
| integration | 0.05 | 40 | 240 | 0.0064 | −0.0061 | 0.00006 | −0.99 | 0.000 | 0.000 |
| integration | 0.05 | 40 | 480 | 0.0064 | −0.0053 | 0.00005 | −1.04 | 0.000 | 0.000 |
| integration | 0.05 | 40 | 960 | 0.0064 | −0.0045 | 0.00004 | −1.01 | 0.000 | 0.000 |
| integration | 0.05 | 40 | 1920 | 0.0064 | −0.0038 | 0.00004 | −1.00 | 0.000 | 0.000 |
| integration | 0.05 | 120 | 120 | 0.0064 | −0.0071 | 0.00004 | −0.90 | 0.000 | 0.044 |
| integration | 0.05 | 120 | 240 | 0.0064 | −0.0059 | 0.00004 | −0.96 | 0.000 | 0.004 |
| integration | 0.05 | 120 | 480 | 0.0064 | −0.0052 | 0.00003 | −1.02 | 0.000 | 0.000 |
| integration | 0.05 | 120 | 960 | 0.0064 | −0.0046 | 0.00003 | −1.03 | 0.000 | 0.000 |
| integration | 0.05 | 120 | 1920 | 0.0064 | −0.0038 | 0.00002 | −0.98 | 0.000 | 0.000 |
| integration | 0.08 | 40 | 120 | 0.0004 | −0.0012 | 0.00008 | −0.14 | 0.952 | 0.028 |
| integration | 0.08 | 40 | 240 | 0.0004 | 0.0000 | 0.00007 | 0.00 | 0.992 | 0.000 |
| integration | 0.08 | 40 | 480 | 0.0004 | 0.0006 | 0.00006 | 0.10 | 0.968 | 0.000 |
| integration | 0.08 | 40 | 960 | 0.0004 | 0.0012 | 0.00005 | 0.23 | 0.876 | 0.000 |
| integration | 0.08 | 40 | 1920 | 0.0004 | 0.0013 | 0.00005 | 0.29 | 0.780 | 0.000 |
| integration | 0.08 | 120 | 120 | 0.0004 | −0.0013 | 0.00005 | −0.16 | 0.768 | 0.104 |
| integration | 0.08 | 120 | 240 | 0.0004 | −0.0001 | 0.00004 | −0.01 | 0.988 | 0.000 |
| integration | 0.08 | 120 | 480 | 0.0004 | 0.0006 | 0.00004 | 0.09 | 0.892 | 0.000 |
| integration | 0.08 | 120 | 960 | 0.0004 | 0.0011 | 0.00003 | 0.21 | 0.624 | 0.000 |
| integration | 0.08 | 120 | 1920 | 0.0004 | 0.0013 | 0.00003 | 0.29 | 0.288 | 0.000 |
| loop | 0 | 40 | 120 | 0.0210 | 0.0017 | 0.00010 | 0.16 | 0.972 | 0.000 |
| loop | 0 | 40 | 240 | 0.0210 | 0.0024 | 0.00008 | 0.30 | 0.760 | 0.000 |
| loop | 0 | 40 | 480 | 0.0210 | 0.0016 | 0.00006 | 0.28 | 0.764 | 0.000 |
| loop | 0 | 40 | 960 | 0.0210 | 0.0010 | 0.00004 | 0.27 | 0.796 | 0.000 |
| loop | 0 | 40 | 1920 | 0.0210 | 0.0006 | 0.00003 | 0.23 | 0.872 | 0.000 |
| loop | 0 | 120 | 120 | 0.0210 | 0.0015 | 0.00006 | 0.14 | 0.836 | 0.000 |
| loop | 0 | 120 | 240 | 0.0210 | 0.0023 | 0.00005 | 0.30 | 0.236 | 0.000 |
| loop | 0 | 120 | 480 | 0.0210 | 0.0016 | 0.00003 | 0.29 | 0.252 | 0.000 |
| loop | 0 | 120 | 960 | 0.0210 | 0.0010 | 0.00002 | 0.25 | 0.424 | 0.000 |
| loop | 0 | 120 | 1920 | 0.0210 | 0.0007 | 0.00002 | 0.25 | 0.396 | 0.000 |
| loop | 0.02 | 40 | 120 | 0.0205 | 0.0016 | 0.00010 | 0.16 | 0.956 | 0.000 |
| loop | 0.02 | 40 | 240 | 0.0205 | 0.0025 | 0.00008 | 0.31 | 0.720 | 0.000 |
| loop | 0.02 | 40 | 480 | 0.0205 | 0.0018 | 0.00006 | 0.30 | 0.752 | 0.000 |
| loop | 0.02 | 40 | 960 | 0.0205 | 0.0012 | 0.00004 | 0.29 | 0.784 | 0.000 |
| loop | 0.02 | 40 | 1920 | 0.0205 | 0.0008 | 0.00003 | 0.25 | 0.824 | 0.000 |
| loop | 0.02 | 120 | 120 | 0.0205 | 0.0015 | 0.00006 | 0.15 | 0.844 | 0.000 |
| loop | 0.02 | 120 | 240 | 0.0205 | 0.0025 | 0.00005 | 0.31 | 0.180 | 0.000 |
| loop | 0.02 | 120 | 480 | 0.0205 | 0.0017 | 0.00003 | 0.30 | 0.284 | 0.000 |
| loop | 0.02 | 120 | 960 | 0.0205 | 0.0012 | 0.00002 | 0.29 | 0.280 | 0.000 |
| loop | 0.02 | 120 | 1920 | 0.0205 | 0.0008 | 0.00002 | 0.25 | 0.404 | 0.000 |
| loop | 0.05 | 40 | 120 | 0.0185 | 0.0029 | 0.00010 | 0.27 | 0.804 | 0.000 |
| loop | 0.05 | 40 | 240 | 0.0185 | 0.0043 | 0.00008 | 0.49 | 0.316 | 0.000 |
| loop | 0.05 | 40 | 480 | 0.0185 | 0.0036 | 0.00007 | 0.54 | 0.240 | 0.000 |
| loop | 0.05 | 40 | 960 | 0.0185 | 0.0030 | 0.00005 | 0.56 | 0.228 | 0.000 |
| loop | 0.05 | 40 | 1920 | 0.0185 | 0.0023 | 0.00004 | 0.54 | 0.220 | 0.000 |
| loop | 0.05 | 120 | 120 | 0.0185 | 0.0028 | 0.00007 | 0.26 | 0.396 | 0.000 |
| loop | 0.05 | 120 | 240 | 0.0185 | 0.0043 | 0.00005 | 0.49 | 0.004 | 0.000 |
| loop | 0.05 | 120 | 480 | 0.0185 | 0.0037 | 0.00004 | 0.54 | 0.000 | 0.000 |
| loop | 0.05 | 120 | 960 | 0.0185 | 0.0029 | 0.00003 | 0.55 | 0.000 | 0.000 |
| loop | 0.05 | 120 | 1920 | 0.0185 | 0.0023 | 0.00002 | 0.54 | 0.000 | 0.000 |
| loop | 0.08 | 40 | 120 | 0.0152 | 0.0043 | 0.00012 | 0.38 | 0.580 | 0.000 |
| loop | 0.08 | 40 | 240 | 0.0152 | 0.0066 | 0.00010 | 0.68 | 0.052 | 0.000 |
| loop | 0.08 | 40 | 480 | 0.0152 | 0.0059 | 0.00008 | 0.74 | 0.012 | 0.000 |
| loop | 0.08 | 40 | 960 | 0.0152 | 0.0047 | 0.00007 | 0.72 | 0.036 | 0.000 |
| loop | 0.08 | 40 | 1920 | 0.0152 | 0.0033 | 0.00005 | 0.62 | 0.092 | 0.000 |
| loop | 0.08 | 120 | 120 | 0.0152 | 0.0043 | 0.00006 | 0.38 | 0.052 | 0.000 |
| loop | 0.08 | 120 | 240 | 0.0152 | 0.0064 | 0.00006 | 0.66 | 0.000 | 0.000 |
| loop | 0.08 | 120 | 480 | 0.0152 | 0.0058 | 0.00005 | 0.72 | 0.000 | 0.000 |
| loop | 0.08 | 120 | 960 | 0.0152 | 0.0047 | 0.00004 | 0.71 | 0.000 | 0.000 |
| loop | 0.08 | 120 | 1920 | 0.0152 | 0.0033 | 0.00003 | 0.60 | 0.000 | 0.000 |

**Table S2.** Experiment E (network size), H0, n = 120, paired intervals (250 replicates per row). Segregation and mean FC coverage was 0.968–1.000 in every cell.

| Effect | p | ε | T | Truth | Bias | Bias/SD | Coverage |
|---|---|---|---|---|---|---|---|
| integration | 12 | 0 | 240 | −0.0433 | −0.0250 | −0.85 | 0.000 |
| integration | 12 | 0 | 960 | −0.0433 | −0.0127 | −0.84 | 0.000 |
| integration | 12 | 0.02 | 240 | −0.0520 | −0.0186 | −0.63 | 0.000 |
| integration | 12 | 0.02 | 960 | −0.0520 | −0.0068 | −0.46 | 0.000 |
| integration | 48 | 0 | 240 | −0.0101 | −0.0227 | −0.96 | 0.000 |
| integration | 48 | 0 | 960 | −0.0101 | −0.0113 | −0.93 | 0.000 |
| integration | 48 | 0.02 | 240 | −0.0122 | −0.0214 | −0.90 | 0.000 |
| integration | 48 | 0.02 | 960 | −0.0122 | −0.0104 | −0.85 | 0.000 |
| integration | 96 | 0 | 240 | −0.0050 | −0.0208 | −0.93 | 0.000 |
| integration | 96 | 0 | 960 | −0.0050 | −0.0105 | −0.90 | 0.000 |
| integration | 96 | 0.02 | 240 | −0.0060 | −0.0206 | −0.92 | 0.000 |
| integration | 96 | 0.02 | 960 | −0.0060 | −0.0105 | −0.91 | 0.000 |
| loop | 12 | 0 | 240 | −0.0003 | 0.0368 | 1.61 | 0.000 |
| loop | 12 | 0 | 960 | −0.0003 | 0.0185 | 1.60 | 0.000 |
| loop | 12 | 0.02 | 240 | 0.0084 | 0.0313 | 1.36 | 0.000 |
| loop | 12 | 0.02 | 960 | 0.0084 | 0.0133 | 1.14 | 0.000 |
| loop | 48 | 0 | 240 | 0.0329 | 0.0775 | 5.08 | 0.000 |
| loop | 48 | 0 | 960 | 0.0329 | 0.0398 | 5.08 | 0.000 |
| loop | 48 | 0.02 | 240 | 0.0475 | 0.0642 | 4.20 | 0.000 |
| loop | 48 | 0.02 | 960 | 0.0475 | 0.0280 | 3.56 | 0.000 |
| loop | 96 | 0 | 240 | 0.0380 | 0.0928 | 6.76 | 0.000 |
| loop | 96 | 0 | 960 | 0.0380 | 0.0481 | 6.88 | 0.000 |
| loop | 96 | 0.02 | 240 | 0.0527 | 0.0783 | 5.75 | 0.000 |
| loop | 96 | 0.02 | 960 | 0.0527 | 0.0357 | 5.08 | 0.000 |

**Table S3a.**
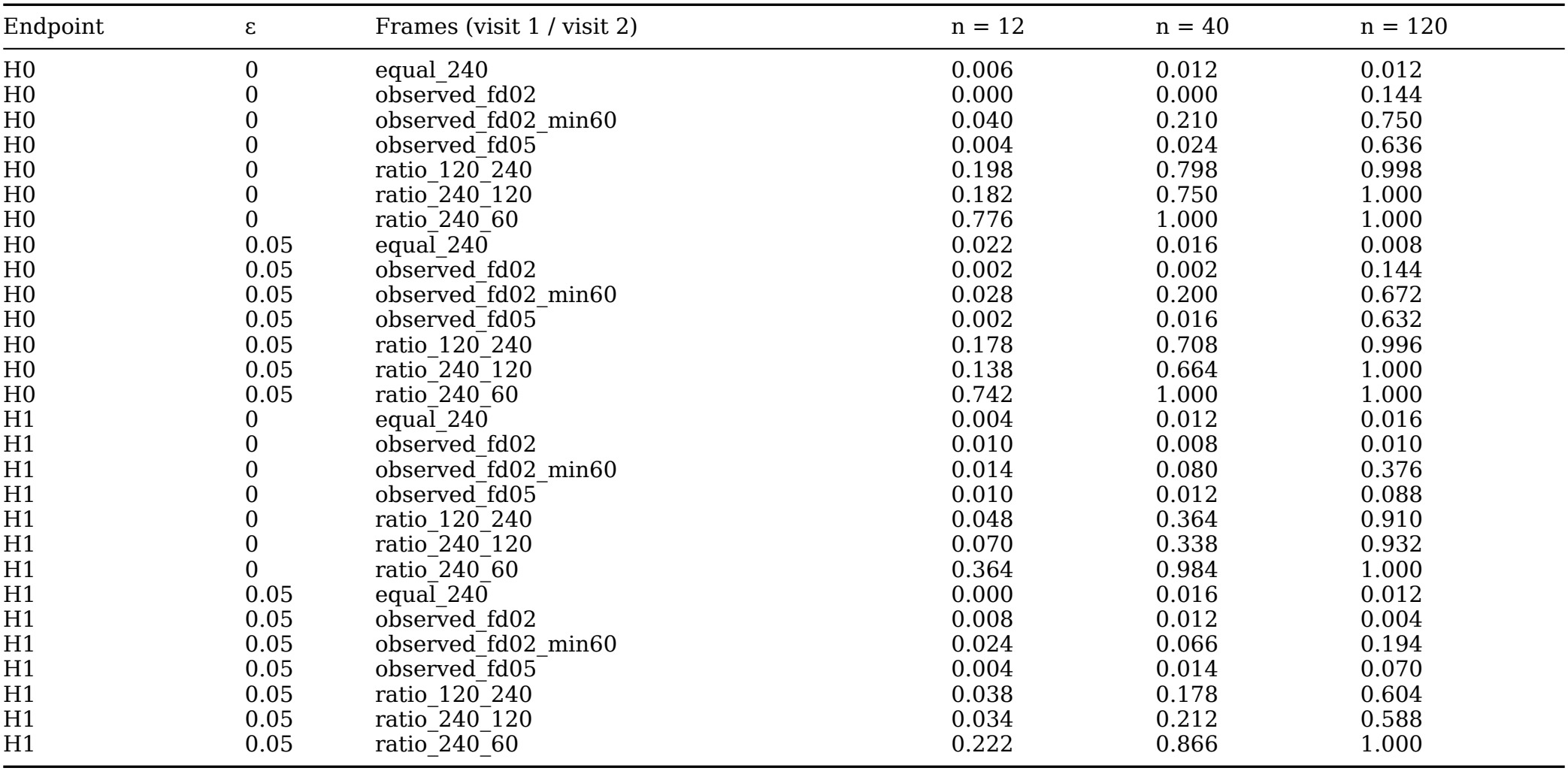
Experiment B: false directional conclusions under the null, paired per-participant intervals (500 replicates per cell). Calgary scenarios cycle the 12 observed visit pairs.

**Table S3b.** Confirmatory C2: false directional conclusions for H0 under the null (400 replicates per cell). The locked criterion C2 applies to n = 120; n = 40 is a secondary result. U2, U4: locked SIMEX unions; SX brk: bracketing interval; obs: Calgary retained-frame counts. The two-term group-size Richardson interval gave 0.000 in every cell.

| n | Frames | ε | Paired | Group pct | ND κ=1 | ND κ=n^1/3 | SX √ | SX quad | SX power | SX brk | U2 | U4 |
|---|---|---|---|---|---|---|---|---|---|---|---|---|
| 120 | 240_240 | 0 | 0.015 | 0.013 | 0.025 | 0.022 | 0.020 | 0.020 | 0.020 | 0.020 | 0.020 | 0.020 |
| 120 | 240_240 | 0.01 | 0.018 | 0.013 | 0.022 | 0.020 | 0.018 | 0.018 | 0.020 | 0.018 | 0.018 | 0.018 |
| 120 | 240_240 | 0.05 | 0.010 | 0.010 | 0.015 | 0.015 | 0.013 | 0.010 | 0.013 | 0.010 | 0.010 | 0.010 |
| 120 | obs_fd02 | 0 | 0.133 | 0.013 | 0.020 | 0.025 | 0.015 | 0.018 | 0.022 | 0.015 | 0.013 | 0.013 |
| 120 | obs_fd02 | 0.01 | 0.135 | 0.007 | 0.018 | 0.025 | 0.020 | 0.018 | 0.015 | 0.015 | 0.015 | 0.015 |
| 120 | obs_fd02 | 0.05 | 0.188 | 0.033 | 0.033 | 0.058 | 0.025 | 0.020 | 0.020 | 0.020 | 0.020 | 0.018 |
| 120 | obs_fd02_min60 | 0 | 0.767 | 0.007 | 0.010 | 0.013 | 0.010 | 0.007 | 0.010 | 0.007 | 0.007 | 0.005 |
| 120 | obs_fd02_min60 | 0.01 | 0.750 | 0.018 | 0.020 | 0.022 | 0.015 | 0.018 | 0.015 | 0.013 | 0.013 | 0.010 |
| 120 | obs_fd02_min60 | 0.05 | 0.698 | 0.010 | 0.022 | 0.028 | 0.022 | 0.020 | 0.020 | 0.018 | 0.020 | 0.020 |
| 120 | obs_fd05 | 0 | 0.625 | 0.025 | 0.018 | 0.020 | 0.013 | 0.010 | 0.007 | 0.005 | 0.005 | 0.003 |
| 120 | obs_fd05 | 0.01 | 0.657 | 0.018 | 0.028 | 0.037 | 0.033 | 0.025 | 0.030 | 0.020 | 0.025 | 0.025 |
| 120 | obs_fd05 | 0.05 | 0.657 | 0.015 | 0.015 | 0.030 | 0.015 | 0.010 | 0.015 | 0.007 | 0.007 | 0.007 |
| 120 | 120_240 | 0 | 1.000 | 0.007 | 0.007 | 0.010 | 0.007 | 0.003 | 0.003 | 0.003 | 0.003 | 0.003 |
| 120 | 120_240 | 0.01 | 1.000 | 0.018 | 0.020 | 0.022 | 0.018 | 0.013 | 0.015 | 0.013 | 0.013 | 0.013 |
| 120 | 120_240 | 0.05 | 0.993 | 0.010 | 0.020 | 0.028 | 0.013 | 0.010 | 0.010 | 0.010 | 0.010 | 0.010 |
| 120 | 240_120 | 0 | 1.000 | 0.015 | 0.022 | 0.020 | 0.007 | 0.007 | 0.007 | 0.005 | 0.005 | 0.005 |
| 120 | 240_120 | 0.01 | 1.000 | 0.015 | 0.010 | 0.022 | 0.007 | 0.007 | 0.007 | 0.005 | 0.005 | 0.005 |
| 120 | 240_120 | 0.05 | 0.998 | 0.010 | 0.015 | 0.025 | 0.010 | 0.007 | 0.010 | 0.005 | 0.005 | 0.005 |
| 120 | 240_60 | 0 | 1.000 | 0.050 | 0.015 | 0.018 | 0.015 | 0.010 | 0.007 | 0.007 | 0.007 | 0.007 |
| 120 | 240_60 | 0.01 | 1.000 | 0.030 | 0.025 | 0.035 | 0.030 | 0.020 | 0.028 | 0.013 | 0.015 | 0.015 |
| 120 | 240_60 | 0.05 | 1.000 | 0.013 | 0.033 | 0.055 | 0.037 | 0.020 | 0.030 | 0.020 | 0.018 | 0.018 |
| 40 | 240_240 | 0 | 0.010 | 0.010 | 0.022 | 0.015 | 0.013 | 0.015 | 0.013 | 0.013 | 0.013 | 0.013 |
| 40 | 240_240 | 0.01 | 0.015 | 0.013 | 0.015 | 0.013 | 0.013 | 0.015 | 0.015 | 0.015 | 0.013 | 0.010 |
| 40 | 240_240 | 0.05 | 0.005 | 0.013 | 0.018 | 0.018 | 0.013 | 0.015 | 0.010 | 0.013 | 0.013 | 0.010 |
| 40 | obs_fd02 | 0 | 0.003 | 0.033 | 0.020 | 0.022 | 0.022 | 0.022 | 0.022 | 0.020 | 0.020 | 0.010 |
| 40 | obs_fd02 | 0.01 | 0.000 | 0.010 | 0.013 | 0.010 | 0.018 | 0.013 | 0.020 | 0.007 | 0.007 | 0.005 |
| 40 | obs_fd02 | 0.05 | 0.003 | 0.033 | 0.030 | 0.030 | 0.020 | 0.015 | 0.020 | 0.013 | 0.015 | 0.015 |
| 40 | obs_fd02_min60 | 0 | 0.228 | 0.022 | 0.010 | 0.013 | 0.007 | 0.010 | 0.007 | 0.007 | 0.007 | 0.005 |
| 40 | obs_fd02_min60 | 0.01 | 0.198 | 0.015 | 0.033 | 0.025 | 0.018 | 0.018 | 0.020 | 0.015 | 0.013 | 0.013 |
| 40 | obs_fd02_min60 | 0.05 | 0.182 | 0.013 | 0.007 | 0.018 | 0.007 | 0.007 | 0.005 | 0.005 | 0.005 | 0.005 |
| 40 | obs_fd05 | 0 | 0.015 | 0.015 | 0.005 | 0.013 | 0.010 | 0.005 | 0.005 | 0.000 | 0.000 | 0.000 |
| 40 | obs_fd05 | 0.01 | 0.015 | 0.030 | 0.007 | 0.013 | 0.007 | 0.007 | 0.010 | 0.005 | 0.005 | 0.005 |
| 40 | obs_fd05 | 0.05 | 0.033 | 0.022 | 0.045 | 0.060 | 0.052 | 0.040 | 0.050 | 0.040 | 0.040 | 0.028 |
| 40 | 120_240 | 0 | 0.787 | 0.033 | 0.020 | 0.010 | 0.005 | 0.007 | 0.003 | 0.003 | 0.003 | 0.003 |
| 40 | 120_240 | 0.01 | 0.810 | 0.013 | 0.013 | 0.015 | 0.013 | 0.010 | 0.015 | 0.007 | 0.007 | 0.005 |
| 40 | 120_240 | 0.05 | 0.662 | 0.013 | 0.022 | 0.030 | 0.018 | 0.018 | 0.018 | 0.015 | 0.015 | 0.015 |
| 40 | 240_120 | 0 | 0.810 | 0.033 | 0.025 | 0.025 | 0.005 | 0.015 | 0.007 | 0.007 | 0.005 | 0.005 |
| 40 | 240_120 | 0.01 | 0.805 | 0.025 | 0.022 | 0.018 | 0.015 | 0.020 | 0.015 | 0.013 | 0.013 | 0.013 |
| 40 | 240_120 | 0.05 | 0.698 | 0.028 | 0.040 | 0.045 | 0.035 | 0.040 | 0.033 | 0.033 | 0.033 | 0.028 |
| 40 | 240_60 | 0 | 1.000 | 0.110 | 0.033 | 0.022 | 0.022 | 0.022 | 0.020 | 0.013 | 0.013 | 0.013 |
| 40 | 240_60 | 0.01 | 1.000 | 0.075 | 0.033 | 0.033 | 0.022 | 0.030 | 0.028 | 0.015 | 0.015 | 0.015 |
| 40 | 240_60 | 0.05 | 1.000 | 0.018 | 0.018 | 0.058 | 0.033 | 0.015 | 0.020 | 0.015 | 0.013 | 0.013 |

**Table S3c.**
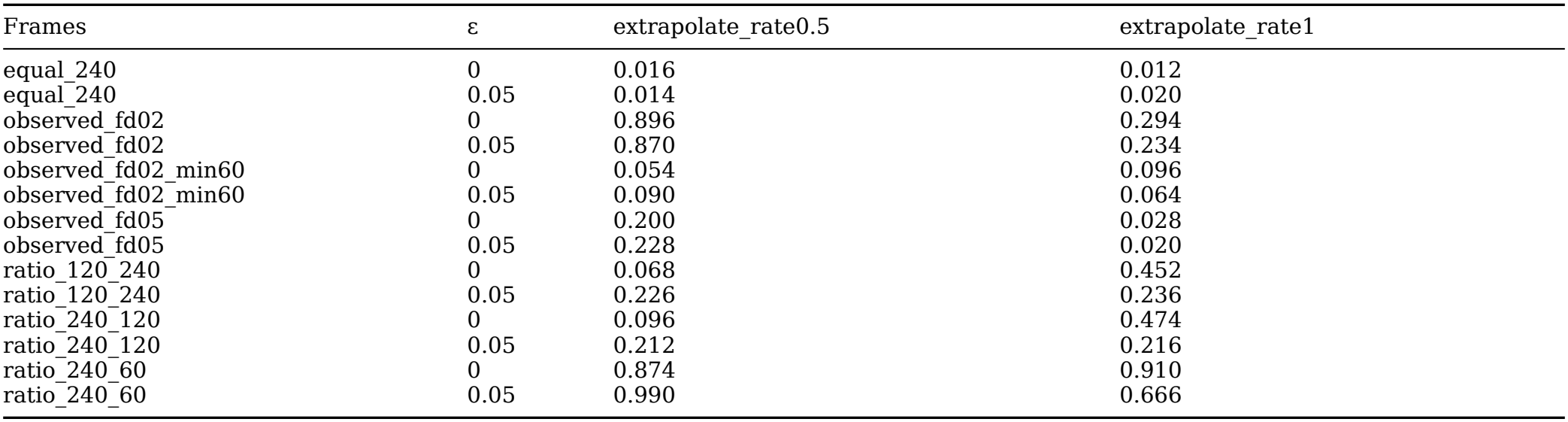
Experiment B: false directional conclusions for H0 after participant-level split-record extrapolation (n = 120, 500 replicates per cell).

**Table S4a.**
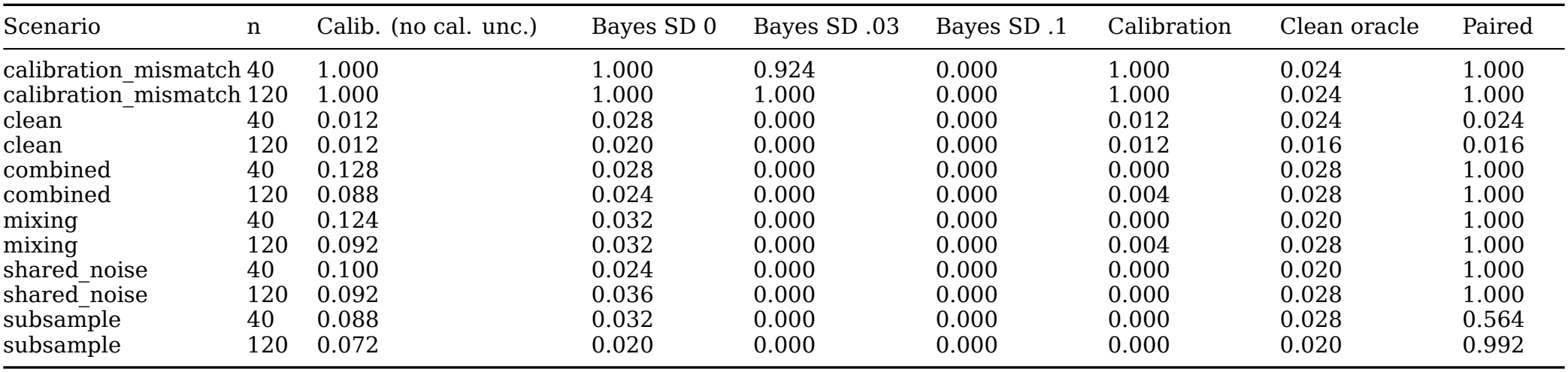
Archived network experiment, no change: maximum false-direction rate over endpoints and effect labels (250 replicates per cell).

| Scenario | n | Calib. (no cal. unc.) | Bayes SD 0 | Bayes SD .03 | Bayes SD .1 | Calibration | Clean oracle | Paired |
|---|---|---|---|---|---|---|---|---|
| calibration_mismatch | 40 | 1.000 | 1.000 | 0.924 | 0.000 | 1.000 | 0.024 | 1.000 |
| calibration_mismatch | 120 | 1.000 | 1.000 | 1.000 | 0.000 | 1.000 | 0.024 | 1.000 |
| clean | 40 | 0.012 | 0.028 | 0.000 | 0.000 | 0.012 | 0.024 | 0.024 |
| clean | 120 | 0.012 | 0.020 | 0.000 | 0.000 | 0.012 | 0.016 | 0.016 |
| combined | 40 | 0.128 | 0.028 | 0.000 | 0.000 | 0.000 | 0.028 | 1.000 |
| combined | 120 | 0.088 | 0.024 | 0.000 | 0.000 | 0.004 | 0.028 | 1.000 |
| mixing | 40 | 0.124 | 0.032 | 0.000 | 0.000 | 0.000 | 0.020 | 1.000 |
| mixing | 120 | 0.092 | 0.032 | 0.000 | 0.000 | 0.004 | 0.028 | 1.000 |
| shared_noise | 40 | 0.100 | 0.024 | 0.000 | 0.000 | 0.000 | 0.020 | 1.000 |
| shared_noise | 120 | 0.092 | 0.036 | 0.000 | 0.000 | 0.000 | 0.028 | 1.000 |
| subsample | 40 | 0.088 | 0.032 | 0.000 | 0.000 | 0.000 | 0.028 | 0.564 |
| subsample | 120 | 0.072 | 0.020 | 0.000 | 0.000 | 0.000 | 0.020 | 0.992 |

**Table S4b.** Archived network experiment, full change, n = 120: coverage of the population change.

| Effect | Endpoint | Method | Mismatch | Clean | Combined | Mixing | Shared noise | Thinning |
|---|---|---|---|---|---|---|---|---|
| integration | H0 | Calibration | 0.012 | 0.000 | 0.980 | 0.000 | 0.700 | 0.000 |
| integration | H0 | Clean oracle | 0.000 | 0.000 | 0.000 | 0.000 | 0.000 | 0.000 |
| integration | H0 | Paired | 0.000 | 0.000 | 0.000 | 0.000 | 0.000 | 0.000 |
| integration | H1 | Calibration | 0.000 | 0.984 | 0.984 | 0.000 | 0.972 | 1.000 |
| integration | H1 | Clean oracle | 0.988 | 0.968 | 0.976 | 0.988 | 0.980 | 0.984 |
| integration | H1 | Paired | 0.000 | 0.968 | 0.136 | 0.000 | 0.000 | 0.212 |
| integration | Mean FC | Calibration | 0.000 | 0.988 | 0.000 | 0.000 | 0.000 | 1.000 |
| integration | Mean FC | Clean oracle | 0.996 | 0.984 | 0.992 | 0.996 | 0.980 | 0.992 |
| integration | Mean FC | Paired | 0.000 | 0.984 | 0.000 | 0.000 | 0.000 | 0.996 |
| integration | Segreg. | Calibration | 1.000 | 0.996 | 0.000 | 0.000 | 0.000 | 1.000 |
| integration | Segreg. | Clean oracle | 0.980 | 0.988 | 0.984 | 0.972 | 0.980 | 0.984 |
| integration | Segreg. | Paired | 0.000 | 0.988 | 0.000 | 0.000 | 0.000 | 0.976 |
| loop | H0 | Calibration | 0.000 | 0.000 | 0.000 | 0.000 | 0.000 | 0.000 |
| loop | H0 | Clean oracle | 0.000 | 0.000 | 0.000 | 0.000 | 0.000 | 0.000 |
| loop | H0 | Paired | 0.000 | 0.000 | 0.000 | 0.000 | 0.000 | 0.000 |
| loop | H1 | Calibration | 1.000 | 0.280 | 0.044 | 0.908 | 0.000 | 0.924 |
| loop | H1 | Clean oracle | 0.180 | 0.220 | 0.252 | 0.252 | 0.236 | 0.208 |
| loop | H1 | Paired | 0.000 | 0.220 | 0.000 | 0.000 | 0.000 | 0.008 |
| loop | Mean FC | Calibration | 0.916 | 0.984 | 1.000 | 0.000 | 0.572 | 1.000 |
| loop | Mean FC | Clean oracle | 0.988 | 0.972 | 0.988 | 0.976 | 0.992 | 0.988 |
| loop | Mean FC | Paired | 0.000 | 0.972 | 0.000 | 0.000 | 0.000 | 0.992 |
| loop | Segreg. | Calibration | 0.000 | 0.992 | 0.000 | 1.000 | 0.000 | 1.000 |
| loop | Segreg. | Clean oracle | 0.988 | 0.984 | 0.980 | 0.988 | 0.984 | 0.996 |
| loop | Segreg. | Paired | 0.000 | 0.984 | 0.000 | 0.000 | 0.004 | 0.992 |
| permutation | H0 | Calibration | 0.000 | 0.996 | 0.000 | 0.000 | 1.000 | 0.996 |
| permutation | H0 | Clean oracle | 0.992 | 0.984 | 0.980 | 0.996 | 0.992 | 0.980 |
| permutation | H0 | Paired | 0.000 | 0.984 | 0.000 | 0.000 | 0.000 | 0.032 |
| permutation | H1 | Calibration | 0.000 | 0.988 | 0.184 | 0.000 | 0.896 | 1.000 |
| permutation | H1 | Clean oracle | 0.992 | 0.988 | 0.984 | 0.980 | 0.984 | 0.968 |
| permutation | H1 | Paired | 0.000 | 0.988 | 0.000 | 0.000 | 0.000 | 0.352 |
| permutation | Mean FC | Calibration | 0.008 | 0.992 | 0.148 | 0.000 | 1.000 | 1.000 |
| permutation | Mean FC | Clean oracle | 0.976 | 0.984 | 0.992 | 0.996 | 0.984 | 0.996 |
| permutation | Mean FC | Paired | 0.000 | 0.984 | 0.000 | 0.000 | 0.000 | 0.996 |
| permutation | Segreg. | Calibration | 0.132 | 0.992 | 0.000 | 0.252 | 0.000 | 1.000 |
| permutation | Segreg. | Clean oracle | 0.976 | 0.988 | 0.976 | 0.980 | 0.988 | 0.984 |
| permutation | Segreg. | Paired | 0.000 | 0.988 | 0.000 | 0.000 | 0.000 | 0.984 |

**Table S5.** Remedy tournament: locked verdicts for H0 (19 methods; 39,600 datasets). Criteria as in Section 2.6 of the main text. Method identifiers (also used in Table S7 and Figures S1–S2): paired_clean, per-participant paired *t* interval; adaptive_plugin and adaptive_jackknife, record-length extrapolation with an adaptive rate and plug-in or jackknife intervals; richardson_2term, two-term Richardson extrapolation; subject_boot_bc, within-record block-bootstrap bias correction; lw_shrinkage, Ledoit–Wolf shrinkage; mp_clipping, Marchenko–Pastur eigenvalue clipping; agg_percentile, agg_fisherz and agg_logeuclid, group-level percentile intervals on the arithmetic, Fisher-*z* and log-Euclidean mean; numdelta_k1, numdelta_k2 and numdelta_k3, numerical delta with κ = 1, *n*^1/6^ and *n*^1/3^; logeuclid_numdelta_k2, its log-Euclidean variant with κ = *n*^1/6^; simex_sqrt and simex_quad, √-noise and quadratic SIMEX; tie_pool, tie pooling; kirchhoff_coarse and kirchhoff_fine, matrix-tree free-energy estimators at coarse and fine temperature.

| Method | C1 | C2 | C3 | C4 | Heterog. | Pass |
|---|---|---|---|---|---|---|
| paired_clean | 0.000 | 1.000 | 0.000 | 1.00 | 0.000 | no |
| adaptive_plugin | 0.385 | 0.860 | 0.000 | 1.25 | 0.000 | no |
| adaptive_jackknife | 0.895 | 0.373 | 0.027 | 2.86 | 0.005 | no |
| richardson_2term | 0.110 | 0.130 | 0.000 | 2.52 | 0.000 | no |
| lw_shrinkage | 0.000 | 1.000 | 0.000 | 1.04 | 0.000 | no |
| mp_clipping | 0.000 | 1.000 | 0.000 | 1.11 | 0.000 | no |
| subject_boot_bc | 0.000 | 1.000 | 0.000 | 1.09 | 0.000 | no |
| agg_percentile | 0.615 | 0.073 | 0.000 | 1.03 | 0.355 | no |
| numdelta_k1 | 0.930 | 0.037 | 0.087 | 1.03 | 0.915 | no |
| numdelta_k2 | 0.950 | 0.060 | 0.653 | 1.02 | 0.950 | no |
| numdelta_k3 | 0.935 | 0.090 | 0.680 | 1.00 | 0.950 | no |
| agg_fisherz | 0.615 | 0.247 | 0.000 | 1.03 | 0.355 | no |
| agg_logeuclid | 0.445 | 1.000 | 0.000 | 1.04 | 0.320 | no |
| logeuclid_numdelta_k2 | 0.930 | 0.727 | 0.000 | 1.02 | 0.895 | no |
| simex_sqrt | 0.950 | 0.050 | 0.833 | 1.13 | 0.965 | no |
| simex_quad | 0.965 | 0.030 | 0.320 | 1.11 | 0.930 | no |
| tie_pool | 0.025 | 0.410 | 0.000 | 1.93 | 0.035 | no |
| kirchhoff_coarse | 0.000 | 0.030 | 0.000 | 0.97 | 0.000 | no |
| kirchhoff_fine | 0.140 | 0.033 | 0.000 | 1.00 | 0.275 | no |

**Table S6.** Experiment D: absolute versus endpoint-scaled Bayesian bias SDs, clean input, full change, n = 120 (exact archived replay). Coverage: proportion of intervals containing the true change; rejection: proportion excluding zero. Methods: Abs .03 and Abs .10, bias SD 0.03 and 0.10 on the absolute scale; 0.1, 0.3 and 1 s_f, bias SD as a multiple of the endpoint scale s_f (H0 0.019, H1 0.0035, mean FC 0.020, segregation 0.031); Paired, the per-participant paired interval.

| Measure | Method | Integration: H0 | Integration: H1 | Integration: Mean FC | Integration: Segreg. | Loop: H0 | Loop: H1 | Loop: Mean FC | Loop: Segreg. |
|---|---|---|---|---|---|---|---|---|---|
| Coverage | Abs .03 | 1.000 | 1.000 | 1.000 | 1.000 | 1.000 | 1.000 | 1.000 | 1.000 |
| Coverage | Abs .10 | 1.000 | 1.000 | 1.000 | 1.000 | 1.000 | 1.000 | 1.000 | 1.000 |
| Coverage | 0.1 s_f | 0.000 | 0.992 | 0.996 | 1.000 | 0.000 | 0.280 | 0.996 | 1.000 |
| Coverage | 0.3 s_f | 0.000 | 1.000 | 1.000 | 1.000 | 0.000 | 0.888 | 1.000 | 1.000 |
| Coverage | 1 s_f | 1.000 | 1.000 | 1.000 | 1.000 | 0.996 | 1.000 | 1.000 | 1.000 |
| Coverage | Paired | 0.000 | 0.968 | 0.984 | 0.988 | 0.000 | 0.220 | 0.972 | 0.984 |
| Rejection | Abs .03 | 0.004 | 0.000 | 1.000 | 1.000 | 0.000 | 0.000 | 0.848 | 1.000 |
| Rejection | Abs .10 | 0.000 | 0.000 | 0.000 | 1.000 | 0.000 | 0.000 | 0.000 | 0.000 |
| Rejection | 0.1 s_f | 1.000 | 0.008 | 1.000 | 1.000 | 1.000 | 1.000 | 1.000 | 1.000 |
| Rejection | 0.3 s_f | 1.000 | 0.000 | 1.000 | 1.000 | 1.000 | 1.000 | 1.000 | 1.000 |
| Rejection | 1 s_f | 1.000 | 0.000 | 1.000 | 1.000 | 0.000 | 1.000 | 1.000 | 1.000 |
| Rejection | Paired | 1.000 | 0.032 | 1.000 | 1.000 | 1.000 | 1.000 | 1.000 | 1.000 |

**Table S7.**
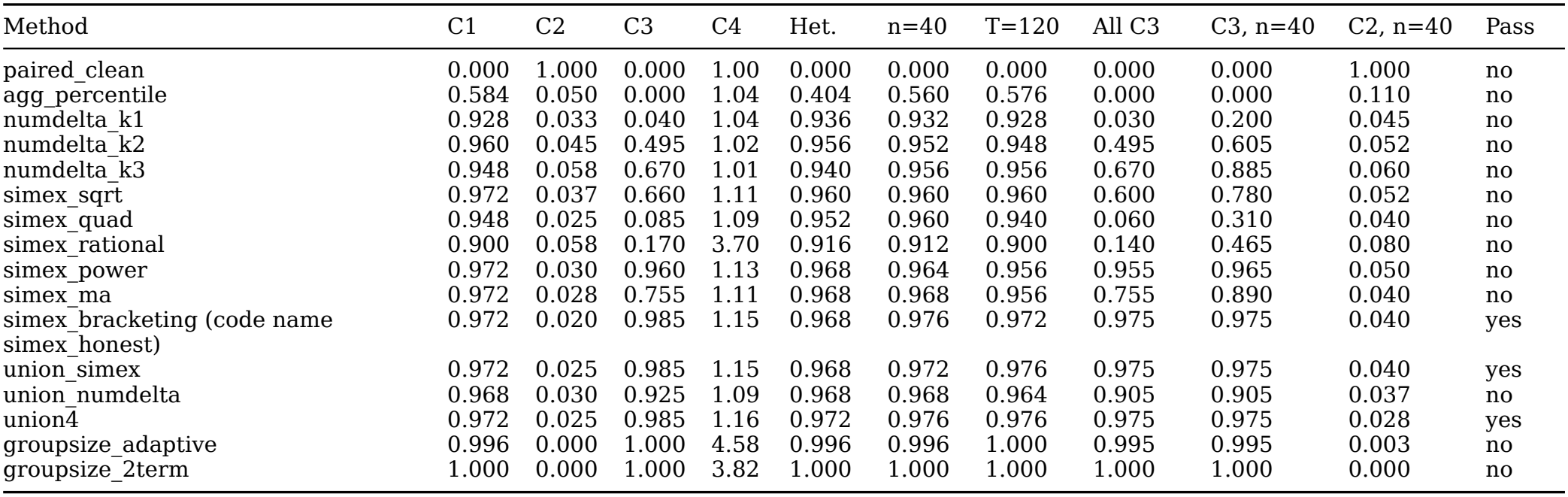
Confirmatory run: complete locked and secondary results for H0. Method identifiers as in Table S5; in addition, simex_rational, simex_power and simex_ma are the rational, power-law and AIC-averaged SIMEX extrapolants, simex_bracketing is the bracketing interval, union_simex and union4 are the locked union rules U2 and U4, union_numdelta is the union of the numerical-delta intervals, and groupsize_adaptive and groupsize_2term are the adaptive and two-term group-size Richardson estimators.

| Method | C1 | C2 | C3 | C4 | Het. | n=40 | T=120 | All C3 | C3, n=40 | C2, n=40 | Pass |
|---|---|---|---|---|---|---|---|---|---|---|---|
| paired_clean | 0.000 | 1.000 | 0.000 | 1.00 | 0.000 | 0.000 | 0.000 | 0.000 | 0.000 | 1.000 | no |
| agg_percentile | 0.584 | 0.050 | 0.000 | 1.04 | 0.404 | 0.560 | 0.576 | 0.000 | 0.000 | 0.110 | no |
| numdelta_k1 | 0.928 | 0.033 | 0.040 | 1.04 | 0.936 | 0.932 | 0.928 | 0.030 | 0.200 | 0.045 | no |
| numdelta_k2 | 0.960 | 0.045 | 0.495 | 1.02 | 0.956 | 0.952 | 0.948 | 0.495 | 0.605 | 0.052 | no |
| numdelta_k3 | 0.948 | 0.058 | 0.670 | 1.01 | 0.940 | 0.956 | 0.956 | 0.670 | 0.885 | 0.060 | no |
| simex_sqrt | 0.972 | 0.037 | 0.660 | 1.11 | 0.960 | 0.960 | 0.960 | 0.600 | 0.780 | 0.052 | no |
| simex_quad | 0.948 | 0.025 | 0.085 | 1.09 | 0.952 | 0.960 | 0.940 | 0.060 | 0.310 | 0.040 | no |
| simex_rational | 0.900 | 0.058 | 0.170 | 3.70 | 0.916 | 0.912 | 0.900 | 0.140 | 0.465 | 0.080 | no |
| simex_power | 0.972 | 0.030 | 0.960 | 1.13 | 0.968 | 0.964 | 0.956 | 0.955 | 0.965 | 0.050 | no |
| simex_ma | 0.972 | 0.028 | 0.755 | 1.11 | 0.968 | 0.968 | 0.956 | 0.755 | 0.890 | 0.040 | no |
| simex_bracketing (code name simex_honest) | 0.972 | 0.020 | 0.985 | 1.15 | 0.968 | 0.976 | 0.972 | 0.975 | 0.975 | 0.040 | yes |
| union_simex | 0.972 | 0.025 | 0.985 | 1.15 | 0.968 | 0.972 | 0.976 | 0.975 | 0.975 | 0.040 | yes |
| union_numdelta | 0.968 | 0.030 | 0.925 | 1.09 | 0.968 | 0.968 | 0.964 | 0.905 | 0.905 | 0.037 | no |
| union4 | 0.972 | 0.025 | 0.985 | 1.16 | 0.972 | 0.976 | 0.976 | 0.975 | 0.975 | 0.028 | yes |
| groupsize_adaptive | 0.996 | 0.000 | 1.000 | 4.58 | 0.996 | 0.996 | 1.000 | 0.995 | 0.995 | 0.003 | no |
| groupsize_2term | 1.000 | 0.000 | 1.000 | 3.82 | 1.000 | 1.000 | 1.000 | 1.000 | 1.000 | 0.000 | no |

**Table S8.**
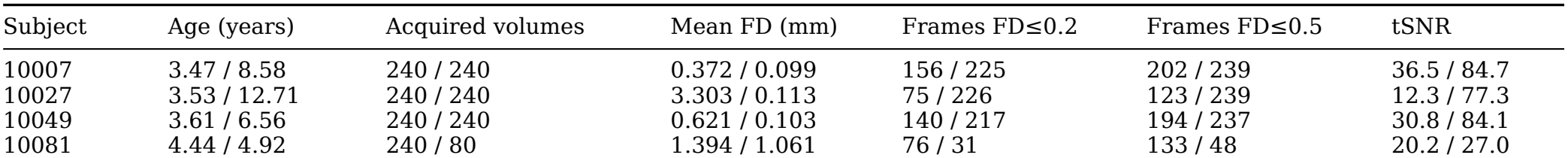
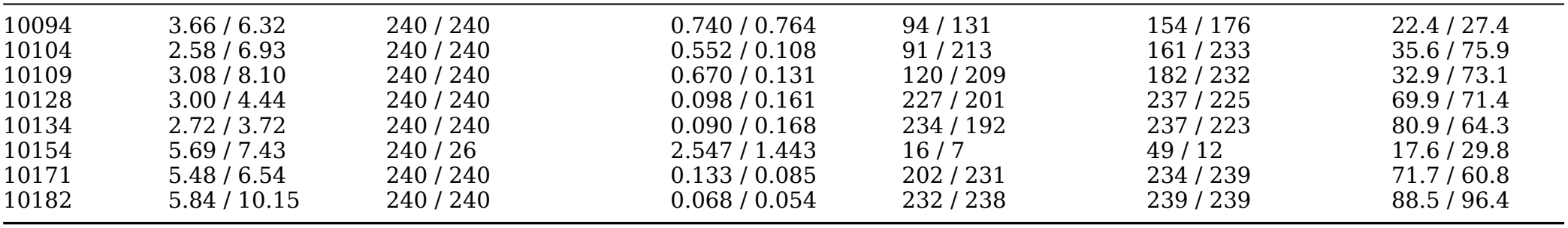
Public Calgary scans (earlier-age / later-age visit). Retention excludes undefined FD values and precedes any further processing. One later visit carried a public metadata flag “Gifted”, which is not treated as a diagnosis.

**Table S9a.** Experiment F (HCP group connectivity, p = 100, n = 120, 120 replicates per cell): false directional conclusions.

| Cell | Paired | Group pct | ND κ=1 | ND κ=n^1/3 | SX √ | SX quad | SX power | SX bracketing | Union SX | Union 4 |
|---|---|---|---|---|---|---|---|---|---|---|
| Null, equal 240 | 0.025 | 0.025 | 0.025 | 0.025 | 0.033 | 0.033 | 0.033 | 0.033 | 0.033 | 0.025 |
| Null, Calgary, scattered | 0.883 | 0.025 | 0.033 | 0.050 | 0.050 | 0.033 | 0.050 | 0.033 | 0.033 | 0.025 |
| Null, Calgary, contiguous | 0.800 | 0.008 | 0.033 | 0.100 | 0.058 | 0.042 | 0.058 | 0.042 | 0.042 | 0.017 |
| Null, 240/120, contiguous | 0.992 | 0.033 | 0.033 | 0.042 | 0.058 | 0.058 | 0.058 | 0.050 | 0.058 | 0.033 |
| Segregation, T=240 | 0.000 | 0.000 | 0.000 | 0.000 | 0.000 | 0.000 | 0.000 | 0.000 | 0.000 | 0.000 |
| Segregation, T=960 | 0.000 | 0.000 | 0.000 | 0.000 | 0.000 | 0.000 | 0.000 | 0.000 | 0.000 | 0.000 |
| Integration, T=240 | 0.000 | 0.000 | 0.000 | 0.000 | 0.000 | 0.000 | 0.000 | 0.000 | 0.000 | 0.000 |
| Integration, T=960 | 0.000 | 0.000 | 0.000 | 0.000 | 0.000 | 0.000 | 0.000 | 0.000 | 0.000 | 0.000 |

**Table S9b.**
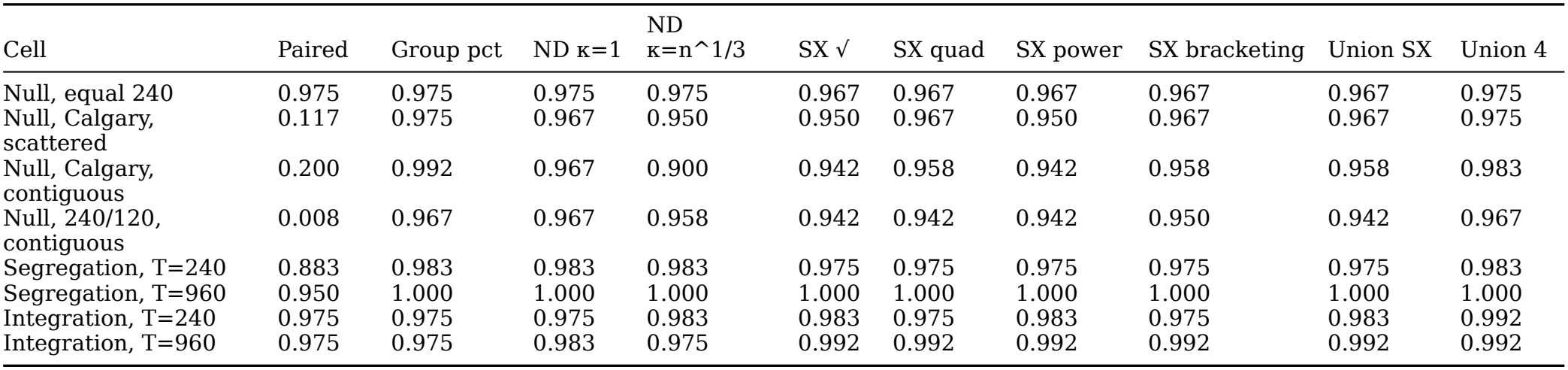
Experiment F: coverage of the population change.

**Table S9c.** Experiment F: median interval width.

| Cell | Paired | Group pct | ND κ=1 | ND κ=n^1/3 | SX √ | SX quad | SX power | SX bracketing | Union SX | Union 4 |
|---|---|---|---|---|---|---|---|---|---|---|
| Null, equal 240 | 0.0084 | 0.0083 | 0.0083 | 0.0083 | 0.0086 | 0.0084 | 0.0086 | 0.0086 | 0.0086 | 0.0089 |
| Null, Calgary, scattered | 0.0238 | 0.0131 | 0.0131 | 0.0133 | 0.0136 | 0.0132 | 0.0135 | 0.0139 | 0.0139 | 0.0146 |
| Null, Calgary, contiguous | 0.0244 | 0.0134 | 0.0134 | 0.0137 | 0.0139 | 0.0136 | 0.0138 | 0.0143 | 0.0143 | 0.0150 |
| Null, 240/120, contiguous | 0.0107 | 0.0108 | 0.0108 | 0.0110 | 0.0110 | 0.0109 | 0.0110 | 0.0111 | 0.0112 | 0.0118 |
| Segregation, T=240 | 0.0082 | 0.0082 | 0.0082 | 0.0083 | 0.0086 | 0.0085 | 0.0086 | 0.0086 | 0.0086 | 0.0088 |
| Segregation, T=960 | 0.0042 | 0.0041 | 0.0041 | 0.0041 | 0.0041 | 0.0041 | 0.0041 | 0.0041 | 0.0041 | 0.0044 |
| Integration, T=240 | 0.0086 | 0.0085 | 0.0085 | 0.0086 | 0.0088 | 0.0087 | 0.0088 | 0.0089 | 0.0089 | 0.0091 |
| Integration, T=960 | 0.0043 | 0.0043 | 0.0043 | 0.0043 | 0.0044 | 0.0043 | 0.0044 | 0.0044 | 0.0044 | 0.0046 |

**Table S10.**
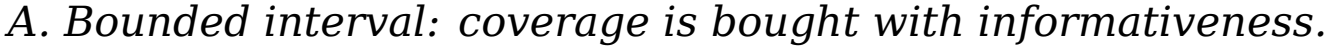
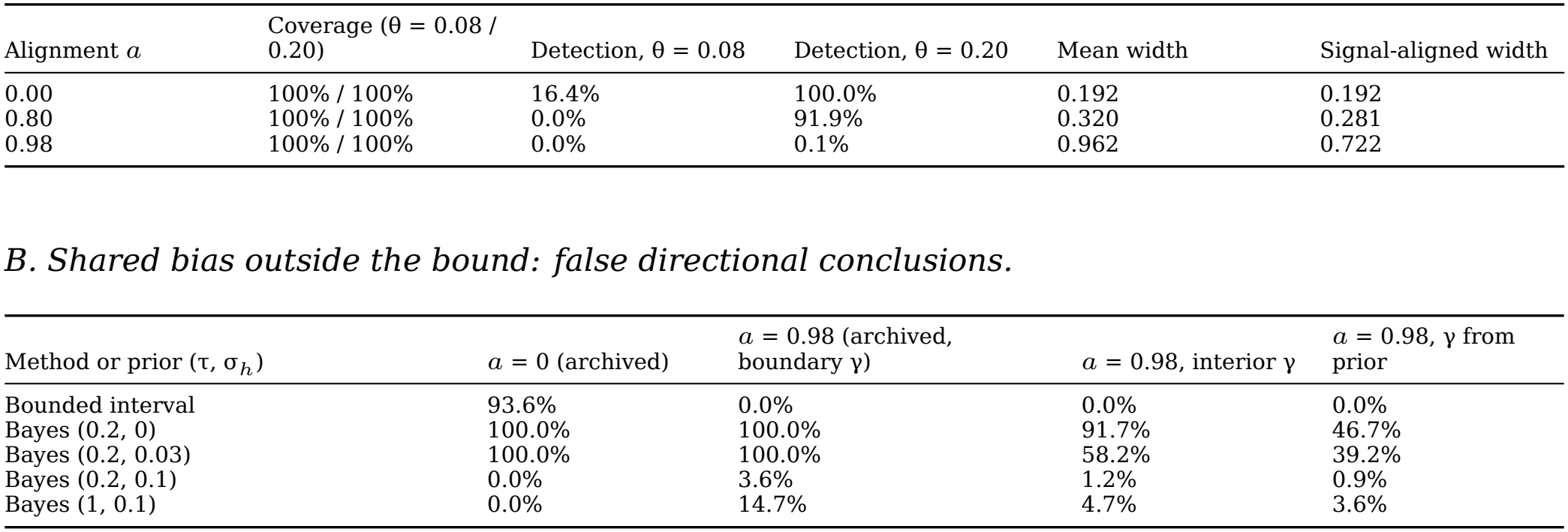
Feature model (*n* = 240, *m* = 160; 1,000 replicates per cell). Panel A: stable calibration. Panel B: false directional conclusions with shared bias *h* = 0.12 outside the bound and θ = 0. Archived values have γ on the prior boundary; experiment C values use interior or prior-drawn γ with fresh seeds.

| *A. Bounded interval: coverage is bought with informativeness.* |  |  |  |  |  |
| Alignment *a* | Coverage (θ = 0.08 / 0.20) | Detection, θ = 0.08 | Detection, θ = 0.20 | Mean width | Signal-aligned width |
|---|---|---|---|---|---|
| 0.00 | 100% / 100% | 16.4% | 100.0% | 0.192 | 0.192 |
| 0.80 | 100% / 100% | 0.0% | 91.9% | 0.320 | 0.281 |
| 0.98 | 100% / 100% | 0.0% | 0.1% | 0.962 | 0.722 |
| *B. Shared bias outside the bound: false directional conclusions.* |  |  |  |  |  |
| Method or prior (τ, σ<sub>*h*</sub>) | *a* = 0 (archived) | *a* = 0.98 (archived, boundary γ) | *a* = 0.98, interior γ | *a* = 0.98, γ from prior |  |
| Bounded interval | 93.6% | 0.0% | 0.0% | 0.0% |  |
| Bayes (0.2, 0) | 100.0% | 100.0% | 91.7% | 46.7% |  |
| Bayes (0.2, 0.03) | 100.0% | 100.0% | 58.2% | 39.2% |  |
| Bayes (0.2, 0.1) | 0.0% | 3.6% | 1.2% | 0.9% |  |
| Bayes (1, 0.1) | 0.0% | 14.7% | 4.7% | 3.6% |  |

**Table S11a.** Experiment H: power-law SIMEX exponent constrained to [1, 2] (con.) or unconstrained over [0.25, 4] (unc.); n = 120, T = 240. “At 1” and “At 2” are the proportions of constrained fits on each limit; “<1” and “>2” the proportions of unconstrained fits outside [1, 2]. RMSE is for the ΔH0 estimate.

| p | Effect | ε | Reps | Con. median γ̂ | At 1 | At 2 | Unc. median γ̂ (IQR) | Unc. <1 | Unc. >2 | RMSE con. | RMSE unc. |
|---|---|---|---|---|---|---|---|---|---|---|---|
| 12 | integration | 0 | 150 | 1.00 | 0.56 | 0.23 | 0.85 (0.31–1.89) | 0.56 | 0.23 | 0.0029 | 0.0082 |
| 12 | integration | 0.02 | 150 | 1.68 | 0.39 | 0.45 | 1.71 (0.45–3.36) | 0.38 | 0.45 | 0.0033 | 0.0049 |
| 12 | integration | 0.05 | 150 | 1.17 | 0.45 | 0.29 | 1.17 (0.38–2.26) | 0.45 | 0.29 | 0.0033 | 0.0055 |
| 12 | integration | 0.08 | 150 | 1.00 | 0.74 | 0.17 | 0.25 (0.25–1.12) | 0.73 | 0.17 | 0.0032 | 0.0042 |
| 12 | loop | 0 | 150 | 1.00 | 0.55 | 0.02 | 0.95 (0.74–1.17) | 0.54 | 0.02 | 0.0023 | 0.0045 |
| 12 | loop | 0.02 | 150 | 1.45 | 0.19 | 0.29 | 1.45 (1.07–2.15) | 0.19 | 0.29 | 0.0025 | 0.0036 |
| 12 | loop | 0.05 | 150 | 2.00 | 0.20 | 0.51 | 2.02 (1.20–3.51) | 0.20 | 0.51 | 0.0026 | 0.0036 |
| 12 | loop | 0.08 | 150 | 1.07 | 0.49 | 0.33 | 1.08 (0.25–2.56) | 0.48 | 0.33 | 0.0023 | 0.0033 |
| 48 | loop | 0 | 100 | 1.01 | 0.47 | 0.00 | 1.01 (0.95–1.11) | 0.42 | 0.00 | 0.0020 | 0.0023 |
| 48 | loop | 0.01 | 100 | 1.31 | 0.04 | 0.00 | 1.31 (1.20–1.43) | 0.04 | 0.00 | 0.0019 | 0.0020 |
| 48 | loop | 0.02 | 100 | 1.51 | 0.00 | 0.02 | 1.51 (1.42–1.64) | 0.00 | 0.02 | 0.0015 | 0.0015 |

**Table S11b.** Confirmatory run: frequency with which the constrained power-law exponent fell on a limit, pooled over record lengths, participant numbers and heterogeneity within each structure.

| p | Effect | ε | Fits | Median γ̂ | At 1 | At 2 |
|---|---|---|---|---|---|---|
| 12 | integration | 0 | 3000 | 1.04 | 0.49 | 0.19 |
| 12 | integration | 0.005 | 3000 | 1.19 | 0.42 | 0.25 |
| 12 | integration | 0.01 | 3000 | 1.17 | 0.43 | 0.24 |
| 12 | integration | 0.02 | 3000 | 1.56 | 0.36 | 0.41 |
| 12 | integration | 0.05 | 3000 | 1.29 | 0.41 | 0.32 |
| 12 | integration | 0.08 | 3000 | 1.00 | 0.55 | 0.33 |
| 12 | loop | 0 | 3000 | 1.02 | 0.49 | 0.04 |
| 12 | loop | 0.005 | 3000 | 1.12 | 0.41 | 0.08 |
| 12 | loop | 0.01 | 3000 | 1.39 | 0.25 | 0.20 |
| 12 | loop | 0.02 | 3000 | 1.40 | 0.25 | 0.22 |
| 12 | loop | 0.05 | 3000 | 1.67 | 0.25 | 0.41 |
| 12 | loop | 0.08 | 3000 | 1.42 | 0.40 | 0.39 |
| 12 | permutation | 0 | 3000 | 1.00 | 0.81 | 0.14 |
| 12 | permutation | 0.005 | 3000 | 1.00 | 0.79 | 0.15 |
| 12 | permutation | 0.01 | 3000 | 1.00 | 0.77 | 0.16 |
| 12 | permutation | 0.02 | 3000 | 1.00 | 0.78 | 0.16 |
| 12 | permutation | 0.05 | 3000 | 1.00 | 0.77 | 0.16 |
| 12 | permutation | 0.08 | 3000 | 1.00 | 0.78 | 0.15 |
| 48 | integration | 0 | 400 | 1.08 | 0.46 | 0.12 |
| 48 | integration | 0.005 | 400 | 1.00 | 0.51 | 0.12 |
| 48 | integration | 0.01 | 400 | 1.02 | 0.49 | 0.10 |
| 48 | integration | 0.02 | 400 | 1.00 | 0.52 | 0.07 |
| 48 | loop | 0 | 400 | 1.02 | 0.45 | 0.00 |
| 48 | loop | 0.005 | 400 | 1.25 | 0.09 | 0.00 |
| 48 | loop | 0.01 | 400 | 1.36 | 0.01 | 0.01 |
| 48 | loop | 0.02 | 400 | 1.54 | 0.01 | 0.07 |
| 96 | integration | 0 | 800 | 1.04 | 0.47 | 0.12 |
| 96 | integration | 0.005 | 800 | 1.11 | 0.44 | 0.12 |
| 96 | integration | 0.01 | 800 | 1.00 | 0.51 | 0.08 |
| 96 | integration | 0.02 | 800 | 1.00 | 0.54 | 0.06 |
| 96 | loop | 0 | 800 | 1.03 | 0.39 | 0.00 |
| 96 | loop | 0.005 | 800 | 1.16 | 0.06 | 0.00 |
| 96 | loop | 0.01 | 800 | 1.25 | 0.01 | 0.00 |
| 96 | loop | 0.02 | 800 | 1.36 | 0.00 | 0.00 |
| 192 | integration | 0 | 400 | 1.06 | 0.46 | 0.10 |
| 192 | integration | 0.005 | 400 | 1.04 | 0.46 | 0.09 |
| 192 | integration | 0.01 | 400 | 1.00 | 0.55 | 0.07 |
| 192 | integration | 0.02 | 400 | 1.00 | 0.63 | 0.03 |
| 192 | loop | 0 | 400 | 1.03 | 0.34 | 0.00 |
| 192 | loop | 0.005 | 400 | 1.17 | 0.01 | 0.00 |
| 192 | loop | 0.01 | 400 | 1.23 | 0.00 | 0.00 |
| 192 | loop | 0.02 | 400 | 1.31 | 0.00 | 0.00 |

**Table S12a.** Experiment G (no change; frames T0/T1): false directional conclusions. Raw: participant correlation matrices; JK: split-record jackknife matrices. Pct: uncorrected percentile; U2, U4: locked SIMEX unions (protocol labels H1, H2); brk: bracketing interval.

| Structure | Frames | n | Paired | Raw pct | Raw U2 | Raw U4 | Raw brk | JK pct | JK U2 | JK U4 | JK brk |
|---|---|---|---|---|---|---|---|---|---|---|---|
| Block | 60/60 | 40 | 0.010 | 0.015 | 0.010 | 0.005 | 0.010 | 0.015 | 0.015 | 0.015 | 0.010 |
| Block | 60/60 | 120 | 0.015 | 0.010 | 0.010 | 0.010 | 0.010 | 0.015 | 0.015 | 0.015 | 0.015 |
| Block | 60/60 | 400 | 0.010 | 0.005 | 0.000 | 0.000 | 0.000 | 0.000 | 0.000 | 0.000 | 0.000 |
| Block | 60/60 | 1000 | 0.010 | 0.005 | 0.010 | 0.010 | 0.010 | 0.005 | 0.005 | 0.005 | 0.005 |
| Block | 240/60 | 40 | 1.000 | 0.130 | 0.010 | 0.005 | 0.015 | 0.220 | 0.020 | 0.020 | 0.025 |
| Block | 240/60 | 120 | 1.000 | 0.060 | 0.010 | 0.010 | 0.005 | 0.175 | 0.000 | 0.000 | 0.000 |
| Block | 240/60 | 400 | 1.000 | 0.015 | 0.020 | 0.020 | 0.020 | 0.160 | 0.010 | 0.005 | 0.010 |
| Block | 240/60 | 1000 | 1.000 | 0.000 | 0.045 | 0.035 | 0.035 | 0.190 | 0.005 | 0.000 | 0.005 |
| HCP | 60/60 | 120 | 0.013 | 0.013 | 0.013 | 0.013 | 0.013 | 0.013 | 0.013 | 0.013 | 0.013 |
| HCP | 60/60 | 400 | 0.000 | 0.013 | 0.000 | 0.000 | 0.000 | 0.013 | 0.000 | 0.000 | 0.000 |
| HCP | 240/60 | 120 | 1.000 | 0.050 | 0.100 | 0.087 | 0.087 | 0.037 | 0.013 | 0.013 | 0.013 |
| HCP | 240/60 | 400 | 1.000 | 0.375 | 0.412 | 0.388 | 0.412 | 0.025 | 0.013 | 0.000 | 0.013 |

**Table S12b.**
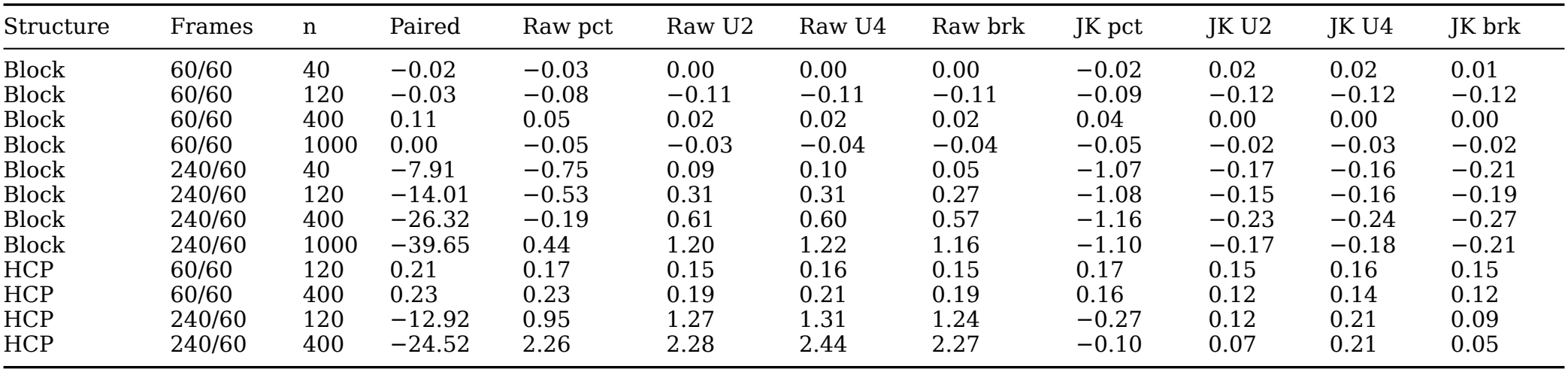
Experiment G: mean estimate divided by the SD of the estimate across replicates (the truth is 0).

| Structure | Frames | n | Paired | Raw pct | Raw U2 | Raw U4 | Raw brk | JK pct | JK U2 | JK U4 | JK brk |
|---|---|---|---|---|---|---|---|---|---|---|---|
| Block | 60/60 | 40 | −0.02 | −0.03 | 0.00 | 0.00 | 0.00 | −0.02 | 0.02 | 0.02 | 0.01 |
| Block | 60/60 | 120 | −0.03 | −0.08 | −0.11 | −0.11 | −0.11 | −0.09 | −0.12 | −0.12 | −0.12 |
| Block | 60/60 | 400 | 0.11 | 0.05 | 0.02 | 0.02 | 0.02 | 0.04 | 0.00 | 0.00 | 0.00 |
| Block | 60/60 | 1000 | 0.00 | −0.05 | −0.03 | −0.04 | −0.04 | −0.05 | −0.02 | −0.03 | −0.02 |
| Block | 240/60 | 40 | −7.91 | −0.75 | 0.09 | 0.10 | 0.05 | −1.07 | −0.17 | −0.16 | −0.21 |
| Block | 240/60 | 120 | −14.01 | −0.53 | 0.31 | 0.31 | 0.27 | −1.08 | −0.15 | −0.16 | −0.19 |
| Block | 240/60 | 400 | −26.32 | −0.19 | 0.61 | 0.60 | 0.57 | −1.16 | −0.23 | −0.24 | −0.27 |
| Block | 240/60 | 1000 | −39.65 | 0.44 | 1.20 | 1.22 | 1.16 | −1.10 | −0.17 | −0.18 | −0.21 |
| HCP | 60/60 | 120 | 0.21 | 0.17 | 0.15 | 0.16 | 0.15 | 0.17 | 0.15 | 0.16 | 0.15 |
| HCP | 60/60 | 400 | 0.23 | 0.23 | 0.19 | 0.21 | 0.19 | 0.16 | 0.12 | 0.14 | 0.12 |
| HCP | 240/60 | 120 | −12.92 | 0.95 | 1.27 | 1.31 | 1.24 | −0.27 | 0.12 | 0.21 | 0.09 |
| HCP | 240/60 | 400 | −24.52 | 2.26 | 2.28 | 2.44 | 2.27 | −0.10 | 0.07 | 0.21 | 0.05 |

**Table S12c.** Experiment G: mean interval width.

| Structure | Frames | n | Paired | Raw pct | Raw U2 | Raw U4 | Raw brk | JK pct | JK U2 | JK U4 | JK brk |
|---|---|---|---|---|---|---|---|---|---|---|---|
| Block | 60/60 | 40 | 0.0362 | 0.0372 | 0.0428 | 0.0431 | 0.0424 | 0.0404 | 0.0465 | 0.0470 | 0.0461 |
| Block | 60/60 | 120 | 0.0207 | 0.0220 | 0.0250 | 0.0253 | 0.0248 | 0.0240 | 0.0273 | 0.0276 | 0.0271 |
| Block | 60/60 | 400 | 0.0112 | 0.0122 | 0.0139 | 0.0140 | 0.0138 | 0.0133 | 0.0151 | 0.0153 | 0.0150 |
| Block | 60/60 | 1000 | 0.0071 | 0.0078 | 0.0088 | 0.0089 | 0.0087 | 0.0084 | 0.0096 | 0.0097 | 0.0095 |
| Block | 240/60 | 40 | 0.0317 | 0.0322 | 0.0397 | 0.0400 | 0.0396 | 0.0345 | 0.0429 | 0.0432 | 0.0428 |
| Block | 240/60 | 120 | 0.0179 | 0.0189 | 0.0231 | 0.0233 | 0.0231 | 0.0203 | 0.0251 | 0.0253 | 0.0251 |
| Block | 240/60 | 400 | 0.0097 | 0.0104 | 0.0128 | 0.0129 | 0.0128 | 0.0112 | 0.0138 | 0.0140 | 0.0138 |
| Block | 240/60 | 1000 | 0.0061 | 0.0066 | 0.0080 | 0.0081 | 0.0080 | 0.0071 | 0.0087 | 0.0088 | 0.0087 |
| HCP | 60/60 | 120 | 0.0158 | 0.0164 | 0.0173 | 0.0181 | 0.0172 | 0.0178 | 0.0187 | 0.0197 | 0.0187 |
| HCP | 60/60 | 400 | 0.0087 | 0.0092 | 0.0096 | 0.0101 | 0.0096 | 0.0100 | 0.0104 | 0.0109 | 0.0104 |
| HCP | 240/60 | 120 | 0.0140 | 0.0145 | 0.0160 | 0.0170 | 0.0160 | 0.0155 | 0.0173 | 0.0184 | 0.0173 |
| HCP | 240/60 | 400 | 0.0076 | 0.0080 | 0.0086 | 0.0092 | 0.0086 | 0.0086 | 0.0093 | 0.0101 | 0.0093 |

**Table S12d.** Decomposition: correlation-estimation bias 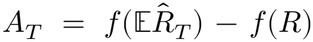 of the H0 summary, computed from Monte Carlo means of participant matrices (block: 20,000 records, symmetrised over tie classes; HCP: 12,000 records). The last row of each structure is the implied group-level null contrast for 240/60 frames. Mean |E r − ρ| is the mean absolute bias of the off-diagonal correlations; at T = 240 the block values are at the Monte Carlo noise floor (about 0.0002).

| Structure | T | Mean | E r − ρ | , raw | Mean |
|---|---|---|---|---|---|
| Block, p = 12 | 60 | 0.00121 | 0.00024 | 0.00259 | 0.00005 |
| Block, p = 12 | 240 | 0.00020 | 0.00020 | 0.00047 | −0.00019 |
| Block, p = 12 | 60 − 240 |  |  | 0.00212 | 0.00024 |
| HCP, p = 100 | 60 | 0.00260 | 0.00110 | 0.00485 | −0.00035 |
| HCP, p = 100 | 240 | 0.00077 | 0.00046 | 0.00121 | −0.00003 |
| HCP, p = 100 | 60 − 240 |  |  | 0.00364 | −0.00032 |

**Table S13.** Experiment J: robustness to autocorrelation and innovation distribution (loop contrast, p = 12, n = 120, T = 240; 250 replicates per cell; nominal coverage 0.9875). φ = 0.4 with Gaussian innovations is the generator used elsewhere. Paired: per-participant paired interval; bias/SD is the paired bias divided by the per-participant SD. Pct: uncorrected group-level percentile interval; U2, U4: SIMEX unions; Brk: bracketing interval.

| ε | φ | Innovations | Paired bias | Bias/SD | Paired cov. | Pct cov. | U2 cov. | U4 cov. | Brk cov. | U2 bias | U2 width | Mean γ̂ |
|---|---|---|---|---|---|---|---|---|---|---|---|---|
| 0 | 0 | Gaussian | 0.0315 | 1.60 | 0.000 | 0.620 | 1.000 | 1.000 | 1.000 | 0.0005 | 0.0114 | 1.19 |
| 0 | 0 | Student t5 | 0.0330 | 1.56 | 0.000 | 0.540 | 0.988 | 0.988 | 0.988 | 0.0012 | 0.0122 | 1.19 |
| 0 | 0.4 | Gaussian | 0.0370 | 1.61 | 0.000 | 0.560 | 0.992 | 0.992 | 0.988 | 0.0011 | 0.0133 | 1.23 |
| 0 | 0.4 | Student t5 | 0.0381 | 1.58 | 0.000 | 0.552 | 0.992 | 0.992 | 0.988 | 0.0015 | 0.0139 | 1.23 |
| 0 | 0.7 | Gaussian | 0.0496 | 1.55 | 0.000 | 0.596 | 0.996 | 0.996 | 0.996 | 0.0014 | 0.0188 | 1.23 |
| 0 | 0.7 | Student t5 | 0.0504 | 1.52 | 0.000 | 0.584 | 0.992 | 0.992 | 0.992 | 0.0016 | 0.0196 | 1.22 |
| 0.05 | 0 | Gaussian | 0.0174 | 0.88 | 0.000 | 0.996 | 0.988 | 0.988 | 0.992 | −0.0003 | 0.0103 | 1.57 |
| 0.05 | 0 | Student t5 | 0.0183 | 0.87 | 0.000 | 0.972 | 0.976 | 0.984 | 0.976 | −0.0001 | 0.0109 | 1.59 |
| 0.05 | 0.4 | Gaussian | 0.0216 | 0.94 | 0.000 | 0.988 | 0.988 | 0.988 | 0.988 | −0.0003 | 0.0121 | 1.58 |
| 0.05 | 0.4 | Student t5 | 0.0227 | 0.94 | 0.000 | 0.980 | 0.980 | 0.988 | 0.980 | 0.0001 | 0.0129 | 1.59 |
| 0.05 | 0.7 | Gaussian | 0.0313 | 0.98 | 0.000 | 0.984 | 0.992 | 0.992 | 0.992 | −0.0009 | 0.0178 | 1.58 |
| 0.05 | 0.7 | Student t5 | 0.0320 | 0.98 | 0.000 | 0.976 | 0.988 | 0.988 | 0.988 | −0.0007 | 0.0182 | 1.59 |

**Table S14a.** Experiment L, first part: follow-up of the unequal-record cell with the Calgary FD ≤ 0.5 mm retained-frame counts (ε = 0.05, no network change; nominal false-change rate 0.0125). Each simulated study was analysed with raw participant matrices, with split-record jackknife matrices, and with raw matrices after each participant’s two visits were subsampled to the smaller retained-frame count. Positive / negative: number of replicates declaring an increase / a decrease. Bias/SD: mean estimate divided by the SD of the estimate over replicates.

| n | Matrices | Method | Replicates | False change | Wilson 95% | Positive / negative | Bias | Bias/SD | Median width |
|---|---|---|---|---|---|---|---|---|---|
| 40 | Raw | Paired | 1200 | 0.025 | 0.018–0.035 | 0 / 30 | −0.01330 | −2.48 | 0.0447 |
| 40 | Raw | Pct | 1200 | 0.024 | 0.017–0.034 | 5 / 24 | −0.00077 | −0.12 | 0.0288 |
| 40 | Raw | U2 | 1200 | 0.014 | 0.009–0.023 | 14 / 3 | 0.00119 | 0.17 | 0.0323 |
| 40 | Raw | U4 | 1200 | 0.013 | 0.008–0.022 | 14 / 2 | 0.00168 | 0.25 | 0.0336 |
| 40 | Raw | Brk | 1200 | 0.014 | 0.009–0.023 | 14 / 3 | 0.00094 | 0.14 | 0.0322 |
| 40 | Jackknife | Paired | 1200 | 0.014 | 0.009–0.023 | 0 / 17 | −0.02186 | −3.34 | 0.0664 |
| 40 | Jackknife | Pct | 1200 | 0.024 | 0.017–0.034 | 0 / 29 | −0.00242 | −0.36 | 0.0329 |
| 40 | Jackknife | U2 | 1200 | 0.012 | 0.007–0.019 | 11 / 3 | 0.00025 | 0.03 | 0.0366 |
| 40 | Jackknife | U4 | 1200 | 0.009 | 0.005–0.016 | 10 / 1 | 0.00148 | 0.21 | 0.0392 |
| 40 | Jackknife | Brk | 1200 | 0.011 | 0.006–0.018 | 10 / 3 | 0.00008 | 0.01 | 0.0365 |
| 40 | Frames equalised | Paired | 1200 | 0.007 | 0.003–0.013 | 1 / 7 | −0.00183 | −0.31 | 0.0306 |
| 40 | Frames equalised | Pct | 1200 | 0.018 | 0.012–0.028 | 10 / 12 | −0.00027 | −0.04 | 0.0319 |
| 40 | Frames equalised | U2 | 1200 | 0.019 | 0.013–0.029 | 13 / 10 | −0.00002 | −0.00 | 0.0356 |
| 40 | Frames equalised | U4 | 1200 | 0.013 | 0.008–0.022 | 9 / 7 | 0.00001 | 0.00 | 0.0362 |
| 40 | Frames equalised | Brk | 1200 | 0.018 | 0.011–0.027 | 12 / 9 | −0.00009 | −0.01 | 0.0353 |
| 120 | Raw | Paired | 600 | 0.672 | 0.633–0.708 | 0 / 403 | −0.01410 | −4.72 | 0.0257 |
| 120 | Raw | Pct | 600 | 0.015 | 0.008–0.028 | 2 / 7 | 0.00014 | 0.04 | 0.0174 |
| 120 | Raw | U2 | 600 | 0.015 | 0.008–0.028 | 7 / 2 | 0.00121 | 0.32 | 0.0192 |
| 120 | Raw | U4 | 600 | 0.008 | 0.004–0.019 | 5 / 0 | 0.00127 | 0.34 | 0.0195 |
| 120 | Raw | Brk | 600 | 0.015 | 0.008–0.028 | 7 / 2 | 0.00106 | 0.28 | 0.0192 |
| 120 | Jackknife | Paired | 600 | 0.922 | 0.897–0.941 | 0 / 553 | −0.02350 | −6.12 | 0.0393 |
| 120 | Jackknife | Pct | 600 | 0.027 | 0.016–0.043 | 1 / 15 | −0.00125 | −0.32 | 0.0198 |
| 120 | Jackknife | U2 | 600 | 0.010 | 0.005–0.022 | 5 / 1 | 0.00027 | 0.06 | 0.0221 |
| 120 | Jackknife | U4 | 600 | 0.007 | 0.003–0.017 | 4 / 0 | 0.00052 | 0.13 | 0.0227 |
| 120 | Jackknife | Brk | 600 | 0.008 | 0.004–0.019 | 4 / 1 | 0.00011 | 0.03 | 0.0221 |
| 120 | Frames equalised | Paired | 600 | 0.013 | 0.007–0.026 | 0 / 8 | −0.00175 | −0.50 | 0.0174 |
| 120 | Frames equalised | Pct | 600 | 0.015 | 0.008–0.028 | 3 / 6 | 0.00003 | 0.01 | 0.0203 |
| 120 | Frames equalised | U2 | 600 | 0.010 | 0.005–0.022 | 3 / 3 | 0.00022 | 0.05 | 0.0221 |
| 120 | Frames equalised | U4 | 600 | 0.007 | 0.003–0.017 | 2 / 2 | 0.00021 | 0.05 | 0.0224 |
| 120 | Frames equalised | Brk | 600 | 0.010 | 0.005–0.022 | 3 / 3 | 0.00018 | 0.04 | 0.0220 |

**Table S14b.** Experiment L, second part: the locked confirmatory code rerun on a CPU for cell 32 of block C2 (n = 40, Calgary FD ≤ 0.5 mm counts, ε = 0.05, no change). Replicates 0–399 use the original seeds and reproduce the archived records exactly (maximum absolute difference below 10^−16^); replicates 400–1,199 continue the same seed sequence.

| Replicates | Method | N | False change | Wilson 95% | Positive / negative | Bias | Bias/SD |
|---|---|---|---|---|---|---|---|
| original seeds (replay) | Paired | 400 | 0.033 | 0.019–0.055 | 0 / 13 | −0.01315 | −2.46 |
| original seeds (replay) | Pct | 400 | 0.022 | 0.012–0.042 | 2 / 7 | −0.00024 | −0.04 |
| original seeds (replay) | Brk | 400 | 0.040 | 0.025–0.064 | 10 / 6 | 0.00158 | 0.23 |
| original seeds (replay) | U2 | 400 | 0.040 | 0.025–0.064 | 10 / 6 | 0.00186 | 0.27 |
| original seeds (replay) | U4 | 400 | 0.028 | 0.015–0.049 | 9 / 2 | 0.00227 | 0.34 |
| continued seeds | Paired | 800 | 0.030 | 0.020–0.044 | 0 / 24 | −0.01335 | −2.58 |
| continued seeds | Pct | 800 | 0.021 | 0.013–0.034 | 3 / 14 | −0.00080 | −0.13 |
| continued seeds | Brk | 800 | 0.014 | 0.008–0.024 | 11 / 0 | 0.00089 | 0.13 |
| continued seeds | U2 | 800 | 0.015 | 0.009–0.026 | 12 / 0 | 0.00114 | 0.17 |
| continued seeds | U4 | 800 | 0.015 | 0.009–0.026 | 12 / 0 | 0.00165 | 0.25 |
| all | Paired | 1200 | 0.031 | 0.022–0.042 | 0 / 37 | −0.01328 | −2.54 |
| all | Pct | 1200 | 0.022 | 0.015–0.032 | 5 / 21 | −0.00062 | −0.10 |
| all | Brk | 1200 | 0.022 | 0.016–0.033 | 21 / 6 | 0.00112 | 0.17 |
| all | U2 | 1200 | 0.023 | 0.016–0.034 | 22 / 6 | 0.00138 | 0.20 |
| all | U4 | 1200 | 0.019 | 0.013–0.029 | 21 / 2 | 0.00185 | 0.28 |

**Table S15a.** Experiment K: recovery of the population MST and tree-shape metrics in HCP group structure (mean and SD over 300 simulated records per T; 40 studies for the group mean).

| Tree | T | Edges recovered | Leaf fraction | Diameter |
|---|---|---|---|---|
| One record | 120 | 0.629 (0.038) | 0.417 (0.031) | 25.7 (3.5) |
| One record | 240 | 0.712 (0.037) | 0.417 (0.028) | 25.6 (3.3) |
| One record | 480 | 0.779 (0.034) | 0.411 (0.029) | 25.7 (3.3) |
| One record | 960 | 0.835 (0.032) | 0.410 (0.025) | 25.1 (2.8) |
| One record | 1920 | 0.877 (0.024) | 0.402 (0.023) | 24.9 (2.5) |
| One record | 3840 | 0.911 (0.023) | 0.400 (0.019) | 24.5 (1.9) |
| Mean of 120 records | 240 | 0.968 | 0.403 | 23.7 |
| Population | ∞ | 1 | 0.410 | 23 |

**Table S15b.** Experiment K: null studies (n = 120, no network change), paired t test at the two-sided 5% level on the per-participant change in MST shape metrics. In the first 100 studies of each cell, as originally planned, the false-change rates were 0.02 (leaf fraction) and 0.11 (diameter) for 240/240 frames and 0.21 and 0.03 for 240/120.

| Frames (visit 0 / visit 1) | Studies | Leaf fraction: false change | Leaf fraction: mean change | Diameter: false change | Diameter: mean change |
|---|---|---|---|---|---|
| 240/240 | 300 | 0.027 | −0.0001 | 0.057 | 0.033 |
| 240/120 | 300 | 0.197 | 0.0039 | 0.040 | −0.066 |

**Table S16.**
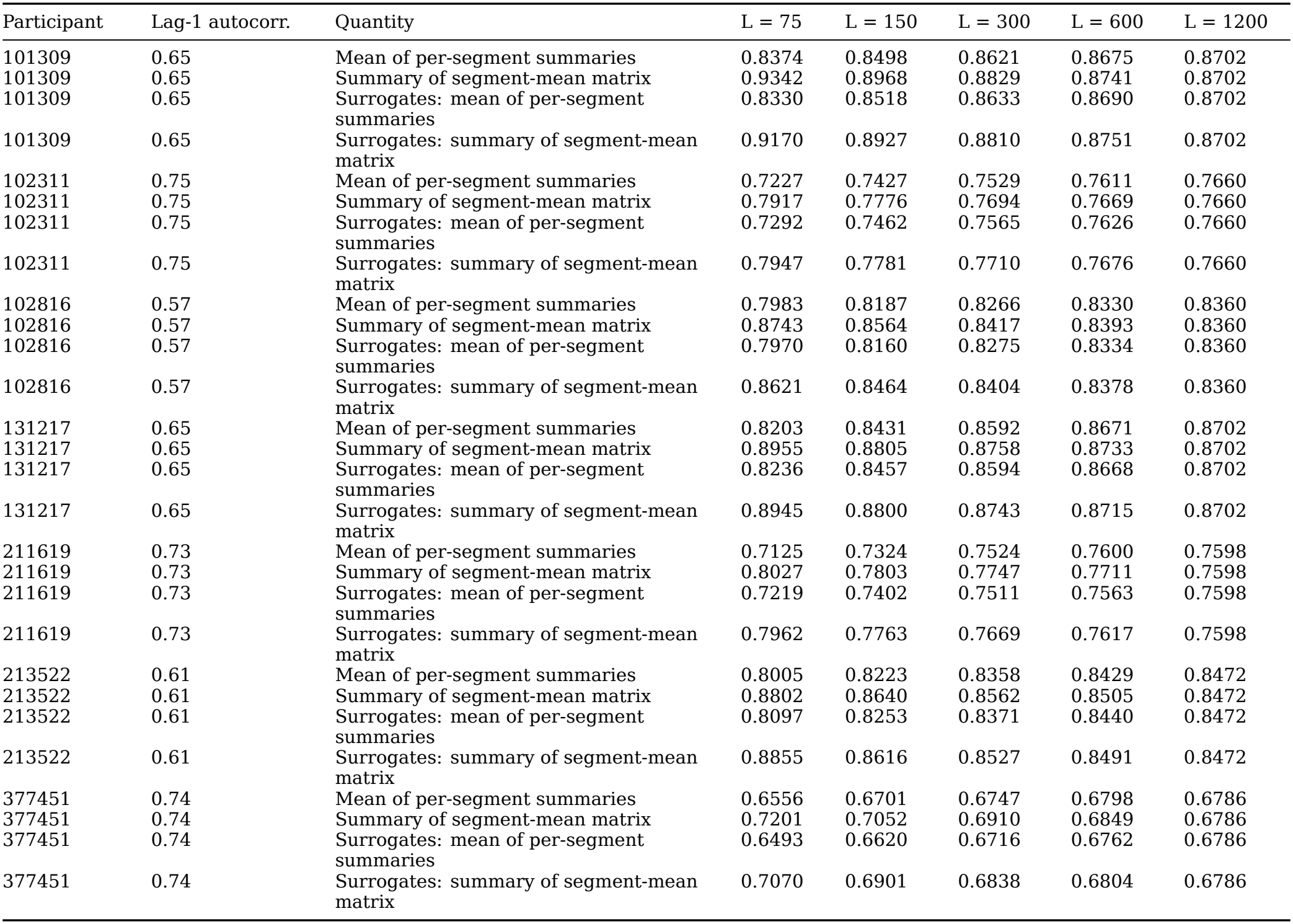
Experiment I: H0 summary by record length L (frames) in seven HCP resting-state recordings (94 regions, 1,200 frames, as distributed with neurolib 0.6.2) and in 50 phase-randomised surrogates per participant (mean over surrogates). Lag-1 autocorrelation is the median over regions.

| Participant | Lag-1 autocorr. | Quantity | L = 75 | L = 150 | L = 300 | L = 600 | L = 1200 |
|---|---|---|---|---|---|---|---|
| 101309 | 0.65 | Mean of per-segment summaries | 0.8374 | 0.8498 | 0.8621 | 0.8675 | 0.8702 |
| 101309 | 0.65 | Summary of segment-mean matrix | 0.9342 | 0.8968 | 0.8829 | 0.8741 | 0.8702 |
| 101309 | 0.65 | Surrogates: mean of per-segment summaries | 0.8330 | 0.8518 | 0.8633 | 0.8690 | 0.8702 |
| 101309 | 0.65 | Surrogates: summary of segment-mean matrix | 0.9170 | 0.8927 | 0.8810 | 0.8751 | 0.8702 |
| 102311 | 0.75 | Mean of per-segment summaries | 0.7227 | 0.7427 | 0.7529 | 0.7611 | 0.7660 |
| 102311 | 0.75 | Summary of segment-mean matrix | 0.7917 | 0.7776 | 0.7694 | 0.7669 | 0.7660 |
| 102311 | 0.75 | Surrogates: mean of per-segment summaries | 0.7292 | 0.7462 | 0.7565 | 0.7626 | 0.7660 |
| 102311 | 0.75 | Surrogates: summary of segment-mean matrix | 0.7947 | 0.7781 | 0.7710 | 0.7676 | 0.7660 |
| 102816 | 0.57 | Mean of per-segment summaries | 0.7983 | 0.8187 | 0.8266 | 0.8330 | 0.8360 |
| 102816 | 0.57 | Summary of segment-mean matrix | 0.8743 | 0.8564 | 0.8417 | 0.8393 | 0.8360 |
| 102816 | 0.57 | Surrogates: mean of per-segment summaries | 0.7970 | 0.8160 | 0.8275 | 0.8334 | 0.8360 |
| 102816 | 0.57 | Surrogates: summary of segment-mean matrix | 0.8621 | 0.8464 | 0.8404 | 0.8378 | 0.8360 |
| 131217 | 0.65 | Mean of per-segment summaries | 0.8203 | 0.8431 | 0.8592 | 0.8671 | 0.8702 |
| 131217 | 0.65 | Summary of segment-mean matrix | 0.8955 | 0.8805 | 0.8758 | 0.8733 | 0.8702 |
| 131217 | 0.65 | Surrogates: mean of per-segment summaries | 0.8236 | 0.8457 | 0.8594 | 0.8668 | 0.8702 |
| 131217 | 0.65 | Surrogates: summary of segment-mean matrix | 0.8945 | 0.8800 | 0.8743 | 0.8715 | 0.8702 |
| 211619 | 0.73 | Mean of per-segment summaries | 0.7125 | 0.7324 | 0.7524 | 0.7600 | 0.7598 |
| 211619 | 0.73 | Summary of segment-mean matrix | 0.8027 | 0.7803 | 0.7747 | 0.7711 | 0.7598 |
| 211619 | 0.73 | Surrogates: mean of per-segment summaries | 0.7219 | 0.7402 | 0.7511 | 0.7563 | 0.7598 |
| 211619 | 0.73 | Surrogates: summary of segment-mean matrix | 0.7962 | 0.7763 | 0.7669 | 0.7617 | 0.7598 |
| 213522 | 0.61 | Mean of per-segment summaries | 0.8005 | 0.8223 | 0.8358 | 0.8429 | 0.8472 |
| 213522 | 0.61 | Summary of segment-mean matrix | 0.8802 | 0.8640 | 0.8562 | 0.8505 | 0.8472 |
| 213522 | 0.61 | Surrogates: mean of per-segment summaries | 0.8097 | 0.8253 | 0.8371 | 0.8440 | 0.8472 |
| 213522 | 0.61 | Surrogates: summary of segment-mean matrix | 0.8855 | 0.8616 | 0.8527 | 0.8491 | 0.8472 |
| 377451 | 0.74 | Mean of per-segment summaries | 0.6556 | 0.6701 | 0.6747 | 0.6798 | 0.6786 |
| 377451 | 0.74 | Summary of segment-mean matrix | 0.7201 | 0.7052 | 0.6910 | 0.6849 | 0.6786 |
| 377451 | 0.74 | Surrogates: mean of per-segment summaries | 0.6493 | 0.6620 | 0.6716 | 0.6762 | 0.6786 |
| 377451 | 0.74 | Surrogates: summary of segment-mean matrix | 0.7070 | 0.6901 | 0.6838 | 0.6804 | 0.6786 |

**Table S17.**
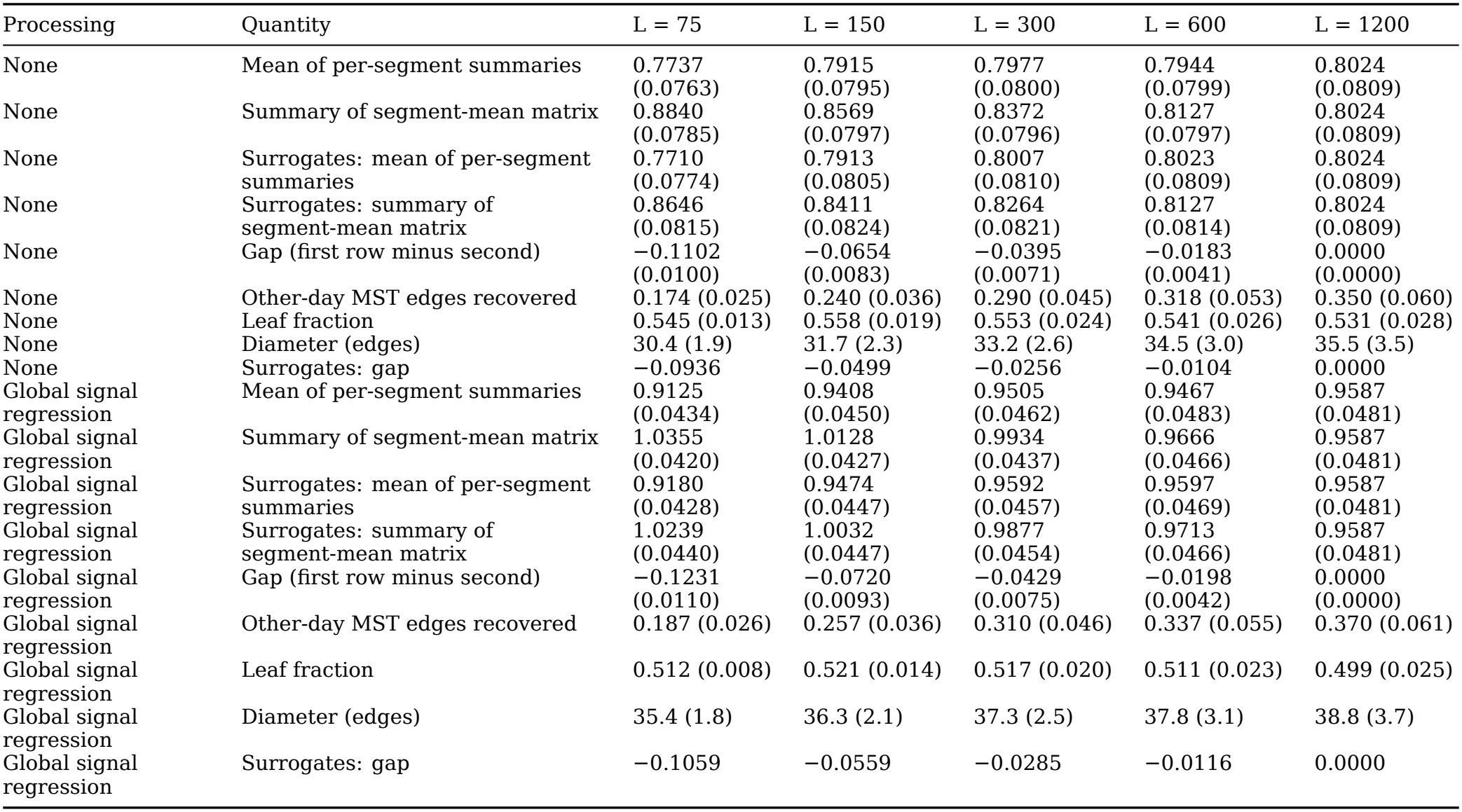
Experiment M1: MST and H0 quantities by record length L (frames) in 339 HCP participants (360 parcels; four runs of 1,200 frames each, averaged within participant). Entries are the mean over participants with the between-participant SD in parentheses. Surrogates: mean over 20 phase-randomised surrogates per run. Edges recovered: fraction of the edges of the MST of the same participant’s other-day recordings (2,400 frames) found in a segment’s MST. Mean lag-1 autocorrelation (median over parcels) was 0.70 without and 0.60 with global signal regression.

| Processing | Quantity | L = 75 | L = 150 | L = 300 | L = 600 | L = 1200 |
|---|---|---|---|---|---|---|
| None | Mean of per-segment summaries | 0.7737 (0.0763) | 0.7915 (0.0795) | 0.7977 (0.0800) | 0.7944 (0.0799) | 0.8024 (0.0809) |
| None | Summary of segment-mean matrix | 0.8840 (0.0785) | 0.8569 (0.0797) | 0.8372 (0.0796) | 0.8127 (0.0797) | 0.8024 (0.0809) |
| None | Surrogates: mean of per-segment summaries | 0.7710 (0.0774) | 0.7913 (0.0805) | 0.8007 (0.0810) | 0.8023 (0.0809) | 0.8024 (0.0809) |
| None | Surrogates: summary of segment-mean matrix | 0.8646 (0.0815) | 0.8411 (0.0824) | 0.8264 (0.0821) | 0.8127 (0.0814) | 0.8024 (0.0809) |
| None | Gap (first row minus second) | −0.1102 (0.0100) | −0.0654 (0.0083) | −0.0395 (0.0071) | −0.0183 (0.0041) | 0.0000 (0.0000) |
| None | Other-day MST edges recovered | 0.174 (0.025) | 0.240 (0.036) | 0.290 (0.045) | 0.318 (0.053) | 0.350 (0.060) |
| None | Leaf fraction | 0.545 (0.013) | 0.558 (0.019) | 0.553 (0.024) | 0.541 (0.026) | 0.531 (0.028) |
| None | Diameter (edges) | 30.4 (1.9) | 31.7 (2.3) | 33.2 (2.6) | 34.5 (3.0) | 35.5 (3.5) |
| None | Surrogates: gap | −0.0936 | −0.0499 | −0.0256 | −0.0104 | 0.0000 |
| Global signal regression | Mean of per-segment summaries | 0.9125 (0.0434) | 0.9408 (0.0450) | 0.9505 (0.0462) | 0.9467 (0.0483) | 0.9587 (0.0481) |
| Global signal regression | Summary of segment-mean matrix | 1.0355 (0.0420) | 1.0128 (0.0427) | 0.9934 (0.0437) | 0.9666 (0.0466) | 0.9587 (0.0481) |
| Global signal regression | Surrogates: mean of per-segment summaries | 0.9180 (0.0428) | 0.9474 (0.0447) | 0.9592 (0.0457) | 0.9597 (0.0469) | 0.9587 (0.0481) |
| Global signal regression | Surrogates: summary of segment-mean matrix | 1.0239 (0.0440) | 1.0032 (0.0447) | 0.9877 (0.0454) | 0.9713 (0.0466) | 0.9587 (0.0481) |
| Global signal regression | Gap (first row minus second) | −0.1231 (0.0110) | −0.0720 (0.0093) | −0.0429 (0.0075) | −0.0198 (0.0042) | 0.0000 (0.0000) |
| Global signal regression | Other-day MST edges recovered | 0.187 (0.026) | 0.257 (0.036) | 0.310 (0.046) | 0.337 (0.055) | 0.370 (0.061) |
| Global signal regression | Leaf fraction | 0.512 (0.008) | 0.521 (0.014) | 0.517 (0.020) | 0.511 (0.023) | 0.499 (0.025) |
| Global signal regression | Diameter (edges) | 35.4 (1.8) | 36.3 (2.1) | 37.3 (2.5) | 37.8 (3.1) | 38.8 (3.7) |
| Global signal regression | Surrogates: gap | −0.1059 | −0.0559 | −0.0285 | −0.0116 | 0.0000 |

**Table S18.** Experiment M1: change in the mean per-segment H0 summary when the record is halved (339 participants; one-sample t test of the per-participant change against zero).

| Processing | Halving (frames) | Mean change | SD | Participants lower | t (338 df) | Mean change, surrogates |
|---|---|---|---|---|---|---|
| None | 1,200 to 600 | −0.0081 | 0.0044 | 94% | −34.1 | −0.0001 |
| None | 600 to 300 | +0.0033 | 0.0094 | 43% | 6.5 | −0.0016 |
| None | 300 to 150 | −0.0062 | 0.0076 | 84% | −14.9 | −0.0095 |
| None | 150 to 75 | −0.0178 | 0.0080 | 97% | −40.9 | −0.0203 |
| Global signal regression | 1,200 to 600 | −0.0119 | 0.0027 | 100% | −82.2 | +0.0010 |
| Global signal regression | 600 to 300 | +0.0038 | 0.0102 | 42% | 6.8 | −0.0005 |
| Global signal regression | 300 to 150 | −0.0097 | 0.0073 | 88% | −24.6 | −0.0118 |
| Global signal regression | 150 to 75 | −0.0283 | 0.0057 | 100% | −91.1 | −0.0294 |

**Table S19.** Experiment M2: null test in real recordings (HCP; two scanning days as visits in random order, so the true change relative to the symmetrised two-day reference is zero; 100 parcels; 100 replicates per cell; nominal false-change rate 0.0125). Frames: visit 0 / visit 1; Calgary: the FD ≤ 0.5 mm retained-frame pairs. The estimate is visit 1 minus visit 0, and visit 1 has the shorter record in the 600/300 and 600/150 cells. Incr. / decr.: number of studies declaring an increase / a decrease. SD: SD of the estimate over studies. Width: median interval width. Truncated: both windows cut to the first frames of each, up to the length of the shorter (see Section 3.11 for the position confound this introduces). Replicates draw participants from the same 339 and are not independent, so the Wilson intervals are descriptive. Paired: per-participant paired interval; Pct: uncorrected group-level percentile interval; U2, U4: SIMEX unions; Brk: bracketing interval.

| Frames | n | Matrices | Method | False change | Wilson 95% | Incr. / decr. | Mean estimate | SD | Width |
|---|---|---|---|---|---|---|---|---|---|
| 600/600 | 40 | Raw | Paired | 2/100 | 0.006–0.070 | 1 / 1 | −0.0030 | 0.0174 | 0.0928 |
| 600/600 | 40 | Raw | Pct | 2/100 | 0.006–0.070 | 1 / 1 | −0.0024 | 0.0157 | 0.0784 |
| 600/600 | 40 | Raw | U2 | 1/100 | 0.002–0.054 | 1 / 0 | −0.0025 | 0.0155 | 0.0796 |
| 600/600 | 40 | Raw | U4 | 0/100 | 0.000–0.037 | 0 / 0 | −0.0020 | 0.0148 | 0.0887 |
| 600/600 | 40 | Raw | Brk | 1/100 | 0.002–0.054 | 1 / 0 | −0.0025 | 0.0155 | 0.0795 |
| 600/600 | 40 | Jackknife | Paired | 1/100 | 0.002–0.054 | 0 / 1 | −0.0041 | 0.0202 | 0.1103 |
| 600/600 | 40 | Jackknife | Pct | 2/100 | 0.006–0.070 | 1 / 1 | −0.0027 | 0.0166 | 0.0819 |
| 600/600 | 40 | Jackknife | U2 | 1/100 | 0.002–0.054 | 1 / 0 | −0.0025 | 0.0167 | 0.0823 |
| 600/600 | 40 | Jackknife | U4 | 0/100 | 0.000–0.037 | 0 / 0 | −0.0018 | 0.0159 | 0.0968 |
| 600/600 | 40 | Jackknife | Brk | 1/100 | 0.002–0.054 | 1 / 0 | −0.0025 | 0.0167 | 0.0822 |
| 600/600 | 40 | Truncated | Paired | 2/100 | 0.006–0.070 | 1 / 1 | −0.0030 | 0.0174 | 0.0928 |
| 600/600 | 40 | Truncated | Pct | 2/100 | 0.006–0.070 | 1 / 1 | −0.0024 | 0.0157 | 0.0783 |
| 600/600 | 40 | Truncated | U2 | 2/100 | 0.006–0.070 | 1 / 1 | −0.0024 | 0.0157 | 0.0792 |
| 600/600 | 40 | Truncated | U4 | 0/100 | 0.000–0.037 | 0 / 0 | −0.0020 | 0.0150 | 0.0880 |
| 600/600 | 40 | Truncated | Brk | 2/100 | 0.006–0.070 | 1 / 1 | −0.0024 | 0.0157 | 0.0792 |
| 600/600 | 120 | Raw | Paired | 0/100 | 0.000–0.037 | 0 / 0 | −0.0004 | 0.0109 | 0.0515 |
| 600/600 | 120 | Raw | Pct | 3/100 | 0.010–0.085 | 0 / 3 | −0.0005 | 0.0099 | 0.0463 |
| 600/600 | 120 | Raw | U2 | 1/100 | 0.002–0.054 | 0 / 1 | −0.0003 | 0.0099 | 0.0465 |
| 600/600 | 120 | Raw | U4 | 1/100 | 0.002–0.054 | 0 / 1 | −0.0004 | 0.0098 | 0.0504 |
| 600/600 | 120 | Raw | Brk | 1/100 | 0.002–0.054 | 0 / 1 | −0.0004 | 0.0099 | 0.0465 |
| 600/600 | 120 | Jackknife | Paired | 1/100 | 0.002–0.054 | 0 / 1 | +0.0001 | 0.0134 | 0.0617 |
| 600/600 | 120 | Jackknife | Pct | 2/100 | 0.006–0.070 | 0 / 2 | −0.0006 | 0.0104 | 0.0484 |
| 600/600 | 120 | Jackknife | U2 | 0/100 | 0.000–0.037 | 0 / 0 | −0.0005 | 0.0104 | 0.0490 |
| 600/600 | 120 | Jackknife | U4 | 0/100 | 0.000–0.037 | 0 / 0 | −0.0006 | 0.0100 | 0.0541 |
| 600/600 | 120 | Jackknife | Brk | 1/100 | 0.002–0.054 | 0 / 1 | −0.0005 | 0.0104 | 0.0490 |
| 600/600 | 120 | Truncated | Paired | 0/100 | 0.000–0.037 | 0 / 0 | −0.0004 | 0.0109 | 0.0515 |
| 600/600 | 120 | Truncated | Pct | 3/100 | 0.010–0.085 | 0 / 3 | −0.0005 | 0.0099 | 0.0463 |
| 600/600 | 120 | Truncated | U2 | 2/100 | 0.006–0.070 | 0 / 2 | −0.0005 | 0.0097 | 0.0467 |
| 600/600 | 120 | Truncated | U4 | 1/100 | 0.002–0.054 | 0 / 1 | −0.0005 | 0.0096 | 0.0507 |
| 600/600 | 120 | Truncated | Brk | 2/100 | 0.006–0.070 | 0 / 2 | −0.0005 | 0.0097 | 0.0466 |
| 600/300 | 40 | Raw | Paired | 0/100 | 0.000–0.037 | 0 / 0 | −0.0017 | 0.0174 | 0.0979 |
| 600/300 | 40 | Raw | Pct | 3/100 | 0.010–0.085 | 3 / 0 | +0.0079 | 0.0161 | 0.0856 |
| 600/300 | 40 | Raw | U2 | 1/100 | 0.002–0.054 | 1 / 0 | +0.0085 | 0.0159 | 0.0856 |
| 600/300 | 40 | Raw | U4 | 1/100 | 0.002–0.054 | 1 / 0 | +0.0095 | 0.0155 | 0.0966 |
| 600/300 | 40 | Raw | Brk | 1/100 | 0.002–0.054 | 1 / 0 | +0.0085 | 0.0159 | 0.0852 |
| 600/300 | 40 | Jackknife | Paired | 0/100 | 0.000–0.037 | 0 / 0 | −0.0096 | 0.0225 | 0.1197 |
| 600/300 | 40 | Jackknife | Pct | 3/100 | 0.010–0.085 | 1 / 2 | +0.0040 | 0.0173 | 0.0917 |
| 600/300 | 40 | Jackknife | U2 | 1/100 | 0.002–0.054 | 1 / 0 | +0.0050 | 0.0175 | 0.0898 |
| 600/300 | 40 | Jackknife | U4 | 1/100 | 0.002–0.054 | 1 / 0 | +0.0064 | 0.0163 | 0.1087 |
| 600/300 | 40 | Jackknife | Brk | 1/100 | 0.002–0.054 | 1 / 0 | +0.0050 | 0.0174 | 0.0897 |
| 600/300 | 40 | Truncated | Paired | 1/100 | 0.002–0.054 | 0 / 1 | −0.0082 | 0.0191 | 0.0992 |
| 600/300 | 40 | Truncated | Pct | 2/100 | 0.006–0.070 | 0 / 2 | −0.0073 | 0.0181 | 0.0871 |
| 600/300 | 40 | Truncated | U2 | 4/100 | 0.016–0.098 | 1 / 3 | −0.0072 | 0.0183 | 0.0891 |
| 600/300 | 40 | Truncated | U4 | 2/100 | 0.006–0.070 | 0 / 2 | −0.0069 | 0.0176 | 0.0984 |
| 600/300 | 40 | Truncated | Brk | 4/100 | 0.016–0.098 | 1 / 3 | −0.0072 | 0.0183 | 0.0890 |
| 600/300 | 120 | Raw | Paired | 1/100 | 0.002–0.054 | 0 / 1 | −0.0027 | 0.0115 | 0.0551 |
| 600/300 | 120 | Raw | Pct | 3/100 | 0.010–0.085 | 3 / 0 | +0.0067 | 0.0110 | 0.0497 |
| 600/300 | 120 | Raw | U2 | 2/100 | 0.006–0.070 | 2 / 0 | +0.0069 | 0.0110 | 0.0510 |
| 600/300 | 120 | Raw | U4 | 2/100 | 0.006–0.070 | 2 / 0 | +0.0074 | 0.0109 | 0.0546 |
| 600/300 | 120 | Raw | Brk | 2/100 | 0.006–0.070 | 2 / 0 | +0.0069 | 0.0110 | 0.0510 |
| 600/300 | 120 | Jackknife | Paired | 3/100 | 0.010–0.085 | 0 / 3 | −0.0109 | 0.0129 | 0.0674 |
| 600/300 | 120 | Jackknife | Pct | 2/100 | 0.006–0.070 | 2 / 0 | +0.0027 | 0.0114 | 0.0524 |
| 600/300 | 120 | Jackknife | U2 | 2/100 | 0.006–0.070 | 1 / 1 | +0.0031 | 0.0113 | 0.0527 |
| 600/300 | 120 | Jackknife | U4 | 1/100 | 0.002–0.054 | 1 / 0 | +0.0040 | 0.0113 | 0.0594 |
| 600/300 | 120 | Jackknife | Brk | 2/100 | 0.006–0.070 | 1 / 1 | +0.0031 | 0.0113 | 0.0527 |
| 600/300 | 120 | Truncated | Paired | 5/100 | 0.022–0.112 | 0 / 5 | −0.0082 | 0.0117 | 0.0570 |
| 600/300 | 120 | Truncated | Pct | 7/100 | 0.034–0.137 | 0 / 7 | −0.0076 | 0.0112 | 0.0518 |
| 600/300 | 120 | Truncated | U2 | 6/100 | 0.028–0.125 | 0 / 6 | −0.0077 | 0.0112 | 0.0523 |
| 600/300 | 120 | Truncated | U4 | 4/100 | 0.016–0.098 | 0 / 4 | −0.0075 | 0.0110 | 0.0571 |
| 600/300 | 120 | Truncated | Brk | 6/100 | 0.028–0.125 | 0 / 6 | −0.0077 | 0.0112 | 0.0523 |
| 600/150 | 40 | Raw | Paired | 6/100 | 0.028–0.125 | 1 / 5 | −0.0117 | 0.0228 | 0.1019 |
| 600/150 | 40 | Raw | Pct | 8/100 | 0.041–0.150 | 8 / 0 | +0.0158 | 0.0213 | 0.0890 |
| 600/150 | 40 | Raw | U2 | 10/100 | 0.055–0.174 | 10 / 0 | +0.0177 | 0.0214 | 0.0922 |
| 600/150 | 40 | Raw | U4 | 6/100 | 0.028–0.125 | 6 / 0 | +0.0207 | 0.0204 | 0.1027 |
| 600/150 | 40 | Raw | Brk | 10/100 | 0.055–0.174 | 10 / 0 | +0.0177 | 0.0214 | 0.0922 |
| 600/150 | 40 | Jackknife | Paired | 16/100 | 0.101–0.244 | 0 / 16 | −0.0416 | 0.0283 | 0.1293 |
| 600/150 | 40 | Jackknife | Pct | 7/100 | 0.034–0.137 | 2 / 5 | −0.0002 | 0.0227 | 0.0942 |
| 600/150 | 40 | Jackknife | U2 | 4/100 | 0.016–0.098 | 2 / 2 | +0.0021 | 0.0227 | 0.0968 |
| 600/150 | 40 | Jackknife | U4 | 1/100 | 0.002–0.054 | 1 / 0 | +0.0088 | 0.0205 | 0.1175 |
| 600/150 | 40 | Jackknife | Brk | 4/100 | 0.016–0.098 | 2 / 2 | +0.0022 | 0.0226 | 0.0967 |
| 600/150 | 40 | Truncated | Paired | 6/100 | 0.028–0.125 | 0 / 6 | −0.0151 | 0.0235 | 0.1077 |
| 600/150 | 40 | Truncated | Pct | 9/100 | 0.048–0.162 | 0 / 9 | −0.0138 | 0.0224 | 0.0939 |
| 600/150 | 40 | Truncated | U2 | 7/100 | 0.034–0.137 | 0 / 7 | −0.0135 | 0.0229 | 0.0950 |
| 600/150 | 40 | Truncated | U4 | 3/100 | 0.010–0.085 | 0 / 3 | −0.0125 | 0.0212 | 0.1094 |
| 600/150 | 40 | Truncated | Brk | 7/100 | 0.034–0.137 | 0 / 7 | −0.0135 | 0.0229 | 0.0948 |
| 600/150 | 120 | Raw | Paired | 7/100 | 0.034–0.137 | 0 / 7 | −0.0116 | 0.0117 | 0.0571 |
| 600/150 | 120 | Raw | Pct | 21/100 | 0.142–0.300 | 21 / 0 | +0.0172 | 0.0109 | 0.0524 |
| 600/150 | 120 | Raw | U2 | 19/100 | 0.125–0.278 | 19 / 0 | +0.0178 | 0.0110 | 0.0539 |
| 600/150 | 120 | Raw | U4 | 16/100 | 0.101–0.244 | 16 / 0 | +0.0193 | 0.0107 | 0.0578 |
| 600/150 | 120 | Raw | Brk | 19/100 | 0.125–0.278 | 19 / 0 | +0.0178 | 0.0110 | 0.0539 |
| 600/150 | 120 | Jackknife | Paired | 62/100 | 0.522–0.709 | 0 / 62 | −0.0397 | 0.0140 | 0.0727 |
| 600/150 | 120 | Jackknife | Pct | 1/100 | 0.002–0.054 | 1 / 0 | +0.0025 | 0.0115 | 0.0564 |
| 600/150 | 120 | Jackknife | U2 | 2/100 | 0.006–0.070 | 2 / 0 | +0.0035 | 0.0117 | 0.0570 |
| 600/150 | 120 | Jackknife | U4 | 2/100 | 0.006–0.070 | 2 / 0 | +0.0060 | 0.0112 | 0.0649 |
| 600/150 | 120 | Jackknife | Brk | 2/100 | 0.006–0.070 | 2 / 0 | +0.0035 | 0.0117 | 0.0570 |
| 600/150 | 120 | Truncated | Paired | 11/100 | 0.063–0.186 | 0 / 11 | −0.0141 | 0.0127 | 0.0608 |
| 600/150 | 120 | Truncated | Pct | 13/100 | 0.078–0.210 | 0 / 13 | −0.0129 | 0.0120 | 0.0566 |
| 600/150 | 120 | Truncated | U2 | 13/100 | 0.078–0.210 | 0 / 13 | −0.0128 | 0.0121 | 0.0575 |
| 600/150 | 120 | Truncated | U4 | 7/100 | 0.034–0.137 | 0 / 7 | −0.0124 | 0.0117 | 0.0624 |
| 600/150 | 120 | Truncated | Brk | 13/100 | 0.078–0.210 | 0 / 13 | −0.0128 | 0.0121 | 0.0575 |
| Calgary | 40 | Raw | Paired | 1/100 | 0.002–0.054 | 0 / 1 | −0.0145 | 0.0205 | 0.1110 |
| Calgary | 40 | Raw | Pct | 2/100 | 0.006–0.070 | 2 / 0 | +0.0069 | 0.0205 | 0.0959 |
| Calgary | 40 | Raw | U2 | 2/100 | 0.006–0.070 | 2 / 0 | +0.0097 | 0.0208 | 0.0997 |
| Calgary | 40 | Raw | U4 | 2/100 | 0.006–0.070 | 2 / 0 | +0.0113 | 0.0197 | 0.1139 |
| Calgary | 40 | Raw | Brk | 2/100 | 0.006–0.070 | 2 / 0 | +0.0094 | 0.0207 | 0.0996 |
| Calgary | 40 | Jackknife | Paired | 3/100 | 0.010–0.085 | 0 / 3 | −0.0322 | 0.0274 | 0.1556 |
| Calgary | 40 | Jackknife | Pct | 2/100 | 0.006–0.070 | 2 / 0 | +0.0018 | 0.0227 | 0.1072 |
| Calgary | 40 | Jackknife | U2 | 2/100 | 0.006–0.070 | 2 / 0 | +0.0058 | 0.0233 | 0.1117 |
| Calgary | 40 | Jackknife | U4 | 2/100 | 0.006–0.070 | 2 / 0 | +0.0136 | 0.0197 | 0.1433 |
| Calgary | 40 | Jackknife | Brk | 2/100 | 0.006–0.070 | 2 / 0 | +0.0057 | 0.0230 | 0.1115 |
| Calgary | 40 | Truncated | Paired | 0/100 | 0.000–0.037 | 0 / 0 | −0.0021 | 0.0198 | 0.1037 |
| Calgary | 40 | Truncated | Pct | 2/100 | 0.006–0.070 | 2 / 0 | −0.0030 | 0.0206 | 0.0952 |
| Calgary | 40 | Truncated | U2 | 0/100 | 0.000–0.037 | 0 / 0 | −0.0034 | 0.0208 | 0.0978 |
| Calgary | 40 | Truncated | U4 | 0/100 | 0.000–0.037 | 0 / 0 | −0.0032 | 0.0197 | 0.1136 |
| Calgary | 40 | Truncated | Brk | 0/100 | 0.000–0.037 | 0 / 0 | −0.0034 | 0.0207 | 0.0977 |
| Calgary | 120 | Raw | Paired | 4/100 | 0.016–0.098 | 0 / 4 | −0.0110 | 0.0126 | 0.0636 |
| Calgary | 120 | Raw | Pct | 9/100 | 0.048–0.162 | 9 / 0 | +0.0136 | 0.0120 | 0.0600 |
| Calgary | 120 | Raw | U2 | 10/100 | 0.055–0.174 | 10 / 0 | +0.0146 | 0.0124 | 0.0609 |
| Calgary | 120 | Raw | U4 | 7/100 | 0.034–0.137 | 7 / 0 | +0.0158 | 0.0119 | 0.0667 |
| Calgary | 120 | Raw | Brk | 10/100 | 0.055–0.174 | 10 / 0 | +0.0145 | 0.0124 | 0.0608 |
| Calgary | 120 | Jackknife | Paired | 13/100 | 0.078–0.210 | 0 / 13 | −0.0250 | 0.0177 | 0.0898 |
| Calgary | 120 | Jackknife | Pct | 7/100 | 0.034–0.137 | 7 / 0 | +0.0112 | 0.0142 | 0.0658 |
| Calgary | 120 | Jackknife | U2 | 7/100 | 0.034–0.137 | 7 / 0 | +0.0128 | 0.0143 | 0.0686 |
| Calgary | 120 | Jackknife | U4 | 4/100 | 0.016–0.098 | 4 / 0 | +0.0158 | 0.0135 | 0.0787 |
| Calgary | 120 | Jackknife | Brk | 7/100 | 0.034–0.137 | 7 / 0 | +0.0127 | 0.0143 | 0.0686 |
| Calgary | 120 | Truncated | Paired | 1/100 | 0.002–0.054 | 1 / 0 | +0.0021 | 0.0118 | 0.0608 |
| Calgary | 120 | Truncated | Pct | 1/100 | 0.002–0.054 | 0 / 1 | +0.0021 | 0.0116 | 0.0584 |
| Calgary | 120 | Truncated | U2 | 1/100 | 0.002–0.054 | 0 / 1 | +0.0020 | 0.0116 | 0.0588 |
| Calgary | 120 | Truncated | U4 | 0/100 | 0.000–0.037 | 0 / 0 | +0.0021 | 0.0114 | 0.0661 |
| Calgary | 120 | Truncated | Brk | 1/100 | 0.002–0.054 | 0 / 1 | +0.0020 | 0.0116 | 0.0588 |

**Table S20a.**
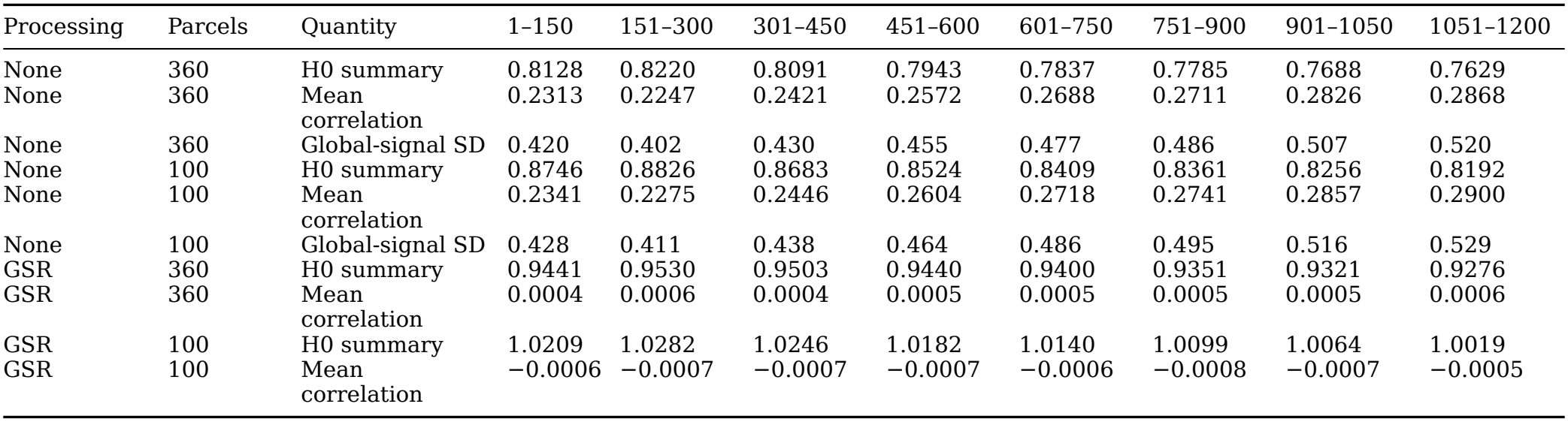
Experiment M3: quantities by position in the run, for the eight consecutive 150-frame segments (columns: frames; mean over 339 participants, four runs each). GSR: global signal regression. Global-signal SD: SD within the segment of the mean over parcels of the run-standardised series.

**Table S20b.**
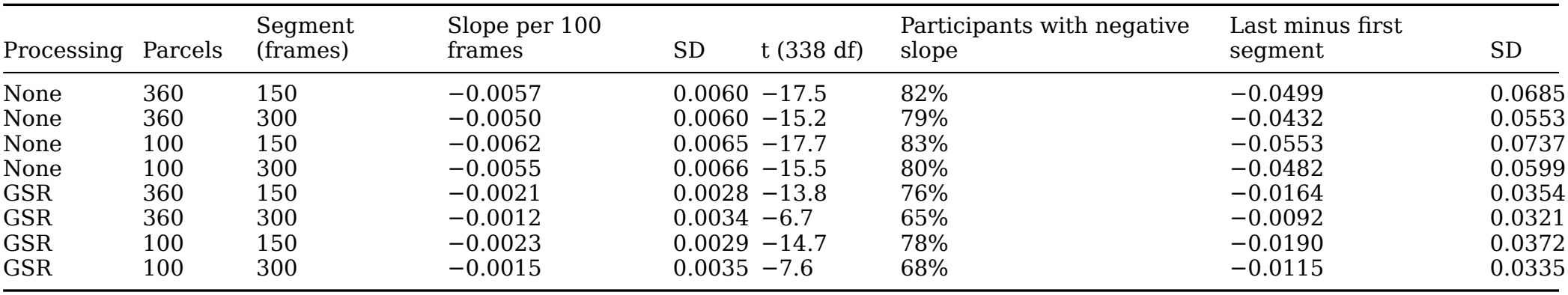
Experiment M3: drift of the H0 summary within the run. A line was fitted to each participant’s segment values against segment centre; the slope was tested against zero across participants. GSR: global signal regression.

| Processing | Parcels | Segment (frames) | Slope per 100 frames | SD | t (338 df) | Participants with negative slope | Last minus first segment | SD |
|---|---|---|---|---|---|---|---|---|
| None | 360 | 150 | −0.0057 | 0.0060 | −17.5 | 82% | −0.0499 | 0.0685 |
| None | 360 | 300 | −0.0050 | 0.0060 | −15.2 | 79% | −0.0432 | 0.0553 |
| None | 100 | 150 | −0.0062 | 0.0065 | −17.7 | 83% | −0.0553 | 0.0737 |
| None | 100 | 300 | −0.0055 | 0.0066 | −15.5 | 80% | −0.0482 | 0.0599 |
| GSR | 360 | 150 | −0.0021 | 0.0028 | −13.8 | 76% | −0.0164 | 0.0354 |
| GSR | 360 | 300 | −0.0012 | 0.0034 | −6.7 | 65% | −0.0092 | 0.0321 |
| GSR | 100 | 150 | −0.0023 | 0.0029 | −14.7 | 78% | −0.0190 | 0.0372 |
| GSR | 100 | 300 | −0.0015 | 0.0035 | −7.6 | 68% | −0.0115 | 0.0335 |

**Table S21.** Experiment M3: mean per-segment H0 summary by segment length L (frames) when a linear trend is removed from the whole run only, as in M1, or from every segment separately. The last four columns give the mean change at each halving, with the percentage of participants whose value fell in parentheses (339 participants). GSR: global signal regression.

| Processing | Parcels | Linear trend removed from | L = 75 | L = 150 | L = 300 | L = 600 | L = 1200 | 1200 to 600 | 600 to 300 | 300 to 150 | 150 to 75 |
|---|---|---|---|---|---|---|---|---|---|---|---|
| None | 360 | Run only | 0.7737 | 0.7915 | 0.7977 | 0.7944 | 0.8024 | −0.0081 (94%) | +0.0033 (43%) | −0.0062 (84%) | −0.0178 (97%) |
| None | 360 | Each segment | 0.8005 | 0.8086 | 0.8140 | 0.8136 | 0.8024 | +0.0112 (15%) | +0.0004 (59%) | −0.0054 (83%) | −0.0081 (79%) |
| None | 100 | Run only | 0.8319 | 0.8500 | 0.8579 | 0.8568 | 0.8654 | −0.0086 (95%) | +0.0011 (53%) | −0.0080 (86%) | −0.0181 (97%) |
| None | 100 | Each segment | 0.8574 | 0.8652 | 0.8721 | 0.8737 | 0.8654 | +0.0083 (25%) | −0.0016 (68%) | −0.0069 (88%) | −0.0078 (79%) |
| GSR | 360 | Run only | 0.9125 | 0.9408 | 0.9505 | 0.9467 | 0.9587 | −0.0119 (100%) | +0.0038 (42%) | −0.0097 (88%) | −0.0283 (100%) |
| GSR | 360 | Each segment | 0.9355 | 0.9587 | 0.9706 | 0.9722 | 0.9587 | +0.0135 (10%) | −0.0016 (71%) | −0.0118 (99%) | −0.0232 (100%) |
| GSR | 100 | Run only | 0.9861 | 1.0155 | 1.0274 | 1.0258 | 1.0386 | −0.0129 (100%) | +0.0016 (55%) | −0.0119 (91%) | −0.0294 (100%) |
| GSR | 100 | Each segment | 1.0069 | 1.0312 | 1.0454 | 1.0496 | 1.0386 | +0.0109 (21%) | −0.0042 (81%) | −0.0142 (99%) | −0.0243 (100%) |

**Table S22.** Experiment M3: equalising record length with matched window positions, for the same participants, visit assignment and windows as in M2 (100 parcels; 100 studies per cell; nominal false-change rate 0.0125). Truncated: the first frames of the longer window, as in M2 (Table S19). Matched: a sub-window of the same length at a random position inside the longer window. FC: studies with a false change / studies. Wilson 95%: interval for the matched false-change rate. Incr./decr.: false increases / false decreases (matched). Est.: mean over studies of visit 1 minus visit 0. The mean frame at the centre of the analysed window was 600/300, n = 40: 450 (visit 0) and 603 (visit 1) when truncated, 601 and 603 when matched; 600/300, n = 120: 451 (visit 0) and 604 (visit 1) when truncated, 602 and 604 when matched; 600/150, n = 40: 379 (visit 0) and 608 (visit 1) when truncated, 603 and 608 when matched; 600/150, n = 120: 377 (visit 0) and 596 (visit 1) when truncated, 602 and 596 when matched.

| Frames | n | Method | Trunc. FC | Trunc. est. | Matched FC | Wilson 95% | Incr./decr. | Matched est. |
|---|---|---|---|---|---|---|---|---|
| 600/300 | 40 | Paired | 1/100 | −0.0082 | 1/100 | 0.002–0.054 | 1/0 | +0.0028 |
| 600/300 | 40 | Pct | 2/100 | −0.0073 | 2/100 | 0.006–0.070 | 2/0 | +0.0043 |
| 600/300 | 40 | U2 | 4/100 | −0.0072 | 1/100 | 0.002–0.054 | 1/0 | +0.0043 |
| 600/300 | 40 | U4 | 2/100 | −0.0069 | 1/100 | 0.002–0.054 | 1/0 | +0.0043 |
| 600/300 | 40 | Brk | 4/100 | −0.0072 | 1/100 | 0.002–0.054 | 1/0 | +0.0043 |
| 600/300 | 120 | Paired | 5/100 | −0.0082 | 2/100 | 0.006–0.070 | 1/1 | +0.0009 |
| 600/300 | 120 | Pct | 7/100 | −0.0076 | 2/100 | 0.006–0.070 | 2/0 | +0.0023 |
| 600/300 | 120 | U2 | 6/100 | −0.0077 | 1/100 | 0.002–0.054 | 1/0 | +0.0024 |
| 600/300 | 120 | U4 | 4/100 | −0.0075 | 1/100 | 0.002–0.054 | 1/0 | +0.0025 |
| 600/300 | 120 | Brk | 6/100 | −0.0077 | 1/100 | 0.002–0.054 | 1/0 | +0.0024 |
| 600/150 | 40 | Paired | 6/100 | −0.0151 | 4/100 | 0.016–0.098 | 3/1 | +0.0037 |
| 600/150 | 40 | Pct | 9/100 | −0.0138 | 5/100 | 0.022–0.112 | 4/1 | +0.0034 |
| 600/150 | 40 | U2 | 7/100 | −0.0135 | 4/100 | 0.016–0.098 | 3/1 | +0.0034 |
| 600/150 | 40 | U4 | 3/100 | −0.0125 | 0/100 | 0.000–0.037 | 0/0 | +0.0030 |
| 600/150 | 40 | Brk | 7/100 | −0.0135 | 4/100 | 0.016–0.098 | 3/1 | +0.0034 |
| 600/150 | 120 | Paired | 11/100 | −0.0141 | 2/100 | 0.006–0.070 | 2/0 | +0.0033 |
| 600/150 | 120 | Pct | 13/100 | −0.0129 | 1/100 | 0.002–0.054 | 1/0 | +0.0040 |
| 600/150 | 120 | U2 | 13/100 | −0.0128 | 2/100 | 0.006–0.070 | 2/0 | +0.0042 |
| 600/150 | 120 | U4 | 7/100 | −0.0124 | 1/100 | 0.002–0.054 | 1/0 | +0.0040 |
| 600/150 | 120 | Brk | 13/100 | −0.0128 | 2/100 | 0.006–0.070 | 2/0 | +0.0042 |

**Table S23.** Experiment N1: change in five per-segment endpoints when the record is halved, in 339 HCP participants (360 parcels; four runs each, averaged within participant). Entries are the mean change over participants with the percentage of participants whose value fell in parentheses; the last column is the net change from the full run to 75-frame segments. Endpoints: H0 summary; mean and SD of the off-diagonal correlations *r*; mean distance, the mean over all edges of 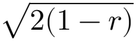; and the selection gap, mean distance minus the H0 summary, so that the H0 change equals the change in mean distance minus the change in the gap. Detrended: a linear trend removed from the whole run (as in M1), from every segment separately (as in M3), or from the whole run of 20 phase-randomised surrogates per run. GSR: global signal regression. t statistics are in the archived file N1a_halvings.csv.

| GSR | Detrended | Endpoint | 1200→600 | 600→300 | 300→150 | 150→75 | 1200→75 |
|---|---|---|---|---|---|---|---|
| No | Run | H0 | −0.0081 (94%) | +0.0033 (43%) | −0.0062 (84%) | −0.0178 (97%) | −0.0287 (89%) |
| No | Run | Mean r | −0.0042 (86%) | +0.0005 (42%) | −0.0037 (74%) | −0.0112 (96%) | −0.0185 (86%) |
| No | Run | SD of r | +0.0117 (0%) | +0.0005 (39%) | +0.0100 (11%) | +0.0212 (0%) | +0.0434 (3%) |
| No | Run | Mean distance | +0.0016 (43%) | −0.0012 (65%) | +0.0011 (47%) | +0.0058 (16%) | +0.0072 (36%) |
| No | Run | Gap | +0.0097 (1%) | −0.0045 (61%) | +0.0072 (15%) | +0.0235 (0%) | +0.0359 (6%) |
| No | Segment | H0 | +0.0112 (15%) | +0.0004 (59%) | −0.0054 (83%) | −0.0081 (79%) | −0.0020 (59%) |
| No | Segment | Mean r | +0.0018 (38%) | −0.0031 (65%) | −0.0088 (93%) | −0.0208 (98%) | −0.0308 (93%) |
| No | Segment | SD of r | −0.0058 (64%) | +0.0058 (15%) | +0.0137 (0%) | +0.0199 (0%) | +0.0335 (6%) |
| No | Segment | Mean distance | −0.0017 (62%) | +0.0013 (45%) | +0.0052 (16%) | +0.0147 (5%) | +0.0195 (16%) |
| No | Segment | Gap | −0.0129 (88%) | +0.0009 (34%) | +0.0106 (2%) | +0.0228 (0%) | +0.0214 (17%) |
| No | Surrogate | H0 | −0.0001 (62%) | −0.0016 (70%) | −0.0095 (95%) | −0.0203 (99%) | −0.0315 (94%) |
| No | Surrogate | Mean r | +0.0016 (28%) | +0.0014 (35%) | −0.0020 (65%) | −0.0087 (96%) | −0.0076 (65%) |
| No | Surrogate | SD of r | +0.0010 (31%) | +0.0033 (22%) | +0.0120 (1%) | +0.0225 (0%) | +0.0387 (3%) |
| No | Surrogate | Mean distance | −0.0017 (77%) | −0.0019 (74%) | −0.0003 (57%) | +0.0038 (25%) | −0.0001 (54%) |
| No | Surrogate | Gap | −0.0016 (56%) | −0.0003 (42%) | +0.0092 (7%) | +0.0241 (0%) | +0.0314 (7%) |
| Yes | Run | H0 | −0.0119 (100%) | +0.0038 (42%) | −0.0097 (88%) | −0.0283 (100%) | −0.0462 (97%) |
| Yes | Run | Mean r | −0.0000 (44%) | −0.0003 (74%) | −0.0002 (80%) | −0.0002 (76%) | −0.0008 (76%) |
| Yes | Run | SD of r | +0.0122 (0%) | +0.0001 (40%) | +0.0104 (9%) | +0.0214 (0%) | +0.0441 (4%) |
| Yes | Run | Mean distance | −0.0010 (99%) | +0.0003 (55%) | −0.0006 (86%) | −0.0018 (99%) | −0.0031 (91%) |
| Yes | Run | Gap | +0.0109 (0%) | −0.0035 (59%) | +0.0091 (12%) | +0.0265 (0%) | +0.0431 (3%) |
| Yes | Segment | H0 | +0.0145 (9%) | −0.0008 (65%) | −0.0110 (98%) | −0.0230 (100%) | −0.0202 (81%) |
| Yes | Segment | Mean r | −0.0005 (75%) | −0.0003 (77%) | −0.0002 (78%) | −0.0002 (76%) | −0.0011 (83%) |
| Yes | Segment | SD of r | −0.0075 (71%) | +0.0054 (14%) | +0.0131 (1%) | +0.0185 (0%) | +0.0295 (8%) |
| Yes | Segment | Mean distance | +0.0010 (25%) | −0.0002 (78%) | −0.0009 (95%) | −0.0014 (98%) | −0.0015 (83%) |
| Yes | Segment | Gap | −0.0136 (93%) | +0.0006 (36%) | +0.0101 (3%) | +0.0216 (0%) | +0.0188 (18%) |
| Yes | Surrogate | H0 | +0.0010 (53%) | −0.0004 (62%) | −0.0118 (96%) | −0.0294 (100%) | −0.0406 (96%) |
| Yes | Surrogate | Mean r | −0.0002 (77%) | −0.0002 (82%) | −0.0002 (87%) | −0.0002 (87%) | −0.0008 (87%) |
| Yes | Surrogate | SD of r | +0.0009 (32%) | +0.0028 (26%) | +0.0120 (2%) | +0.0226 (0%) | +0.0382 (5%) |
| Yes | Surrogate | Mean distance | +0.0001 (62%) | +0.0000 (66%) | −0.0007 (91%) | −0.0018 (99%) | −0.0024 (88%) |
| Yes | Surrogate | Gap | −0.0009 (48%) | +0.0004 (38%) | +0.0111 (2%) | +0.0276 (0%) | +0.0382 (4%) |

**Table S24a.** Experiment N1: H0 change adjusted for the change in mean correlation. For each comparison the per-participant H0 change was regressed on the per-participant change in mean correlation across the 339 participants; the intercept is the H0 change expected with no change in mean correlation, with its t statistic (337 df). 360 parcels. GSR: global signal regression.

| Processing | Trend removed from | Change (frames) | H0 change | Mean-correlation change | Regression slope | r | H0 change at zero mean-correlation change | t |
|---|---|---|---|---|---|---|---|---|
| None | Run | 300 to 150 | −0.0062 | −0.0037 | −0.40 | −0.35 | −0.0077 | −17.2 |
| None | Run | 150 to 75 | −0.0178 | −0.0112 | −0.66 | −0.73 | −0.0251 | −53.0 |
| None | Run | 1,200 to 75 | −0.0287 | −0.0185 | −0.45 | −0.45 | −0.0370 | −26.8 |
| None | Each segment | 300 to 150 | −0.0054 | −0.0088 | −0.62 | −0.74 | −0.0109 | −30.0 |
| None | Each segment | 150 to 75 | −0.0081 | −0.0208 | −0.71 | −0.88 | −0.0230 | −43.9 |
| None | Each segment | 1,200 to 75 | −0.0020 | −0.0308 | −0.51 | −0.55 | −0.0176 | −10.0 |
| GSR | Run | 300 to 150 | −0.0097 | −0.0002 | −3.33 | −0.32 | −0.0105 | −26.6 |
| GSR | Run | 150 to 75 | −0.0283 | −0.0002 | −3.40 | −0.23 | −0.0289 | −87.7 |
| GSR | Run | 1,200 to 75 | −0.0462 | −0.0008 | −3.21 | −0.32 | −0.0486 | −45.0 |
| GSR | Each segment | 300 to 150 | −0.0110 | −0.0002 | −3.61 | −0.26 | −0.0116 | −40.4 |
| GSR | Each segment | 150 to 75 | −0.0230 | −0.0002 | −4.53 | −0.26 | −0.0237 | −64.0 |
| GSR | Each segment | 1,200 to 75 | −0.0202 | −0.0011 | −3.13 | −0.33 | −0.0236 | −17.9 |

**Table S24b.** Experiment N1: drift within the run. Slopes per 100 frames of each endpoint across the eight consecutive 150-frame segments of a run (whole-run detrending), mean over 339 participants with the t statistic (338 df) in parentheses; correlation across participants of the H0 and mean-correlation slopes; and the intercept of the regression of the H0 slope on the mean-correlation slope.

| Processing | Parcels | H0 summary | Mean correlation | Selection gap | Mean distance | Correlation of H0 and mean-correlation slopes | H0 slope at zero mean-correlation slope |
|---|---|---|---|---|---|---|---|
| GSR | 100 | −0.0023 (−14.7) | +0.0000 (0.5) | +0.0022 (15.2) | −0.0001 (−6.3) | −0.15 | −0.0023 |
| GSR | 360 | −0.0021 (−13.8) | +0.0000 (1.1) | +0.0020 (14.3) | −0.0001 (−5.6) | −0.20 | −0.0021 |
| None | 100 | −0.0062 (−17.7) | +0.0062 (14.6) | +0.0006 (4.4) | −0.0056 (−14.8) | −0.93 | −0.0014 |
| None | 360 | −0.0057 (−17.5) | +0.0062 (14.7) | +0.0001 (1.0) | −0.0056 (−14.8) | −0.92 | −0.0013 |

**Table S25.** Experiment N1: properties of the distributed time series (339 participants × 4 runs). The release contains no description of its preprocessing; these properties constrain it. Power shares are fractions of total Welch power (256-frame segments, repetition time 0.72 s).

| Property (median over the parcels of a run) | Median over runs | Interquartile range |
|---|---|---|
| Mean raw value of a parcel series | 10709 | 10532–10898 |
| SD of a parcel series (raw units) | 77.6 | 68.0–89.3 |
| Variance removed by a linear trend | 0.119 | 0.073–0.181 |
| Lag-1 autocorrelation | 0.697 | 0.620–0.757 |
| SD of the global signal (run-standardised series) | 0.502 | 0.427–0.585 |
| Power below 0.01 Hz | 0.075 | 0.059–0.098 |
| Power 0.01–0.08 Hz | 0.466 | 0.393–0.542 |
| Power 0.08–0.2 Hz | 0.151 | 0.126–0.179 |
| Power 0.2–0.69 Hz (Nyquist) | 0.263 | 0.205–0.323 |

**Table S26.**
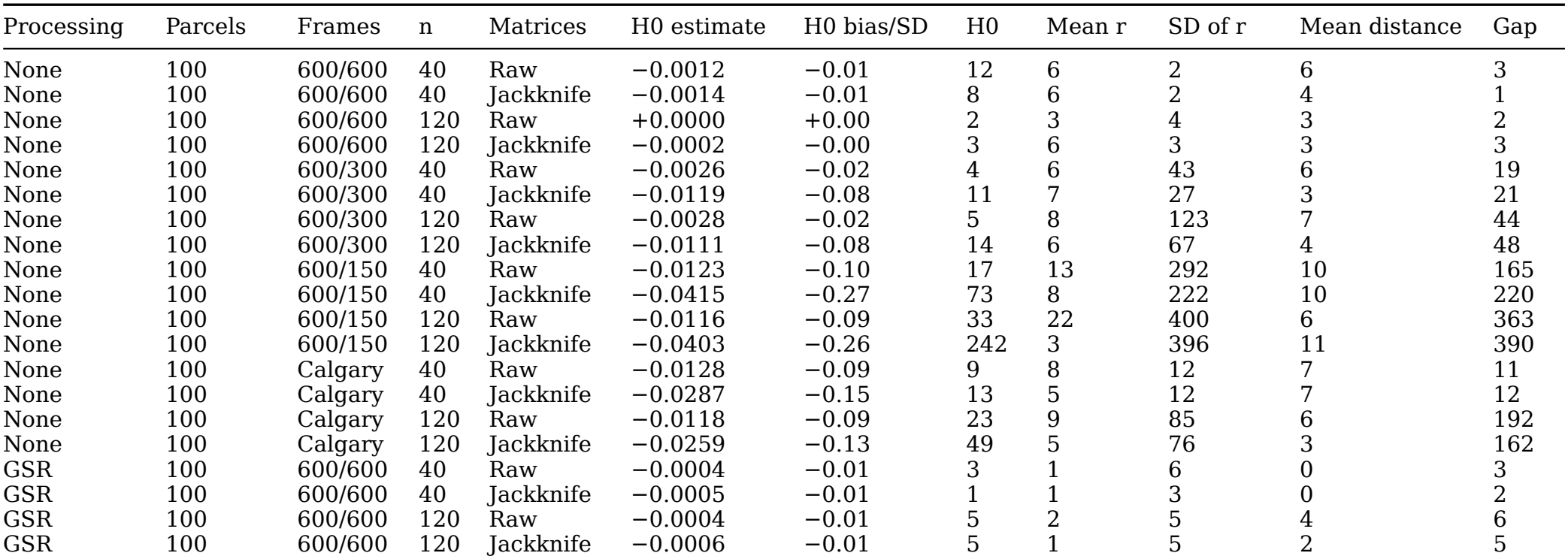
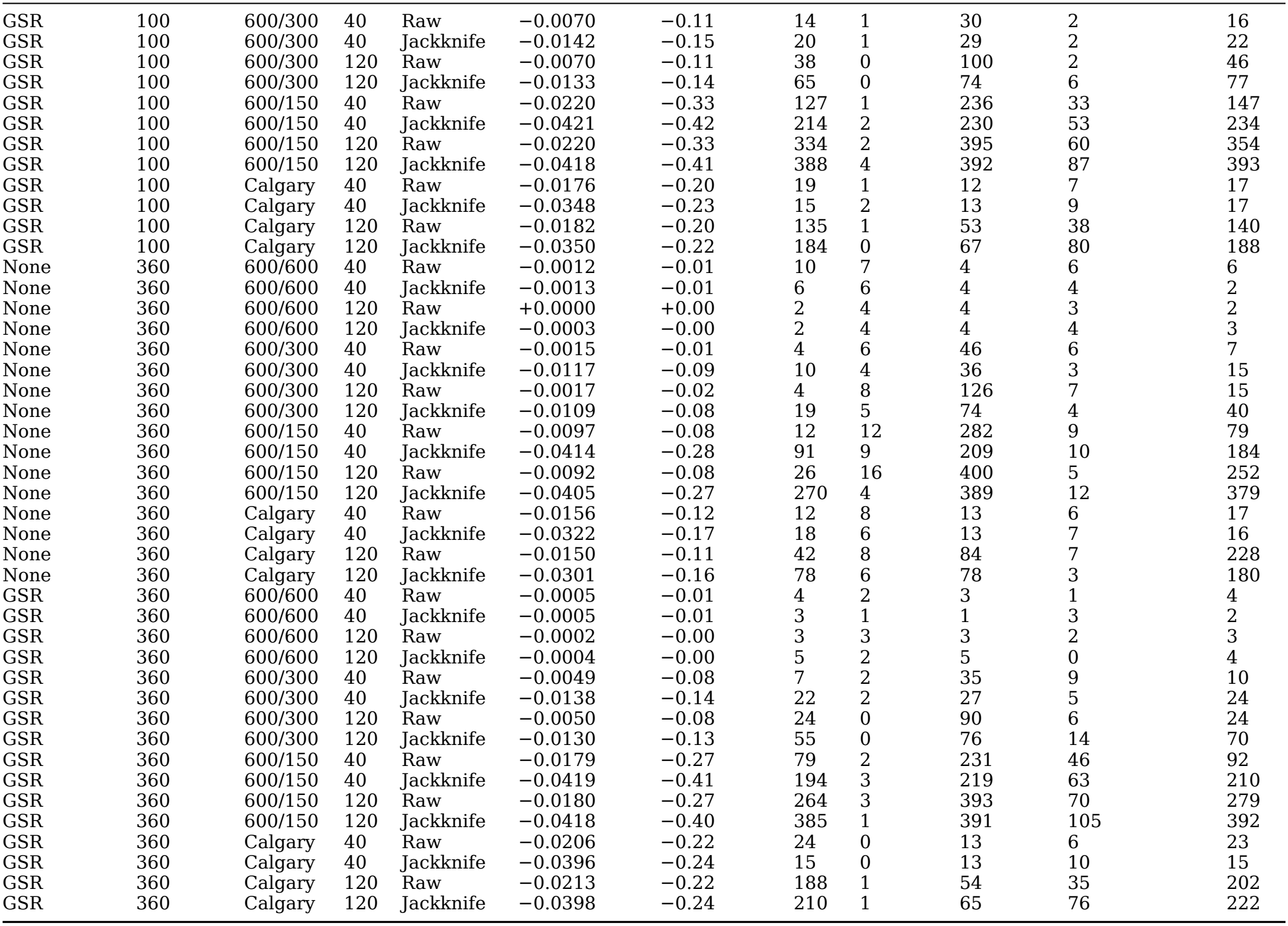
Experiment N2: per-participant paired analyses of five endpoints in the null studies of M2, with the same participants, visit assignment and windows (400 studies per cell; the first 100 are those of M2). Entries under the endpoint names are the numbers of studies, of 400, in which the paired interval at level 0.9875 excluded zero (nominal 5). H0 estimate: mean over studies of the mean paired change (visit 1 minus visit 0; visit 1 is the shorter record in the 600/300 and 600/150 cells). H0 bias/SD: that mean divided by the mean per-participant SD of the change. Matrices: sample correlations of the windows, or split-record jackknife matrices. GSR: global signal regression. Studies draw from one fixed pool of participants; given the pool they are independent replicates.

**Table S27.** Experiment N4: the null test of M2 (Table S19) repeated on series from which the global signal had been regressed, with the same code, participants, visit assignment and windows (100 parcels; 200 studies per cell, of which the first 100 use the windows of M2; nominal false-change rate 0.0125). Columns as in Table S19. Truncated: both windows cut to the first frames of each, up to the length of the shorter, without matching positions in the run.

| Frames | n | Matrices | Method | False change | Wilson 95% | Incr. / decr. | Mean estimate |
|---|---|---|---|---|---|---|---|
| 600/600 | 40 | Raw | Paired | 1/200 | 0.001–0.028 | 1 / 0 | −0.0009 |
| 600/600 | 40 | Raw | Pct | 4/200 | 0.008–0.050 | 3 / 1 | −0.0005 |
| 600/600 | 40 | Raw | U2 | 1/200 | 0.001–0.028 | 0 / 1 | −0.0005 |
| 600/600 | 40 | Raw | U4 | 1/200 | 0.001–0.028 | 0 / 1 | −0.0004 |
| 600/600 | 40 | Raw | Brk | 1/200 | 0.001–0.028 | 0 / 1 | −0.0005 |
| 600/600 | 40 | Jackknife | Paired | 0/200 | 0.000–0.019 | 0 / 0 | −0.0013 |
| 600/600 | 40 | Jackknife | Pct | 5/200 | 0.011–0.057 | 4 / 1 | −0.0005 |
| 600/600 | 40 | Jackknife | U2 | 3/200 | 0.005–0.043 | 2 / 1 | −0.0005 |
| 600/600 | 40 | Jackknife | U4 | 0/200 | 0.000–0.019 | 0 / 0 | −0.0004 |
| 600/600 | 40 | Jackknife | Brk | 3/200 | 0.005–0.043 | 2 / 1 | −0.0005 |
| 600/600 | 40 | Truncated | Paired | 1/200 | 0.001–0.028 | 1 / 0 | −0.0009 |
| 600/600 | 40 | Truncated | Pct | 4/200 | 0.008–0.050 | 3 / 1 | −0.0005 |
| 600/600 | 40 | Truncated | U2 | 3/200 | 0.005–0.043 | 2 / 1 | −0.0005 |
| 600/600 | 40 | Truncated | U4 | 1/200 | 0.001–0.028 | 0 / 1 | −0.0004 |
| 600/600 | 40 | Truncated | Brk | 3/200 | 0.005–0.043 | 2 / 1 | −0.0005 |
| 600/600 | 120 | Raw | Paired | 3/200 | 0.005–0.043 | 1 / 2 | +0.0000 |
| 600/600 | 120 | Raw | Pct | 2/200 | 0.003–0.036 | 0 / 2 | −0.0000 |
| 600/600 | 120 | Raw | U2 | 4/200 | 0.008–0.050 | 1 / 3 | −0.0001 |
| 600/600 | 120 | Raw | U4 | 2/200 | 0.003–0.036 | 0 / 2 | −0.0000 |
| 600/600 | 120 | Raw | Brk | 4/200 | 0.008–0.050 | 1 / 3 | −0.0001 |
| 600/600 | 120 | Jackknife | Paired | 2/200 | 0.003–0.036 | 1 / 1 | +0.0002 |
| 600/600 | 120 | Jackknife | Pct | 4/200 | 0.008–0.050 | 2 / 2 | +0.0000 |
| 600/600 | 120 | Jackknife | U2 | 2/200 | 0.003–0.036 | 0 / 2 | +0.0000 |
| 600/600 | 120 | Jackknife | U4 | 2/200 | 0.003–0.036 | 0 / 2 | +0.0000 |
| 600/600 | 120 | Jackknife | Brk | 2/200 | 0.003–0.036 | 0 / 2 | +0.0000 |
| 600/600 | 120 | Truncated | Paired | 3/200 | 0.005–0.043 | 1 / 2 | +0.0000 |
| 600/600 | 120 | Truncated | Pct | 3/200 | 0.005–0.043 | 0 / 3 | −0.0000 |
| 600/600 | 120 | Truncated | U2 | 2/200 | 0.003–0.036 | 0 / 2 | −0.0000 |
| 600/600 | 120 | Truncated | U4 | 2/200 | 0.003–0.036 | 0 / 2 | +0.0000 |
| 600/600 | 120 | Truncated | Brk | 2/200 | 0.003–0.036 | 0 / 2 | −0.0000 |
| 600/300 | 40 | Raw | Paired | 7/200 | 0.017–0.070 | 0 / 7 | −0.0073 |
| 600/300 | 40 | Raw | Pct | 6/200 | 0.014–0.064 | 6 / 0 | +0.0036 |
| 600/300 | 40 | Raw | U2 | 7/200 | 0.017–0.070 | 7 / 0 | +0.0044 |
| 600/300 | 40 | Raw | U4 | 4/200 | 0.008–0.050 | 4 / 0 | +0.0046 |
| 600/300 | 40 | Raw | Brk | 7/200 | 0.017–0.070 | 7 / 0 | +0.0044 |
| 600/300 | 40 | Jackknife | Paired | 9/200 | 0.024–0.083 | 0 / 9 | −0.0143 |
| 600/300 | 40 | Jackknife | Pct | 5/200 | 0.011–0.057 | 2 / 3 | +0.0008 |
| 600/300 | 40 | Jackknife | U2 | 2/200 | 0.003–0.036 | 2 / 0 | +0.0019 |
| 600/300 | 40 | Jackknife | U4 | 2/200 | 0.003–0.036 | 2 / 0 | +0.0023 |
| 600/300 | 40 | Jackknife | Brk | 3/200 | 0.005–0.043 | 2 / 1 | +0.0019 |
| 600/300 | 40 | Truncated | Paired | 3/200 | 0.005–0.043 | 0 / 3 | −0.0037 |
| 600/300 | 40 | Truncated | Pct | 5/200 | 0.011–0.057 | 0 / 5 | −0.0027 |
| 600/300 | 40 | Truncated | U2 | 4/200 | 0.008–0.050 | 0 / 4 | −0.0027 |
| 600/300 | 40 | Truncated | U4 | 3/200 | 0.005–0.043 | 0 / 3 | −0.0026 |
| 600/300 | 40 | Truncated | Brk | 5/200 | 0.011–0.057 | 0 / 5 | −0.0027 |
| 600/300 | 120 | Raw | Paired | 20/200 | 0.066–0.149 | 0 / 20 | −0.0070 |
| 600/300 | 120 | Raw | Pct | 21/200 | 0.070–0.155 | 21 / 0 | +0.0043 |
| 600/300 | 120 | Raw | U2 | 24/200 | 0.082–0.172 | 24 / 0 | +0.0045 |
| 600/300 | 120 | Raw | U4 | 23/200 | 0.078–0.167 | 23 / 0 | +0.0047 |
| 600/300 | 120 | Raw | Brk | 24/200 | 0.082–0.172 | 24 / 0 | +0.0045 |
| 600/300 | 120 | Jackknife | Paired | 33/200 | 0.120–0.223 | 0 / 33 | −0.0132 |
| 600/300 | 120 | Jackknife | Pct | 7/200 | 0.017–0.070 | 7 / 0 | +0.0018 |
| 600/300 | 120 | Jackknife | U2 | 4/200 | 0.008–0.050 | 4 / 0 | +0.0022 |
| 600/300 | 120 | Jackknife | U4 | 4/200 | 0.008–0.050 | 4 / 0 | +0.0024 |
| 600/300 | 120 | Jackknife | Brk | 4/200 | 0.008–0.050 | 4 / 0 | +0.0022 |
| 600/300 | 120 | Truncated | Paired | 7/200 | 0.017–0.070 | 0 / 7 | −0.0033 |
| 600/300 | 120 | Truncated | Pct | 3/200 | 0.005–0.043 | 0 / 3 | −0.0024 |
| 600/300 | 120 | Truncated | U2 | 3/200 | 0.005–0.043 | 0 / 3 | −0.0024 |
| 600/300 | 120 | Truncated | U4 | 2/200 | 0.003–0.036 | 0 / 2 | −0.0023 |
| 600/300 | 120 | Truncated | Brk | 3/200 | 0.005–0.043 | 0 / 3 | −0.0024 |
| 600/150 | 40 | Raw | Paired | 59/200 | 0.236–0.362 | 0 / 59 | −0.0216 |
| 600/150 | 40 | Raw | Pct | 27/200 | 0.094–0.189 | 27 / 0 | +0.0104 |
| 600/150 | 40 | Raw | U2 | 40/200 | 0.150–0.261 | 40 / 0 | +0.0124 |
| 600/150 | 40 | Raw | U4 | 34/200 | 0.124–0.228 | 34 / 0 | +0.0130 |
| 600/150 | 40 | Raw | Brk | 40/200 | 0.150–0.261 | 40 / 0 | +0.0124 |
| 600/150 | 40 | Jackknife | Paired | 94/200 | 0.402–0.539 | 0 / 94 | −0.0410 |
| 600/150 | 40 | Jackknife | Pct | 4/200 | 0.008–0.050 | 2 / 2 | +0.0009 |
| 600/150 | 40 | Jackknife | U2 | 2/200 | 0.003–0.036 | 2 / 0 | +0.0035 |
| 600/150 | 40 | Jackknife | U4 | 2/200 | 0.003–0.036 | 2 / 0 | +0.0048 |
| 600/150 | 40 | Jackknife | Brk | 2/200 | 0.003–0.036 | 2 / 0 | +0.0036 |
| 600/150 | 40 | Truncated | Paired | 4/200 | 0.008–0.050 | 1 / 3 | −0.0054 |
| 600/150 | 40 | Truncated | Pct | 8/200 | 0.020–0.077 | 1 / 7 | −0.0037 |
| 600/150 | 40 | Truncated | U2 | 5/200 | 0.011–0.057 | 0 / 5 | −0.0036 |
| 600/150 | 40 | Truncated | U4 | 4/200 | 0.008–0.050 | 0 / 4 | −0.0035 |
| 600/150 | 40 | Truncated | Brk | 5/200 | 0.011–0.057 | 0 / 5 | −0.0036 |
| 600/150 | 120 | Raw | Paired | 162/200 | 0.750–0.858 | 0 / 162 | −0.0218 |
| 600/150 | 120 | Raw | Pct | 100/200 | 0.431–0.569 | 100 / 0 | +0.0111 |
| 600/150 | 120 | Raw | U2 | 114/200 | 0.501–0.637 | 114 / 0 | +0.0118 |
| 600/150 | 120 | Raw | U4 | 110/200 | 0.481–0.617 | 110 / 0 | +0.0121 |
| 600/150 | 120 | Raw | Brk | 114/200 | 0.501–0.637 | 114 / 0 | +0.0117 |
| 600/150 | 120 | Jackknife | Paired | 195/200 | 0.943–0.989 | 0 / 195 | −0.0415 |
| 600/150 | 120 | Jackknife | Pct | 5/200 | 0.011–0.057 | 4 / 1 | +0.0019 |
| 600/150 | 120 | Jackknife | U2 | 5/200 | 0.011–0.057 | 5 / 0 | +0.0029 |
| 600/150 | 120 | Jackknife | U4 | 5/200 | 0.011–0.057 | 5 / 0 | +0.0034 |
| 600/150 | 120 | Jackknife | Brk | 5/200 | 0.011–0.057 | 5 / 0 | +0.0029 |
| 600/150 | 120 | Truncated | Paired | 8/200 | 0.020–0.077 | 0 / 8 | −0.0049 |
| 600/150 | 120 | Truncated | Pct | 14/200 | 0.042–0.114 | 0 / 14 | −0.0034 |
| 600/150 | 120 | Truncated | U2 | 10/200 | 0.027–0.090 | 0 / 10 | −0.0033 |
| 600/150 | 120 | Truncated | U4 | 6/200 | 0.014–0.064 | 0 / 6 | −0.0033 |
| 600/150 | 120 | Truncated | Brk | 10/200 | 0.027–0.090 | 0 / 10 | −0.0033 |
| Calgary | 40 | Raw | Paired | 9/200 | 0.024–0.083 | 0 / 9 | −0.0166 |
| Calgary | 40 | Raw | Pct | 10/200 | 0.027–0.090 | 10 / 0 | +0.0068 |
| Calgary | 40 | Raw | U2 | 10/200 | 0.027–0.090 | 10 / 0 | +0.0090 |
| Calgary | 40 | Raw | U4 | 10/200 | 0.027–0.090 | 10 / 0 | +0.0092 |
| Calgary | 40 | Raw | Brk | 10/200 | 0.027–0.090 | 10 / 0 | +0.0087 |
| Calgary | 40 | Jackknife | Paired | 9/200 | 0.024–0.083 | 0 / 9 | −0.0331 |
| Calgary | 40 | Jackknife | Pct | 6/200 | 0.014–0.064 | 5 / 1 | +0.0048 |
| Calgary | 40 | Jackknife | U2 | 9/200 | 0.024–0.083 | 9 / 0 | +0.0080 |
| Calgary | 40 | Jackknife | U4 | 7/200 | 0.017–0.070 | 7 / 0 | +0.0109 |
| Calgary | 40 | Jackknife | Brk | 8/200 | 0.020–0.077 | 8 / 0 | +0.0078 |
| Calgary | 40 | Truncated | Paired | 1/200 | 0.001–0.028 | 1 / 0 | +0.0009 |
| Calgary | 40 | Truncated | Pct | 2/200 | 0.003–0.036 | 2 / 0 | +0.0005 |
| Calgary | 40 | Truncated | U2 | 1/200 | 0.001–0.028 | 1 / 0 | +0.0005 |
| Calgary | 40 | Truncated | U4 | 1/200 | 0.001–0.028 | 1 / 0 | +0.0003 |
| Calgary | 40 | Truncated | Brk | 1/200 | 0.001–0.028 | 1 / 0 | +0.0005 |
| Calgary | 120 | Raw | Paired | 73/200 | 0.301–0.434 | 0 / 73 | −0.0182 |
| Calgary | 120 | Raw | Pct | 23/200 | 0.078–0.167 | 23 / 0 | +0.0072 |
| Calgary | 120 | Raw | U2 | 28/200 | 0.099–0.195 | 28 / 0 | +0.0079 |
| Calgary | 120 | Raw | U4 | 21/200 | 0.070–0.155 | 21 / 0 | +0.0080 |
| Calgary | 120 | Raw | Brk | 27/200 | 0.094–0.189 | 27 / 0 | +0.0078 |
| Calgary | 120 | Jackknife | Paired | 92/200 | 0.392–0.529 | 0 / 92 | −0.0349 |
| Calgary | 120 | Jackknife | Pct | 7/200 | 0.017–0.070 | 7 / 0 | +0.0060 |
| Calgary | 120 | Jackknife | U2 | 10/200 | 0.027–0.090 | 10 / 0 | +0.0072 |
| Calgary | 120 | Jackknife | U4 | 9/200 | 0.024–0.083 | 9 / 0 | +0.0078 |
| Calgary | 120 | Jackknife | Brk | 8/200 | 0.020–0.077 | 8 / 0 | +0.0071 |
| Calgary | 120 | Truncated | Paired | 2/200 | 0.003–0.036 | 0 / 2 | +0.0005 |
| Calgary | 120 | Truncated | Pct | 1/200 | 0.001–0.028 | 0 / 1 | +0.0003 |
| Calgary | 120 | Truncated | U2 | 1/200 | 0.001–0.028 | 0 / 1 | +0.0003 |
| Calgary | 120 | Truncated | U4 | 1/200 | 0.001–0.028 | 0 / 1 | +0.0002 |
| Calgary | 120 | Truncated | Brk | 1/200 | 0.001–0.028 | 0 / 1 | +0.0003 |

**Table S28.** Experiment N3: plasmode simulation with the heterogeneity of 339 HCP participants (100 parcels; each participant’s own day-specific correlation matrices and lag-1 autocorrelations as truths; 200 replicates per cell; nominal coverage 0.9875). δ: size of the planted change, a blend of visit 1 toward a block-structured correlation matrix. True change: the group estimand, the change in the H0 summary of the population-mean matrix, for the group-level intervals, and the paired estimand, the mean change in individual H0 summaries, for the paired interval; both are zero at δ = 0 (paired estimands: +0.0101 at δ = 0.05 and +0.0282 at δ = 0.15). Methods: Paired, the per-participant paired interval on raw matrices; U2 and U4, the SIMEX unions, on raw matrices or on jackknife (jk) matrices. Truth: the estimand of the method. Cover: coverage. Right: proportion of intervals excluding zero on the side of the true change. Wrong: proportion excluding zero on the opposite side, or excluding zero when δ = 0. Width: median interval width.

| δ | Frames | n | Method | Truth | Bias | Cover | Right | Wrong | Width |
|---|---|---|---|---|---|---|---|---|---|
| 0.00 | 600/600 | 40 | Paired | +0.0000 | −0.0003 | 0.985 | – | 0.015 | 0.0702 |
| 0.00 | 600/600 | 40 | U2 | +0.0000 | −0.0002 | 0.980 | – | 0.020 | 0.0600 |
| 0.00 | 600/600 | 40 | U2 jk | +0.0000 | −0.0001 | 0.965 | – | 0.035 | 0.0607 |
| 0.00 | 600/600 | 40 | U4 jk | +0.0000 | −0.0001 | 0.985 | – | 0.015 | 0.0661 |
| 0.00 | 600/600 | 120 | Paired | +0.0000 | −0.0001 | 0.985 | – | 0.015 | 0.0397 |
| 0.00 | 600/600 | 120 | U2 | +0.0000 | +0.0000 | 0.985 | – | 0.015 | 0.0354 |
| 0.00 | 600/600 | 120 | U2 jk | +0.0000 | +0.0003 | 0.990 | – | 0.010 | 0.0356 |
| 0.00 | 600/600 | 120 | U4 jk | +0.0000 | +0.0002 | 0.990 | – | 0.010 | 0.0379 |
| 0.00 | 600/600 | 240 | Paired | +0.0000 | +0.0000 | 0.980 | – | 0.020 | 0.0281 |
| 0.00 | 600/600 | 240 | U2 | +0.0000 | +0.0000 | 0.970 | – | 0.030 | 0.0252 |
| 0.00 | 600/600 | 240 | U2 jk | +0.0000 | +0.0000 | 0.975 | – | 0.025 | 0.0256 |
| 0.00 | 600/600 | 240 | U4 jk | +0.0000 | −0.0000 | 0.990 | – | 0.010 | 0.0268 |
| 0.00 | 600/150 | 40 | Paired | +0.0000 | −0.0400 | 0.425 | – | 0.575 | 0.0735 |
| 0.00 | 600/150 | 40 | U2 | +0.0000 | +0.0043 | 0.985 | – | 0.015 | 0.0661 |
| 0.00 | 600/150 | 40 | U2 jk | +0.0000 | +0.0022 | 0.985 | – | 0.015 | 0.0678 |
| 0.00 | 600/150 | 40 | U4 jk | +0.0000 | +0.0054 | 0.990 | – | 0.010 | 0.0758 |
| 0.00 | 600/150 | 120 | Paired | +0.0000 | −0.0397 | 0.015 | – | 0.985 | 0.0418 |
| 0.00 | 600/150 | 120 | U2 | +0.0000 | +0.0032 | 0.990 | – | 0.010 | 0.0376 |
| 0.00 | 600/150 | 120 | U2 jk | +0.0000 | +0.0009 | 0.980 | – | 0.020 | 0.0383 |
| 0.00 | 600/150 | 120 | U4 jk | +0.0000 | +0.0025 | 1.000 | – | 0.000 | 0.0425 |
| 0.00 | 600/150 | 240 | Paired | +0.0000 | −0.0403 | 0.000 | – | 1.000 | 0.0292 |
| 0.00 | 600/150 | 240 | U2 | +0.0000 | +0.0023 | 0.990 | – | 0.010 | 0.0263 |
| 0.00 | 600/150 | 240 | U2 jk | +0.0000 | +0.0000 | 0.995 | – | 0.005 | 0.0272 |
| 0.00 | 600/150 | 240 | U4 jk | +0.0000 | +0.0009 | 1.000 | – | 0.000 | 0.0297 |
| 0.00 | 240/120 | 40 | Paired | +0.0000 | −0.0300 | 0.705 | – | 0.295 | 0.0756 |
| 0.00 | 240/120 | 40 | U2 | +0.0000 | +0.0041 | 0.960 | – | 0.040 | 0.0669 |
| 0.00 | 240/120 | 40 | U2 jk | +0.0000 | +0.0029 | 0.975 | – | 0.025 | 0.0690 |
| 0.00 | 240/120 | 40 | U4 jk | +0.0000 | +0.0062 | 0.980 | – | 0.020 | 0.0789 |
| 0.00 | 240/120 | 120 | Paired | +0.0000 | −0.0313 | 0.115 | – | 0.885 | 0.0428 |
| 0.00 | 240/120 | 120 | U2 | +0.0000 | +0.0022 | 0.975 | – | 0.025 | 0.0385 |
| 0.00 | 240/120 | 120 | U2 jk | +0.0000 | +0.0006 | 0.975 | – | 0.025 | 0.0405 |
| 0.00 | 240/120 | 120 | U4 jk | +0.0000 | +0.0021 | 0.985 | – | 0.015 | 0.0446 |
| 0.00 | 240/120 | 240 | Paired | +0.0000 | −0.0306 | 0.005 | – | 0.995 | 0.0302 |
| 0.00 | 240/120 | 240 | U2 | +0.0000 | +0.0025 | 0.975 | – | 0.025 | 0.0274 |
| 0.00 | 240/120 | 240 | U2 jk | +0.0000 | +0.0009 | 0.975 | – | 0.025 | 0.0282 |
| 0.00 | 240/120 | 240 | U4 jk | +0.0000 | +0.0018 | 0.985 | – | 0.015 | 0.0308 |
| 0.05 | 600/600 | 40 | Paired | +0.0101 | −0.0012 | 0.995 | 0.020 | 0.000 | 0.0689 |
| 0.05 | 600/600 | 40 | U2 | +0.0044 | +0.0000 | 0.980 | 0.015 | 0.015 | 0.0590 |
| 0.05 | 600/600 | 40 | U2 jk | +0.0044 | −0.0001 | 0.975 | 0.015 | 0.010 | 0.0594 |
| 0.05 | 600/600 | 40 | U4 jk | +0.0044 | −0.0004 | 0.980 | 0.010 | 0.000 | 0.0649 |
| 0.05 | 600/600 | 120 | Paired | +0.0101 | −0.0006 | 0.995 | 0.105 | 0.000 | 0.0387 |
| 0.05 | 600/600 | 120 | U2 | +0.0044 | +0.0002 | 1.000 | 0.030 | 0.000 | 0.0348 |
| 0.05 | 600/600 | 120 | U2 jk | +0.0044 | +0.0001 | 0.995 | 0.025 | 0.000 | 0.0350 |
| 0.05 | 600/600 | 120 | U4 jk | +0.0044 | −0.0001 | 1.000 | 0.020 | 0.000 | 0.0371 |
| 0.05 | 600/600 | 240 | Paired | +0.0101 | −0.0011 | 0.980 | 0.205 | 0.000 | 0.0273 |
| 0.05 | 600/600 | 240 | U2 | +0.0044 | −0.0004 | 0.980 | 0.045 | 0.000 | 0.0246 |
| 0.05 | 600/600 | 240 | U2 jk | +0.0044 | −0.0004 | 0.980 | 0.050 | 0.000 | 0.0247 |
| 0.05 | 600/600 | 240 | U4 jk | +0.0044 | −0.0005 | 0.985 | 0.025 | 0.000 | 0.0261 |
| 0.05 | 600/150 | 40 | Paired | +0.0101 | −0.0418 | 0.340 | 0.000 | 0.370 | 0.0718 |
| 0.05 | 600/150 | 40 | U2 | +0.0044 | +0.0049 | 0.980 | 0.045 | 0.000 | 0.0638 |
| 0.05 | 600/150 | 40 | U2 jk | +0.0044 | +0.0029 | 0.985 | 0.035 | 0.000 | 0.0655 |
| 0.05 | 600/150 | 40 | U4 jk | +0.0044 | +0.0057 | 0.990 | 0.025 | 0.000 | 0.0731 |
| 0.05 | 600/150 | 120 | Paired | +0.0101 | −0.0430 | 0.000 | 0.000 | 0.950 | 0.0406 |
| 0.05 | 600/150 | 120 | U2 | +0.0044 | +0.0025 | 0.980 | 0.075 | 0.000 | 0.0372 |
| 0.05 | 600/150 | 120 | U2 jk | +0.0044 | +0.0001 | 0.995 | 0.035 | 0.000 | 0.0377 |
| 0.05 | 600/150 | 120 | U4 jk | +0.0044 | +0.0015 | 0.995 | 0.030 | 0.000 | 0.0418 |
| 0.05 | 600/150 | 240 | Paired | +0.0101 | −0.0425 | 0.000 | 0.000 | 1.000 | 0.0287 |
| 0.05 | 600/150 | 240 | U2 | +0.0044 | +0.0030 | 0.985 | 0.135 | 0.000 | 0.0262 |
| 0.05 | 600/150 | 240 | U2 jk | +0.0044 | +0.0006 | 0.990 | 0.065 | 0.000 | 0.0269 |
| 0.05 | 600/150 | 240 | U4 jk | +0.0044 | +0.0015 | 0.995 | 0.055 | 0.000 | 0.0292 |
| 0.05 | 240/120 | 40 | Paired | +0.0101 | −0.0337 | 0.595 | 0.000 | 0.190 | 0.0741 |
| 0.05 | 240/120 | 40 | U2 | +0.0044 | +0.0038 | 0.980 | 0.035 | 0.000 | 0.0645 |
| 0.05 | 240/120 | 40 | U2 jk | +0.0044 | +0.0024 | 0.980 | 0.030 | 0.000 | 0.0681 |
| 0.05 | 240/120 | 40 | U4 jk | +0.0044 | +0.0054 | 0.990 | 0.020 | 0.000 | 0.0765 |
| 0.05 | 240/120 | 120 | Paired | +0.0101 | −0.0340 | 0.060 | 0.000 | 0.655 | 0.0422 |
| 0.05 | 240/120 | 120 | U2 | +0.0044 | +0.0027 | 0.995 | 0.060 | 0.000 | 0.0377 |
| 0.05 | 240/120 | 120 | U2 jk | +0.0044 | +0.0010 | 0.995 | 0.025 | 0.000 | 0.0400 |
| 0.05 | 240/120 | 120 | U4 jk | +0.0044 | +0.0023 | 0.995 | 0.015 | 0.000 | 0.0434 |
| 0.05 | 240/120 | 240 | Paired | +0.0101 | −0.0336 | 0.000 | 0.000 | 0.910 | 0.0295 |
| 0.05 | 240/120 | 240 | U2 | +0.0044 | +0.0029 | 0.965 | 0.160 | 0.000 | 0.0268 |
| 0.05 | 240/120 | 240 | U2 jk | +0.0044 | +0.0011 | 0.990 | 0.070 | 0.000 | 0.0280 |
| 0.05 | 240/120 | 240 | U4 jk | +0.0044 | +0.0020 | 1.000 | 0.060 | 0.000 | 0.0304 |
| 0.15 | 600/600 | 40 | Paired | +0.0282 | −0.0021 | 0.995 | 0.290 | 0.000 | 0.0659 |
| 0.15 | 600/600 | 40 | U2 | +0.0125 | +0.0001 | 0.995 | 0.085 | 0.000 | 0.0570 |
| 0.15 | 600/600 | 40 | U2 jk | +0.0125 | +0.0001 | 0.995 | 0.095 | 0.000 | 0.0577 |
| 0.15 | 600/600 | 40 | U4 jk | +0.0125 | −0.0014 | 0.995 | 0.030 | 0.000 | 0.0636 |
| 0.15 | 600/600 | 120 | Paired | +0.0282 | −0.0032 | 0.975 | 0.790 | 0.000 | 0.0374 |
| 0.15 | 600/600 | 120 | U2 | +0.0125 | −0.0002 | 0.990 | 0.270 | 0.000 | 0.0335 |
| 0.15 | 600/600 | 120 | U2 jk | +0.0125 | −0.0002 | 0.985 | 0.275 | 0.000 | 0.0336 |
| 0.15 | 600/600 | 120 | U4 jk | +0.0125 | −0.0009 | 0.990 | 0.165 | 0.000 | 0.0361 |
| 0.15 | 600/600 | 240 | Paired | +0.0282 | −0.0024 | 0.980 | 1.000 | 0.000 | 0.0262 |
| 0.15 | 600/600 | 240 | U2 | +0.0125 | +0.0002 | 0.995 | 0.560 | 0.000 | 0.0239 |
| 0.15 | 600/600 | 240 | U2 jk | +0.0125 | +0.0003 | 0.995 | 0.570 | 0.000 | 0.0239 |
| 0.15 | 600/600 | 240 | U4 jk | +0.0125 | −0.0001 | 0.995 | 0.440 | 0.000 | 0.0254 |
| 0.15 | 600/150 | 40 | Paired | +0.0282 | −0.0486 | 0.185 | 0.000 | 0.155 | 0.0692 |
| 0.15 | 600/150 | 40 | U2 | +0.0125 | +0.0030 | 0.985 | 0.120 | 0.000 | 0.0621 |
| 0.15 | 600/150 | 40 | U2 jk | +0.0125 | +0.0011 | 0.990 | 0.085 | 0.000 | 0.0652 |
| 0.15 | 600/150 | 40 | U4 jk | +0.0125 | +0.0032 | 1.000 | 0.075 | 0.000 | 0.0706 |
| 0.15 | 600/150 | 120 | Paired | +0.0282 | −0.0475 | 0.000 | 0.000 | 0.475 | 0.0391 |
| 0.15 | 600/150 | 120 | U2 | +0.0125 | +0.0034 | 0.985 | 0.385 | 0.000 | 0.0356 |
| 0.15 | 600/150 | 120 | U2 jk | +0.0125 | +0.0013 | 0.990 | 0.255 | 0.000 | 0.0365 |
| 0.15 | 600/150 | 120 | U4 jk | +0.0125 | +0.0022 | 0.995 | 0.240 | 0.000 | 0.0396 |
| 0.15 | 600/150 | 240 | Paired | +0.0282 | −0.0489 | 0.000 | 0.000 | 0.890 | 0.0276 |
| 0.15 | 600/150 | 240 | U2 | +0.0125 | +0.0024 | 0.985 | 0.670 | 0.000 | 0.0252 |
| 0.15 | 600/150 | 240 | U2 jk | +0.0125 | +0.0001 | 0.995 | 0.450 | 0.000 | 0.0261 |
| 0.15 | 600/150 | 240 | U4 jk | +0.0125 | +0.0007 | 0.995 | 0.420 | 0.000 | 0.0280 |
| 0.15 | 240/120 | 40 | Paired | +0.0282 | −0.0394 | 0.425 | 0.005 | 0.050 | 0.0731 |
| 0.15 | 240/120 | 40 | U2 | +0.0125 | +0.0042 | 0.960 | 0.145 | 0.000 | 0.0638 |
| 0.15 | 240/120 | 40 | U2 jk | +0.0125 | +0.0027 | 0.980 | 0.090 | 0.000 | 0.0678 |
| 0.15 | 240/120 | 40 | U4 jk | +0.0125 | +0.0047 | 0.985 | 0.075 | 0.000 | 0.0754 |
| 0.15 | 240/120 | 120 | Paired | +0.0282 | −0.0401 | 0.010 | 0.000 | 0.135 | 0.0409 |
| 0.15 | 240/120 | 120 | U2 | +0.0125 | +0.0029 | 0.975 | 0.320 | 0.000 | 0.0370 |
| 0.15 | 240/120 | 120 | U2 jk | +0.0125 | +0.0011 | 0.985 | 0.190 | 0.000 | 0.0389 |
| 0.15 | 240/120 | 120 | U4 jk | +0.0125 | +0.0023 | 0.995 | 0.170 | 0.000 | 0.0421 |
| 0.15 | 240/120 | 240 | Paired | +0.0282 | −0.0397 | 0.000 | 0.000 | 0.305 | 0.0286 |
| 0.15 | 240/120 | 240 | U2 | +0.0125 | +0.0031 | 0.985 | 0.710 | 0.000 | 0.0263 |
| 0.15 | 240/120 | 240 | U2 jk | +0.0125 | +0.0014 | 0.995 | 0.505 | 0.000 | 0.0273 |
| 0.15 | 240/120 | 240 | U4 jk | +0.0125 | +0.0020 | 1.000 | 0.490 | 0.000 | 0.0293 |

**Table S29.** Experiment N5: equalising record length with matched window positions, with and without global signal regression (GSR), for the participants, visit assignment and windows of M2 (100 parcels; 200 studies per cell, of which the first 100 without GSR are those of M3; raw matrices; nominal false-change rate 0.0125). Truncated: the first frames of the longer window, from M2 without GSR (100 studies; Table S19) and from N4 with GSR (200 studies; Table S27). Matched: a sub-window of the same length at a random position inside the longer window. FC: studies with a false change / studies. Wilson 95%: interval for the matched false-change rate. Incr./decr.: false increases / false decreases (matched). Est.: mean over studies of visit 1 minus visit 0. The windows are the same with and without GSR; the mean frame at the centre of the analysed window was 600/300, n = 40: 446 (visit 0) and 603 (visit 1) when truncated, 596 and 603 when matched; 600/300, n = 120: 450 (visit 0) and 603 (visit 1) when truncated, 600 and 603 when matched; 600/150, n = 40: 379 (visit 0) and 603 (visit 1) when truncated, 605 and 603 when matched; 600/150, n = 120: 375 (visit 0) and 598 (visit 1) when truncated, 600 and 598 when matched.

| GSR | Frames | n | Method | Trunc. FC | Trunc. est. | Matched FC | Wilson 95% | Incr./decr. | Matched est. |
|---|---|---|---|---|---|---|---|---|---|
| No | 600/300 | 40 | Paired | 1/100 | −0.0082 | 2/200 | 0.003–0.036 | 2/0 | +0.0018 |
| No | 600/300 | 40 | Pct | 2/100 | −0.0073 | 4/200 | 0.008–0.050 | 4/0 | +0.0032 |
| No | 600/300 | 40 | U2 | 4/100 | −0.0072 | 3/200 | 0.005–0.043 | 3/0 | +0.0031 |
| No | 600/300 | 40 | U4 | 2/100 | −0.0069 | 2/200 | 0.003–0.036 | 2/0 | +0.0031 |
| No | 600/300 | 40 | Brk | 4/100 | −0.0072 | 3/200 | 0.005–0.043 | 3/0 | +0.0031 |
| No | 600/300 | 120 | Paired | 5/100 | −0.0082 | 2/200 | 0.003–0.036 | 1/1 | +0.0012 |
| No | 600/300 | 120 | Pct | 7/100 | −0.0076 | 2/200 | 0.003–0.036 | 2/0 | +0.0029 |
| No | 600/300 | 120 | U2 | 6/100 | −0.0077 | 2/200 | 0.003–0.036 | 2/0 | +0.0029 |
| No | 600/300 | 120 | U4 | 4/100 | −0.0075 | 1/200 | 0.001–0.028 | 1/0 | +0.0031 |
| No | 600/300 | 120 | Brk | 6/100 | −0.0077 | 2/200 | 0.003–0.036 | 2/0 | +0.0029 |
| No | 600/150 | 40 | Paired | 6/100 | −0.0151 | 6/200 | 0.014–0.064 | 4/2 | +0.0018 |
| No | 600/150 | 40 | Pct | 9/100 | −0.0138 | 6/200 | 0.014–0.064 | 5/1 | +0.0020 |
| No | 600/150 | 40 | U2 | 7/100 | −0.0135 | 5/200 | 0.011–0.057 | 4/1 | +0.0018 |
| No | 600/150 | 40 | U4 | 3/100 | −0.0125 | 1/200 | 0.001–0.028 | 1/0 | +0.0018 |
| No | 600/150 | 40 | Brk | 7/100 | −0.0135 | 5/200 | 0.011–0.057 | 4/1 | +0.0018 |
| No | 600/150 | 120 | Paired | 11/100 | −0.0141 | 3/200 | 0.005–0.043 | 3/0 | +0.0043 |
| No | 600/150 | 120 | Pct | 13/100 | −0.0129 | 5/200 | 0.011–0.057 | 5/0 | +0.0050 |
| No | 600/150 | 120 | U2 | 13/100 | −0.0128 | 6/200 | 0.014–0.064 | 6/0 | +0.0050 |
| No | 600/150 | 120 | U4 | 7/100 | −0.0124 | 1/200 | 0.001–0.028 | 1/0 | +0.0049 |
| No | 600/150 | 120 | Brk | 13/100 | −0.0128 | 6/200 | 0.014–0.064 | 6/0 | +0.0050 |
| Yes | 600/300 | 40 | Paired | 3/200 | −0.0037 | 0/200 | 0.000–0.019 | 0/0 | −0.0012 |
| Yes | 600/300 | 40 | Pct | 5/200 | −0.0027 | 2/200 | 0.003–0.036 | 1/1 | +0.0004 |
| Yes | 600/300 | 40 | U2 | 4/200 | −0.0027 | 4/200 | 0.008–0.050 | 3/1 | +0.0005 |
| Yes | 600/300 | 40 | U4 | 3/200 | −0.0026 | 2/200 | 0.003–0.036 | 2/0 | +0.0006 |
| Yes | 600/300 | 40 | Brk | 5/200 | −0.0027 | 4/200 | 0.008–0.050 | 3/1 | +0.0005 |
| Yes | 600/300 | 120 | Paired | 7/200 | −0.0033 | 1/200 | 0.001–0.028 | 0/1 | −0.0008 |
| Yes | 600/300 | 120 | Pct | 3/200 | −0.0024 | 4/200 | 0.008–0.050 | 4/0 | +0.0008 |
| Yes | 600/300 | 120 | U2 | 3/200 | −0.0024 | 3/200 | 0.005–0.043 | 3/0 | +0.0008 |
| Yes | 600/300 | 120 | U4 | 2/200 | −0.0023 | 2/200 | 0.003–0.036 | 2/0 | +0.0009 |
| Yes | 600/300 | 120 | Brk | 3/200 | −0.0024 | 3/200 | 0.005–0.043 | 3/0 | +0.0008 |
| Yes | 600/150 | 40 | Paired | 4/200 | −0.0054 | 4/200 | 0.008–0.050 | 3/1 | +0.0012 |
| Yes | 600/150 | 40 | Pct | 8/200 | −0.0037 | 8/200 | 0.020–0.077 | 6/2 | +0.0013 |
| Yes | 600/150 | 40 | U2 | 5/200 | −0.0036 | 4/200 | 0.008–0.050 | 3/1 | +0.0012 |
| Yes | 600/150 | 40 | U4 | 4/200 | −0.0035 | 2/200 | 0.003–0.036 | 2/0 | +0.0011 |
| Yes | 600/150 | 40 | Brk | 5/200 | −0.0036 | 5/200 | 0.011–0.057 | 4/1 | +0.0012 |
| Yes | 600/150 | 120 | Paired | 8/200 | −0.0049 | 1/200 | 0.001–0.028 | 0/1 | +0.0007 |
| Yes | 600/150 | 120 | Pct | 14/200 | −0.0034 | 2/200 | 0.003–0.036 | 0/2 | +0.0012 |
| Yes | 600/150 | 120 | U2 | 10/200 | −0.0033 | 2/200 | 0.003–0.036 | 0/2 | +0.0011 |
| Yes | 600/150 | 120 | U4 | 6/200 | −0.0033 | 2/200 | 0.003–0.036 | 0/2 | +0.0012 |
| Yes | 600/150 | 120 | Brk | 10/200 | −0.0033 | 2/200 | 0.003–0.036 | 0/2 | +0.0011 |

**Table S30.** Experiment P, ABIDE: false change in null studies built from 293 typically developing children (within-run coin null; 200 studies per cell; nominal false-change rate 0.0125). Visit 0 kept its whole half-run; visit 1 kept its whole half (Equal), a contiguous window of half or a quarter of it at a random position, or the frames retained by transplanted Calgary FD ≤ 0.5 mm masks. Frames v0/v1: mean retained frames per visit. Each method cell gives the number of studies with a false change on raw / jackknife / equalised matrices (– : no equalised arm with equal halves). Equalised: the longer visit cut to the shorter frame count at a random position (windows) or by a random subset of its retained frames (masks). PD: false changes of the two persistence-diagram comparators summed over the three sets of matrices (600 analyses per comparator and cell, or 400 with equal halves). The same children and frames were used in every atlas and GSR setting.

| Atlas | GSR | Visit 1 | n | Frames v0/v1 | Paired | U2 | U4 | Bracketing | PD |
|---|---|---|---|---|---|---|---|---|---|
| CC200 (100) | No | Equal | 40 | 106/106 | 1 / 0 / – | 1 / 0 / – | 0 / 0 / – | 1 / 0 / – | 0 |
| CC200 (100) | No | Equal | 120 | 107/107 | 3 / 1 / – | 2 / 2 / – | 1 / 1 / – | 2 / 2 / – | 0 |
| CC200 (100) | No | Half | 40 | 107/54 | 199 / 200 / 3 | 6 / 1 / 2 | 4 / 1 / 0 | 5 / 1 / 2 | 0 |
| CC200 (100) | No | Half | 120 | 107/53 | 200 / 200 / 1 | 16 / 2 / 4 | 13 / 0 / 0 | 14 / 2 / 4 | 0 |
| CC200 (100) | No | Quarter | 40 | 107/26 | 200 / 200 / 5 | 40 / 2 / 5 | 40 / 2 / 0 | 39 / 2 / 5 | 0 |
| CC200 (100) | No | Quarter | 120 | 107/26 | 200 / 200 / 5 | 131 / 1 / 8 | 128 / 1 / 0 | 130 / 1 / 8 | 0 |
| CC200 (100) | No | Calgary masks | 40 | 80/90 | 3 / 2 / 4 | 2 / 2 / 2 | 1 / 0 / 1 | 3 / 2 / 2 | 0 |
| CC200 (100) | No | Calgary masks | 120 | 81/91 | 18 / 14 / 18 | 3 / 1 / 3 | 0 / 0 / 1 | 3 / 1 / 3 | 0 |
| CC200 (100) | Yes | Equal | 40 | 106/106 | 2 / 2 / – | 5 / 6 / – | 3 / 4 / – | 5 / 5 / – | 0 |
| CC200 (100) | Yes | Equal | 120 | 107/107 | 6 / 6 / – | 1 / 2 / – | 1 / 2 / – | 1 / 2 / – | 0 |
| CC200 (100) | Yes | Half | 40 | 107/54 | 200 / 200 / 2 | 12 / 2 / 4 | 11 / 2 / 2 | 12 / 2 / 4 | 0 |
| CC200 (100) | Yes | Half | 120 | 107/53 | 200 / 200 / 1 | 38 / 3 / 8 | 36 / 1 / 7 | 38 / 3 / 8 | 0 |
| CC200 (100) | Yes | Quarter | 40 | 107/26 | 200 / 200 / 0 | 73 / 0 / 6 | 72 / 0 / 2 | 69 / 0 / 6 | 0 |
| CC200 (100) | Yes | Quarter | 120 | 107/26 | 200 / 200 / 2 | 190 / 1 / 2 | 187 / 1 / 2 | 188 / 1 / 2 | 0 |
| CC200 (100) | Yes | Calgary masks | 40 | 80/90 | 0 / 0 / 0 | 7 / 5 / 5 | 6 / 4 / 4 | 6 / 5 / 5 | 0 |
| CC200 (100) | Yes | Calgary masks | 120 | 81/91 | 16 / 30 / 36 | 2 / 5 / 5 | 2 / 3 / 3 | 2 / 5 / 4 | 0 |
| AAL (116) | No | Equal | 40 | 106/106 | 0 / 0 / – | 1 / 0 / – | 0 / 0 / – | 1 / 0 / – | 0 |
| AAL (116) | No | Equal | 120 | 107/107 | 1 / 4 / – | 3 / 3 / – | 1 / 0 / – | 3 / 3 / – | 0 |
| AAL (116) | No | Half | 40 | 107/54 | 197 / 200 / 4 | 10 / 0 / 2 | 8 / 0 / 0 | 10 / 0 / 2 | 0 |
| AAL (116) | No | Half | 120 | 107/53 | 200 / 200 / 1 | 17 / 0 / 3 | 16 / 0 / 0 | 17 / 0 / 3 | 0 |
| AAL (116) | No | Quarter | 40 | 107/26 | 200 / 200 / 3 | 50 / 0 / 3 | 50 / 0 / 0 | 50 / 0 / 3 | 0 |
| AAL (116) | No | Quarter | 120 | 107/26 | 200 / 200 / 5 | 144 / 1 / 4 | 139 / 0 / 0 | 144 / 1 / 4 | 0 |
| AAL (116) | No | Calgary masks | 40 | 80/90 | 2 / 3 / 5 | 4 / 5 / 2 | 1 / 1 / 1 | 4 / 4 / 2 | 0 |
| AAL (116) | No | Calgary masks | 120 | 81/91 | 18 / 14 / 15 | 3 / 1 / 3 | 2 / 0 / 1 | 3 / 1 / 3 | 0 |
| AAL (116) | Yes | Equal | 40 | 106/106 | 3 / 5 / – | 3 / 5 / – | 3 / 4 / – | 3 / 5 / – | 0 |
| AAL (116) | Yes | Equal | 120 | 107/107 | 6 / 1 / – | 4 / 3 / – | 4 / 3 / – | 4 / 3 / – | 0 |
| AAL (116) | Yes | Half | 40 | 107/54 | 200 / 200 / 6 | 20 / 1 / 8 | 19 / 1 / 5 | 19 / 1 / 7 | 0 |
| AAL (116) | Yes | Half | 120 | 107/53 | 200 / 200 / 4 | 19 / 2 / 2 | 18 / 1 / 2 | 19 / 2 / 2 | 0 |
| AAL (116) | Yes | Quarter | 40 | 107/26 | 200 / 200 / 0 | 92 / 0 / 3 | 91 / 0 / 2 | 89 / 0 / 3 | 0 |
| AAL (116) | Yes | Quarter | 120 | 107/26 | 200 / 200 / 1 | 193 / 0 / 1 | 192 / 0 / 1 | 193 / 0 / 1 | 0 |
| AAL (116) | Yes | Calgary masks | 40 | 80/90 | 0 / 0 / 0 | 4 / 1 / 2 | 4 / 1 / 1 | 3 / 1 / 2 | 0 |
| AAL (116) | Yes | Calgary masks | 120 | 81/91 | 22 / 26 / 45 | 5 / 3 / 5 | 4 / 3 / 4 | 4 / 2 / 3 | 0 |

**Table S31.** Experiment P, Penn LEAD: 24 adolescents, each with two resting runs of one session, censored with their own framewise displacement (FD) and analysed after XCP-D denoising with global signal regression (156 regions; nominal false-change rate 0.0125). Visit 0: chosen by a fair coin (200 studies, differing in the coins) or the run with fewer retained frames (motion order; the raw and jackknife analyses are one study, the equalised arm 50 studies differing in the random subsets). Cells: studies with a false change / studies. Est.: mean estimate of the change (visit 1 − visit 0). Sup: sup-norm band; Btl: bottleneck bootstrap. Width: mean interval width of U2, the sup-norm band and the bottleneck bootstrap. Brk: bracketing interval.

| FD (mm) | Visit 0 | Matrices | Frames v0/v1 | Paired | U2 | U4 | Brk | Sup | Btl | Paired est. | U2 est. | Width U2/Sup/Btl |
|---|---|---|---|---|---|---|---|---|---|---|---|---|
| 0.2 | Coin | Raw | 291/291 | 1/200 | 6/200 | 5/200 | 5/200 | 0/200 | 0/200 | −0.0005 | 0.0000 | 0.047/0.86/0.51 |
| 0.2 | Coin | Jackknife | 291/291 | 1/200 | 6/200 | 5/200 | 6/200 | 0/200 | 0/200 | −0.0006 | 0.0000 | 0.047/0.89/0.51 |
| 0.2 | Coin | Equalised | 291/291 | 1/200 | 7/200 | 4/200 | 5/200 | 0/200 | 0/200 | −0.0005 | 0.0000 | 0.047/0.87/0.50 |
| 0.2 | More censored | Raw | 241/342 | 1/1 | 0/1 | 0/1 | 0/1 | 0/1 | 0/1 | +0.0338 | −0.0189 | 0.051/0.85/0.49 |
| 0.2 | More censored | Jackknife | 241/342 | 1/1 | 0/1 | 0/1 | 0/1 | 0/1 | 0/1 | +0.0388 | −0.0191 | 0.051/0.87/0.51 |
| 0.2 | More censored | Equalised | 241/342 | 50/50 | 0/50 | 0/50 | 0/50 | 0/50 | 0/50 | +0.0308 | −0.0191 | 0.049/0.86/0.50 |
| 0.5 | Coin | Raw | 422/423 | 4/200 | 5/200 | 4/200 | 4/200 | 0/200 | 0/200 | +0.0010 | +0.0006 | 0.046/0.85/0.48 |
| 0.5 | Coin | Jackknife | 422/423 | 6/200 | 3/200 | 2/200 | 3/200 | 0/200 | 0/200 | +0.0011 | +0.0007 | 0.045/0.87/0.48 |
| 0.5 | Coin | Equalised | 422/423 | 4/200 | 4/200 | 2/200 | 2/200 | 0/200 | 0/200 | +0.0010 | +0.0007 | 0.046/0.85/0.48 |
| 0.5 | More censored | Raw | 353/492 | 1/1 | 0/1 | 0/1 | 0/1 | 0/1 | 0/1 | +0.0363 | −0.0198 | 0.047/0.85/0.48 |
| 0.5 | More censored | Jackknife | 353/492 | 1/1 | 0/1 | 0/1 | 0/1 | 0/1 | 0/1 | +0.0402 | −0.0212 | 0.045/0.86/0.48 |
| 0.5 | More censored | Equalised | 353/492 | 50/50 | 0/50 | 0/50 | 0/50 | 0/50 | 0/50 | +0.0347 | −0.0210 | 0.047/0.86/0.48 |

**Table S32.** Experiment Q: the persistence-diagram comparators on the null studies built from 339 HCP recordings (100 parcels; 200 studies per cell): M2 without global signal regression (GSR), N4 with it, and N5 (matched positions). The data of every study were regenerated by the original code and seeds; the paired estimates equal those of the original records in every study (Tables S19, S27 and S29 give the other methods). Cells: number of studies with a false change on raw / jackknife / truncated matrices, or on position-matched matrices. Width: median interval width on raw (or matched) matrices.

| GSR | Frames | n | Matrices | Paired | Sup | Bottleneck | Width paired/Sup/Btl |
|---|---|---|---|---|---|---|---|
| No | 600/600 | 40 | Raw / jk / truncated | 7 / 3 / 7 | 0 / 0 / 0 | 0 / 0 / 0 | 0.093/0.492/0.270 |
| No | 600/600 | 120 | Raw / jk / truncated | 2 / 2 / 2 | 0 / 0 / 0 | 0 / 0 / 0 | 0.052/0.275/0.168 |
| No | 600/300 | 40 | Raw / jk / truncated | 1 / 2 / 2 | 0 / 0 / 0 | 0 / 0 / 0 | 0.099/0.506/0.279 |
| No | 600/300 | 120 | Raw / jk / truncated | 2 / 9 / 9 | 0 / 0 / 0 | 0 / 0 / 0 | 0.055/0.281/0.171 |
| No | 600/150 | 40 | Raw / jk / truncated | 10 / 33 / 7 | 0 / 0 / 0 | 0 / 0 / 0 | 0.102/0.523/0.285 |
| No | 600/150 | 120 | Raw / jk / truncated | 10 / 115 / 15 | 0 / 0 / 0 | 0 / 0 / 0 | 0.057/0.292/0.175 |
| No | Calgary | 40 | Raw / jk / truncated | 4 / 6 / 2 | 0 / 0 / 0 | 0 / 0 / 0 | 0.112/0.575/0.310 |
| No | Calgary | 120 | Raw / jk / truncated | 12 / 25 / 3 | 0 / 0 / 0 | 0 / 0 / 0 | 0.063/0.320/0.190 |
| No | 600/300 | 40 | Matched positions | 2 | 0 | 0 | 0.102/0.513/0.284 |
| No | 600/300 | 120 | Matched positions | 2 | 0 | 0 | 0.057/0.287/0.173 |
| No | 600/150 | 40 | Matched positions | 6 | 0 | 0 | 0.110/0.554/0.296 |
| No | 600/150 | 120 | Matched positions | 3 | 0 | 0 | 0.062/0.310/0.183 |
| Yes | 600/600 | 40 | Raw / jk / truncated | 1 / 0 / 1 | 0 / 0 / 0 | 0 / 0 / 0 | 0.052/0.427/0.221 |
| Yes | 600/600 | 120 | Raw / jk / truncated | 3 / 2 / 3 | 0 / 0 / 0 | 0 / 0 / 0 | 0.030/0.237/0.135 |
| Yes | 600/300 | 40 | Raw / jk / truncated | 7 / 9 / 3 | 0 / 0 / 0 | 0 / 0 / 0 | 0.053/0.439/0.225 |
| Yes | 600/300 | 120 | Raw / jk / truncated | 20 / 33 / 7 | 0 / 0 / 0 | 0 / 0 / 0 | 0.030/0.241/0.137 |
| Yes | 600/150 | 40 | Raw / jk / truncated | 59 / 94 / 4 | 0 / 0 / 0 | 0 / 0 / 0 | 0.055/0.456/0.232 |
| Yes | 600/150 | 120 | Raw / jk / truncated | 162 / 195 / 8 | 0 / 0 / 0 | 0 / 0 / 0 | 0.031/0.251/0.143 |
| Yes | Calgary | 40 | Raw / jk / truncated | 9 / 9 / 1 | 0 / 0 / 0 | 0 / 0 / 0 | 0.074/0.498/0.253 |
| Yes | Calgary | 120 | Raw / jk / truncated | 73 / 92 / 2 | 0 / 0 / 0 | 0 / 0 / 0 | 0.042/0.273/0.156 |
| Yes | 600/300 | 40 | Matched positions | 0 | 0 | 0 | 0.053/0.445/0.230 |
| Yes | 600/300 | 120 | Matched positions | 1 | 0 | 0 | 0.030/0.245/0.140 |
| Yes | 600/150 | 40 | Matched positions | 4 | 0 | 0 | 0.055/0.483/0.245 |
| Yes | 600/150 | 120 | Matched positions | 1 | 0 | 0 | 0.031/0.265/0.149 |

**Table S33.** Experiment Q: the persistence-diagram comparators in the plasmode of experiment N3 (heterogeneity of 339 HCP participants; 100 parcels; 200 replicates per cell; nominal coverage 0.9875). Group truth: the change in the H0 summary of the population-mean matrix. Cover: coverage on raw / jackknife matrices. Reject: proportion of intervals excluding zero (raw matrices). Width: mean interval width (raw). U2 jk: the SIMEX union on jackknife matrices from Table S28 (reject: proportion excluding zero; width: median).

| δ | Frames | n | Group truth | Cover Sup (raw/jk) | Cover Btl (raw/jk) | Reject Sup/Btl | Width Sup/Btl | U2 jk reject | U2 jk width |
|---|---|---|---|---|---|---|---|---|---|
| 0 | 600/600 | 40 | 0.0000 | 1.000/1.000 | 1.000/1.000 | 0.000/0.000 | 0.447/0.248 | 0.035 | 0.061 |
| 0 | 600/600 | 120 | 0.0000 | 1.000/1.000 | 1.000/1.000 | 0.000/0.000 | 0.249/0.153 | 0.010 | 0.036 |
| 0 | 600/600 | 240 | 0.0000 | 1.000/1.000 | 1.000/1.000 | 0.000/0.000 | 0.174/0.113 | 0.025 | 0.026 |
| 0 | 600/150 | 40 | 0.0000 | 1.000/1.000 | 1.000/1.000 | 0.000/0.000 | 0.479/0.259 | 0.015 | 0.068 |
| 0 | 600/150 | 120 | 0.0000 | 1.000/1.000 | 1.000/1.000 | 0.000/0.000 | 0.266/0.158 | 0.020 | 0.038 |
| 0 | 600/150 | 240 | 0.0000 | 1.000/1.000 | 1.000/1.000 | 0.000/0.000 | 0.186/0.117 | 0.005 | 0.027 |
| 0 | 240/120 | 40 | 0.0000 | 1.000/1.000 | 1.000/1.000 | 0.000/0.000 | 0.505/0.266 | 0.025 | 0.069 |
| 0 | 240/120 | 120 | 0.0000 | 1.000/1.000 | 1.000/1.000 | 0.000/0.000 | 0.280/0.163 | 0.025 | 0.040 |
| 0 | 240/120 | 240 | 0.0000 | 1.000/1.000 | 1.000/1.000 | 0.000/0.000 | 0.196/0.121 | 0.025 | 0.028 |
| 0.05 | 600/600 | 40 | +0.0044 | 1.000/1.000 | 1.000/1.000 | 0.000/0.000 | 0.437/0.239 | 0.025 | 0.059 |
| 0.05 | 600/600 | 120 | +0.0044 | 1.000/1.000 | 1.000/1.000 | 0.000/0.000 | 0.244/0.149 | 0.025 | 0.035 |
| 0.05 | 600/600 | 240 | +0.0044 | 1.000/1.000 | 1.000/1.000 | 0.000/0.000 | 0.170/0.110 | 0.050 | 0.025 |
| 0.05 | 600/150 | 40 | +0.0044 | 1.000/1.000 | 1.000/1.000 | 0.000/0.000 | 0.472/0.254 | 0.035 | 0.066 |
| 0.05 | 600/150 | 120 | +0.0044 | 1.000/1.000 | 1.000/1.000 | 0.000/0.000 | 0.262/0.155 | 0.035 | 0.038 |
| 0.05 | 600/150 | 240 | +0.0044 | 1.000/1.000 | 1.000/1.000 | 0.000/0.000 | 0.183/0.114 | 0.065 | 0.027 |
| 0.05 | 240/120 | 40 | +0.0044 | 1.000/1.000 | 1.000/1.000 | 0.000/0.000 | 0.498/0.262 | 0.030 | 0.068 |
| 0.05 | 240/120 | 120 | +0.0044 | 1.000/1.000 | 1.000/1.000 | 0.000/0.000 | 0.277/0.160 | 0.025 | 0.040 |
| 0.05 | 240/120 | 240 | +0.0044 | 1.000/1.000 | 1.000/1.000 | 0.000/0.000 | 0.193/0.118 | 0.070 | 0.028 |
| 0.15 | 600/600 | 40 | +0.0125 | 1.000/1.000 | 1.000/1.000 | 0.000/0.000 | 0.421/0.230 | 0.095 | 0.058 |
| 0.15 | 600/600 | 120 | +0.0125 | 1.000/1.000 | 1.000/1.000 | 0.000/0.000 | 0.234/0.140 | 0.275 | 0.034 |
| 0.15 | 600/600 | 240 | +0.0125 | 1.000/1.000 | 1.000/1.000 | 0.000/0.000 | 0.163/0.104 | 0.570 | 0.024 |
| 0.15 | 600/150 | 40 | +0.0125 | 1.000/1.000 | 1.000/1.000 | 0.000/0.000 | 0.456/0.243 | 0.085 | 0.065 |
| 0.15 | 600/150 | 120 | +0.0125 | 1.000/1.000 | 1.000/1.000 | 0.000/0.000 | 0.253/0.148 | 0.255 | 0.037 |
| 0.15 | 600/150 | 240 | +0.0125 | 1.000/1.000 | 1.000/1.000 | 0.000/0.000 | 0.177/0.109 | 0.450 | 0.026 |
| 0.15 | 240/120 | 40 | +0.0125 | 1.000/1.000 | 1.000/1.000 | 0.000/0.000 | 0.482/0.250 | 0.090 | 0.068 |
| 0.15 | 240/120 | 120 | +0.0125 | 1.000/1.000 | 1.000/1.000 | 0.000/0.000 | 0.268/0.153 | 0.190 | 0.039 |
| 0.15 | 240/120 | 240 | +0.0125 | 1.000/1.000 | 1.000/1.000 | 0.000/0.000 | 0.188/0.113 | 0.505 | 0.027 |

**Table S34.** Experiment R: the persistence-diagram comparators on all 83,600 datasets of the locked confirmatory run, regenerated by the locked engine with its seeds (H0 endpoint; nominal coverage 0.9875). Sup: sup-norm band; Btl: bottleneck bootstrap. Cover: minimum coverage over the cells of the row; false dir.: maximum false-direction rate (C2, where the truth is zero). Width ratio: median over cells of the median interval width divided by that of the paired interval of the same datasets. Power: proportion of datasets in cells with a true change whose interval excluded zero (for comparison, U2 and U4 from the confirmatory summaries). The paired interval, which is biased at ties, excluded zero in every dataset with a true change.

| Experiment | p | n | Cells | Sup: cover / false dir. | Sup: width ratio | Sup: power | Btl: cover / false dir. | Btl: width ratio | Btl: power | U2: power | U4: power |
|---|---|---|---|---|---|---|---|---|---|---|---|
| C1 core | 12 | 40 | 108 | 1.000 / – | 6.46 | 0.205 | 1.000 / – | 4.34 | 0.414 | 0.693 | 0.693 |
| C1 core | 12 | 120 | 108 | 1.000 / – | 6.32 | 0.491 | 1.000 / – | 4.41 | 0.614 | 0.729 | 0.728 |
| C2 unequal records | 12 | 40 | 21 | 1.000 / 0.000 | 6.13 | – | 1.000 / 0.000 | 4.19 | – | – | – |
| C2 unequal records | 12 | 120 | 21 | 1.000 / 0.000 | 6.02 | – | 1.000 / 0.000 | 4.30 | – | – | – |
| C3 large networks | 48 | 120 | 16 | 1.000 / – | 9.91 | 0.356 | 1.000 / – | 5.59 | 0.584 | 0.992 | 0.992 |
| C3 large networks | 96 | 40 | 16 | 1.000 / – | 12.18 | 0.250 | 1.000 / – | 6.42 | 0.499 | 0.693 | 0.689 |
| C3 large networks | 96 | 120 | 16 | 1.000 / – | 11.68 | 0.474 | 1.000 / – | 6.21 | 0.500 | 0.857 | 0.855 |
| C3 large networks | 192 | 120 | 16 | 1.000 / – | 13.20 | 0.480 | 1.000 / – | 6.84 | 0.500 | 0.660 | 0.655 |

**Table S35.** Mechanism check for experiment P (exploratory; added after its results were seen): H0 summary of k contiguous frames against k frames scattered at random over the same 98-frame window (100 regions in five modules with exact ties; 500 windows per row). Contiguous lower: proportion of windows in which the contiguous record had the lower summary.

| Temporal model | k | H0 contiguous | H0 scattered | Difference | SD | Difference/SD | Contiguous lower |
|---|---|---|---|---|---|---|---|
| Band-pass 0.01–0.1 Hz (TR 2 s) | 12 | 0.4730 | 0.7220 | −0.2490 | 0.0325 | −7.67 | 1.000 |
| Band-pass 0.01–0.1 Hz (TR 2 s) | 24 | 0.7183 | 0.8721 | −0.1538 | 0.0278 | −5.52 | 1.000 |
| Band-pass 0.01–0.1 Hz (TR 2 s) | 48 | 0.8806 | 0.9439 | −0.0633 | 0.0182 | −3.48 | 1.000 |
| AR(1), coefficient 0.7 | 12 | 0.6407 | 0.7253 | −0.0845 | 0.0342 | −2.47 | 0.988 |
| AR(1), coefficient 0.7 | 24 | 0.7857 | 0.8693 | −0.0836 | 0.0306 | −2.73 | 0.996 |
| AR(1), coefficient 0.7 | 48 | 0.8990 | 0.9471 | −0.0481 | 0.0207 | −2.32 | 0.984 |

**Table S36.** Sensitivity of the confirmatory results to the interval level: intervals recomputed exactly from the archived replicate records at α = 0.05 (nominal coverage 0.95), beside the archived level 0.0125 (nominal 0.9875). H0 endpoint; 280 coverage cells (C1 and C3) and 42 null cells (C2). U4 and the percentile and numerical-delta intervals use bootstrap quantiles that were not stored and cannot be recomputed. At the archived level the recomputation reproduced every stored coverage and false-direction flag (418,000 interval records). Benchmarks for a perfectly calibrated 95% interval: the C1 minimum over 36 cells of 250 replicates averages 0.919 (5th percentile 0.904); the C2 maximum over 21 cells of 400 replicates averages 0.072 (95th percentile 0.0825). Cells below nominal − 2 MCSE: cells whose observed coverage falls more than two binomial standard errors below nominal. At nominal 0.95, one cell (permutation contrast, *n* = 40, participant heterogeneity; 0.876 for U2 and 0.880 for the bracketing interval, 250 replicates) remains significantly below nominal after a Bonferroni correction over the 280 cells; at nominal 0.9875 none does.

| Method | Nominal | Pooled coverage | Min coverage (280 cells) | C1 min | C3 min | Cells below nominal − 2 MCSE | C2 max false, n = 120 | C2 max false, n = 40 | C2 pooled false | C4 width ratio |
|---|---|---|---|---|---|---|---|---|---|---|
| Paired | 0.9875 | 0.291 | 0.000 | 0.000 | 0.000 | 212 | 1.000 | 1.000 | 0.522 | 1.00 |
| Paired | 0.95 | 0.270 | 0.000 | 0.000 | 0.000 | 212 | 1.000 | 1.000 | 0.631 | 1.00 |
| √-noise SIMEX | 0.9875 | 0.969 | 0.600 | 0.972 | 0.660 | 63 | 0.037 | 0.052 | 0.017 | 1.11 |
| √-noise SIMEX | 0.95 | 0.917 | 0.385 | 0.916 | 0.455 | 64 | 0.102 | 0.102 | 0.062 | 1.12 |
| Quadratic SIMEX | 0.9875 | 0.959 | 0.060 | 0.948 | 0.085 | 83 | 0.025 | 0.040 | 0.015 | 1.09 |
| Quadratic SIMEX | 0.95 | 0.907 | 0.010 | 0.864 | 0.020 | 81 | 0.075 | 0.085 | 0.055 | 1.09 |
| U2 | 0.9875 | 0.990 | 0.964 | 0.972 | 0.985 | 8 | 0.025 | 0.040 | 0.012 | 1.15 |
| U2 | 0.95 | 0.964 | 0.876 | 0.928 | 0.935 | 5 | 0.072 | 0.077 | 0.044 | 1.17 |
| Bracketing | 0.9875 | 0.990 | 0.964 | 0.972 | 0.985 | 7 | 0.020 | 0.040 | 0.012 | 1.15 |
| Bracketing | 0.95 | 0.964 | 0.880 | 0.924 | 0.935 | 5 | 0.068 | 0.075 | 0.043 | 1.16 |

**Table S37.** Experiment N6: the plasmode of experiment N3 with participants drawn with replacement from the pool of 339 (with), beside N3, which drew them without replacement (without). 27 cells per method and matrix type (δ ∈ {0, 0.05, 0.15} × three frame plans × *n* ∈ {40, 120, 240}); 200 replicates per cell at *n* = 40 and 120 and 400 at *n* = 240 with replacement (7,200), 200 per cell without (5,400). Paired methods are scored against the paired estimand and group-level methods against the group estimand, both pool quantities; nominal coverage 0.9875, nominal null false change 1.25%. Largest Δ coverage / SE: largest absolute cell-wise difference in coverage between the designs, in units of its Monte Carlo SE. SD/SE: median over cells of the empirical SD of the estimate divided by the SE implied by the interval; under a finite-pool distortion it would fall towards the finite-population factors 0.94, 0.81 and 0.54. With replacement, studies contained on average 37.8, 101.1 and 172.2 distinct participants at *n* = 40, 120 and 240.

| Method | Matrices | Pooled coverage, with | Min coverage, with | Max null false change, with | Pooled coverage, without | Min coverage, without | Max null false change, without | Largest Δ coverage / SE | SD/SE, n = 40, 120, 240 (with) |
|---|---|---|---|---|---|---|---|---|---|
| Paired | Raw | 0.408 | 0.000 | 1.000 | 0.435 | 0.000 | 1.000 | 1.71 | 1.03, 0.97, 1.00 |
| Paired | Jackknife | 0.363 | 0.000 | 1.000 | 0.375 | 0.000 | 1.000 | 1.76 | 1.03, 0.96, 1.01 |
| U2 | Raw | 0.979 | 0.950 | 0.050 | 0.982 | 0.960 | 0.040 | 2.02 | — |
| U2 | Jackknife | 0.987 | 0.950 | 0.050 | 0.986 | 0.965 | 0.035 | 2.26 | — |
| U4 | Raw | 0.986 | 0.970 | 0.030 | 0.989 | 0.975 | 0.025 | 1.92 | — |
| U4 | Jackknife | 0.992 | 0.970 | 0.030 | 0.992 | 0.980 | 0.020 | 2.02 | — |
| Bracketing | Raw | 0.979 | 0.950 | 0.050 | 0.982 | 0.960 | 0.040 | 2.02 | — |
| Bracketing | Jackknife | 0.987 | 0.950 | 0.050 | 0.985 | 0.965 | 0.035 | 2.26 | — |
| Percentile | Raw | 0.980 | 0.945 | 0.055 | 0.982 | 0.965 | 0.035 | 2.26 | 1.06, 1.00, 1.00 |
| Percentile | Jackknife | 0.983 | 0.940 | 0.060 | 0.983 | 0.960 | 0.040 | 2.23 | 1.06, 1.01, 1.00 |

**Table S38.** Simulation campaigns and experiments (ADEMP summary). Replicate records from different methods share simulated data within a replicate, so method comparisons are paired. A replicate is one complete simulated study of *n* participants with two visits.

| Campaign | Aim | Data-generating factors | Estimands | Methods | Cells × replicates |
|---|---|---|---|---|---|
| Calibration benchmark | Calibration, Bayesian sensitivity, network endpoints | Feature model (Section S6); 12-node AR(1) networks, 6 acquisition perturbations, 2 budgets (Section S7) | Feature contrast θ; Δ<sub>*f*</sub> for 4 endpoints | 9 feature, 7 network | 180 × 1,000; 72 × 250 |
| Mechanism experiments (A–E) | Mechanism and consequences | A: record length *T* ∈ {120...1,920} × tie-breaking ε; B: unequal retained frames under the null; C: Bayesian nuisance placement; D: exact replay of the calibration benchmark with scaled tolerances; E: *p* ∈ {12, 48, 96} | Δ<sub>*f*</sub> | Paired; split-record extrapolation; Bayesian/bounded variants | 366 cells; 250–1,000 each (183,000 datasets) |
| Remedy tournament (T1–T3) | Compare 19 corrections | T1: effect × ε × *T* × *n* × heterogeneity; T2: unequal frames; T3: *p* ∈ {48, 96} (GPU) | Δ<sub>*H*0</sub> (primary) | 19 (main-text Section 2.6) | 188 cells; 150–300 each (39,600) |
| Confirmatory (C1–C3) | Test two locked hypotheses (U2, U4); new methods | C1: 216 cells, *p* = 12; C2: 42 unequal-frame null cells; C3: *p* ∈ {48, 96, 192} incl. near-ties and *n* = 40 (GPU) | Δ<sub>*H*0</sub> (primary); segregation, mean FC (controls) | 16 (main-text Section 2.6) | 322 cells; 200–400 each (83,600) |
| Empirical structure (F) | Mechanism and remedies in graded empirical FC | HCP group FC (Schaefer-100); null with equal or Calgary/ratio frames, scattered or contiguous censoring; segregation and integration changes; *T* ∈ {240, 960} | Δ<sub>*H*0</sub> | Paired; group-level percentile; numerical delta; SIMEX variants; bracketing; unions | 8 cells × 120 (960) |
| Participant number (G) | Residual group-level bias; jackknife ablation | Block-constant (*p* = 12) and HCP structure; null; *n* ∈ {40...1,000} at fixed *T*; frames 60/60 or 240/60 | Δ<sub>*H*0</sub> = 0 | Paired; raw and debiased group-level percentile, SIMEX unions, bracketing | 12 cells; 80–200 each (1,920) |
| Exponent (H) | Effect of the [1, 2] exponent constraint | Loop and integration, *p* ∈ {12, 48}, ε ∈ {0...0.08} | Δ<sub>*H*0</sub> | Constrained vs unconstrained power-law SIMEX | 11 cells; 100–150 each (1,500) |
| Individual recordings (I) | Record-length dependence in real data | Resting-state runs of 7 HCP participants (94 regions × 1,200 frames); segments of 75–1,200 frames; 50 stationary surrogates each | H0 level | Mean of per-segment summaries; summary of the segment-mean matrix | Not a simulation |
| Robustness (J) | Autocorrelation and non-Gaussian innovations | Loop, ε ∈ {0, 0.05}; φ ∈ {0, 0.4, 0.7}; Gaussian or *t*<sub>5</sub> innovations | Δ<sub>*H*0</sub> | Paired; SIMEX unions; bracketing | 12 cells × 250 (3,000) |
| Tree shape (K) | Edge recovery and MST shape metrics | HCP structure; *T* ∈ {120...3,840}; null with 240/240 or 240/120 frames | MST edges, leaf fraction, diameter | Per-record MST; MST of the group mean; paired *t* test | 300 records per *T*; 2 null cells × 300 studies |
| Small samples (L) | Source of the *n* = 40 excess in C2 | Calgary FD ≤ 0.5 mm counts, ε = 0.05, null; *n* ∈ {40, 120} | Δ<sub>*H*0</sub> = 0 | SIMEX unions and bracketing on raw, jackknife and frame-equalised matrices | 2 cells; 1,200 and 600 (1,800); replay of 1 cell, 1,200 |
| Real recordings (M) | Record-length dependence and null test of the analyses in recordings | Resting-state runs of 339 HCP participants (360 parcels × 1,200 frames, four runs). M1: segments of 75–1,200 frames, 20 stationary surrogates per run, with and without global signal regression. M2: two scanning days as visits in random order; frames 600/600, 600/300, 600/150 or Calgary FD ≤ 0.5 mm counts; *n* ∈ {40, 120}; 100 parcels. M3: position in the run; segment-wise detrending; equalisation at matched positions | H0 level, MST edges and shape (M1); Δ<sub>*H*0</sub> = 0 (M2) | M1: as experiment I. M2: paired; SIMEX unions and bracketing on raw, jackknife and truncated matrices | M1: not a simulation. M2: 8 cells × 100 studies. M3: 4 cells × 100 studies |
| Controls and plasmode (N) | Controls for mean connectivity; global signal regression; coverage and power with real heterogeneity | Recordings of M. N1: five endpoints per segment, run-wise or segment-wise detrending, surrogates, with and without GSR. N2, N4: the M2 null studies, with and without GSR. N5: the 600/300 and 600/150 cells of M2 equalised at matched positions, with and without GSR. N3: participants’ own day-specific matrices and autocorrelations as truths; planted change δ ∈ {0, 0.05, 0.15}; frames 600/600, 600/150, 240/120; *n* ∈ {40, 120, 240} | H0 level and four controls (N1); Δ<sub>*H*0</sub> = 0 (N2, N4, N5); Δ<sub>*H*0</sub> (N3) | N1: as M1. N2: paired, five endpoints. N3, N4: paired; SIMEX unions and bracketing on raw, jackknife (and, N4, truncated) matrices. N5: the same on position-matched matrices | N1: not a simulation. N2: 32 cells × 400. N3: 27 cells × 200 (5,400). N4: 8 cells × 200. N5: 8 cells × 200. N6: the 27 cells of N3 with participants drawn with replacement, 200 or 400 replicates (7,200) |
| Paediatric null test (P) | False change with children’s records and censoring | ABIDE: 293 typically developing children, one run each, split into halves assigned to visits by a coin; visit 1 kept its whole half, half or a quarter of it, or the frames retained by transplanted Calgary FD ≤ 0.5 mm masks; CC200 (100 regions) and AAL (116); with and without GSR; *n* ∈ {40, 120}. Penn LEAD: 24 adolescents with two runs, each censored at their own FD ≤ 0.2 or 0.5 mm; visit 0 by coin or the more censored run | Δ<sub>*H*0</sub> = 0 | Paired; SIMEX unions, bracketing and the persistence-diagram comparators on raw, jackknife and equalised matrices | ABIDE: 32 cells × 200 (6,400). Penn LEAD: 2 × 200 (coin) and 2 × 50 (motion order) |
| Persistence-diagram comparators (Q, R) | Coverage, width and power of confidence sets for persistence diagrams | Q: every study of M2, N4, N5 and N3, regenerated from its seeds. R: every dataset of the confirmatory run, regenerated from its seeds | As in the source experiments | Sup-norm band (Fasy et al., 2014); bottleneck bootstrap (Chazal et al., 2018) | Q: 10,200 studies. R: 83,600 datasets |

## S5 Supplementary figures

**Figure S1.**
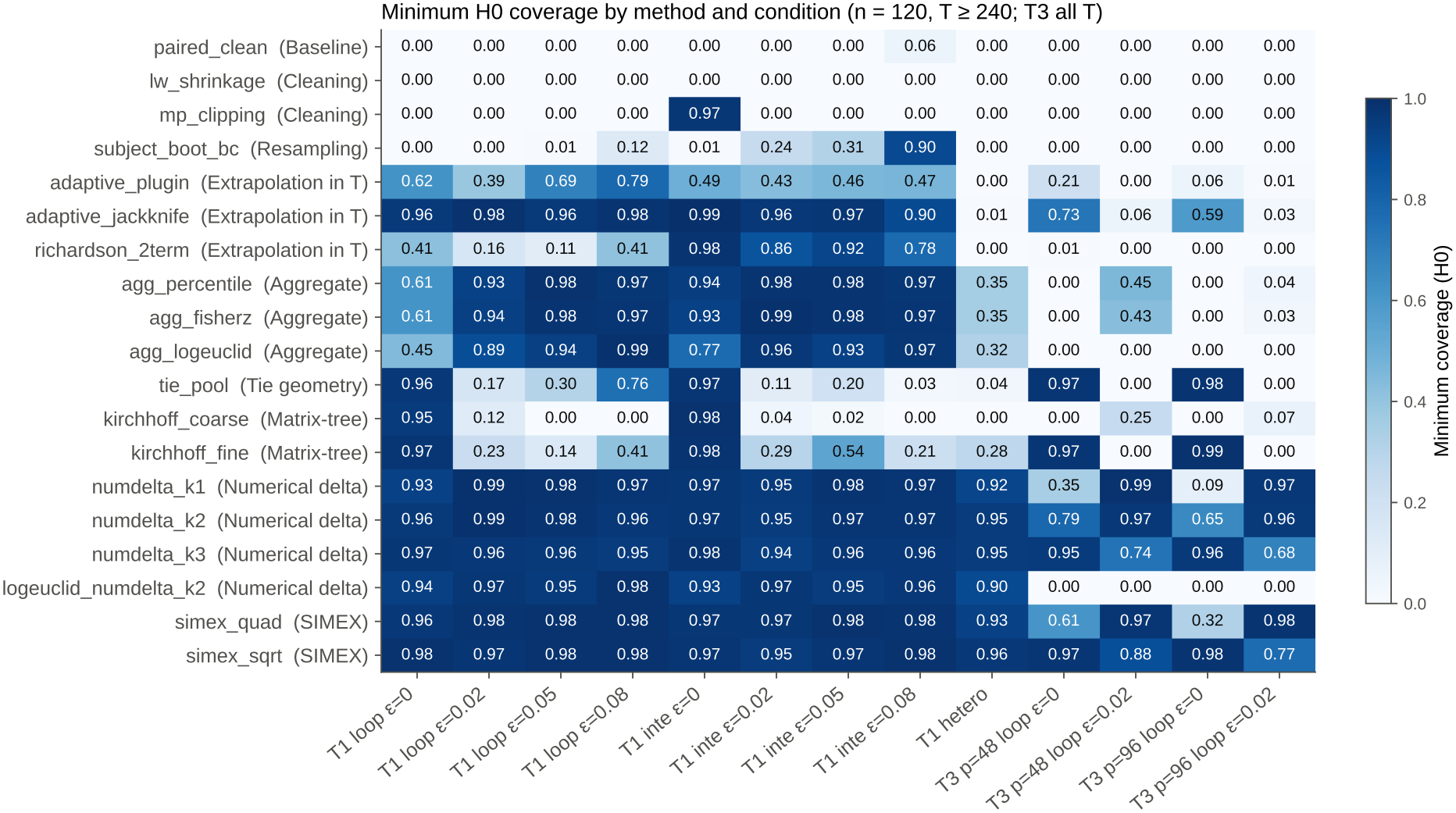
Remedy tournament: minimum H0 coverage by method (rows, grouped by family) and condition. T1: *n* = 120, *T* ≥ 240; T3: all *T*.

**Figure S2.**
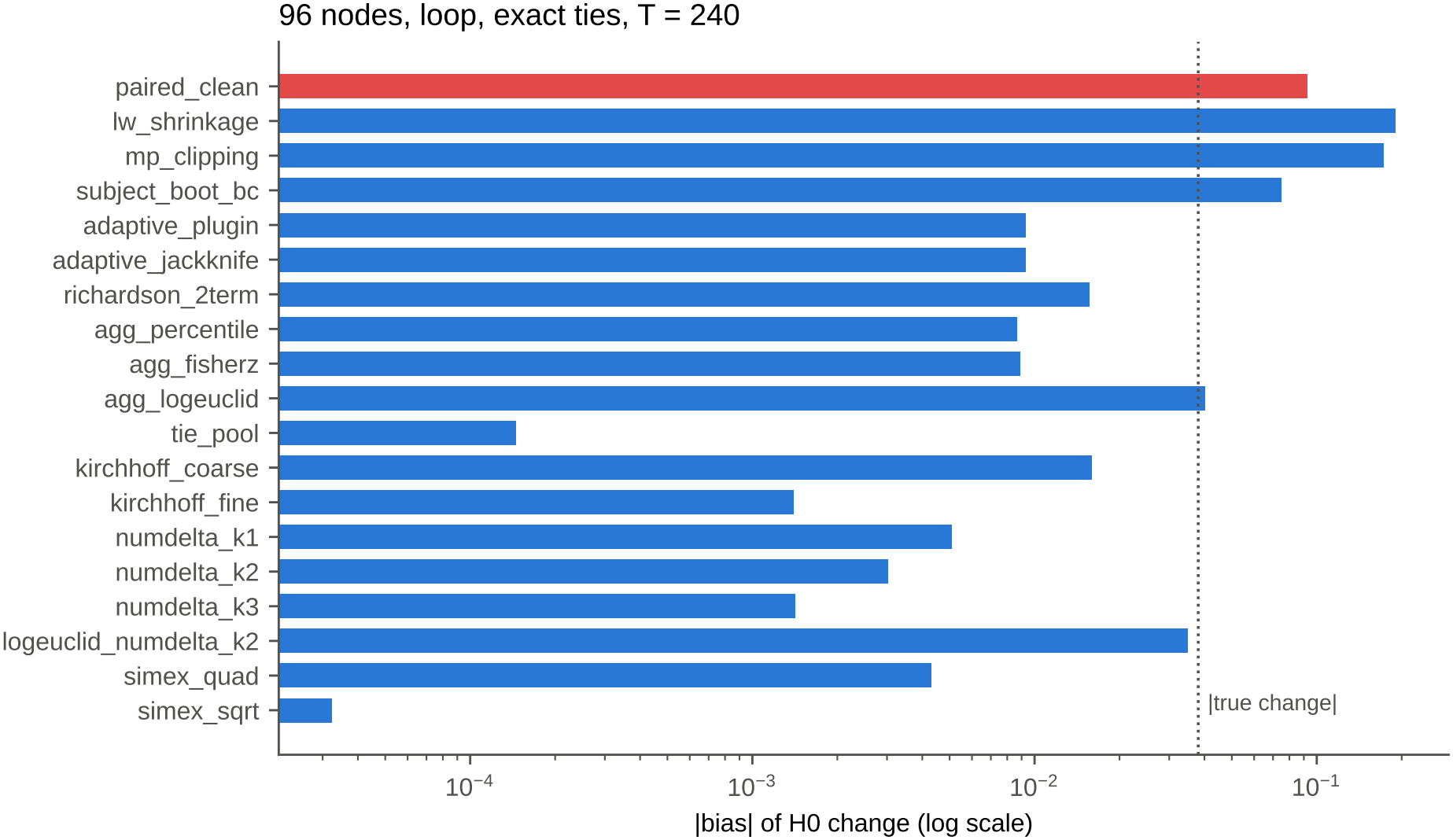
Absolute bias of the H0 change at 96 nodes (loop, exact ties, *T* = 240; log scale) for every tournament method. The dotted line marks the size of the true change.

**Figure S3.**
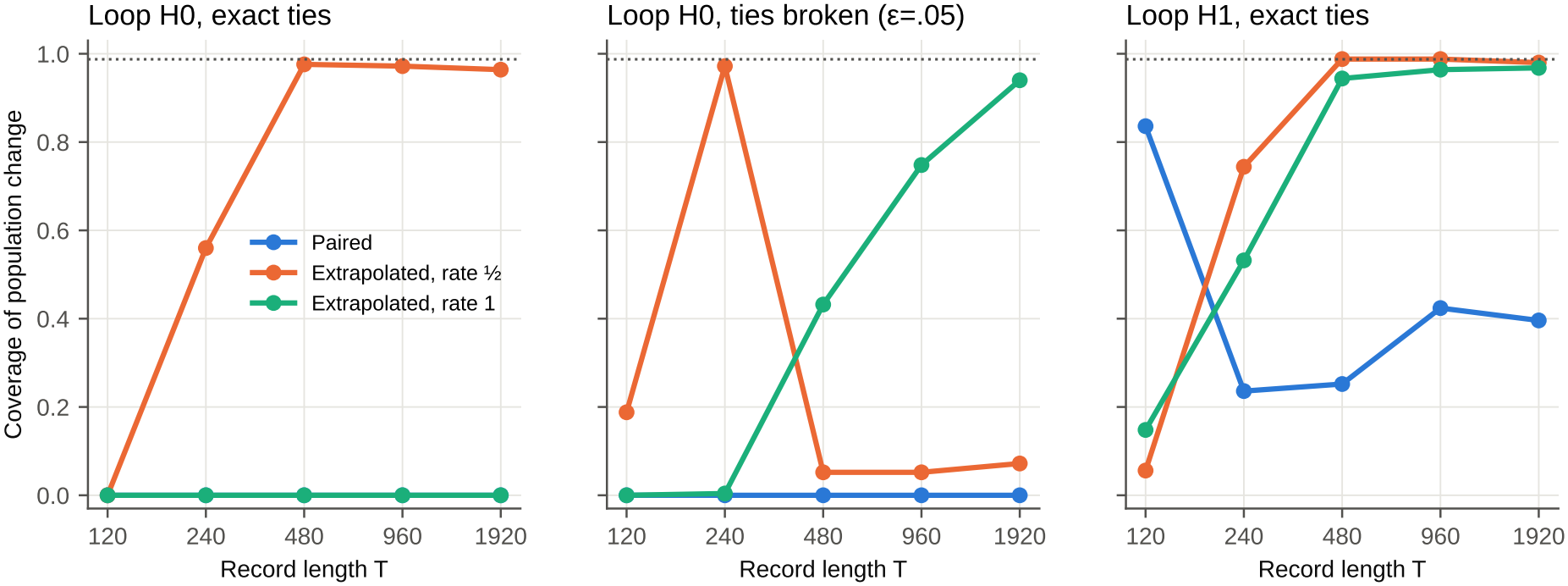
Participant-level split-record (Richardson) extrapolation in experiment A (*n* = 120): coverage of the population change for paired estimates and for assumed rates ½ and 1, for the loop H0 change at exact ties, the loop H0 change with ties broken (ε = 0.05), and the loop H1 change. The correction works only when the assumed rate matches the regime; Table S3c gives results under unequal records.

**Figure S4.**
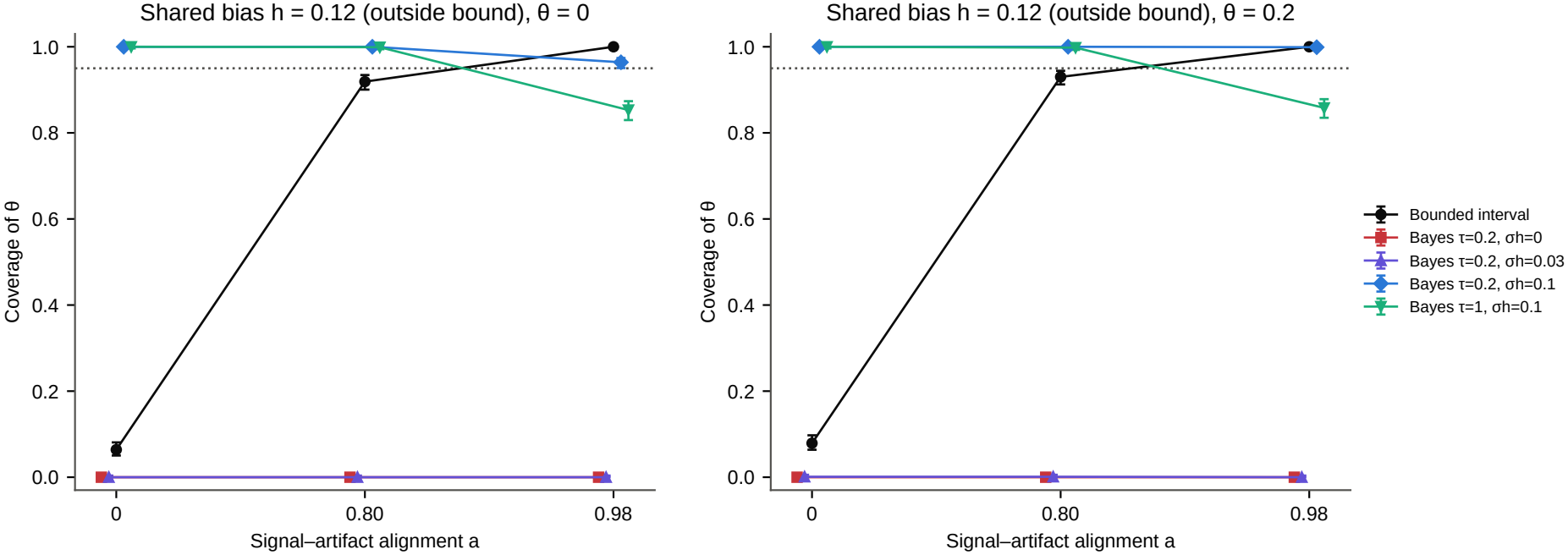
Archived feature model: coverage of θ under shared bias outside the bound (*h* = 0.12) for the bounded interval and all four Bayesian prior pairs (*n* = 240, *m* = 160; 95% Wilson intervals; series offset horizontally).

**Figure S5.**
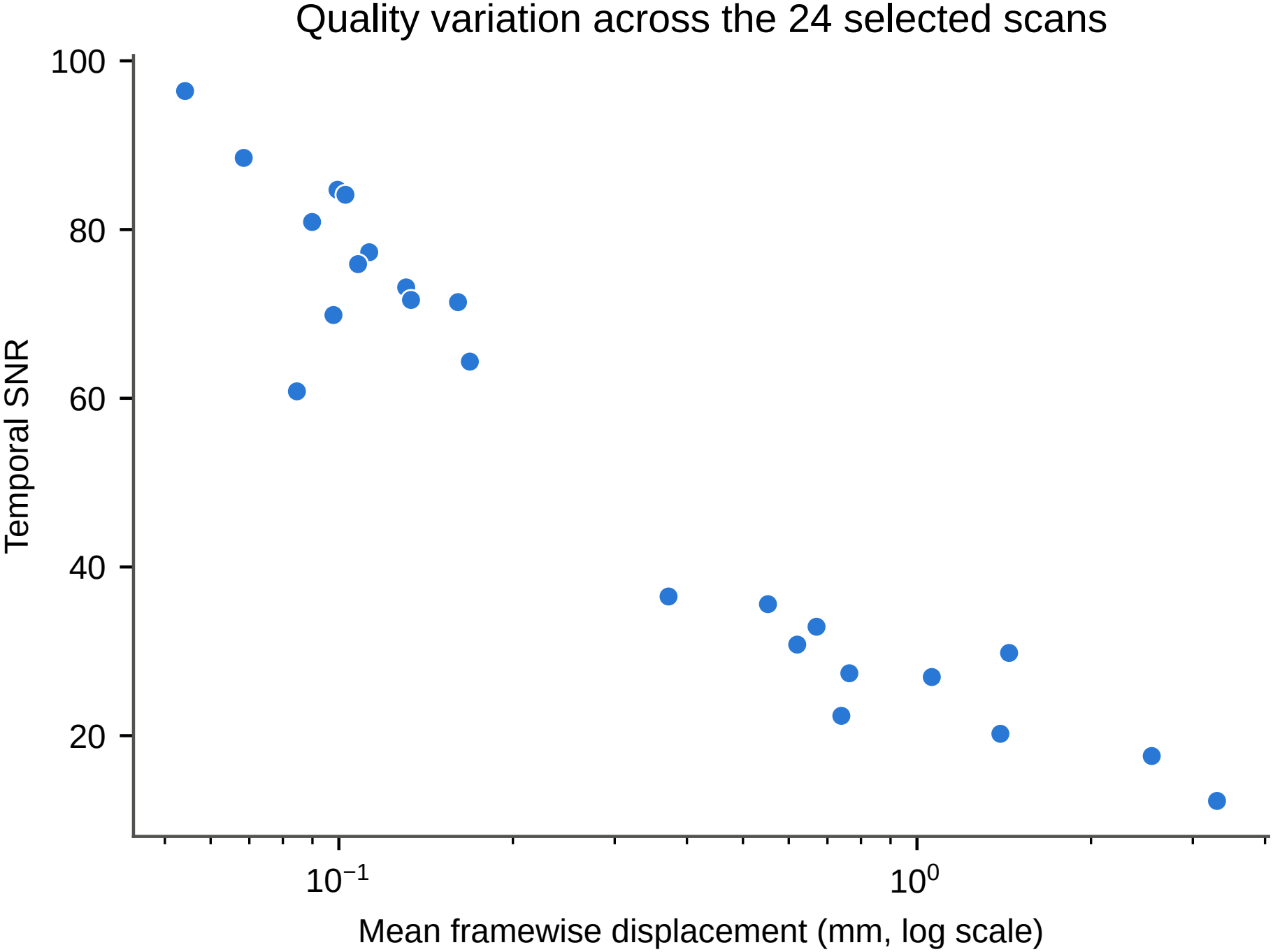
Mean framewise displacement against temporal SNR for the 24 public scans (descriptive only).

**Figure S6.**
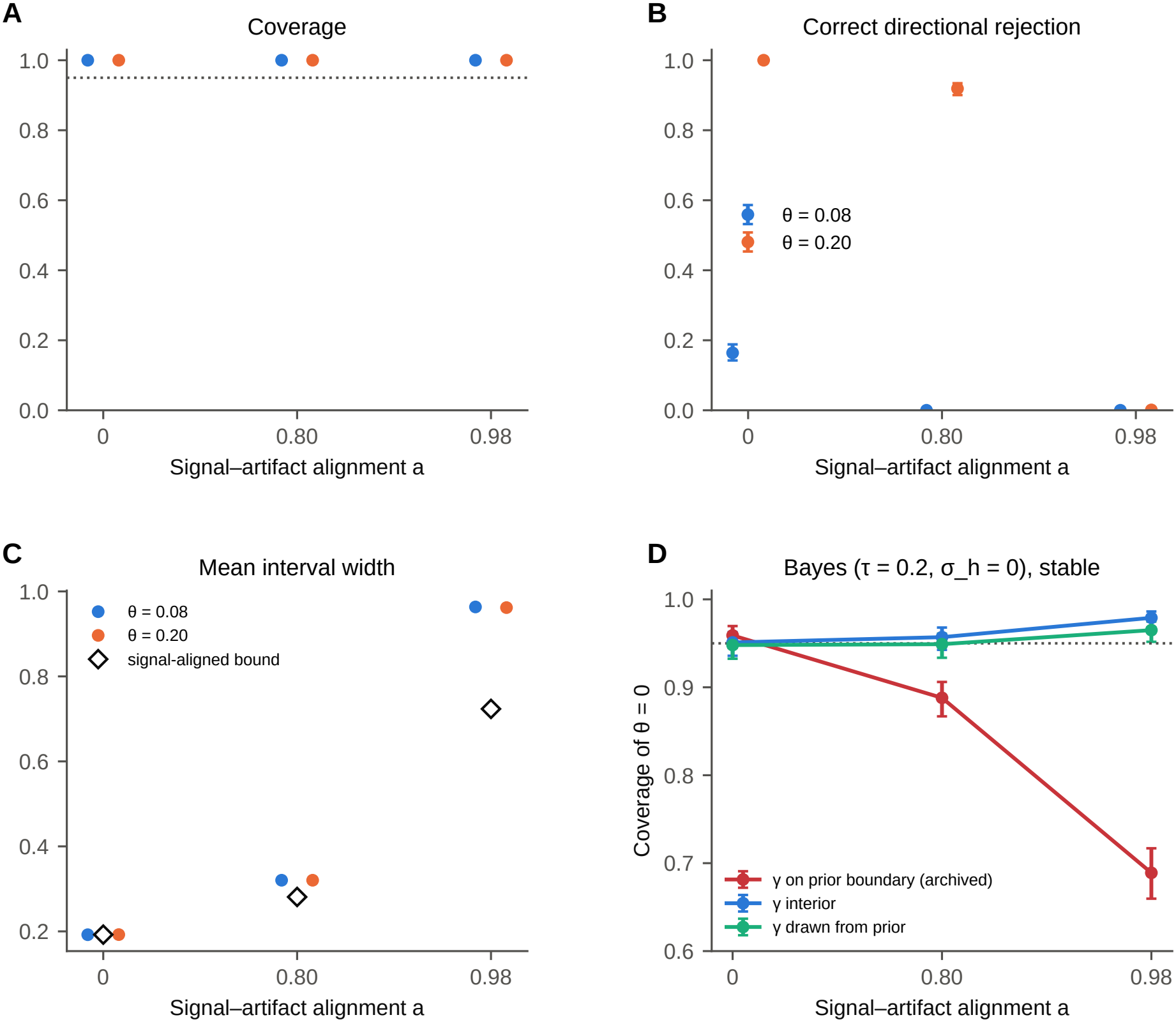
Feature model. (A–C) Coverage, correct directional rejection and mean width of the bounded interval under stable calibration (*n* = 240, *m* = 160; 1,000 replicates; error bars are 95% Wilson intervals). θ series are offset horizontally for visibility; diamonds show the signal-aligned bound. (D) Coverage of θ = 0 by the zero-bias Bayesian interval when the true nuisance coefficient lies on the prior boundary (archived), in the interior, or is drawn from the prior (experiment C).

**Figure S7.**
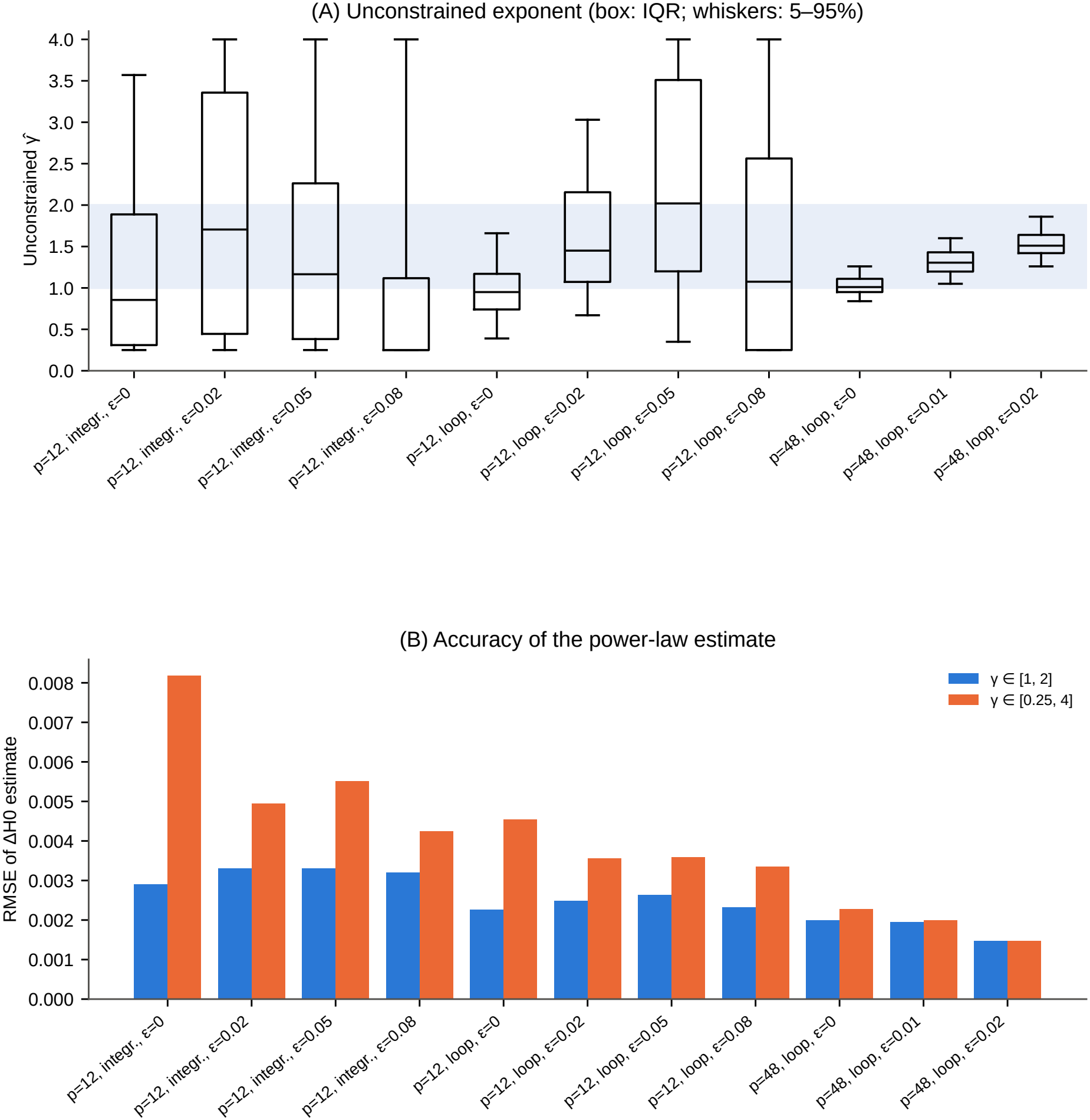
Experiment H: constrained (γ ∈ [1, 2]) against unconstrained (γ ∈ [0.25, 4]) power-law SIMEX. (A) Distribution of the unconstrained 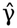 by cell; shading marks [1, 2]. (B) RMSE of the H0 change estimate for constrained and unconstrained fits.

**Figure S8.**
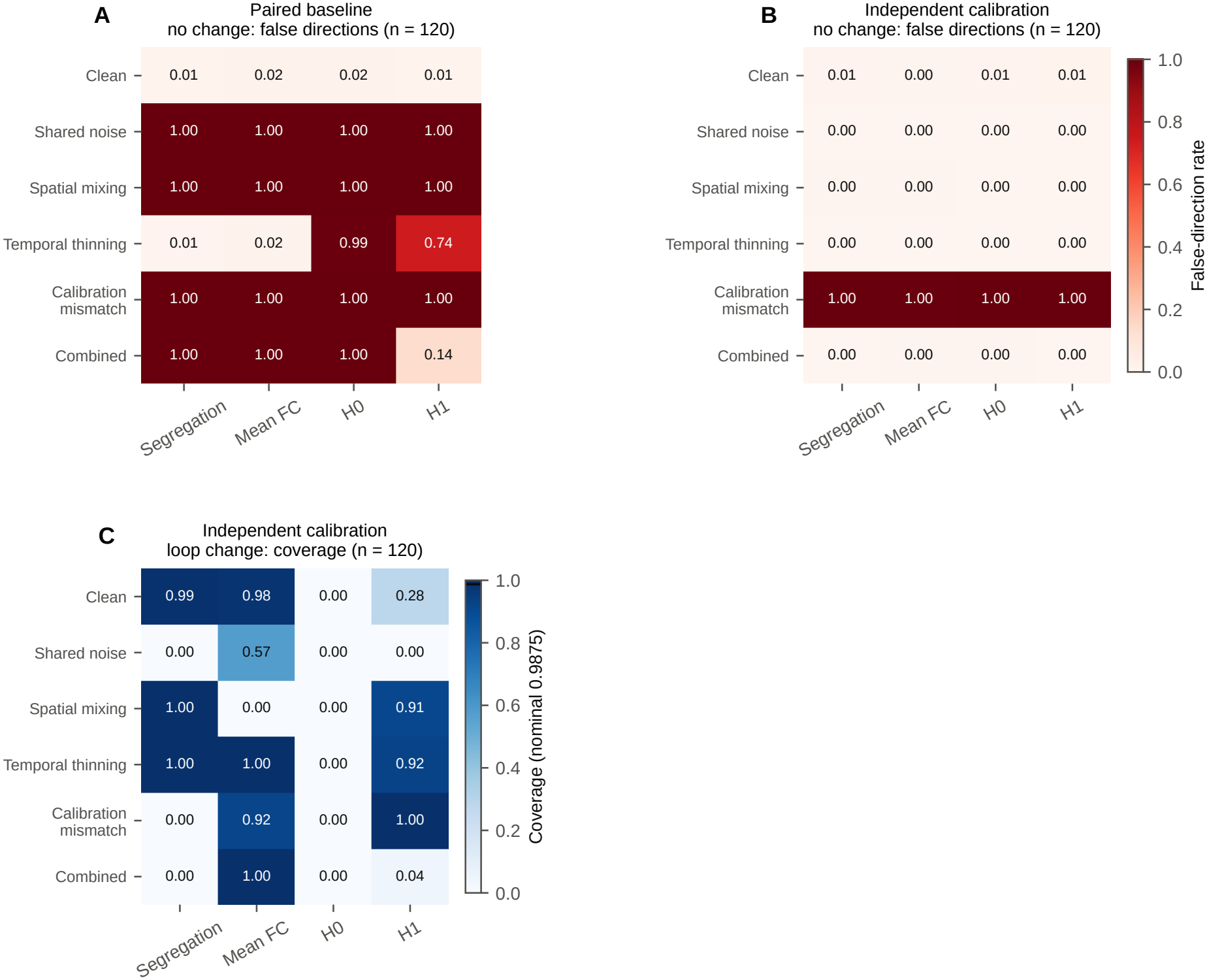
Transport of independent calibration (calibration benchmark, *n* = 120, *m* = 80; 250 replicates per cell). (A, B) False-direction rates with no network change, maximum over the three effect labels, for the paired baseline and for independent calibration. (C) Coverage of the population change under the loop change for independent calibration. The black line on the colour bar marks nominal coverage.

**Figure S9.**
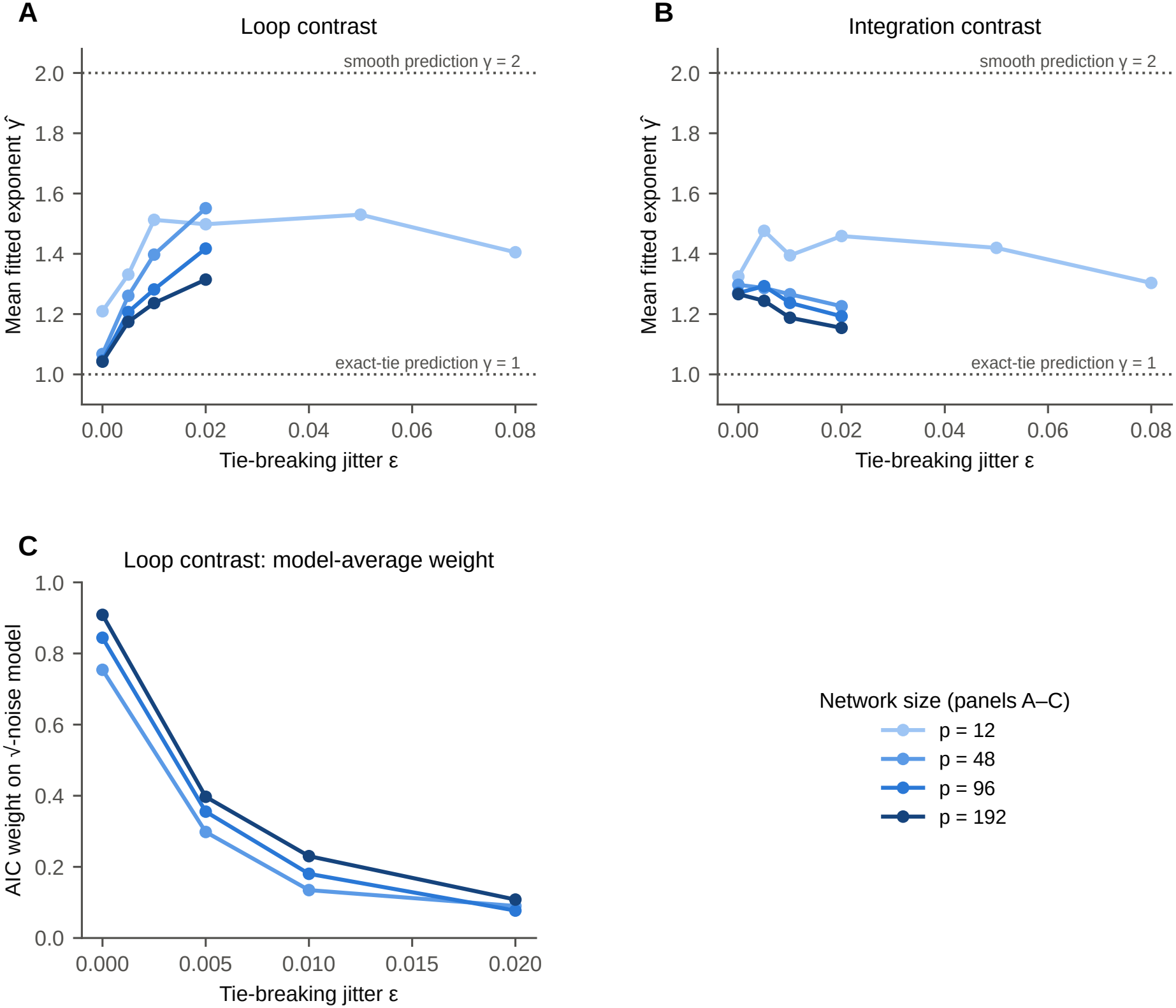
The fitted SIMEX exponent follows the predicted regimes in large networks. (A, B) Mean fitted exponent 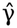 of the power-law extrapolant against tie-breaking for the loop and integration contrasts at four network sizes. Dotted lines mark the exact-tie (γ = 1) and smooth (γ = 2) predictions of Proposition 1. (C) AIC weight on the √-noise extrapolant for the loop contrast.

**Figure S10.**
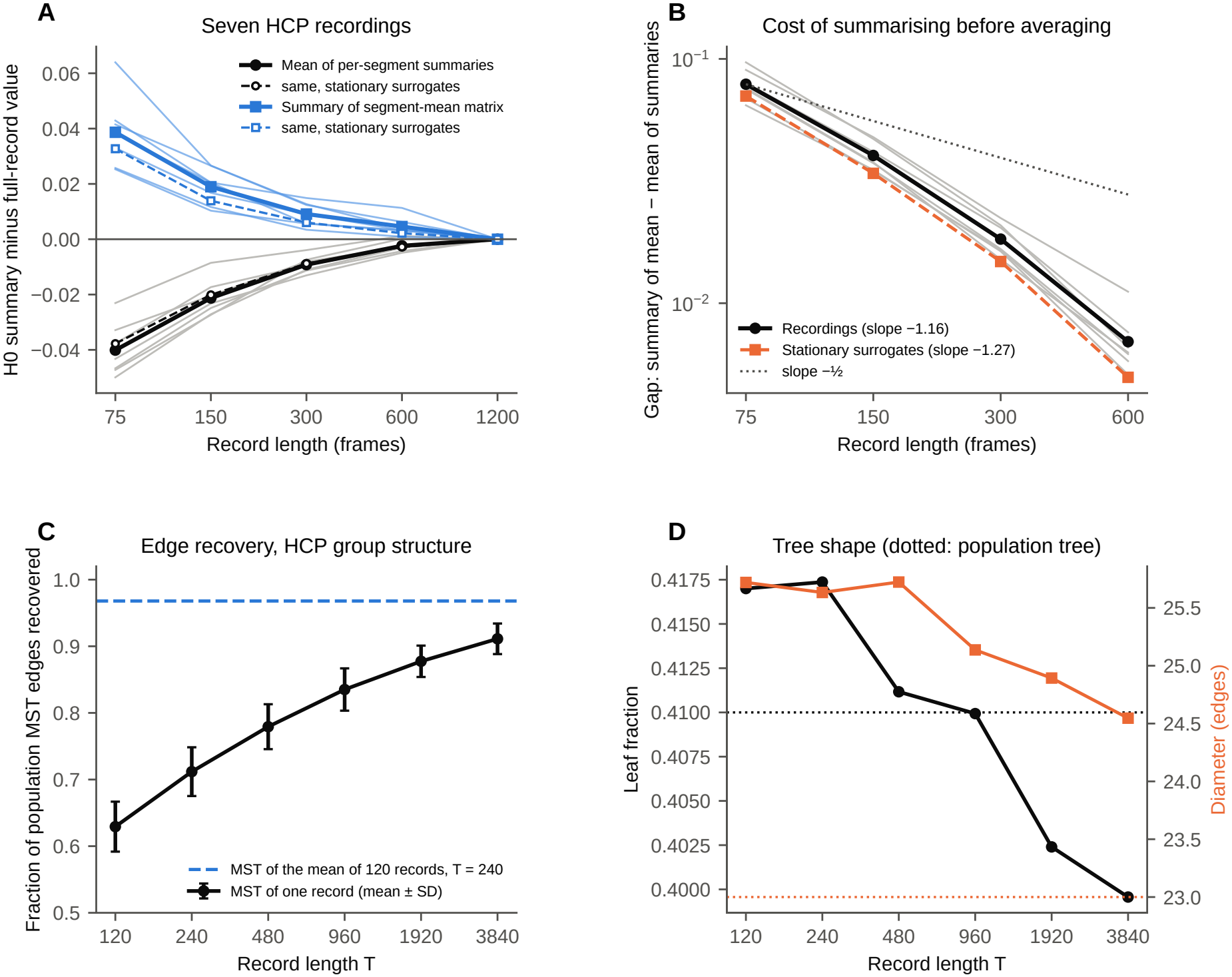
Individual recordings and the tree itself (experiments I and K). (A) H0 summary by record length in seven HCP resting-state recordings, relative to each participant’s full 1,200-frame value. Grey lines show the mean of per-segment summaries for each participant, and the black line their mean. Light blue lines show the summary of the mean segment matrix, and the blue line their mean. Dashed lines are means over 50 stationary phase-randomised surrogates per participant. (B) Gap between the two estimators against record length (log–log scale) for recordings and surrogates; grey lines are participants. (C) Fraction of the population MST’s edges recovered by the MST of one simulated record with HCP group structure (mean ± SD over 300 records), and by the MST of the mean of 120 records at *T* = 240 (dashed). (D) Leaf fraction and diameter of single-record MSTs; dotted lines mark the population tree.

**Figure S11.**
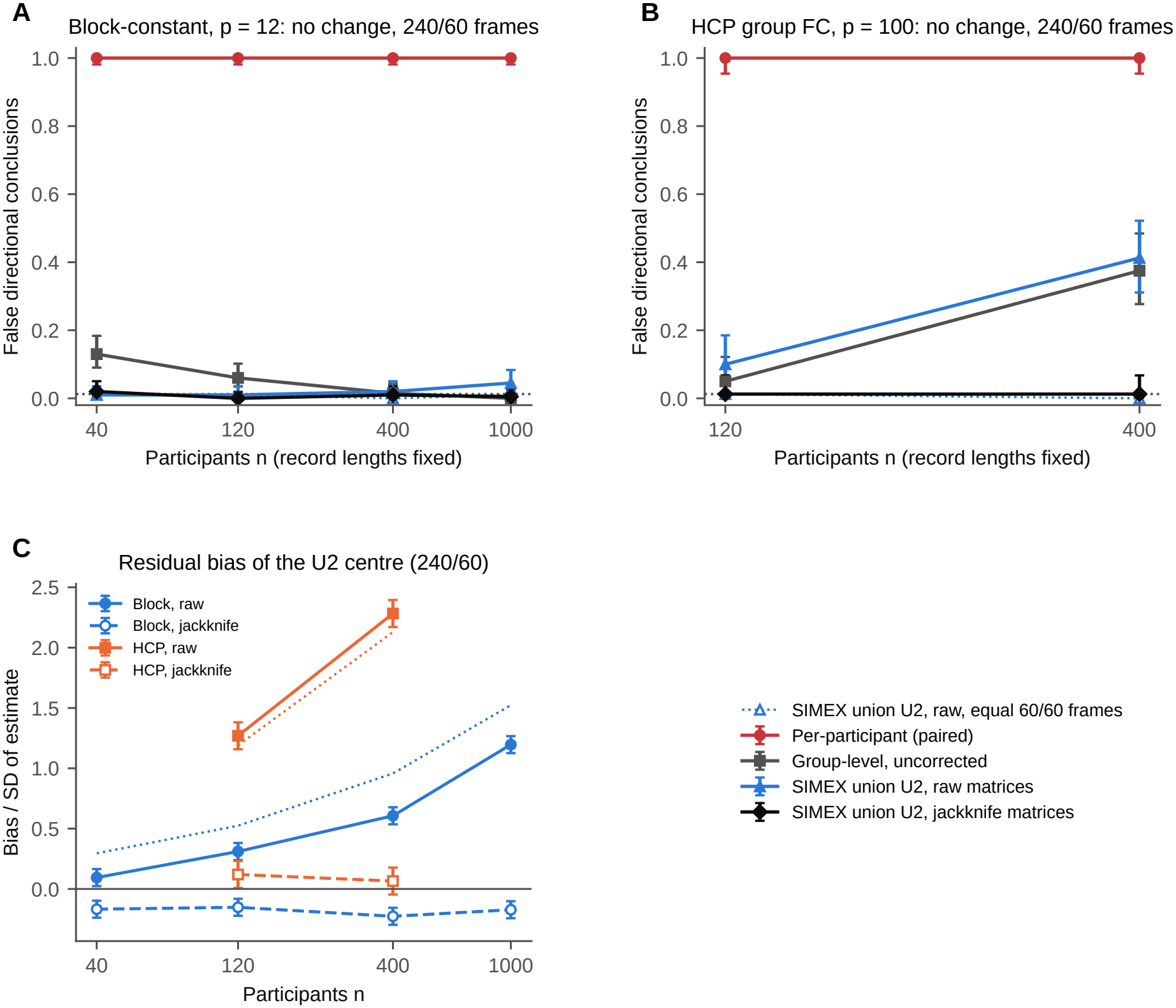
Participant number at fixed record length (experiment G; no network change). (A, B) False directional conclusions with 240/60 retained frames against the number of participants, for the block-constant structure (*p* = 12; 200 replicates per point) and HCP group connectivity (*p* = 100; 80 replicates per point): per-participant paired interval, uncorrected group-level interval, and the SIMEX union U2 computed on raw or on jackknife-debiased participant matrices. The open dotted series is U2 on raw matrices with equal 60/60 frames. Error bars are 95% Wilson intervals; the dotted horizontal line marks nominal 1.25%. (C) Mean U2 centre divided by its SD across replicates, with Monte Carlo SE bars. Dotted lines give the residual predicted from the decomposition, the null contrast *A*_60_ − *A*_240_ divided by the observed SD.

## S6 Secondary analyses: feature model, Bayesian comparators and tolerances

This section reports the feature-model analyses of the first campaign (the calibration benchmark, called the archived benchmark in code and file names). They concern a bounded, independently calibrated interval and Bayesian comparators in a ten-dimensional feature model, and the scaling of the network-level Bayesian and equivalence tolerances (experiment D). They separate three questions: whether an interval is valid under its assumptions, whether it is informative, and whether it targets the intended quantity.

### S6.1 Design

For *n* independent target participants, the paired visit difference *Y*_*i*_ ∈ ℝ^10^ had mean

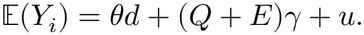

Here *d* is a unit target signature, *Q* holds two calibration directions, *E* is their target-domain shift, γ is the nuisance coefficient vector and *u* is an omitted shared bias. The first calibration direction overlaps *d* by the alignment *a* ∈ {0, 0.8, 0.98}. Design factors were:

- target sample size *n* ∈ {60, 240};
- effect θ ∈ {0, 0.08, 0.20};
- target noise SD 0.25 per feature, or a variance-matched *t*_3_ distribution;
- *m* ∈ {40, 160} calibration units per split and direction, with noise SD 0.12.

The five scenarios were:

- stable calibration;
- direction shift at the bound;
- shared bias *u* = 0.03*d* (within the bound);
- shared bias *u* = 0.12*d* (outside the bound);
- heavy tails.

Inference assumed |*γ*_*j*_| ≤ *G* = 0.2, ‖*E*_*j*_‖ ≤ *δ*_*E*_ = 0.04 and ‖*u*‖ ≤ *η* = 0.03; these are stipulated simulation bounds. Training data selected a contrast *w* = *r*/(*d*^⊤^*r*), with 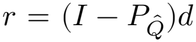. The full bounded interval was

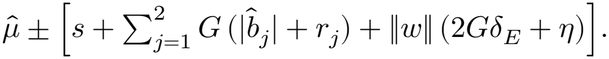

Here 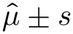 is a two-sided Student interval with total error 0.025 (0.0125 per tail), and 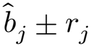 are independent validation intervals for *w*^⊤^*Q*_*j*_, each with error 0.0125. By the union bound, coverage is at least 0.95 conditional on training whenever the stipulated bounds hold. When *u* = *hd* and *w*^⊤^*d* = 1, the shared-bias term is exactly *h*. The sharper *signal-aligned* interval, which replaces ‖*w*‖*η* by η, was therefore also evaluated.

The Bayesian comparator used independent priors:

- *Q*_*kj*_ ~ *N*(0, 10^2^);
- *γ*_*j*_ ~ Uniform[−0.2, 0.2];
- *θ* ~ *N*(0, *τ*^2^);
- *u* = *hd*, with 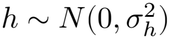.

There were four prior pairs, (*τ, σ*_*h*_) ∈ {(0.2, 0), (0.2, 0.03), (0.2, 0.1), (1, 0.1)}. Noise variances were known, and the posterior was integrated deterministically: analytically for Gaussian parameters, and by 31-node tensor Gauss–Legendre quadrature for γ. In the archived design the true nuisance coefficients were (0.2, −0.15), with *γ*_1_ on the prior boundary. Experiment C repeated the design with γ interior, (0.1, −0.075), and with γ drawn from the prior in each replicate, so that boundary effects could be separated from shared-bias effects.

### S6.2 Validity, informativeness and assumptions in the feature model

Across 108 stable or within-bound Gaussian feature conditions, the bounded interval covered at 99.9–100%, and it also covered at 100% in every heavy-tailed cell. Coverage was bought with informativeness (Figure S6A–C; Table S10). At *n* = 240 and *m* = 160, detection of θ = 0.08 fell from 16.4% at zero alignment to 0% at alignments 0.8 and 0.98, and mean width rose from 0.192 to 0.320 and 0.962. The signal-aligned bound narrowed the interval at *a* = 0.98 (width 0.722) while keeping coverage at ≥ 99.9%, but gained little power (θ = 0.20 detection 98.3% against 91.9% at *a* = 0.8; 2.5% against 0.1% at *a* = 0.98). With shared bias outside the stipulated bound (*h* = 0.12, θ = 0, *a* = 0), the bounded interval made 93.6% false directional conclusions. This is a failure under a violated assumption, not a counterexample to its conditional guarantee.

Part of the Bayesian comparator’s apparent failure came from placing the true nuisance coefficient on the prior boundary (Figure S6D). In stable conditions with θ = 0, *a* = 0.98 and *n* = 240, the zero-bias prior (τ = 0.2, σ_*h*_ = 0) covered at 68.9% with γ_1_ on the boundary. It covered at 97.9% with γ interior and 96.5% with γ drawn from the prior. Its minimum over all stable cells rose from 68.9% to 93.8–94.6%. Under shared bias outside the bound at *a* = 0.98, false-direction rates for σ_*h*_ = 0 were 100%, 91.7% and 46.7% for boundary, interior and drawn γ. For σ_*h*_ = 0.03 they were 100%, 58.2% and 39.2%. The archived contrast in Table S10 therefore combines a boundary-misspecification effect with the shared-bias effect. Widening the bias prior (σ_*h*_ = 0.1) removed most false directions in every placement, at the cost of width. Figure S4 shows the coverage of θ under shared bias outside the bound for the bounded interval and all four prior pairs.

### S6.3 Network tolerances on a common scale

The archived network Bayesian bias SDs (0.03, 0.10) and the equivalence margin (±0.02) were in raw endpoint units. The between-participant SD *s*_*f*_ of the baseline summaries was 0.019 for H0, 0.0035 for H1, 0.020 for mean FC and 0.031 for segregation. The absolute bias SDs therefore amounted to 1.6–5 *s*_*f*_ for H0, mean FC and segregation, but 8.5–28 *s*_*f*_ for H1. On the scaled metric (experiment D), a bias SD of 1 *s*_*f*_ made H1 informative in the clean loop condition (100% coverage and 100% rejection). The absolute 0.03 SD gave 100% coverage with 0% rejection. No modest scaled tolerance rescued H0: bias SDs of 0.1 and 0.3 *s*_*f*_ gave 0% coverage for the loop and integration contrasts, consistent with a bias of about 1.6 *s*_*f*_. Scaled equivalence at ±0.5 *s*_*f*_ declared null changes equivalent in up to 96% of replicates, with no false equivalence in any non-null cell (Supplementary Table S6).

## S7 Independent calibration under acquisition perturbations

### S7.1 Design

The network part of the first campaign (the calibration benchmark, called the archived network experiment in code and file names) crossed six acquisition conditions with the three effect types, the null and full change, and two budgets of target participants and calibration participants, (*n, m*) ∈ {(40, 20), (120, 80)}. The six acquisition conditions were:

- clean input;
- additive shared AR(0.8) noise;
- spatial mixing with the cyclic neighbour;
- temporal thinning (every second frame);
- calibration-covariance mismatch, in which identity-covariance calibration records replaced the modular baseline;
- a combination of these perturbations.

Independent calibration compared clean and perturbed versions of baseline calibration records and subtracted the mean endpoint shift. Target and calibration uncertainty were propagated through separate Student intervals. A paired calibration reference of this kind resembles a travelling-subject design (Yamashita et al., 2019), and the subtraction is a location-only harmonisation in the spirit of ComBat-type methods (Fortin et al., 2018; Beer et al., 2020). Comparators were:

- the paired baseline;
- calibration with calibration uncertainty ablated;
- three normal-approximation Bayesian sensitivity intervals with residual-bias SD 0, 0.03 or 0.1;
- an infeasible clean-input oracle.

The 36 null conditions comprise 12 distinct data-generating processes, each replicated under three effect labels; they are reported as replications. The budgets *n* and *m* vary together, so their effects are not separable here; the feature experiment crosses them. Experiment D replayed this design exactly. It added Bayesian bias SDs and equivalence margins scaled to each endpoint’s between-participant SD *s*_*f*_, because the archived absolute tolerances were not comparable across endpoints.

### S7.2 Results: calibration corrects acquisition shifts only when its reference transports

In the calibration benchmark with no network change, the paired baseline declared change in 100% of replicates for every endpoint under shared noise, spatial mixing and calibration mismatch, and for every endpoint except H1 (14%) under the combined perturbation (Figure S8A). Under temporal thinning it did so for H0 (99.2%) and H1 (74%) but not for the linear endpoints. Independent calibration removed these errors whenever its calibration covariance matched the target baseline: the maximum false-direction rate over endpoints and effect labels was ≤ 0.4% under shared-noise, mixing, thinning and combined conditions and 1.2% (nominal) in clean data (Figure S8B). Under calibration-covariance mismatch, calibration failed on every endpoint, with false-direction rates of 99.2–100% at *n* = 120 and 20–100% at *n* = 40. This failure did not depend on ties.

When the network did change, a shift estimated on the baseline did not generally transport to the changed network, even for linear endpoints. Under the loop change, calibrated segregation covered at 99.2% in clean data and 100% under mixing and thinning, but 0% under shared noise, mismatch and the combined perturbation (Figure S8C). Calibrated H0 covered at 0% in every condition, because calibration cannot remove a finite-record bias that is already present in clean data. Nominal coverage could also arise by accident. For integration H0 under the combined perturbation, calibration covered at 98.0% while the clean-input oracle covered at 0%; the perturbation-induced shift happened to offset the finite-record bias (calibrated bias −0.0095 against −0.0251 for the oracle). Nominal coverage on a perturbed pipeline is therefore not evidence that a pipeline is valid.

### S7.3 Limitations and a note on tolerances

In the feature-model analysis (Section S6), the bounds are stipulated rather than estimated, and the Bayesian likelihood knows the noise variances. The shared-noise generator of the calibration benchmark initialises its AR(0.8) process non-stationarily (initial variance 0.36 rather than 1); this causes a transient that is negligible at 240 frames and was left unchanged to preserve exact replay. In the network design *n* and *m* vary together. Bias priors and equivalence margins should be expressed in units of the between-participant SD of each summary: on that scale no modest tolerance rescued H0 (Table S6).

## S8 Computational integrity

All four campaign archives matched their manifests:

- calibration benchmark: 1,180 entries;
- mechanism experiments A–E: 981 files;
- tournament: 379 files;
- confirmatory run: all files, with 322 cells complete.

The calibration benchmark’s 2,124,000 method–endpoint records were independently reaggregated (maximum discrepancy 2.2 × 10^−16^), and replicate-zero replay matched in all 252 conditions. Unit tests passed on the cluster: 12 for the revision code and 20 for the confirmatory code, including bitwise replay, CPU–GPU agreement, scheduler recovery and positive definiteness of every population matrix. Two compute nodes repeatedly failed to load the user environment. Jobs were steered away from them, which changed scheduling but not seeds or code. The confirmatory run completed in 7.7 h wall time (17.3 GPU-h and 39 CPU-h) with no reclaimed or failed cells. Experiment F completed all 960 planned replicates, and experiments G–N completed every planned replicate.

## S9 Extended methods and results for experiments F–R

This section gives the full methods of experiments F–R, their full results, and the secondary analyses, which the main text summarises (main-text Sections 2.8–2.13 and 3.3–3.13). Section, figure and table numbers without the prefix S refer to the main text.

### S9.1 Methods of experiments F–L

#### Empirical correlation structure (experiment F)

Experiments A–E use block-constant networks, in which ties are exact by construction. Experiment F tests whether the mechanism matters for graded, empirical structure. It used as the population baseline *R*_0_ the group-average resting-state functional connectivity of the Human Connectome Project (Van Essen et al., 2013) in the 100-region Schaefer parcellation (Schaefer et al., 2018), as distributed with BrainSpace (Vos de Wael et al., 2020). The matrix is positive definite (minimum eigenvalue 0.054).

The analysis had three parts.

- **Near-tie structure**. We located every potential MST swap: for each non-tree edge, the gap between its length and the longest edge on the tree path it would replace. We expressed each gap in units of the standard error of the difference between the two estimated lengths at *T* = 240, estimated from 400 simulated records.
- **Level bias**. We estimated the bias of a single participant’s H0 level against record length (*T* = 120–1,920; 300 records each).
- **Inference**. We ran the generator of Section 2.2 (*n* = 120) in eight cells:
  - no change with equal 240-frame records;
  - no change with the Calgary FD ≤ 0.5 mm retained-frame counts, with frames removed either at random or in contiguous bursts of 4–12 frames, which mimics scrubbing;
  - no change with a 240/120 split under contiguous censoring;
  - two changes at *T* = 240 and 960: a segregation increase (+0.05 on within-module correlations) and an integration increase (+0.03 on between-module correlations), with seven modules defined by average-linkage clustering of *R*_0_.

Inference used the `tieaware` implementation (Section 2.15) with *B* = 2,000 bootstrap draws and 100 outer × 40 inner SIMEX draws. These settings are lighter than in the confirmatory run, because experiment F ran on two CPU cores. The design (120 replicates per cell, seeds `SeedSequence([20261112, cell, replicate])`) was fixed before the first replicate ran.

#### Participant number, residual bias and exponent identification (experiments G and H)

##### Experiment G

Section 2.4 predicts that group-level estimates keep a correlation-estimation bias *A*_*T*_ that SIMEX cannot remove, and that its importance grows as 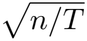. Experiment G tests this directly, together with the split-record jackknife remedy. Its design was fixed before the first replicate ran. There was no network change (*R*_1_ = *R*_0_), so every rejection is a false directional conclusion. Two structures were used: the 12-node block-constant baseline of Section 2.2, which has exact ties, and the HCP group connectivity of experiment F. Participant number varied at fixed record lengths: *n* ∈ {40, 120, 400, 1,000} for the block structure (200 replicates per cell) and *n* ∈ {120, 400} for HCP (80 replicates). Records were equal (60/60 frames) or unequal (240/60), taking the first *T*_*v*_ frames of one 240-frame AR(1) series, so record length was the only difference between visits. Each replicate was analysed four ways: the per-participant paired interval; the uncorrected group-level percentile interval; the SIMEX unions and bracketing interval on raw participant matrices; and the same group-level methods on jackknife-debiased participant matrices 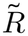. This gives the ablation requested by the decomposition: the paired interval carries both bias components at participant scale, raw group methods remove most of the selection term but keep *A*_*T*_, and debiased group methods target both. Bootstrap settings were *B* = 2,000 with 100 × 40 SIMEX draws (block) and *B* = 1,000 with 60 × 30 draws (HCP); seeds were `SeedSequence([20261114, cell, replicate])`. Separately, we estimated the two components directly, computing 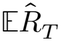 and 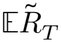 at *T* = 60 and 240 by Monte Carlo (20,000 records for the block structure, 12,000 for HCP). From these we derived *A*_*T*_, its jackknife residual, and the implied null contrast for 240/60 frames, *A*_60_ − *A*_240_.

##### Experiment H and boundary frequencies

To see how much the [1, 2] constraint on the power-law exponent matters, we refitted the SIMEX curve with γ unconstrained over [0.25, 4] and compared the result with the constrained fit. The cells were the loop and integration contrasts at *p* = 12 (ε ∈ {0, 0.02, 0.05, 0.08}; 150 replicates) and the loop contrast at *p* = 48 (ε ∈ {0, 0.01, 0.02}; 100 replicates), with *n* = 120, *T* = 240 and 100 inner draws (seed base 20261115). We also tabulated how often the constrained 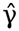 fell on either limit in every confirmatory replicate.

#### Individual recordings, generator robustness, tree shape and small samples (experiments I–L)

Four further experiments addressed questions that the preceding designs leave open.

##### Experiment I (individual recordings)

To see whether record length shifts the H0 summary in real data, we used the resting-state time courses of seven HCP participants (run REST1_LR; 1,200 frames at a repetition time of 0.72 s; 94 regions of the AAL2 atlas) that are distributed with the neurolib package, version 0.6.2 (Cakan et al., 2023). We removed a linear trend from each regional series and applied no other processing. Each run was cut into contiguous, non-overlapping segments of *L* ∈ {75, 150, 300, 600, 1,200} frames. For each *L* we computed two quantities: (a) the mean over segments of the H0 summary of each segment’s correlation matrix, which is what a per-participant analysis of an *L*-frame record estimates; and (b) the H0 summary of the mean of the segment matrices, the within-participant analogue of the group-level estimator. Both use the same frames, so their difference isolates the effect of summarising before averaging. Because *f* is concave, this difference is negative for any data; its size and its scaling with *L* are the informative quantities. A record-length effect in real data could also reflect connectivity that varies over time. To separate the two, we repeated the analysis on 50 multivariate phase-randomised surrogates per participant (Prichard & Theiler, 1994). These are stationary and linear by construction and retain the participant’s own sample correlations and power spectra, so any record-length dependence they show is produced by finite-record sampling alone.

##### Experiment J (generator robustness)

Experiment J checks the simulation results against the two generator choices most open to question, the autocorrelation and the Gaussian marginal. The loop contrast at *p* = 12, *n* = 120 and *T* = 240 was simulated with ε ∈ {0, 0.05}, AR(1) coefficient φ ∈ {0, 0.4, 0.7}, and Gaussian or Student-*t* innovations with 5 degrees of freedom scaled to unit variance (12 cells, 250 replicates each). Each replicate was analysed with the paired interval and with `tieaware` at the confirmatory settings.

##### Experiment K (tree edges and shape)

The MST literature usually analyses the shape of the tree, for example its leaf fraction and diameter (Stam et al., 2014; Tewarie et al., 2015), and not its weight. Using the HCP structure and the generator of Section 2.2, we computed three quantities for single records of *T* = 120–3,840 frames (300 records each): the fraction of the population MST’s edges present in the record’s MST, the leaf fraction, and the diameter in edges. We computed the same quantities for the MST of the mean of 120 participant matrices at *T* = 240 (40 studies). Finally, we ran null studies of *n* = 120 in which visit 1 retained either all 240 frames or a random 120 of them, and tested the per-participant change in leaf fraction and diameter with a paired *t* test at the two-sided 5% level. These null cells were planned with 100 studies each. In the first 100 the equal-record rate for the diameter was 11%, so we extended both cells to 300 studies to settle whether that was chance, and we report both counts.

##### Experiment L (small-sample follow-up)

In the confirmatory run, one unequal-record cell at *n* = 40 gave 4.0% false change for the SIMEX union (Section 3.3). Experiment L reran that cell (Calgary FD ≤ 0.5 mm counts, ε = 0.05, no change) with 1,200 fresh replicates at *n* = 40 and 600 at *n* = 120, using `tieaware` at the confirmatory bootstrap settings. Each simulated study was analysed three ways: with raw participant matrices, as in the confirmatory run; with jackknife-debiased matrices; and with raw matrices after each participant’s two visits had been subsampled at random to the smaller of their two retained-frame counts. After that run was complete we added a second part: the locked confirmatory code was rerun on a CPU for the original 400 seeds of the cell, to check that it replays, and for the next 800 seeds of the same sequence.

### S9.2 Methods of experiments M, N and P–R

#### Real recordings at scale (experiment M)

Experiment M takes the analysis of experiment I from seven recordings to a public sample of several hundred, and tests the analyses of this paper on recordings rather than on simulated series. Parts M1 and M2 were designed, and their code was tested on synthetic data, before any recording was analysed. Part M3 was added after their results had been seen. We used the resting-state time courses of 339 HCP participants that Neuromatch Academy distributes for its course projects (van Viegen et al., 2021). Each participant has four runs, two on each of two days (REST1 and REST2, each with left–right and right–left phase encoding), of 1,200 frames at a repetition time of 0.72 s. The series are averages within the 360 cortical areas of the HCP multimodal parcellation (Glasser et al., 2016). The release is described as preprocessed, without further detail in the files themselves. We removed a linear trend from each parcel series over the run and applied no other processing. All 339 participants had four complete runs with no constant or non-finite series.

##### M1 (record length)

As in experiment I, each run was cut into contiguous, non-overlapping segments of *L* ∈ {75, 150, 300, 600, 1,200} frames, and we computed the mean of the per-segment H0 summaries and the H0 summary of the mean segment matrix, in the recordings and in 20 phase-randomised surrogates per run. We also computed the leaf fraction and diameter of each segment’s MST, and the fraction of the edges of a reference MST that it contained. The reference was the MST of the same participant’s correlation matrix over the two runs of the other day (2,400 frames), so that it shared no frames with the segment. Values were averaged over the four runs of a participant. The whole analysis was repeated after regressing the global signal, the mean over parcels, out of every parcel series.

##### M2 (null test)

The two visits of a participant were the left–right runs of the two days. A fair coin decided, for each participant, which day counted as visit 0. The coin makes the two visit labels exchangeable: the target is the symmetrised reference, the average of the two days’ networks, which is the same for both labels, so the true change relative to that reference is zero. A declared change is therefore an apparent change produced by the measurement protocol, however much connectivity varies from day to day. Exchangeability of the labels does not make the two windows’ expected matrices equal once they differ in length or in position in the run; with connectivity that drifts within the run they need not be, and such differences are part of the protocol effect being measured. Each visit contributed a contiguous window of frames that started at a random position in its run. The windows had 600/600, 600/300 or 600/150 frames (visit 0 / visit 1), or the 12 Calgary FD ≤ 0.5 mm retained-frame pairs of Section 2.7, cycled over participants. A study comprised *n* = 40 or 120 participants drawn without replacement from the 339, and there were 100 studies per cell. Each study was analysed with the per-participant paired interval and with `tieaware` at the confirmatory settings. The latter was applied to three sets of participant matrices: raw; split-record jackknife; and raw after both windows of a participant had been truncated to their first frames, up to the length of the shorter window. To keep the computation feasible, M2 used a fixed random subset of 100 of the 360 parcels, drawn by seed before the run; this is the network size of experiments F and G. Studies within a cell draw from one fixed pool of participants. Given the pool, the studies are independent Monte Carlo replicates, and their Wilson intervals describe that conditional simulation uncertainty; they do not include the uncertainty about which participants and recordings entered the pool. Seeds were `SeedSequence([20261119, experiment, cell, replicate])`.

##### M3 (follow-up)

Two results of M1 and M2 prompted a follow-up, which is exploratory: the per-segment summary was not monotone in record length above 300 frames, and truncated windows of equal length differed between visits. M3 had three parts. First, for every run we computed the H0 summary, the mean correlation and the SD of the global signal in each of the eight consecutive 150-frame segments and each of the four 300-frame segments, and fitted a line to each participant’s segment values against position. Second, we repeated the per-segment analysis of M1 after removing a linear trend from every segment separately, and not only from the whole run. Third, we regenerated the participants, visit assignment and windows of the 600/300 and 600/150 cells of M2 from their seeds, and cut the longer window to the length of the shorter at a random position inside it, in place of its first frames. This gives the two visits the same mean position in the run. The first two parts used all 360 parcels and the 100-parcel subset of M2, without and with global signal regression.

#### Controls, global signal regression and a plasmode test (experiment N)

Experiment N addresses five questions that experiment M left open. Parts N1–N3 were designed, and their code was tested on synthetic data and on the seven recordings of experiment I, before it was applied to the 339 recordings; part N4 was added after the results of N2 had been seen, and part N5 after those of N4. All parts used the recordings and detrending of experiment M, and its 100-parcel subset wherever 100 parcels are stated.

##### N1 (controls and detrending)

Is the record-length dependence found in M1 a property of the tree, or of mean connectivity? For every segment of M1 we computed four endpoints alongside the H0 summary: the mean off-diagonal correlation; the SD of the off-diagonal correlations; the mean distance 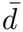 over all edges; and the selection gap 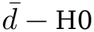, the amount by which the edges the tree selects are shorter than the average edge. A change in the H0 summary equals the change in 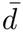 minus the change in the gap, so the two separate a shift of the whole distance distribution from the selection effect of Proposition 1. Each quantity was computed with a linear trend removed from the whole run, as in M1, and from every segment separately, as in M3; in 20 phase-randomised surrogates per run; without and with global signal regression; and for 360 and 100 parcels. For each halving of the record we regressed the per-participant H0 change on the per-participant change in mean correlation; the intercept estimates the H0 change at constant mean connectivity. We fitted within-run slopes to all five endpoints, as in M3, and recorded properties of the distributed series that constrain their undocumented preprocessing.

##### N2 (controls in the null test)

We regenerated the participants, visit assignment and windows of every M2 study from its seeds and extended each cell from 100 to 400 studies by continuing the seed sequence. The per-participant paired interval was applied to all five endpoints, on raw and jackknife matrices, without and with global signal regression, at 100 and 360 parcels. The paired H0 estimates of the first 100 studies matched those of M2 exactly.

##### N3 (plasmode)

M2 contains no true change, so it cannot measure coverage or power, and simulated participants, unlike real ones, share one population matrix. N3 combines the two designs. For each participant and scanning day, the correlation matrix of that day’s two runs (2,400 frames, 100 parcels, no global signal regression) and the median lag-1 autocorrelation of its parcels (median over participants and days 0.695) defined the participant’s truth for a visit on that day. Each simulated visit was a Gaussian AR(1) record with that coefficient and that stationary correlation matrix, so participants differ as much as the recordings do while the population change is known exactly. A coin decided which day was visit 0. A change of size δ ∈ {0, 0.05, 0.15} was planted in visit 1 by blending its truth toward a block matrix, (1 − *δ*)*R* + *δB. B* had 1 on the diagonal, 0.5 within and 0.15 between the clusters of an average-linkage clustering of the pool-mean matrix cut at seven clusters; these were three groups of 55, 32 and 9 parcels and four single parcels. Two estimands were computed from the truths, averaging over the coin: the group estimand, the change in the H0 summary of the pool-mean matrix (+0.0044 and +0.0125 for δ = 0.05 and 0.15), and the paired estimand, the mean change in individual H0 summaries (+0.0101 and +0.0282). Both are zero at δ = 0. The cells crossed δ with 600/600, 600/150 and 240/120 frames and *n* ∈ {40, 120, 240} participants drawn without replacement from the pool of 339, with 200 replicates each (5,400 in all). The estimands are pool quantities, whereas the participant bootstrap of the group-level intervals treats participants as drawn independently, so N3 measures coverage in this finite-pool design; experiment N6 repeats it with participants drawn with replacement. Each replicate was analysed with the paired interval and with `tieaware` on raw and on jackknife matrices at the confirmatory settings. Seeds were `SeedSequence([20261119, 13, cell, replicate])`.

##### N4 (group-level null test with global signal regression)

Because N2 showed that global signal regression changes the behaviour of the paired analysis, we reran the M2 null test unchanged, with the same code, seeds and three sets of matrices, on globally regressed series at 100 parcels, with 200 studies per cell; the first 100 reuse the windows of M2. Its paired H0 estimates matched those of N2 exactly.

##### N5 (matched positions with global signal regression)

M3 tested equalisation at matched positions without global signal regression only, with 100 studies per cell, while N4 showed that global signal regression changes how truncated windows behave. N5 repeats the third part of M3, with its code and seeds, on series with and without global signal regression, with 200 studies per cell: the participants, visit assignment and windows of the 600/300 and 600/150 cells of M2 at *n* ∈ {40, 120}, with the longer window cut to the length of the shorter at a random position inside it, and the SIMEX unions, the bracketing interval and the paired interval applied to the resulting raw matrices. Without global signal regression its first 100 studies are those of M3.

#### Paediatric recordings and persistence-diagram confidence sets (experiments P–R)

Experiments P–R were designed after all earlier results had been seen and are exploratory. Their designs, written into the headers of their scripts, were fixed and their code passed a self-test on synthetic data before any paediatric recording was analysed.

##### P (paediatric null test)

Two public paediatric resources were used. The first is the Autism Brain Imaging Data Exchange (ABIDE; Di Martino et al., 2014) as preprocessed by the Preprocessed Connectomes Project (Craddock et al., 2013), from which we took the typically developing controls younger than 18 years. We used the C-PAC pipeline, whose nuisance regression includes 24 motion parameters, five CompCor components and linear and quadratic trends, followed by band-pass filtering at 0.01–0.1 Hz, in its two versions without and with global signal regression, and no censoring. Regional time courses came from two atlases: a fixed 100-region subset of the 200-region CC200 parcellation (Craddock et al., 2012), drawn by seed, and the 116-region AAL atlas (Tzourio-Mazoyer et al., 2002). Screening rules were fixed in advance: a run of at least 146 frames, so that each half has at least 73; all values finite; and no constant region among those kept (Supplementary Section S3). Of 367 controls, 293 qualified, aged 6.5–17.9 years (median 12.9), from 13 sites, with runs of 146–296 frames (median 196). Each child contributed one run, so the null was built within it: the run was split into halves, and a fair coin decided which half was visit 0. Visit 0 kept its whole half. Visit 1 kept its whole half; a contiguous window of half or a quarter of it at a random position; or the frames retained by a transplanted censoring mask. The masks were the per-frame FD ≤ 0.5 mm records of the 12 Calgary participants of Section 2.7, cycled over the children of a study, with the earlier-age scan applied to visit 0 and the later one to visit 1. They censor scattered frames, as motion screening does, while remaining independent of each child’s own data. A mask longer than the half was used from a random offset, redrawn if fewer than 10 frames survived. Two Calgary scans had ended early (after 24 and 78 frames), so their masks were padded with censored frames. The cells crossed the two atlases, the two global-signal settings, the four frame plans and *n* ∈ {40, 120}, with 200 studies per cell. Every atlas and global-signal setting analysed the same children and frames. As in M2, studies draw from one fixed pool, so their Wilson intervals describe simulation uncertainty conditional on that pool. The coin over halves makes the visit labels exchangeable; the target is the symmetrised reference, the average of the two halves’ networks, relative to which the true change is zero.

The second resource is Penn LEAD, a longitudinal study of adolescents whose XCP-D derivatives (Mehta et al., 2024) are public (Sevchik et al., 2025). They provide uncensored, denoised time courses of the 156-region 4S atlas, after a 36-parameter confound model that includes the global signal, together with per-frame framewise displacement. Twenty-four adolescents had two resting runs in one session. Each run was censored with the adolescent’s own framewise displacement at 0.2 or 0.5 mm, keeping at least 40 frames per run in every case. Visit 0 was either chosen by a fair coin (200 studies per threshold, differing in the coins) or was the run with fewer retained frames (motion order). The latter mimics the direction of imbalance in a developmental study, in which the younger visit moves more, but a change declared under it may also reflect motion that censoring left behind.

Every study was analysed with the paired interval, with `tieaware` at the confirmatory settings and with the two comparators described below, on three sets of matrices: raw; split-record jackknife; and equalised, in which the longer visit was cut to the shorter visit’s number of frames. Equalisation took a contiguous window at a random position for contiguous records and, as is common in practice, a random subset of the retained frames for censored ones.

##### Persistence-diagram confidence sets

Fasy et al. (2014) built confidence sets for persistence diagrams by bootstrapping the sup-norm distance between an estimated function and its bootstrap replicates: by the stability theorem (Cohen-Steiner et al., 2007), a band for the input is a band for the diagram. We adapted this construction to the group-mean correlation matrix. Participants were resampled with replacement, with the same draw at both visits, and *c* was the 0.9875 quantile over 2,000 draws of 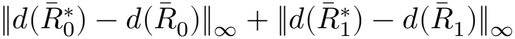, where 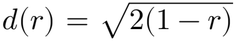 is applied elementwise and the norm is over edges. Each sorted MST edge weight is 1-Lipschitz in this norm, and the 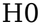 summary is their mean. So whenever the band holds, Δ̂ ± *c* contains the change in the H0 summary of the expected mean matrix, at exact ties as elsewhere (*sup-norm band*). The second comparator bootstraps the distance between diagrams directly (Chazal et al., 2018), using the largest difference between sorted deaths (*bottleneck bootstrap*). This difference bounds the bottleneck distance from above and equals it whenever every death exceeds twice the difference. That condition held in every bootstrap draw of the confirmatory and HCP analyses. It failed in at most 8% of the draws in 302 of the 18,904 paediatric analyses, mostly on jackknife matrices of very short records, where the interval is therefore wider than a bottleneck bootstrap proper. Unlike the sup-norm band, this comparator carries no guarantee at ties. Both comparators target the H0 summary of the expected mean of the finite-record matrices, as the group-level methods do, so neither removes *A*_*T*_. They are implemented in `tieaware` (module `pdband`), where a unit test checks the bottleneck computation against exhaustive matching.

##### Q and R (the comparators on earlier data)

Experiment Q applied the two comparators to every study of M2, N4 and N5 and every replicate of the N3 plasmode (200 per cell; 10,200 studies). Experiment R applied them to all 83,600 datasets of the confirmatory run. The data were regenerated by the original code and seeds, and only the analysis call was replaced. The paired estimates of all 9,400 Q studies covered by the original records equalled those records exactly (M2 holds 100 studies per cell), and the cell means of the confirmatory paired estimates agreed with the locked summaries to within 10^−16^. Seeds for P were `SeedSequence([20261120, 1, plan, n, study])` for the ABIDE data, `SeedSequence([20261120, 4, threshold, assignment, study])` for Penn LEAD, and child streams of `SeedSequence([20261120, 2, cell, study])` for the analyses; Q and R extended each original seed by a new child key.

### S9.3 Results of experiments M and N

#### Real recordings at scale (experiment M)

##### Record length (M1)

In 339 participants the per-segment H0 summary depended on record length, but not monotonically (Figure 8A; Supplementary Tables S17 and S18). Relative to the full 1,200-frame run, the mean summary was lower by 0.008 at 600 frames, 0.005 at 300, 0.011 at 150 and 0.029 at 75. Halving a record from 300 to 150 frames lowered it by 0.006 on average, in 84% of participants (*t*_338_ = −14.9), and halving it from 150 to 75 frames lowered it by 0.018, in 97% (*t*_338_ = −40.9). Stationary surrogates gave −0.009 and −0.020 for these two halvings, so finite-record sampling alone produces an effect of this size at these lengths. Longer records behaved differently. From 1,200 to 600 frames the summary fell by 0.008, in 94% of participants, where surrogates showed no change. From 600 to 300 frames it rose by 0.003, and only 43% of participants had a lower value, where surrogates fell by 0.002. The decline between 600 and 300 frames that all seven recordings of experiment I showed therefore did not replicate. Whatever separates whole runs from their halves is absent from stationary surrogates, so it reflects structure that changes within the run and not finite-record sampling; M3, below, examines it. With global signal regression the four halvings, from the longest, gave −0.012, +0.004, −0.010 and −0.028.

The summary of the mean segment matrix rose as segments shortened, by 0.082 at 75 frames against 0.062 in surrogates. The gap between the two estimators was −0.110, −0.065, −0.039 and −0.018 at 75, 150, 300 and 600 frames, a log–log slope of −0.85 (Figure 8B). Surrogates reproduced 85%, 76%, 65% and 57% of it, with a slope of −1.05. The gap is larger than in experiment I and less of it is reproduced by surrogates; the network here has 360 nodes against 94.

The tree itself was poorly determined. The MST of a full 1,200-frame run contained 35% of the edges of the MST of the same participant’s recordings on the other day, and the MST of a 150-frame segment contained 24%. This figure combines finite-record error in both trees with real day-to-day differences, so it is not an estimate of sampling error alone. Shape metrics depended on record length as well. The mean diameter fell from 35.5 edges for full runs to 30.4 for 75-frame segments, and the mean leaf fraction rose from 0.531 to 0.545.

##### Null test (M2)

Table 3 (Section 3.12) collects the false-change rates of all null tests in the HCP recordings. With equal 600-frame windows, the paired interval, the SIMEX unions and the bracketing interval each declared a change in at most 2 of 100 null studies (Figure 8D–E; Supplementary Table S19).

Shortening one visit produced two biases of opposite sign. The per-participant change was negative, as the tie law predicts: with 600/150 frames its mean was −0.012, and the paired interval declared a change in 6 of 100 studies at *n* = 40 and 7 at *n* = 120. The group-level estimate from raw matrices was positive, +0.018, which is the record-length dependence of the matrix-level estimate seen in M1. The SIMEX union U2 on raw matrices declared a change in 10 and 19 of 100 studies, and U4 in 6 and 16, all of them increases. With 600/300 frames the paired interval, U2 and U4 on raw matrices declared a change in at most 2 of 100 studies.

Two features of these results differ from the simulations. First, the paired analysis failed far less often. With the Calgary counts it declared a change in 4 of 100 studies at *n* = 120, against 80–88% in experiment F. In recordings, participants differ from one another and from day to day, and the SD of the paired difference was about 0.12, some ten times the bias; simulated participants share one population matrix. The bias does not shrink as participants are added, so at a fourfold imbalance it would reach the critical value of the paired interval at roughly 700 participants. Experiment N shows that this protection depends on preprocessing: after global signal regression the same studies gave false change in 81–84% (Section 3.12). Second, with unequal records and raw matrices the group-level intervals did worse than the paired analysis, because they are narrower around an estimate that is itself biased.

Jackknife matrices removed most of the group-level bias. At 600/150 frames and *n* = 120 the U2 estimate fell from +0.018 to +0.004, and U2 declared a change in 4 and 2 of 100 studies at *n* = 40 and 120 (U4: 1 and 2). The jackknife is a remedy for group-level estimates only. The paired analysis of jackknife matrices was the worst of all, with 16 and 62 false changes: the jackknife adds noise to each participant’s matrix, and so enlarges the tie bias of its summary. With the Calgary counts the jackknife was not sufficient. U2 declared a change in 2 and 10 of 100 studies on raw matrices and in 2 and 7 on jackknife matrices (U4: 2 and 4). These counts include visits of 12 and 48 frames for a 100-node network, and a split-record correction cannot repair records that short.

Truncating both windows to equal length worked with the Calgary counts (U2: 0 and 1 of 100) and failed where it should have been safest. With 600/150 frames, U2 on truncated windows declared a change in 7 and 13 of 100 studies, all of them decreases, and with 600/300 frames in 4 and 6. In this arm the two visits have the same number of frames. They differ in where those frames lie: the first 150 frames of a 600-frame window are centred, on average, at frame 375 of the run, and a 150-frame window drawn at random at frame 600. For 600/300 frames the centres are 450 and 600. The mean U2 estimate was −0.013 for the 225-frame offset and −0.008 for the 150-frame offset (*n* = 120), about −0.005 per 100 frames in both. With the Calgary counts, whose two windows have similar lengths and therefore similar positions, it was +0.002. This pattern points to a downward drift of the summary during the run.

##### Drift within the run (M3)

The drift was present when measured directly (Figure 8C; Supplementary Table S20). With all 360 parcels, the H0 summary of a 150-frame segment fell from 0.813 in the first segment of a run to 0.763 in the last, a difference of 0.050. The fitted slope was −0.0057 per 100 frames (*t*_338_ = −17.5) and was negative in 82% of participants; in the 100-parcel subset it was −0.0062, which matches the value inferred from the truncation arm. Over the same segments the mean correlation rose from 0.231 to 0.287 and the SD of the global signal from 0.420 to 0.520. Global signal regression reduced the slope to −0.0021 (*t*_338_ = −13.8) and did not remove it. Participants often lose wakefulness during resting-state scans (Tagliazucchi & Laufs, 2014), and a larger global-signal amplitude accompanies lower vigilance (Wong et al., 2013), so declining wakefulness is one candidate. We had no measure of arousal or of head motion, so the cause remains a conjecture. Experiment N shows that, without global signal regression, the drift of the summary was closely associated with a drift in mean correlation (below). Whatever its cause, the drift over a run is larger than the effect of halving a record, and position in the run is a confounder in its own right.

The drift also accounts for the behaviour of long records in M1 (Supplementary Table S21). When a linear trend was removed from every segment and not only from the run, the fall from whole runs to their halves became a rise of 0.011, and the change from 600 to 300 frames vanished (+0.0004). The comparison of long records is therefore governed by slow changes within the run and by how they are detrended. Shortening a record below 300 frames lowered the summary under either treatment: by 0.005 from 300 to 150 frames, in 83% of participants, and by 0.008 from 150 to 75 frames, in 79%, with segment-wise detrending.

Matching positions largely removed the failure of equalisation (Figure 8F; Supplementary Table S22). With the longer window cut at a random position, the mean centres of the two windows differed by 6 frames or fewer, against 153–229 under truncation. U2 then declared a change in 4 and 2 of 100 studies for 600/150 frames at *n* = 40 and 120, and in 1 and 1 for 600/300 frames; U4 declared 0 and 1, and 1 and 1. The mean U2 estimate was between +0.002 and +0.004 in the four cells.

No analysis was at the nominal rate in every cell of M2. U4 on jackknife matrices came closest, with at most 2 false changes per 100 studies in every cell except the Calgary counts at *n* = 120, where it had 4. Position-matched equalisation, tested in four cells, gave at most 4 per 100 for U2 and at most 1 for U4. M2 tests false change only; experiment N3 measures coverage and power with the heterogeneity of these participants (Section 3.12).

#### Controls, global signal regression and a plasmode test (experiment N)

##### The record-length effect is consistent with a selection effect (N1)

Shorter records lowered mean correlation as well as the H0 summary: from 300 to 150 frames by 0.0037, in 74% of participants, and from 150 to 75 by 0.0112, in 96% (Supplementary Table S23). A uniform fall in every correlation would lengthen every edge and so raise the H0 summary, yet the summary fell. The selection gap widened at both halvings, by 0.0072 and 0.0235, in 85% and 100% of participants, and stationary surrogates reproduced the widening (0.0092 and 0.0241). At constant mean correlation, the regressions across participants gave H0 changes of −0.0077 (*t*_337_ = −17.2) and −0.0251 (*t*_337_ = −53.0), larger than the unadjusted changes of −0.0062 and −0.0178 (Supplementary Table S24a).

Global signal regression removed the change in mean correlation (at most 0.0003 at any halving), and the H0 summary then fell by more: by 0.0097 from 300 to 150 frames, in 88% of participants, and by 0.0283 from 150 to 75, in 100% (Figure 9A–B). These results are consistent with a record-length dependence of short records that acts through selection by the tree and is partly masked in raw data by a simultaneous fall in mean connectivity. The decomposition of the H0 summary into the mean distance and the selection gap is exact, but the gap also reflects genuine spatial structure, and the regressions adjust for the mean correlation only, not for the whole distribution of edges; they are consistency checks of the mechanism, not a causal decomposition.

##### The within-run drift was closely associated with drift in mean connectivity (N1)

Without global signal regression, the per-participant slopes of the H0 summary and of mean correlation within the run correlated at −0.92, and the selection gap did not drift (+0.0001 per 100 frames, *t*_338_ = 1.0; Supplementary Table S24b). At zero drift in mean correlation the regression predicts an H0 slope of −0.0013 per 100 frames, about a quarter of the observed −0.0057. The drift found in M3 was therefore closely associated with rising mean correlation, with little change in the selection gap. After global signal regression mean correlation no longer drifted, and a smaller drift of the summary remained (−0.0021 per 100 frames, *t*_338_ = −13.8), carried by a widening selection gap (+0.0020).

##### Detrending each segment cancels the net change in raw data (N1)

With a linear trend removed from every segment, the net change from full runs to 75-frame segments was −0.0020 (*t*_338_ = −1.4; 59% of participants lower), against −0.0287 with whole-run detrending. Two large effects cancelled: mean correlation fell by 0.031, raising the mean distance by 0.0195, while the selection gap widened by 0.0214. At constant mean correlation the change was −0.0176 (*t*_337_ = −10.0). With global signal regression and segment-wise detrending the net change was −0.0202, in 81% of participants. Whether a record-length imbalance shifts the raw summary in a given study therefore depends on detrending and on how mean connectivity changes with record length in those data; the selection component was present under every treatment.

##### Preprocessing of the release (N1)

The distributed files contain no description of their processing. Their properties constrain it (Supplementary Table S25). The series keep their raw intensity scale (median about 10,700); a linear trend accounts for 12% of their variance; 7.5% of their power lies below 0.01 Hz and 26% above 0.2 Hz, so no strong high-pass and no low-pass filter was applied; and the median lag-1 autocorrelation is 0.70.

##### With global signal regression the paired analysis fails in recordings as in simulation (N2)

Without global signal regression, the paired H0 analysis at 600/150 frames declared a change in 33 of 400 null studies at *n* = 120, confirming M2 (Supplementary Table S26). Its bias (−0.012) was 0.09 of the per-participant SD of the change (0.124). Mean correlation fell in the shorter window by a similar amount (−0.011) and declared false change in 22 of 400 studies, above the nominal 5, because centring a short window removes slow shared fluctuations (Section 3.7). With global signal regression the per-participant SD of the H0 change roughly halved (0.066), because day-to-day variation in mean connectivity had been removed, and the bias roughly doubled (−0.022), to 0.33 SD. The paired analysis then declared a change in 334 of 400 studies at 100 parcels and 264 at 360, all of them decreases, and with the Calgary counts in 135 and 188. Mean correlation stayed at or below 1 false change per 100 studies under global signal regression, whereas the SD of correlations and the selection gap, the quantities through which selection acts, declared false change in 395 and 354 of 400. The finding of M2 that the paired analysis fails far less in recordings than in simulation therefore holds only without global signal regression: there, day-to-day fluctuation of mean connectivity hides the bias rather than removing it. Paired analysis of jackknife matrices was worse under both treatments (242 of 400 without and 388 with global signal regression at 100 parcels).

##### With global signal regression, group-level intervals need the jackknife (N4)

In the M2 null test repeated with global signal regression, group-level intervals on raw matrices failed too, in the opposite direction (Figure 9C–D; Table 3; Supplementary Table S27). At 600/150 frames U2 declared a change in 20% and 57% of 200 studies at *n* = 40 and 120, all of them increases (mean estimate +0.012), while the paired analysis declared a change in 30% and 81%, all decreases. A 600/300 imbalance was enough for 12% (U2) and 10% (paired) at *n* = 120. On jackknife matrices, U2 and U4 declared a change in at most 2.5% of studies (5 of 200) in every cell with 600-frame windows, and the mean U2 estimate at 600/150 frames fell to +0.003; with equal windows the paired interval, U2, U4 and the bracketing interval gave 0–2.0% on every set of matrices. With the Calgary counts the jackknife again did not suffice (U2: 4.5% and 5.0% at *n* = 40 and 120; U4: 3.5% and 4.5%). Truncating both windows to equal length gave at most 5.0% for U2 and 3.0% for U4, all decreases at 600/150 frames, as the drift found in M3 predicts.

##### Matched positions removed most of the truncation bias, with and without global signal regression (N5)

Without global signal regression, the first 100 studies of every cell reproduced the U2 intervals of M3 exactly, and with it the truncated windows reproduced the paired estimates of N4 exactly. With the longer window cut at a random position, the mean centres of the two windows differed by 6 frames or fewer, against 153–224 under truncation. With global signal regression, U2 then declared a change in at most 2.0% of 200 studies in the four cells, U4 in 1.0% and the paired analysis in at most 2.0%, against up to 5.0%, 3.0% and 4.0% after truncation (N4); the mean U2 estimate was between +0.0005 and +0.0012. Without it, U2 declared a change in at most 3.0% (6 of 200 at 600/150 frames and *n* = 120, all increases; Wilson 95% interval 1.4–6.4%), U4 in at most 1.0% and the paired analysis in at most 3.0%, and the mean U2 estimate was between +0.0018 and +0.0050 (Table 3; Supplementary Table S29). The lower Wilson bound of that cell exceeds the nominal 1.25%, so without global signal regression matching positions reduced false change from up to 13% to a few per cent but did not bring every cell to the nominal rate.

##### With real heterogeneity, group-level intervals kept their coverage (N3)

In the plasmode the per-participant SD of the paired change was 0.080–0.093, against about 0.02 in the simulation campaigns (Supplementary Table S28). With equal records the paired interval covered its own target, the mean change in individual topology, at 0.975–0.995: the planted change altered the tie structure of individual networks little, so the per-visit biases cancelled (Proposition 1c). With unequal records its bias was −0.040 (600/150 frames) and −0.031 (240/120), 0.45 and 0.33 of the per-participant SD, enough to reach the critical value of the interval at about 30 and 55 participants. Under the null its coverage was 0.425 at *n* = 40 and 0 at *n* = 240 (600/150 frames). When the true change was an increase (δ = 0.15; paired estimand +0.028), it declared a decrease in a proportion 0.155, 0.475 and 0.890 of studies at *n* = 40, 120 and 240 (Figure 9F).

The group-level intervals covered the group estimand at 0.960 or more in every cell for U2 on raw matrices (pooled over cells 0.982), 0.965 or more for U2 on jackknife matrices (0.986) and 0.980 or more for U4 on jackknife matrices (0.992), against nominal 0.9875 (Figure 9E). Under the null they declared a change in at most 4.0%, 3.5% and 2.0% of studies, and under a planted change they declared one in the wrong direction in at most 1.5%. U2 on raw matrices had a small upward bias with unequal records (+0.002 to +0.005), which the jackknife reduced (about +0.001 averaged over cells). Power was modest. For the larger change (group estimand +0.0125), U2 on jackknife matrices declared the increase in a proportion 0.085, 0.255 and 0.450 of studies at *n* = 40, 120 and 240 with 600/150 frames, and 0.095, 0.275 and 0.570 with 600/600 frames; for the smaller change (+0.0044) no SIMEX union, bracketing or uncorrected group-level interval exceeded 0.160 in any cell. The two estimands differ in size, so these rates are not directly comparable with the paired analysis’s 0.790 at *n* = 120 with equal records. The paired bias in the plasmode exceeded that in the recordings (−0.040 against −0.012 without and −0.022 with global signal regression, at 600/150 frames); the plasmode’s stationary AR(1) records do not reproduce every feature of the recordings, so it is a stress test of the paired analysis rather than a prediction of its failure rate.

##### Sampling with replacement (N6)

N6 repeated N3 exactly except that each study drew its *n* participants with replacement from the pool of 339 (seed key 16 instead of 13; 200 replicates per cell at *n* = 40 and 120 and 400 at *n* = 240, 7,200 in all; designed and locked before it was run, after the presubmission review). Studies then contained on average 37.8, 101.1 and 172.2 distinct participants. A self-test confirmed that, with sampling switched back to without replacement, the N6 code reproduces N3 replicates exactly. All 240 record files matched their SHA-256 hashes, and the summaries recomputed locally from the records were identical to those computed on the cluster. Results are in Table S37 and main-text Section 3.12. Drawing participants with replacement changed little. Pooled coverage was 0.979 for U2 on raw matrices, 0.987 for U2 on jackknife matrices and 0.992 for U4 on jackknife matrices, against 0.982, 0.986 and 0.992 without replacement; the lowest cell was 0.950 for U2 and 0.970 for U4, both in the null cell with equal 600-frame records at *n* = 40, where U2 declared a change in 10 of 200 studies (5.0%, Wilson 95% interval 2.7–9.0%). Across the 27 cells, no coverage differed between the designs by more than 2.3 Monte Carlo SEs. The empirical SD of the estimates stayed close to the SE implied by the intervals under both designs (median ratio 0.96–1.06 for the percentile and paired intervals), far from the finite-population factors of 0.94, 0.81 and 0.54 at *n* = 40, 120 and 240 that a finite-pool distortion would produce, because most of the variance comes from the simulated records, which are drawn afresh in every replicate. For the group-level intervals, pooled coverage changed by at most 0.0031 between designs, the largest cell-wise difference was 2.26 Monte Carlo SEs over 27 cells, and wrong-direction declarations with a planted change stayed at or below 0.5% for U2 and 0% for U4. Pooled over the nine null cells, U2 declared a change in 1.9% of studies with replacement and 2.1% without, against nominal 1.25%. The empirical SD/implied SE ratios were 1.02–1.06 at *n* = 40 under both designs, so the intervals were slightly narrow in small samples whichever way participants were drawn.

### S9.4 Results of experiments P–R

#### In children, unequal records produced both biases (P, ABIDE)

With equal halves, every analysis declared a change in at most 3% of studies (6 of 200) in all eight cells (Supplementary Table S30). Shortening visit 1 to half or a quarter of its half made the paired analysis declare a change in 197–200 of 200 studies in each of the 16 cells, all of them decreases, on raw and jackknife matrices alike (Table 4; Figure 10A–B). Its bias was −1.24 per-participant SDs at half the frames and −2.67 at a quarter (median over cells), far beyond the −0.09 SD of the HCP null studies without global signal regression. Here the records were short (a median of 98 frames per half) and both visits came from one run, so the change between visits varied less across participants (SD 0.065 at half the frames, without global signal regression, against 0.124 between HCP days). Group-level intervals on raw matrices failed in the opposite direction, as in HCP. U2 declared a change in 6–193 of 200 studies across the same 16 cells, U4 in 4–192, and every one was an increase; failures were most frequent at a quarter of the frames, at *n* = 120 and with global signal regression (up to 96.5%). On jackknife matrices U2 declared a change in at most 3.0% of studies (6 of 200) in any of the 32 cells, and in 0.9% pooled over cells (60 of 6,400). U4 did so in at most 2.0% (0.6% pooled, 36 of 6,400) and the bracketing interval in at most 2.5%. Equalised windows also worked for the group-level intervals (U2 at most 4.0%, U4 at most 3.5%) and, here, for the paired analysis (at most 3.0%), because a window cut at a random position from the same half has the same expected position as the shorter window.

##### Equal frame counts were not equal information (P, ABIDE)

With the transplanted Calgary masks, visit 0 retained 80 and visit 1 retained 91 frames on average. The paired analysis declared a change in up to 11% of studies (22 of 200) on raw matrices, 15% on jackknife matrices and 22.5% (45 of 200) after the counts had been equalised by subsampling. Its bias was −0.16 per-participant SDs both before and after equalisation. The group-level intervals were unaffected: U2 declared a change in at most 3.5% of studies on raw matrices and 2.5% on jackknife and equalised matrices, and U4 in at most 3.0% and 2.0%. Equalising counts did not equalise information because the masks also differ in where they leave frames. In particular, two of the Calgary scans had stopped early, so in about a sixth of the children visit 1’s frames were confined to the first 24 or 78 frames of its half, while a random subset of visit 0’s frames spread across the whole half. A mechanism check confirmed that this matters (Figure 10C; Supplementary Table S35). With 100 regions and a 98-frame window, *k* contiguous frames gave a lower H0 summary than *k* frames scattered over the window in 98–100% of windows. With band-pass filtering as in ABIDE, the difference was −0.25, −0.15 and −0.06 for *k* = 12, 24 and 48, 7.7, 5.5 and 3.5 times its SD; under AR(1) dynamics with coefficient 0.7 it was −0.05 to −0.08. Autocorrelated frames that are close in time carry overlapping information, so a contiguous record behaves like a shorter one.

##### With their own censoring, adolescents showed the paired failure in one direction only (P, Penn LEAD)

With framewise displacement at most 0.2 mm, the 24 adolescents retained 291 frames per run on average, and 422 at 0.5 mm. When a coin chose visit 0, every analysis declared a change in at most 3.5% of 200 studies (paired at most 3.0%, U2 3.5%, U4 2.5%, bracketing 3.0%; Supplementary Table S31). When visit 0 was the more censored run, it retained 241 frames against 342 (0.2 mm) and 353 against 492 (0.5 mm). The paired analysis then declared an increase at both thresholds (+0.034 and +0.036; 0.84 and 0.97 per-participant SDs). It did so on jackknife matrices too, and in all 50 studies in which the counts had been equalised by subsampling. U2, U4 and the bracketing interval included zero in every study; on raw and jackknife matrices their estimates lay between −0.018 and −0.024 and their upper limits between +0.001 and +0.007 (Figure 10D). The sign of the paired change is what the tie law predicts for the shorter visit. With 24 adolescents and one study per threshold, we cannot tell whether the opposite lean of the group-level estimates reflects residual motion artefact, correlation-estimation bias or chance.

##### Persistence-diagram confidence sets were conservative in the tested designs (P–R)

Neither comparator declared a false change in any of the 6,900 paediatric studies or the 4,800 HCP null studies, on any set of matrices (Supplementary Tables S30–S32). In the confirmatory grid, both covered the truth in all 280 coverage cells, at exact ties included, and neither gave a false direction under unequal records (Supplementary Table S34). The cost was width. In the cells of criterion C4 their median width was 6.0 (sup-norm band) and 4.2 (bottleneck bootstrap) times that of the paired interval, against 1.15 for U2 and 1.16 for U4, so both fail that criterion; in the large networks of C3 the ratios were 9.9–13.2 and 5.6–6.8. In the 208 confirmatory cells with a true change they excluded zero in 36% and 52% of datasets, against 73% for U2 and U4 (Figure 10E). In the plasmode both covered the group estimand in every cell and never detected the planted change, at any number of participants (Figure 10F; Supplementary Table S33). Their mean widths were 0.26 and 0.15, against a median of 0.038 for U2 on jackknife matrices, which detected the larger change in up to 57% of studies. In ABIDE they were 12 and 6 times as wide as U2 (median over cells), and in Penn LEAD 17–18 and 9–10 times. Both comparators bound the H0 summary through its worst-case movement: the largest change in any of the *p*(*p* − 1)/2 edges, or in any of the *p* − 1 deaths. In these designs that bound avoided false change at the cost of width and power. The stability argument guarantees containment only on the event that the input band covers, and the band’s bootstrap quantile carries its own sampling assumptions, so the absence of false changes here does not establish validity elsewhere.

### S9.5 Full results of experiments F–L

#### Small-sample follow-up (experiment L)

Experiment L examined this cell further (Supplementary Table S14). A replay of the locked confirmatory code on a CPU reproduced the original 400 replicates exactly, with 16 false changes for U2. Continuing the same seed sequence for 800 more replicates gave 12 (1.5%; Wilson interval 0.9– 2.6%). An independent run of 1,200 fresh replicates with `tieaware` gave 17 for U2 (1.4%; 0.9–2.3%), 1.3% for U4 and 1.4% for the bracketing interval. The 4.0% of the first 400 replicates is therefore most plausibly a chance excursion, and the cell is consistent with nominal behaviour. The follow-up did show the small residual that Section 2.4 predicts for unequal records. With raw matrices the U2 estimate was biased upward by 0.17 SDs at *n* = 40 and 0.32 SDs at *n* = 120, and 14 of its 17 false changes at *n* = 40 were positive. Jackknife-debiased matrices reduced the bias to 0.03 and 0.06 SDs. Equalising each participant’s retained frames reduced it to 0.00 and 0.05 SDs. Under these two analyses the U2 false-change rate was 1.0–1.9%.

#### Empirical correlation structure and tree shape (experiments F and K)

The empirical group connectivity contains many near-ties (Figure 7A). Of the 4,851 non-tree edges, 233 could swap into the MST with a gap smaller than one standard error of the estimated length difference at *T* = 240. The smallest gap was 0.02 standard errors. By the two-tree crossover of Proposition 1(d), *T* ≈ *v*^2^/*δ*^2^ applied to each gap separately, resolving the 20 smallest gaps would need a median of about 34,000 frames, roughly 19 hours at a 2-s repetition time.

These near-ties change the tree itself, and not only its weight (experiment K; Figure S10C–D; Supplementary Table S15). The MST of a single 240-frame record contained on average 71% of the edges of the population MST. The figure was 63% at 120 frames and still only 91% at 3,840. The MST of the mean of 120 participant matrices at 240 frames contained 97%. Shape metrics moved less. The mean leaf fraction of a 240-frame record was 0.417 against 0.410 for the population tree, and the mean diameter was 25.6 edges against 23; both differences are small relative to the between-record SDs (0.028 and 3.3). The shift in leaf fraction was nevertheless enough to register. In null studies of 120 participants in which one visit retained half the frames, a paired *t* test at the 5% level declared a change in leaf fraction in 19.7% of 300 studies, against 2.7% with equal records.

The diameter showed no such effect (4.0% against 5.7%).

A single participant’s H0 level was biased by −0.0126 at *T* = 240, or 0.83 per-record SDs (Figure 7B). Over 120–1,920 frames the bias decayed with slope −0.95, so graded empirical structure sits in the crossover regime rather than at exact ties. Bias/SD fell from 1.30 to 0.33. Longer scans therefore help, but slowly: at *n* = 120 a bias of 0.33 SD is still about 3.6 standard errors of a group mean.

With equal 240-frame records and no change, every method declared change in 2.5–3.3% of replicates (Figure 7C; Supplementary Table S9a). Unequal records turned the level bias into false change. With the Calgary FD ≤ 0.5 mm counts, the per-participant analysis declared change in 88.3% of null replicates when frames were removed at random and in 80.0% when they were removed in contiguous bursts. A 240/120 split with contiguous censoring gave 99.2%.

The group-level intervals in Figure 7C held false change at 0.8–5.0% across these cells: 0.8–3.3% for the uncorrected group-level interval, 3.3–5.0% for the bracketing SIMEX interval and 1.7–3.4% for the four-way union. The κ = *n*^1/3^ numerical-delta interval reached 10.0% in one cell. These rates are a large improvement on the 80–99% of the paired analysis, but several are above the nominal 1.25%. The equal-record cell shows a similar excess for all methods, and with 120 replicates and the lighter bootstrap the Wilson upper bounds reach about 10%. Experiment F therefore shows that the group-level methods greatly reduce false change in empirical structure. It does not establish nominal calibration there.

For the two changes studied, the per-participant bias largely cancelled between visits (bias 0.0005– 0.0023). The paired analysis covered at 88.3% for the segregation change at *T* = 240 and at 95.0– 97.5% elsewhere. The group-level methods covered at 97.5–100% throughout (Figure 7D; Supplementary Table S9b). In this structure the group-level noise is small relative to most near-tie gaps, so the uncorrected group-level estimate was already nearly unbiased. The SIMEX corrections then cost little: median width 0.0086 against 0.0083 (Supplementary Table S9c), and power for the integration change at *T* = 240 was 0.62 against 0.60 for the uncorrected group-level interval and 0.53 for the paired analysis. Mean 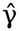 was 1.00–1.29. Where the SIMEX curve is nearly flat, 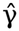 is weakly identified and should not be over-interpreted.

#### Record-length dependence in individual recordings (experiment I)

In the seven HCP recordings, the per-segment H0 summary fell at every halving of the record from 600 to 75 frames in every participant (experiment I; Figure S10A; Supplementary Table S16). Between 1,200 and 600 frames it fell in five of the seven. Relative to the full 1,200-frame record, the mean summary was lower by 0.002 at 600 frames, 0.009 at 300, 0.021 at 150 and 0.040 at 75. Halving a record from 300 to 150 frames lowered it by 0.012 on average (range 0.005–0.020; paired *t*_6_ = −6.2, *p* < 0.001), and halving it from 600 to 300 frames lowered it by 0.007 (range 0.005–0.008). These shifts are 2.4 and 5.6 times their between-participant SD. Even this sample of seven would therefore report a change between two visits that differed only in retained frames.

The summary of the mean segment matrix moved the other way, rising by 0.039 at 75 frames. Two things contribute. One is the positive correlation-estimation bias *A*_*T*_ of Section 2.4. The other is that centring each short segment removes slow fluctuations that contribute to correlations over the full record, so a shorter record estimates a slightly different matrix. Record length therefore also changes the matrix-level estimate, which is a further reason to equalise it across visits.

The gap between the two estimators uses the same frames and isolates the effect of summarising before averaging. It was −0.079, −0.040, −0.018 and −0.007 at 75, 150, 300 and 600 frames, a log–log slope of −1.16 (Figure S10B). This is close to the slope of −0.95 found for simulated records with HCP group structure (Section 3.6), and far from the exact-tie rate. Stationary phase-randomised surrogates reproduced 90%, 85%, 81% and 74% of the gap (mean over participants), and nearly all of the record-length shift of the per-segment summary (−0.011 against −0.012 for 300 to 150 frames). Most of the record-length dependence in these recordings is therefore what finite-record sampling of a stationary process produces. The remainder is compatible with connectivity that varies over time. With seven participants and one minimally processed run each, this is an illustration that the effect exists in real recordings. It is not an estimate of its size in any study population, and it does not test the corrections. Experiment M does both in 339 participants (Section 3.11).

#### Participant number at fixed record length (experiment G)

Experiment G confirmed both parts of the decomposition in Section 2.4 (Figure S11; Supplementary Table S12). With equal 60-frame records and no change, every method declared change in 0–1.5% of replicates in both structures at every *n*, as the cancellation of *A*_*T*_ predicts. With 240/60 frames, the per-participant analysis declared change in 100% of replicates in every cell, and its bias was 8 to 40 standard deviations of the estimate, growing with 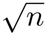 (Proposition 1c).

The raw group-level estimates removed most of this bias, but not all of it. With the SIMEX union U2 on raw participant matrices, bias divided by the SD of the estimate rose with *n*: from 0.09 at *n* = 40 to 1.20 at *n* = 1,000 in the block structure, and from 1.27 at *n* = 120 to 2.28 at *n* = 400 in the HCP structure. False change rose with it, to 4.5% at *n* = 1,000 (block) and 41.2% at *n* = 400 (HCP). The Monte Carlo decomposition predicts this residual. The correlation-estimation bias of the H0 summary was *A*_60_ = 0.0026 and *A*_240_ = 0.0005 for the block structure, and 0.0049 and 0.0012 for HCP. The implied null contrasts, 0.0021 and 0.0036, match the observed U2 bias of 0.0017 at *n* = 1,000 and 0.0039 at both HCP sample sizes (Table S12d). The block structure has exact ties, so part of the residual there is selection that SIMEX does not fully remove. The U4 union and the bracketing interval behaved the same way. The uncorrected group-level interval reached 0% false change in the block structure at *n* = 1,000 only because its negative selection bias offset the positive correlation-estimation bias: its bias/SD crossed from −0.75 at *n* = 40 to +0.44 at *n* = 1,000.

Jackknife-debiased participant matrices removed the residual. The jackknife reduced |*A*_*T*_ | to at most 0.0004, and the implied null contrast to 0.0002 (block) and −0.0003 (HCP). With these matrices, the U2 union declared change in 0–2.0% of replicates in every cell, against nominal 1.25%. Its bias/SD stayed between −0.23 and 0.12, and did not grow with *n*. The U4 union and the bracketing interval gave 0–2.5%. Intervals were 8–9% wider than with raw matrices. Debiasing did not help the uncorrected group-level interval, whose false-change rate rose to 16–22% in the block structure, because the jackknife inflates the noise at the shorter visit and with it the uncancelled selection term. The jackknife therefore addresses the leading term of *A*_*T*_, and the SIMEX unions address the selection term; both were needed.

#### Exponent identification and the [1, 2] constraint (experiment H)

In the confirmatory run the constrained exponent often sat on a limit (Supplementary Table S11b). Pooled over all fits it was at 1 in 48.2% and at 2 in 18.9%. Where the theory predicts γ = 1, hits at the lower limit are expected, because a fit to noisy data falls below 1 about half the time: for the loop contrast at exact ties, 34–49% of fits were at 1 in every network size. Where the limits should not bind, the pattern differed by network size. For the loop contrast with ties broken at *p* ≥ 48, at most 9% of fits were at 1 and at most 7% at 2. At *p* = 12, 25–55% of fits were at 1 and up to 41% at 2. For the permutation contrast, whose topological change is zero and whose SIMEX curve is flat, 77–81% were at 1.

Experiment H shows what the constraint does (Supplementary Table S11a and Figure S7). At *p* = 48 the exponent was well identified. Unconstrained fits had median 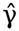 1.01, 1.31 and 1.51 at ε = 0, 0.01 and 0.02, with interquartile ranges inside [0.95, 1.64], and the constrained and unconstrained estimates agreed closely (RMSE 0.0015–0.0023 for both). At *p* = 12 it was not. Unconstrained 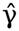 was widely dispersed: for the loop contrast at ε = 0.05 its interquartile range was 1.20–3.51, and 51% of fits exceeded 2. Constraining γ to [1, 2] reduced the RMSE of the estimate from 0.0033–0.0082 to 0.0023–0.0033. In small networks, therefore, the constraint acts as regularisation of a weakly identified exponent, and it improves accuracy. Exponents above 2 are possible in the crossover (Section 2.4), so 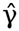 at the upper limit should not be read as evidence of the smooth regime.

#### Robustness to autocorrelation and non-Gaussian innovations (experiment J)

The tie law did not depend on the generator’s autocorrelation or on Gaussian innovations (experiment J; Supplementary Table S13). At exact ties the paired bias grew with autocorrelation, from 0.031 at φ = 0 to 0.050 at φ = 0.7 with Gaussian innovations, as the effective record length fell. Its ratio to the per-participant SD nevertheless stayed between 1.52 and 1.61 in all six cells; the generator used elsewhere (φ = 0.4, Gaussian) gave 1.61. With ties broken (ε = 0.05) the ratio was 0.87–0.98. Heavy-tailed innovations changed the ratio by at most 0.05. The paired interval covered at 0% in all 12 cells.

The group-level intervals were similarly unaffected. The SIMEX union U2 covered at 0.976–1.000, U4 at 0.984–1.000 and the bracketing interval at 0.976–1.000, against nominal 0.9875. The lowest value for U2 occurred with *t*_5_ innovations at ε = 0.05 and φ = 0; with 250 replicates its 95% Wilson interval is 0.949–0.989. The uncorrected group-level interval covered at 0.54–0.62 at exact ties, as in the confirmatory run. These checks cover one contrast in a 12-node network; they show that the results do not hinge on φ = 0.4 or on Gaussian tails, not that they hold for every noise structure found in fMRI.

### S9.6 Secondary analyses: calibration transport and feature model

Independent calibration, in which an acquisition-induced shift is estimated on separate participants and subtracted, removed false change under every acquisition perturbation when the calibration covariance matched the target baseline: the maximum false-direction rate was ≤ 0.4% under shared noise, spatial mixing, temporal thinning and their combination (Supplementary Section S7, Tables S4a and S4b, and Figure S8). When the calibration covariance did not match, it failed on every endpoint (99.2–100% false change at *n* = 120). When the network changed, a shift estimated on the baseline did not generally transport to the changed network, even for linear endpoints, and calibrated H0 covered at 0% in every condition, because calibration cannot remove a finite-record bias that is present in clean data. Nominal coverage could also arise by accident: for one contrast under a combined perturbation, calibration covered at 98.0% while a clean-input oracle covered at 0%, because the perturbation happened to offset the finite-record bias. Nominal coverage on a perturbed pipeline is therefore not evidence that the pipeline is valid.

The feature-model analyses are in Supplementary Section S6. The bounded calibrated interval in the feature model covered at 99.9–100% when its stipulated bounds held, but became uninformative as calibration and target directions aligned. When a shared bias lay outside the bound, it declared false change in up to 93.6% of replicates. Bayesian comparators were sensitive to where the true nuisance coefficient lay relative to the prior. On a scale set by each endpoint’s between-participant SD, no modest bias tolerance rescued H0, consistent with a bias of about 1.6 SD.

### S9.7 Sensitivity of the confirmatory results to the interval level

Every interval was run at the per-endpoint level 0.0125. The paired interval, the single-extrapolant SIMEX intervals, U2 and the bracketing interval are built from *t* or normal quantiles of quantities that the archived replicate records determine, so they can be recomputed exactly at α = 0.05 without new simulation; U4 and the percentile and numerical-delta intervals use bootstrap quantiles that were not stored, so they cannot (Supplementary Table S36). The recomputation reproduced every archived coverage and false-direction flag at the confirmatory level. At nominal coverage 0.95, U2 covered at 0.964 pooled over the 280 coverage cells, with minimum observed coverage 0.928 over the C1 cells and 0.935 over the C3 cells; for a perfectly calibrated 95% interval, the C1 minimum would average 0.919 (5th percentile 0.904). Its lowest cell overall was 0.876 (219 of 250 replicates), the same cell as at the confirmatory level: the permutation contrast at *n* = 40 with participant heterogeneity. At the 0.05 level this is undercoverage beyond Monte Carlo error. It is the only one of the 280 cells whose shortfall remains significant after a Bonferroni correction over cells (binomial *p* = 4 × 10^−6^), whereas at the confirmatory level no cell’s shortfall does, for U2 or for U4. Under the unequal-record nulls of C2 its worst-cell false-direction rate was 7.25% at *n* = 120 (29 of 400 studies), against a mean of 7.2% for the maximum of a calibrated interval over 21 cells, and 4.4% pooled over all 42 cells. The bracketing interval behaved almost identically, and the paired interval again covered at 0% at exact ties. At the 0.05 level, U2 and the bracketing interval therefore met the benchmark on average and in the worst cells of C1–C3, but both clearly undercovered in one small-sample cell with participant heterogeneity; the evidence for the 0.0125 level is stronger, and for U4 it is confined to that level.

## References

Armstrong, T. B., & Kolesár, M. (2020). Simple and honest confidence intervals in nonparametric regression. Quantitative Economics, 11(1), 1–39. 10.3982/QE1199

Beer, J. C., Tustison, N. J., Cook, P. A., Davatzikos, C., Sheline, Y. I., Shinohara, R. T., & Linn, K. A. (2020). Longitudinal ComBat: A method for harmonizing longitudinal multi-scanner imaging data. NeuroImage, 220, Article 117129. 10.1016/j.neuroimage.2020.117129

Birn, R. M., Molloy, E. K., Patriat, R., Parker, T., Meier, T. B., Kirk, G. R., Nair, V. A., Meyerand, M. E., & Prabhakaran, V. (2013). The effect of scan length on the reliability of resting-state fMRI connectivity estimates. NeuroImage, 83, 550–558. 10.1016/j.neuroimage.2013.05.099

Blomsma, N., de Rooy, B., Gerritse, F., van der Spek, R., Tewarie, P., Hillebrand, A., Otte, W. M., Stam, C. J., & van Dellen, E. (2022). Minimum spanning tree analysis of brain networks: A systematic review of network size effects, sensitivity for neuropsychiatric pathology, and disorder specificity. Network Neuroscience, 6(2), 301–319. 10.1162/netn_a_00245

Boersma, M., Smit, D. J. A., Boomsma, D. I., de Geus, E. J. C., Delemarre-van de Waal, H. A., & Stam, C. J. (2013). Growing trees in child brains: Graph theoretical analysis of electroencephalography-derived minimum spanning tree in 5- and 7-year-old children reflects brain maturation. Brain Connectivity, 3(1), 50–60. 10.1089/brain.2012.0106

Brockwell, P. J., & Davis, R. A. (1991). Time series: Theory and methods (2nd ed.). Springer. 10.1007/978-1-4419-0320-4

Cakan, C., Jajcay, N., & Obermayer, K. (2023). neurolib: A simulation framework for whole-brain neural mass modeling. Cognitive Computation, 15(4), 1132–1152. 10.1007/s12559-021-09931-9

Caputi, L., Pidnebesna, A., & Hlinka, J. (2021). Promises and pitfalls of topological data analysis for brain connectivity analysis. NeuroImage, 238, Article 118245. 10.1016/j.neuroimage.2021.118245

Carroll, R. J., Ruppert, D., Stefanski, L. A., & Crainiceanu, C. M. (2006). Measurement error in nonlinear models: A modern perspective (2nd ed.). Chapman & Hall/CRC. 10.1201/9781420010138

Chazal, F., Fasy, B., Lecci, F., Michel, B., Rinaldo, A., & Wasserman, L. (2018). Robust topological inference: Distance to a measure and kernel distance. Journal of Machine Learning Research, 18(159), 1–40. https://jmlr.org/papers/v18/15-484.html

Chung, M. K., Lee, H., DiChristofano, A., Ombao, H., & Solo, V. (2019). Exact topological inference of the resting-state brain networks in twins. Network Neuroscience, 3(3), 674–694. 10.1162/netn_a_00091

Clark, C. E. (1961). The greatest of a finite set of random variables. Operations Research, 9(2), 145–162. 10.1287/opre.9.2.145

Cohen-Steiner, D., Edelsbrunner, H., & Harer, J. (2007). Stability of persistence diagrams. Discrete and Computational Geometry, 37(1), 103–120. 10.1007/s00454-006-1276-5

Cook, J. R., & Stefanski, L. A. (1994). Simulation-extrapolation estimation in parametric measurement error models. Journal of the American Statistical Association, 89(428), 1314–1328. 10.1080/01621459.1994.10476871

Corso, A., d’Andrea, V., & De Domenico, M. (2026). Quantifying biases in reconstructed brain networks. Communications Physics, 9(1), Article 31. 10.1038/s42005-025-02460-z

Craddock, C., Benhajali, Y., Chu, C., Chouinard, F., Evans, A., Jakab, A., Khundrakpam, B. S., Lewis, J., Li, Q., Milham, M., Yan, C., & Bellec, P. (2013). The Neuro Bureau Preprocessing Initiative: Open sharing of preprocessed neuroimaging data and derivatives [Conference abstract]. Frontiers in Neuroinformatics. 10.3389/conf.fninf.2013.09.00041

Craddock, R. C., James, G. A., Holtzheimer, P. E., III, Hu, X. P., & Mayberg, H. S. (2012). A whole brain fMRI atlas generated via spatially constrained spectral clustering. Human Brain Mapping, 33(8), 1914–1928. 10.1002/hbm.21333

Dakurah, S. (2025). Spanning tree basis for unbiased averaging of network topologies. arXiv. 10.48550/arXiv.2511.19894

Dhaene, G., & Jochmans, K. (2015). Split-panel jackknife estimation of fixed-effect models. Review of Economic Studies, 82(3), 991–1030. 10.1093/restud/rdv007

Di Martino, A., Yan, C.-G., Li, Q., Denio, E., Castellanos, F. X., Alaerts, K., Anderson, J. S., Assaf, M., Bookheimer, S. Y., Dapretto, M., Deen, B., Delmonte, S., Dinstein, I., Ertl-Wagner, B., Fair, D. A., Gallagher, L., Kennedy, D. P., Keown, C. L., Keysers, C., … Milham, M. P. (2014). The autism brain imaging data exchange: Towards a large-scale evaluation of the intrinsic brain architecture in autism. Molecular Psychiatry, 19(6), 659–667. 10.1038/mp.2013.78

Esteban, O., Birman, D., Schaer, M., Koyejo, O. O., Poldrack, R. A., & Gorgolewski, K. J. (2017). MRIQC: Advancing the automatic prediction of image quality in MRI from unseen sites. PLOS ONE, 12(9), Article e0184661. 10.1371/journal.pone.0184661

Fang, Z., & Santos, A. (2019). Inference on directionally differentiable functions. Review of Economic Studies, 86(1), 377–412. 10.1093/restud/rdy049

Fasy, B. T., Lecci, F., Rinaldo, A., Wasserman, L., Balakrishnan, S., & Singh, A. (2014). Confidence sets for persistence diagrams. Annals of Statistics, 42(6), 2301–2339. 10.1214/14-AOS1252

Fortin, J.-P., Cullen, N., Sheline, Y. I., Taylor, W. D., Aselcioglu, I., Cook, P. A., Adams, P., Cooper, C., Fava, M., McGrath, P. J., McInnis, M., Phillips, M. L., Trivedi, M. H., Weissman, M. M., & Shinohara, R. T. (2018). Harmonization of cortical thickness measurements across scanners and sites. NeuroImage, 167, 104–120. 10.1016/j.neuroimage.2017.11.024

Fraschini, M., Demuru, M., Crobe, A., Marrosu, F., Stam, C. J., & Hillebrand, A. (2016). The effect of epoch length on estimated EEG functional connectivity and brain network organisation. Journal of Neural Engineering, 13(3), Article 036015. 10.1088/1741-2560/13/3/036015

Glasser, M. F., Coalson, T. S., Robinson, E. C., Hacker, C. D., Harwell, J., Yacoub, E., Ugurbil, K., Andersson, J., Beckmann, C. F., Jenkinson, M., Smith, S. M., & Van Essen, D. C. (2016). A multi-modal parcellation of human cerebral cortex. Nature, 536(7615), 171–178. 10.1038/nature18933

Gordon, E. M., Laumann, T. O., Gilmore, A. W., Newbold, D. J., Greene, D. J., Berg, J. J., Ortega, M., Hoyt-Drazen, C., Gratton, C., Sun, H., Hampton, J. M., Coalson, R. S., Nguyen, A. L., McDermott, K. B., Shimony, J. S., Snyder, A. Z., Schlaggar, B. L., Petersen, S. E., Nelson, S. M., & Dosenbach, N. U. F. (2017). Precision functional mapping of individual human brains. Neuron, 95(4), 791–807.e7. 10.1016/j.neuron.2017.07.011

Hirano, K., & Porter, J. R. (2012). Impossibility results for nondifferentiable functionals. Econometrica, 80(4), 1769–1790. 10.3982/ECTA8681

Hong, H., & Li, J. (2018). The numerical delta method. Journal of Econometrics, 206(2), 379–394. 10.1016/j.jeconom.2018.06.007

Kumar, S., Shovon, A. R., & Deshpande, G. (2023). The robustness of persistent homology of brain networks to data acquisition-related non-neural variability in resting state fMRI. Human Brain Mapping, 44(13), 4637–4651. 10.1002/hbm.26403

Laumann, T. O., Gordon, E. M., Adeyemo, B., Snyder, A. Z., Joo, S. J., Chen, M.-Y., Gilmore, A. W., McDermott, K. B., Nelson, S. M., Dosenbach, N. U. F., Schlaggar, B. L., Mumford, J. A., Poldrack, R. A., & Petersen, S. E. (2015). Functional system and areal organization of a highly sampled individual human brain. Neuron, 87(3), 657–670. 10.1016/j.neuron.2015.06.037

Ledoit, O., & Wolf, M. (2004). A well-conditioned estimator for large-dimensional covariance matrices. Journal of Multivariate Analysis, 88(2), 365–411. 10.1016/S0047-259X(03)00096-4

Lee, H., Kang, H., Chung, M. K., Kim, B.-N., & Lee, D. S. (2012). Persistent brain network homology from the perspective of dendrogram. IEEE Transactions on Medical Imaging, 31(12), 2267–2277. 10.1109/TMI.2012.2219590

Mehta, K., Salo, T., Madison, T. J., Adebimpe, A., Bassett, D. S., Bertolero, M., Cieslak, M., Covitz, S., Houghton, A., Keller, A. S., Lundquist, J. T., Luo, A., Miranda-Dominguez, O., Nelson, S. M., Shafiei, G., Shanmugan, S., Shinohara, R. T., Smyser, C. D., Sydnor, V. J., … Satterthwaite, T. D. (2024). XCP-D: A robust pipeline for the post-processing of fMRI data. Imaging Neuroscience, 2, Article imag-2-00257. 10.1162/imag_a_00257

Morris, T. P., White, I. R., & Crowther, M. J. (2019). Using simulation studies to evaluate statistical methods. Statistics in Medicine, 38(11), 2074–2102. 10.1002/sim.8086

Murphy, K., & Fox, M. D. (2017). Towards a consensus regarding global signal regression for resting state functional connectivity MRI. NeuroImage, 154, 169–173. 10.1016/j.neuroimage.2016.11.052

Noble, S., Scheinost, D., & Constable, R. T. (2019). A decade of test-retest reliability of functional connectivity: A systematic review and meta-analysis. NeuroImage, 203, Article 116157. 10.1016/j.neuroimage.2019.116157

Otte, W. M., van Diessen, E., Paul, S., Ramaswamy, R., Subramanyam Rallabandi, V. P., Stam, C. J., & Roy, P. K. (2015). Aging alterations in whole-brain networks during adulthood mapped with the minimum spanning tree indices: The interplay of density, connectivity cost and life-time trajectory. NeuroImage, 109, 171–189. 10.1016/j.neuroimage.2015.01.011

Power, J. D., Barnes, K. A., Snyder, A. Z., Schlaggar, B. L., & Petersen, S. E. (2012). Spurious but systematic correlations in functional connectivity MRI networks arise from subject motion. NeuroImage, 59(3), 2142–2154. 10.1016/j.neuroimage.2011.10.018

Power, J. D., Mitra, A., Laumann, T. O., Snyder, A. Z., Schlaggar, B. L., & Petersen, S. E. (2014). Methods to detect, characterize, and remove motion artifact in resting state fMRI. NeuroImage, 84, 320–341. 10.1016/j.neuroimage.2013.08.048

Prichard, D., & Theiler, J. (1994). Generating surrogate data for time series with several simultaneously measured variables. Physical Review Letters, 73(7), 951–954. 10.1103/PhysRevLett.73.951

Reynolds, J. E., Long, X., Paniukov, D., Bagshawe, M., & Lebel, C. (2020). Calgary Preschool magnetic resonance imaging (MRI) dataset. Data in Brief, 29, Article 105224. 10.1016/j.dib.2020.105224

Satterthwaite, T. D., Wolf, D. H., Loughead, J., Ruparel, K., Elliott, M. A., Hakonarson, H., Gur, R. C., & Gur, R. E. (2012). Impact of in-scanner head motion on multiple measures of functional connectivity: Relevance for studies of neurodevelopment in youth. NeuroImage, 60(1), 623–632. 10.1016/j.neuroimage.2011.12.063

Schaefer, A., Kong, R., Gordon, E. M., Laumann, T. O., Zuo, X.-N., Holmes, A. J., Eickhoff, S. B., & Yeo, B. T. T. (2018). Local-global parcellation of the human cerebral cortex from intrinsic functional connectivity MRI. Cerebral Cortex, 28(9), 3095–3114. 10.1093/cercor/bhx179

Sevchik, B. L., Shafiei, G., Murtha, K., Brook, J. B. H., Brodrick, L., Mehta, K., Rush, S., Cieslak, M., Meisler, S. L., Salo, T., Singleton, S. P., Tong, T. T., Salunke, M., Bassett, D. S., Calkins, M. E., Elliott, M. A., Gur, R. E., Gur, R. C., Moore, T. M., … Satterthwaite, T. D. (2025). Penn LEAD: Penn Longitudinal Executive functioning in Adolescent Development – XCP-D derivatives (Version 1.0.0) [Data set]. OpenNeuro. 10.18112/openneuro.ds006779.v1.0.0

Shapiro, A. (1990). On concepts of directional differentiability. Journal of Optimization Theory and Applications, 66(3), 477–487. 10.1007/BF00940933

Sizemore, A. E., Phillips-Cremins, J. E., Ghrist, R., & Bassett, D. S. (2019). The importance of the whole: Topological data analysis for the network neuroscientist. Network Neuroscience, 3(3), 656–673. 10.1162/netn_a_00073

Stam, C. J., Tewarie, P., Van Dellen, E., van Straaten, E. C. W., Hillebrand, A., & Van Mieghem, P. (2014). The trees and the forest: Characterization of complex brain networks with minimum spanning trees. International Journal of Psychophysiology, 92(3), 129–138. 10.1016/j.ijpsycho.2014.04.001

Tagliazucchi, E., & Laufs, H. (2014). Decoding wakefulness levels from typical fMRI restingstate data reveals reliable drifts between wakefulness and sleep. Neuron, 82(3), 695–708. 10.1016/j.neuron.2014.03.020

Termenon, M., Jaillard, A., Delon-Martin, C., & Achard, S. (2016). Reliability of graph analysis of resting state fMRI using test-retest dataset from the Human Connectome Project. NeuroImage, 142, 172–187. 10.1016/j.neuroimage.2016.05.062

Tewarie, P., van Dellen, E., Hillebrand, A., & Stam, C. J. (2015). The minimum spanning tree: An unbiased method for brain network analysis. NeuroImage, 104, 177–188. 10.1016/j.neuroimage.2014.10.015

Tzourio-Mazoyer, N., Landeau, B., Papathanassiou, D., Crivello, F., Etard, O., Delcroix, N., Mazoyer, B., & Joliot, M. (2002). Automated anatomical labeling of activations in SPM using a macroscopic anatomical parcellation of the MNI MRI single-subject brain. NeuroImage, 15(1), 273–289. 10.1006/nimg.2001.0978

Van Essen, D. C., Smith, S. M., Barch, D. M., Behrens, T. E. J., Yacoub, E., & Ugurbil, K. (2013). The WU-Minn Human Connectome Project: An overview. NeuroImage, 80, 62–79. 10.1016/j.neuroimage.2013.05.041

van Viegen, T., Akrami, A., Bonnen, K., DeWitt, E., Hyafil, A., Ledmyr, H., Lindsay, G. W., Mineault, P., Murray, J. D., Pitkow, X., Puce, A., Sedigh-Sarvestani, M., Stringer, C., Achakulvisut, T., Alikarami, E., Atay, M. S., Batty, E., Erlich, J. C., Galbraith, B. V., … Peters, M. A. K. (2021). Neuromatch Academy: Teaching computational neuroscience with global accessibility. Trends in Cognitive Sciences, 25(7), 535–538. 10.1016/j.tics.2021.03.018

Vos de Wael, R., Benkarim, O., Paquola, C., Larivière, S., Royer, J., Tavakol, S., Xu, T., Hong, S.-J., Langs, G., Valk, S., Mišić, B., Milham, M., Margulies, D., Smallwood, J., & Bernhardt, B. C. (2020). BrainSpace: A toolbox for the analysis of macroscale gradients in neuroimaging and connectomics datasets. Communications Biology, 3(1), Article 103. 10.1038/s42003-020-0794-7

Wong, C. W., Olafsson, V., Tal, O., & Liu, T. T. (2013). The amplitude of the resting-state fMRI global signal is related to EEG vigilance measures. NeuroImage, 83, 983–990. 10.1016/j.neuroimage.2013.07.057

Yamashita, A., Yahata, N., Itahashi, T., Lisi, G., Yamada, T., Ichikawa, N., Takamura, M., Yoshi-hara, Y., Kunimatsu, A., Okada, N., Yamagata, H., Matsuo, K., Hashimoto, R., Okada, G., Sakai, Y., Morimoto, J., Narumoto, J., Shimada, Y., Kasai, K., … Imamizu, H. (2019). Harmonization of resting-state functional MRI data across multiple imaging sites via the separation of site differences into sampling bias and measurement bias. PLOS Biology, 17(4), Article e3000042. 10.1371/journal.pbio.3000042

Zalesky, A., Fornito, A., & Bullmore, E. (2012). On the use of correlation as a measure of network connectivity. NeuroImage, 60(4), 2096–2106. 10.1016/j.neuroimage.2012.02.001

Zanin, M., Belkoura, S., Gomez, J., Alfaro, C., & Cano, J. (2018). Topological structures are consistently overestimated in functional complex networks. Scientific Reports, 8(1), Article 11980. 10.1038/s41598-018-30472-z

## References for S1

Olkin, I., & Pratt, J. W. (1958). Unbiased estimation of certain correlation coefficients. Annals of Mathematical Statistics, 29(1), 201–211. 10.1214/aoms/1177706717

